# Beyond gene identity: annotation granularity, coding-length constraints and vector capacity in the assessment of gene therapy requirements

**DOI:** 10.64898/2026.12.09.772782

**Authors:** Ernest Achab-Awelana, Emmanuel Kodom Yeboah, Lucy Binnah Owusu Ansah, Christian Tetteh Aryeh, Abednego Essandoh

**Affiliations:** Thrivus University for Biomedical Science and Technology, Ghana

**Keywords:** gene therapy, molecular mechanism, gene–disease relationships, ClinGen, Gene2Phenotype, coding sequence, vector capacity, annotation sensitivity, clinical evidence

## Abstract

**Background:** Gene identity and coding-sequence (CDS) length inform gene therapy assessment, but neither alone captures disease-specific molecular requirements. We quantified the sensitivity of molecular and numerical payload assessments to annotation and cohort definitions.

**Methods:** ClinGen and seven Gene2Phenotype (G2P) panels were integrated by exact gene and disease identifiers. Mechanism pooling was compared with disease-specific annotation and allelic-requirement restriction. MANE Select lengths were matched to fixed and broader inheritance cohorts. Functional enrichment, panel omission, publication-history and nominal vector-capacity scenarios were analysed; registry and historical clinical evidence provided exploratory context.

**Results:** Across 713 matched pairs, unrestricted pooling increased non-loss-of-function labels from 56 to 77 (37.5%); allelic matching reduced the count to 71. In the fixed inheritance cohort, improved length coverage narrowed logical bounds on the monoallelic–biallelic difference above 3.1 kb from −31.82 to +55.80 percentage points to +12.15 to +13.22 points. In the broader cohort, exceedance of 3,785 bp was more frequent in monoallelic than biallelic genes (OR 2.04, 95% CI 1.54–2.69); omission of the developmental-disorders panel attenuated the estimate to 1.16 (0.74–1.82). Chromatin remodeling and extracellular matrix structural constituent tags were enriched above 3.1 kb (OR 8.14 and 10.70; adjusted q = 2.09 ×□10□1 and 4.67 × 10□□).

**Conclusions:** Aggregation materially changes apparent molecular requirements. Coding-length disparities depend on curated cohort composition, and specific functional annotations are associated with modeled capacity constraints. Disease-specific mechanisms, numerical accommodation and clinical evidence should be evaluated separately.

## Introduction

The clinical rationale for genetic intervention depends on the molecular consequence of disease-associated variation. A disorder associated with reduced functional gene product may have different requirements from one associated with altered or increased activity, even when both are linked to the same gene. ClinGen disease delineation and G2P curation explicitly recognize differences in inheritance, phenotypes and molecular mechanisms [1, 2, 3, 4]. Disease-specific therapeutic prioritization is also established in GENE TARGET and related multidimensional frameworks [5, 6, 7]. The question addressed here is therefore not whether molecular mechanism matters, but how much the apparent distribution of molecular requirements changes when information is aggregated across disorders.

Coding-sequence length is another measurable dimension of genetic intervention. Numerical payload thresholds permit transparent sensitivity analysis, but do not account for transcript choice, regulatory requirements, delivery, expression or clinical suitability. A curated length panel can also introduce ascertainment and selection biases when used to compare disease groups. These limitations are particularly relevant when using public resources to estimate the breadth of possible gene-replacement applications.

Missing lengths can make group contrasts unidentifiable without assumptions. Any numerical threshold also represents a capacity scenario: AAV and other viral vector systems differ in nominal cargo space and biological and clinical properties [8, 9, 10, 11, 12, 13, 14]. Numerical fit cannot establish delivery feasibility.

Clinical evidence introduces a distinct level of uncertainty. Approved products are embedded in particular indications, patient populations, treatment pathways and study designs; clinical outcomes cannot be assigned solely to a delivery platform. Consequently, apparently comprehensive evaluations may conflate molecular requirements, numerical coding-length constraints and product-level clinical documentation [7, 15, 16].

We investigated four linked questions: how annotation granularity influences disease-specific mechanism labels; whether the numerical coding-length comparison can be identified as transcript coverage improves, and which annotations are associated with it; how coding-length requirements distribute across the published capacity of several vector families and what exploratory trial linkage indicates; and how disease heterogeneity and evidence definitions influence interpretation of historical clinical results. Our primary analysis tests mechanism pooling on a fixed matched population. The supporting genomic, vector and clinical analyses establish the limits of translating these annotations into assessments of therapeutic suitability.

Archived transcript, ontology and publication-identifier data permit examination of functional annotations and publication history as correlates of coding-length differences. Publication identifiers are not verified discovery dates and the functional exports have incomplete coverage.

## Materials and methods

### Study design and analytical objectives

This retrospective, exploratory computational study was developed from a broader investigation of gene therapy requirements. The refined objectives were to (i) characterize molecular and coding-sequence requirements in curated genetic diseases; (ii) quantify changes induced by gene-level pooling and allelic matching; (iii) assess the biological relevance of added annotations; (iv) evaluate coding-length missingness in a fixed cohort and assess functional-annotation and publication-history associations; (v) map coding-length requirements onto published vector capacities and onto registered trial practice; (vi) assess comparative clinical documentation and uncertainty; and (vii) integrate these findings into a disease-specific interpretation of therapeutic requirements. Objectives and analyses were refined after examination of the data; this is not a preregistered confirmatory analysis.

### Data sources and identifier matching

The supplied ClinGen gene–disease validity and dosage sensitivity snapshots were retained without updating their contents. Seven G2P exports (Cancer, Cardiac, DD, Ear, Eye, Skeletal and Skin), dated 10 December 2026, were concatenated. Identical rows were deduplicated and duplicate record identifiers checked for conflicts. HGNC identifiers were normalized to a common prefix; nonempty MONDO disease identifiers were checked for syntax. The primary analysis retained Definitive/Strong validity or confidence classifications. Distinct records, genes and HGNC–MONDO pairs were treated as different analytical units. Exact matching required both identifiers; gene-only matching required HGNC identity. No ontology hierarchy or synonym reconciliation was applied. Coarse inheritance concordance was separately evaluated using the archived AR, AD, XL and MT mapping; semidominant and Y-linked categories were not forced into these classes. MONDO is a harmonized disease terminology, but exact identifiers do not guarantee equivalence of curated disease definitions [17].

### Mechanism annotation sensitivity

The specified high-level mechanism categories were loss of function (LOF), gain of function, dominant negative and undetermined non-LOF. The final category indicates a non-LOF annotation without resolving the precise mechanism. Undetermined mechanism records were retained in denominators but did not contribute a specified category. For each exact pair i, let D□be its set of specified G2P annotations, G□the union of specified categories across high-confidence G2P records for its gene, and A□the corresponding union restricted to records sharing an original allelic-requirement category with the target. Additional assignments under pooling rule P were defined by the set difference P□minus D□. We counted affected pairs, total added labels and pairs carrying at least one non-LOF label. The relative change was calculated against the disease-specific count; multiple categories could coexist within a pair. The same 713 exact-matched pairs were retained for the primary three-rule comparison.

Robustness analyses varied validity/confidence thresholds, excluded undetermined non-LOF as a specified category, restricted source records to those with MONDO identifiers, restricted mechanisms to the explicit evidence support label, and omitted each G2P panel in turn. Changing inclusion thresholds or panels can change the matched population. The mechanism-support label was treated as a curation field, not an exhaustive appraisal of experimental evidence.

### Preliminary biological assessment

All 46 affected relationships were examined in two rounds of targeted literature assessment (14 followed by 32). Disease-specific annotations, donor annotations, allelic requirements and cited publications were recorded at pair level. The archived categories were evidence supporting a disease mechanism distinction, evidence supporting an added mechanism in the target, or unresolved/nuanced evidence. Multiple added labels could occur in a single pair; the classification is not a label-level error estimate. The assessment was single-reviewer and targeted rather than systematic, with no independent full-text adjudication. The pair-level results were joined to the allelic-matched pooling output to determine whether all additional assignments had disappeared or any remained.

### Coding-length data and cohort definitions

The supplied BioMart release 116 MANE Select export included 19,229 rows, of which 19,182 had usable CDS lengths and gene symbols. All 1,667 panel lengths matched the export by symbol. MANE provides a representative transcript standard [18], not necessarily a disease-relevant isoform. The export was audited locally; fresh external retrieval was not performed. Ensembl release 116 is the reported source release [19].

The fixed missingness cohort comprised definitive/strong G2P genes with exactly one original allelic-requirement/mechanism combination: 331 monoallelic and 1,174 biallelic LOF genes. The broader cohort first retained recognized autosomal LOF, gain-of-function and dominant-negative categories, combined the latter two and required one remaining category (370 and 1,245 genes with lengths). Exceedance means CDS strictly greater than the threshold. For N genes with x observed exceedances and m missing lengths, full-group exceedance lies between x/N and (x+m)/N. Difference bounds subtract opposite group extrema; these are not confidence intervals. In leave-one-panel-out sensitivity, the broader cohort was reconstructed after removing one source panel at a time, including re-deduplication and reclassification. These are overlapping sensitivity cohorts rather than independent replications.

### Functional protein class and discovery era

Gene Ontology terms were taken from the same BioMart release (41,321 annotations). Chromatin and transcription regulators were genes annotated with any of chromatin remodeling, chromatin organization, chromatin binding, histone modifying activity, methyltransferase activity, methylation, transcription coregulator activity or transcription coactivator activity. Extracellular matrix genes carried extracellular matrix structural constituent, collagen fibril organization or extracellular matrix organization and were not already chromatin regulators. Descriptive attenuation was assessed by recomputing the inheritance contrast after removing the candidate class, and reported as the percentage of the unadjusted log odds ratio removed; this establishes attenuation, not causation. The GO export is restricted to the ClinGen panel. Enrichment was retested across all 382 molecular-function/biological-process terms present in at least 12 panel genes, with one-sided Fisher tests and Benjamini–Hochberg correction; no outcome-dependent filter was used [20, 21]. Missing tags are not evidence of absence. A separate background sensitivity restricted enrichment to the 1,665 panel genes with at least one exported molecular-function or biological-process term; the same prevalence filter and multiplicity correction were applied. Even this restriction does not remove functional annotation bias [22].

The minimum cited PMID among retained recognized G2P records served as a publication-history proxy, using cutoffs of 11 and 20 million. Mann–Whitney tests and rank-biserial correlations describe strata. OLS on log CDS (HC3 standard errors) and logistic regression of 3,785-bp exceedance tested inheritance-by-late-stratum interactions. This is not an analysis of verified discovery dates [23].

### Vector capacity ladder

Vector-associated coding-length budgets were modelled using literature-reported capacities [8, 9, 10, 11, 12, 13, 14] and analyst-selected cassette-overhead assumptions from the source analysis. These numerical scenarios are not measured product-specific capacities; the higher nominal cloning-capacity scenarios are included solely as arithmetic comparisons. All scenario values are listed in Table 5.

### Exploratory InterPro annotation analysis

Distinct InterPro accessions were treated as annotation-count proxies, not structural domain counts [24]. The exported table covers 967 of 1,615 broader-cohort genes. Complete-case logistic models included inheritance, log(1 + accession count), observed chromatin tag and their combinations. The larger notebook model relied on a second annotation batch absent from the export. Saved interval-screen flags were counted as exploratory annotation statistics, not evidence of functional construct reconstitution.

### Trial linkage

The supplied ClinicalTrials.gov API v2 snapshot contained 9,854 records [25]. The archived candidate links used gene symbols and restricted aliases matched to intervention text; vector and shortened-construct mentions were derived from keywords. We independently recounted links and unique genes from the supplied tables, inspected the six positive shortened-construct records against their intervention text and recorded clear false matches. A full independent adjudication of all links was not performed. The linkage universe was the selected ClinGen panel; absence of a candidate link is not evidence that no trial exists.

### Supporting clinical analysis

We retained the historical 2017–2024 US cohort of 21 products from the earlier project; 12 inherited-disease products were used in detailed comparisons. The cohort is not a current exhaustive inventory. All unordered pairs were compared for vector family, gene, broad indication, endpoint domain and selected study design. Design-matrix rank increments were evaluated after adding family indicators to categorical gene or indication indicators. Product-level documentation of a finite initial course, broad age representation, an observation horizon of at least five years and comparative evidence was evaluated under three comparator definitions (randomized only, adding external natural-history controls, and adding within-patient comparisons) and three follow-up source selections. Documentation may refer to different cohorts of the same product. This does not measure joint clinical performance or equate different study designs.

For selected clinical outcomes reported only as marginal counts, the intersection of two events with counts a and b in a common denominator N was bounded by max(0, a+b−N) and min(a,b). Earlier clinical safety, immune-management and surveillance analyses were retained as supplementary context. Clinical reports were purposively extracted rather than identified through a registered systematic search; the estimates are conditional on the archived classifications.

### Statistics

Fisher exact tests were used for proportions (two-sided except one-sided GO enrichment); Mann–Whitney U tests were two-sided. Odds ratio intervals are Wald intervals on the log odds ratio, with a 0.5 cell correction for interval estimation when needed. GO tests were adjusted by Benjamini–Hochberg across all prevalence-eligible terms per threshold; all other P values are nominal and exploratory. Logistic regression and HC3-robust OLS were used as described above. Inference is conditional on the curated snapshots; correlated panels, terms, records and repeated gene–trial links are not independent replications.

### Reproducibility and evidence verification

The accompanying archive contains the supplied inputs, source notebook, derived outputs, prior mechanism analyses and reproducible audit scripts. A separate implementation reproduced 46 archived arithmetic and consistency checks. The new fixed-cohort and panel-omission checks and the annotated-background enrichment sensitivity are reproduced by the submission scripts.

Clinical extraction and literature classifications remain preliminary.

### Use of generative AI

ChatGPT (OpenAI) and Claude (Anthropic), accessed in December 2026, were used under author direction to assist with computational workflow development, code generation and debugging, and writing.

## Results

### 1. Disease-identity matching reduces apparent annotation overlap

The seven G2P exports comprised 5,022 rows, reduced to 3,861 unique records after removal of 1,161 identical duplicates. Of these, 2,929 definitive/strong records represented 2,458 HGNC identifiers. Among the high-confidence records, 1,980 had a LOF label, 166 gain of function, 107 dominant negative, seven undetermined non-LOF and 669 undetermined. Only 87 records had both a specified category and an explicit evidence support label. Seventy-nine genes carried more than one specified mechanism across records.

ClinGen contained 2,404 high-evidence distinct HGNC–MONDO pairs representing 2,197 genes. Of these, 1,714 (71.3%) shared a gene with high-confidence G2P, but only 713 (29.7%) shared both gene and disease identifiers, a 58.4% relative reduction in the number of matches. Within the 713 exact pairs, 706 had a coarse inheritance-compatible annotation, 620 additionally had a specified mechanism, and 21 met the further evidence-label condition (Fig. 1a).

**Figure 1.**
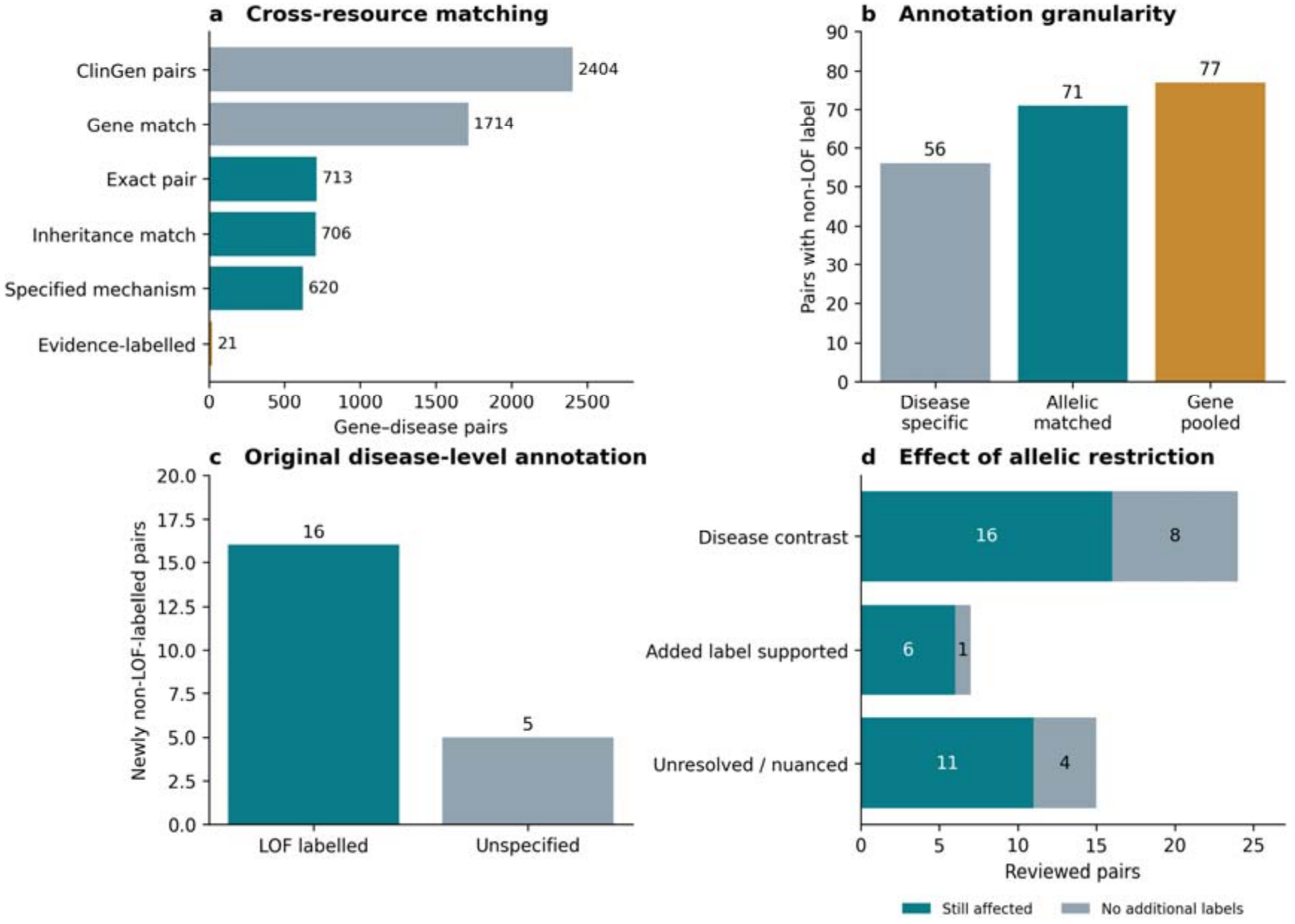
Disease identity, mechanism aggregation and preliminary biological assessment. (a) Sequential annotation filters, with counts relative to the 2,404 ClinGen pairs. (b) Non-LOF labels on the same 713 exact pairs under three pooling rules. (c) Original disease-level labels for the 21 pairs acquiring their first non-LOF assignment. (d) Effect of allelic restriction on the 46 reviewed pairs, by preliminary literature category. “Still affected” denotes at least one additional label.

**Figure 2.**
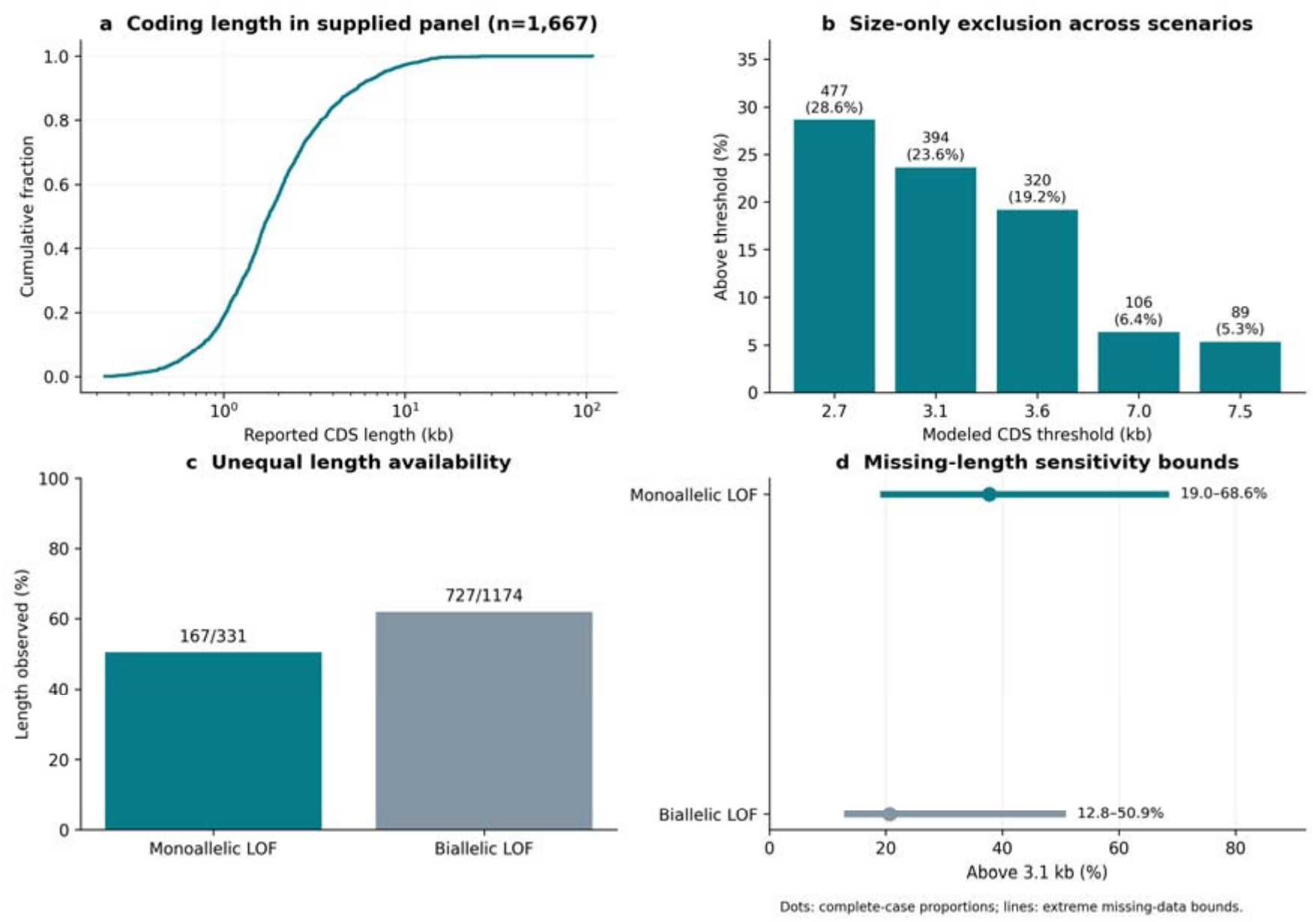
Coding-length distribution and selection sensitivity in the supplied panel. (a) Empirical cumulative distribution of available coding lengths. (b) Exceedance under five numerical scenarios. (c) Length availability for strict G2P LOF groups as supplied. (d) Complete-case estimates and logical missing-data bounds. *Thresholds are illustrative coding-length budgets; the bounds are not confidence intervals. Panels c and d motivate the fixed-cohort MANE matching reported in Section 5*.

**Figure 3.**
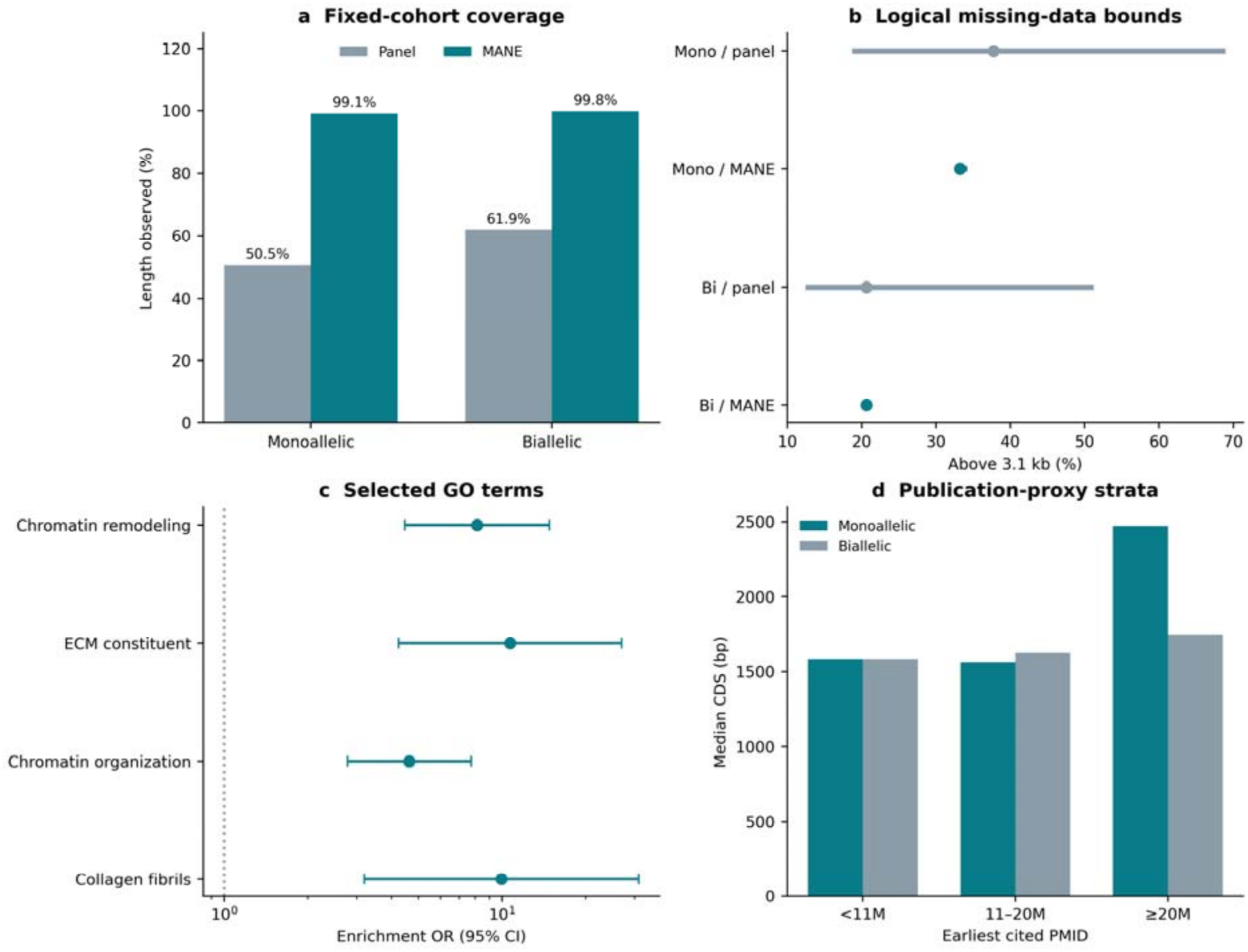
Fixed-cohort length recovery and functional and publication-proxy analyses. (a) Observed length availability in the strict cohort. (b) Complete-case estimates and logical bounds. (c) Selected GO enrichment odds ratios. (d) Broader-cohort median CDS by earliest cited PMID.

### 2. Gene-level pooling changes molecular mechanism assignment

Of the 713 exact-matched pairs, 627 had at least one specified disease-level category. Unrestricted gene pooling added 49 specified assignments across 46 pairs (6.45%): 32 already had a specified category and 14 acquired their first specified label. LOF-labelled pairs increased from 576 to 599 (+4.0%); non-LOF-labelled pairs increased from 56 to 77 (+37.5%, or 2.95 percentage points of all matched pairs). Among the 21 pairs newly assigned non-LOF, 16 previously had a LOF label and five had no specified category (Fig. 1b,c). These groups are not mutually exclusive mechanism classes in the overall dataset.

Allelic matching reduced affected pairs from 46 to 33 and additional labels from 49 to 35. However, non-LOF annotation remained 26.79% higher than under the disease-specific rule. Across the confidence and source-definition sensitivity analyses (excluding the very small evidence-labelled subset), relative non-LOF increases ranged from 34.0% to 39.4%; leave-one-panel-out estimates ranged from 32.4% to 37.5%.

### 3. Biological assessment identifies both non-transferable and potentially informative additions

Preliminary literature assessment classified 24 of 46 pairs as supporting a disease mechanism distinction, seven as supporting an added mechanism in the target and 15 as unresolved or nuanced. Following allelic matching, 16 of the 24 distinction-supported relationships still acquired additional annotations, as did six of seven with supporting evidence for an added category and 11 of 15 unresolved relationships (Fig. 1d). All added labels disappeared in eight, one and four cases, respectively; one of the seven added-category-supported cases also lost only part of its additional labels. Thus, restricting by allelic category neither eliminates potentially inappropriate transfers nor guarantees retention of all informative additions.

The archived case assessment includes SETBP1, where Schinzel–Giedion syndrome and a haploinsufficiency-associated developmental disorder have distinct mechanistic evidence [26]; SMAD4, where Myhre syndrome differs from juvenile polyposis/hereditary hemorrhagic telangiectasia [27]; and SCN5A-related dilated cardiomyopathy, for which both gain- and loss-of-function mechanisms have been reported [28]. The first two illustrate disease distinctions, whereas the third illustrates why an additional label is not necessarily an error. These examples are preliminary interpretations with source links recorded in the case-level review table.

### 4. Coding-length constraints in the supplied panel

The selected 1,667-gene panel (median 1,776 bp) reproduced the archived proxy definition of a high-evidence gene assertion plus any-confidence autosomal recessive (AR) assertion or gene-level haploinsufficiency score of 3 (HI3). Restricting AR assertions themselves to high evidence retained 1,643 genes. Neither proxy establishes disease-specific LOF or clinical eligibility. Threshold exceedance ranged from 477 (28.61%) at 2,700 bp to 89 (5.34%) at 7,500 bp (Table 2).

**Table 1.**
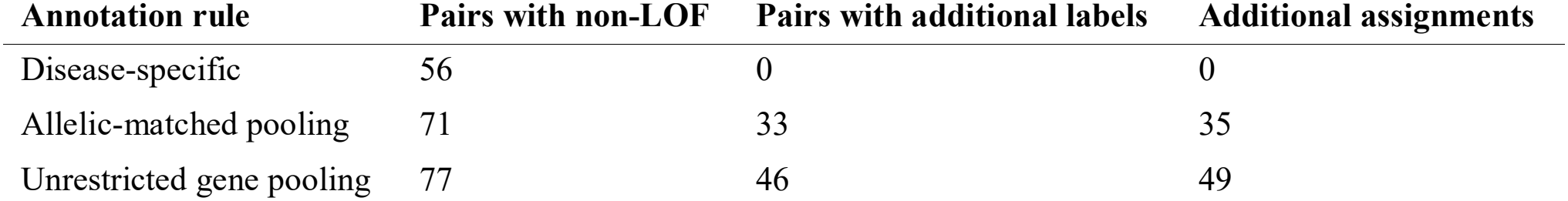
Mechanism annotation under three rules in the fixed set of 713 pairs.

**Table 2.**
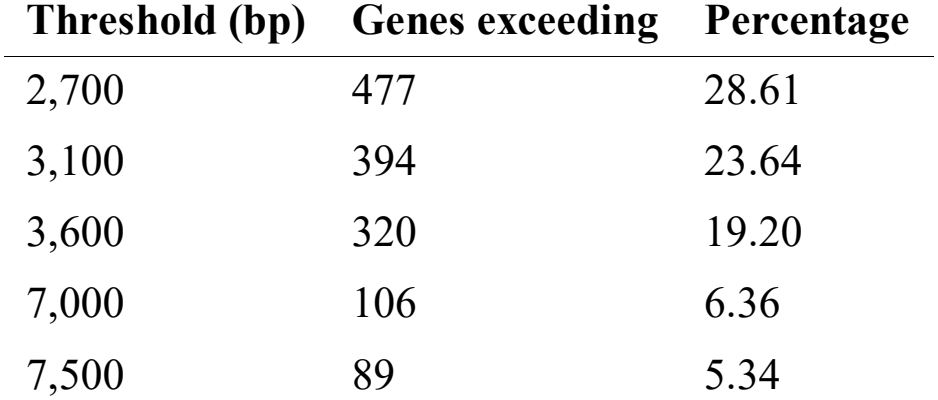
Exceedance of modeled coding-length thresholds in the supplied 1,667-gene panel.

In the fixed matched set, the prior panel provided lengths for 529/576 LOF-labelled pairs (126 above 3,100 bp). MANE provided lengths for 572/576; 137 exceeded 3,100 bp (24.0%) and 102 exceeded 3,785 bp (17.8%). Among the 16 LOF pairs acquiring non-LOF annotations, all had lengths and four exceeded each threshold. Molecular classification and numerical fit operate on partially overlapping populations.

### 5. Fixed-cohort transcript matching identifies the inheritance contrast

In the supplied panel, lengths were available for 167 of 331 monoallelic LOF genes (50.5%) and 727 of 1,174 biallelic LOF genes (61.9%). The complete-case exceedance proportions at 3,100 bp were 37.72% and 20.63% (OR 2.33), but the full-group difference was bounded by −31.82 to +55.80 percentage points. The sign of the difference was therefore not determined by the data.

Matching the MANE export to the same 331 and 1,174 genes yielded lengths for 328 (99.1%) and 1,172 (99.8%). The complete-case OR was 1.91; logical bounds narrowed to +12.15 to +13.22 percentage points. Separately, the broader recognized-category cohort comprised 370 monoallelic and 1,245 biallelic genes with lengths; its 3,100-bp OR was 1.91 (95% CI 1.48–2.46).

The fixed-cohort bounds no longer admit a negative difference. Holding gene membership fixed isolates the effect of improved length availability, unlike comparing different classification definitions. At the 3,785-bp scenario in the broader cohort, 98/370 monoallelic and 187/1,245 biallelic genes exceeded budget (OR 2.04, 95% CI 1.54–2.69; P = 1.22 × 10□□). The leave-one-panel-out analysis yielded ORs of 1.98–2.17 when any panel other than developmental disorders (DD) was omitted; omitting DD gave OR 1.16 (95% CI 0.74–1.82; P = 0.555; 30/163 and 99/607 above threshold). At 3.1 kb the corresponding DD-omitted OR was 1.12 (95% CI 0.74–1.67).

Thus, the observed disparity is sensitive to the composition and reclassification of the curated cohort (Fig. 4d; Supplementary Data S1).

**Figure 4.**
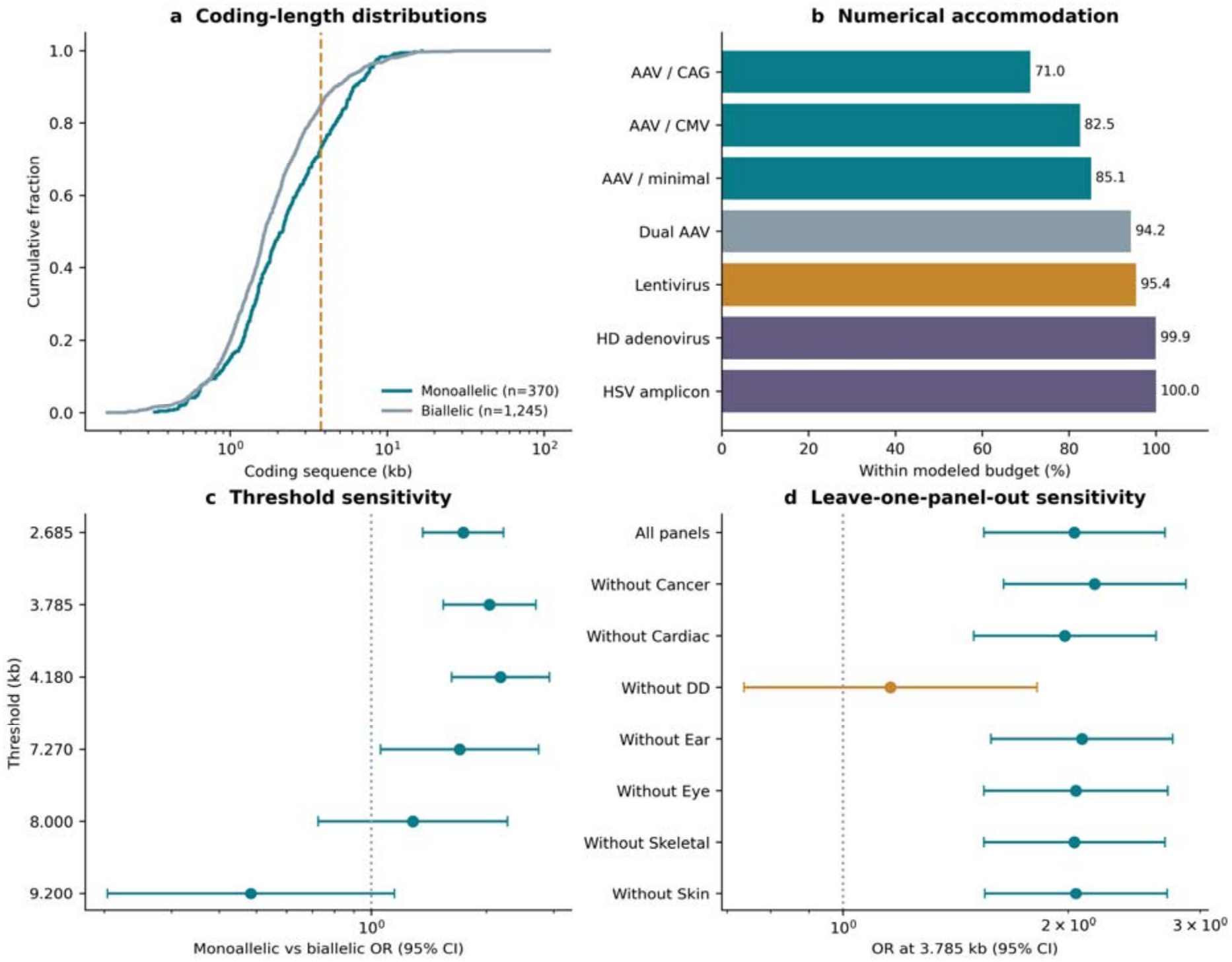
Numerical capacity, inheritance and panel composition. (a) Empirical CDS distributions in the broader G2P cohort; dashed line, 3.785 kb. (b) Proportion of the selected 1,667-gene panel within each modeled budget. (c) Threshold-specific monoallelic versus biallelic odds ratios and 95% Wald intervals. (d) Reclassification and recalculation after omission of each G2P panel at 3.785 kb; intervals are nominal and cohorts overlap. DD, developmental disorders; HD, helper-dependent.

**Figure 5.**
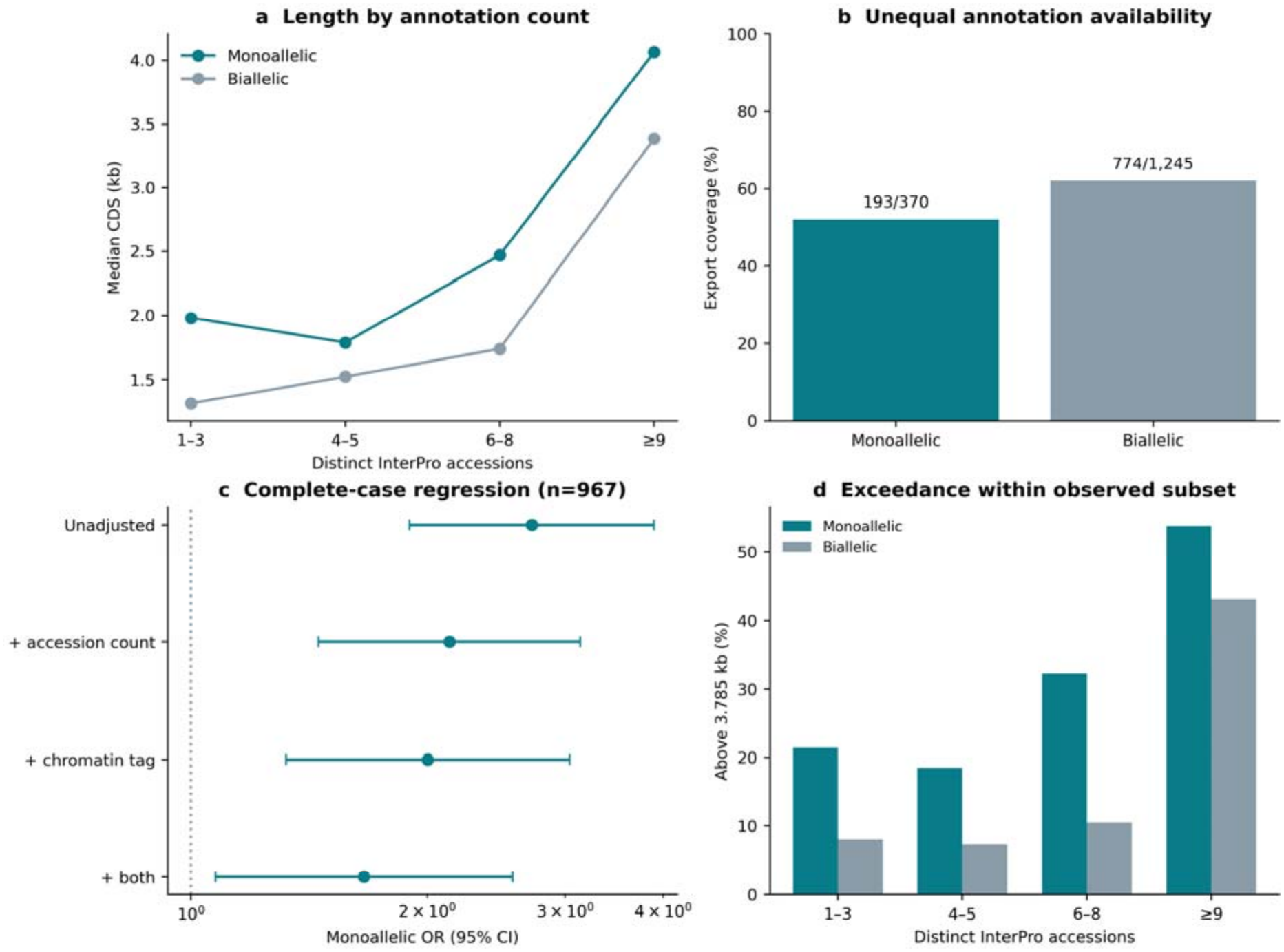
Exploratory protein-annotation analysis of the available InterPro export. (a) Median CDS by accession count; (b) export coverage by inheritance; (c) inheritance odds ratios and Wald intervals from complete-case models; (d) exceedance by observed accession-count bin and inheritance. All panels use the available export, not the unavailable second batch. Accession counts are not counts of independently resolved structural domains.

### 6. Functional annotation associations with coding-length constraints

In the 1,667-gene panel, chromatin/transcription-tagged genes (n = 169) had median CDS 2,619 bp, ECM-tagged genes (n = 40) 4,398 bp and other genes (n = 1,458) 1,674 bp. Across 382 eligible GO terms, chromatin remodeling (OR 8.14, q = 2.09 × 10□^1^□) and extracellular matrix structural constituent (OR 10.70, q = 4.67 × 10□□) remained enriched above 3,100 bp. Restricting the background to 1,665 genes with molecular-function or biological-process annotations gave similar results (OR 8.13 and 10.68; q = 2.17 × 10□^1^□ and 4.77 × 10□□, respectively), indicating that exclusion of the two genes lacking such tags does not explain these enrichments (Supplementary Data S2).

The archived analysis recorded 77/370 monoallelic and 28/1,245 biallelic genes tagged as chromatin/transcription regulators (20.8% versus 2.2%, OR 11.42). The count is reproducible, but the GO export was restricted to the ClinGen panel: 194/370 monoallelic genes (52.4%) and 774/1,245 biallelic genes (62.2%) overlap this panel. Thus, the full-cohort calculation treats many unobserved genes as tag-negative. Within the intersection of 968 genes, the observed tag proportions were 77/194 (39.7%) and 28/774 (3.6%), OR 17.53 (P = 4.30 × 10□³□). The different magnitude demonstrates coverage sensitivity rather than independently validating a population-wide enrichment estimate. Using the archived tag coding, excluding the 105 observed chromatin-tagged G2P genes lowered the 3,785-bp inheritance OR from 2.04 to 1.53 (95% CI 1.11–2.11), corresponding to 41% attenuation of the log OR; the earlier 3,100-bp threshold gave 1.91 to 1.48 (40%). These results reproduce a descriptive comparison under the original incomplete-annotation definition. They must not be interpreted as the proportion of a causal effect mediated by chromatin biology or as proof that the remaining genes are nonchromatin proteins. The archived rise in monoallelic tag frequency across PMID strata (15.1% to 24.5%) is subject to the same limitation. Full G2P-wide GO coverage, evidence-code stratification and adjustment for panel membership would be needed for a stronger biological decomposition.

### 7. Inheritance-associated coding lengths vary across publication-proxy strata

The publication proxy was available for 1,588 of 1,615 genes under the reproduced rule. The later stratum showed a larger contrast (Table 4). The formal log-CDS interaction was β = 0.300 (95% CI 0.122–0.479; P = 0.00099), but the binary interaction at 3,785 bp was imprecise (OR 1.56, 95% CI 0.87–2.80; P = 0.137). Earlier nonsignificant strata do not establish absence of a difference.

**Table 3.**
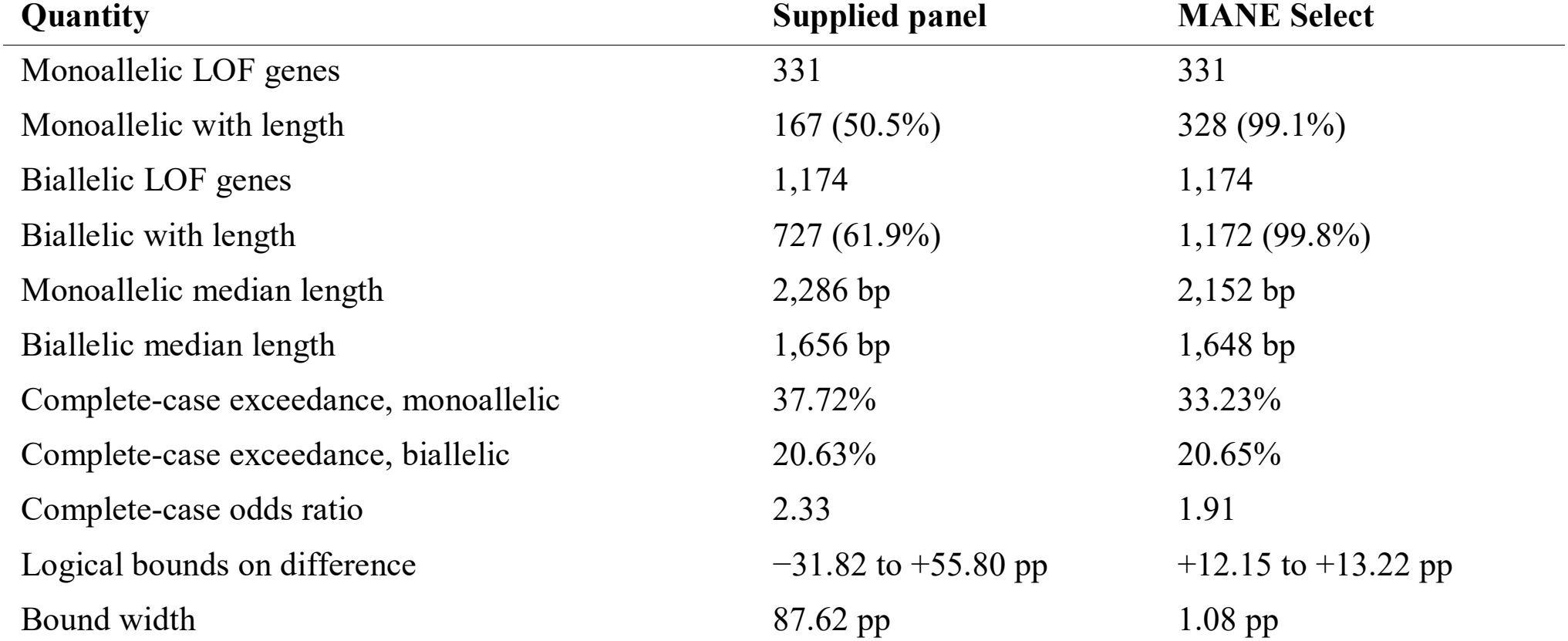
Missingness sensitivity in the same strictly classified G2P cohort.

**Table 4.**
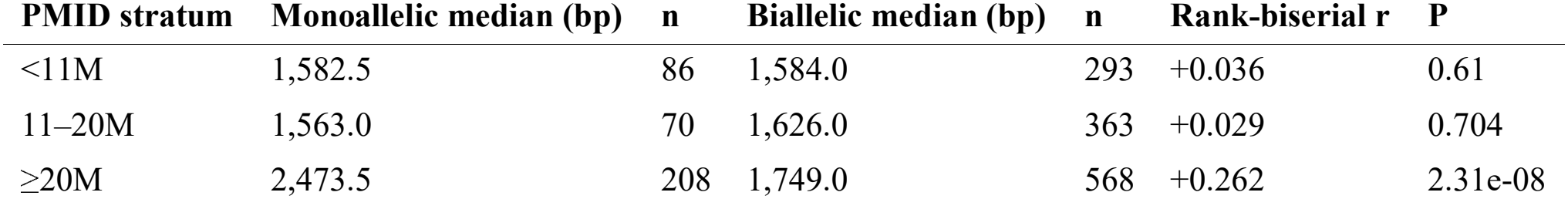
Coding length by inheritance and earliest cited PMID stratum.

Trio sequencing expanded discovery of de novo developmental disorders [23], a plausible context rather than a tested causal explanation. The proxy measures citation history, not verified discovery date or technology, and panel composition may confound the association. The DD-omission result provides direct evidence of sensitivity to curated panel composition; it does not identify the discovery technology or the underlying causal explanation.

### 8. Numerical accommodation across modeled vector-capacity scenarios

Mapping the panel across modeled numerical CDS budgets estimates arithmetic accommodation, not delivery or clinical eligibility (Table 5).

**Table 5.**
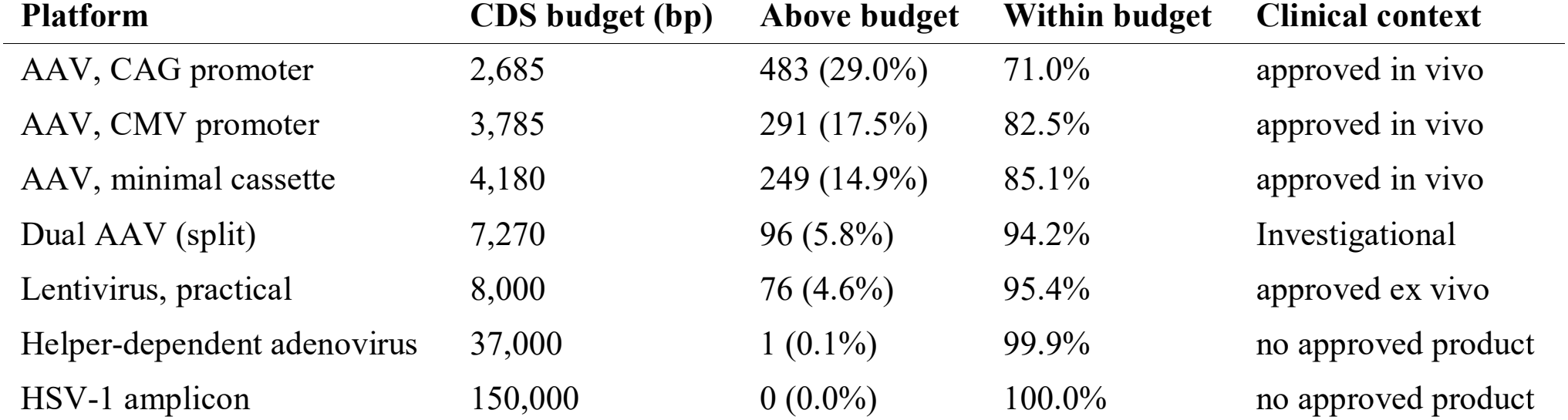
Numerical accommodation under modeled capacity scenarios.

Of 1,667 genes, 1,376 (82.5%) fit 3,785 bp; another 215 fit 8,000 bp, 75 fit 37,000 bp and one fits 150,000 bp. These are numerical bands, not requirements for a specific platform or proof of deliverability.

The inheritance OR varied by threshold: 1.74 at 2,685 bp, 2.04 at 3,785 bp, 2.18 at 4,180 bp, 1.70 at 7,270 bp and 1.28 at 8,000 bp. The last interval was wide (0.73–2.27); nonsignificance does not establish that the disparity disappears. The magnitude is also conditional on panel composition (Fig. 4d).

The smaller numerical budgets are motivated by AAV packaging studies [8, 9]; higher-capacity values are literature-reported cloning or practical capacity scenarios [10, 11, 12, 13, 14]. None establishes clinical delivery, adequate expression or vector performance at the threshold.

### 9. Registry linkage and unit-of-analysis sensitivity

The revised candidate table contained 100 panel genes and 311 gene–trial links (274 distinct NCT identifiers), including 85 genes at or below 3,785 bp and 15 above it. Candidate links corresponded to 85/1,376 within-budget and 15/291 above-budget panel genes (OR 0.83, P = 0.588). The source G2P overlap estimate (OR 0.48, P = 0.141) is affected by panel-restricted ascertainment.

Residual false matches include RP1 (an oncolytic product name) and KIDINS220 (an unrelated pancreatic cancer intervention). Table 6 is a description of candidate mentions before full link adjudication.

**Table 6.**
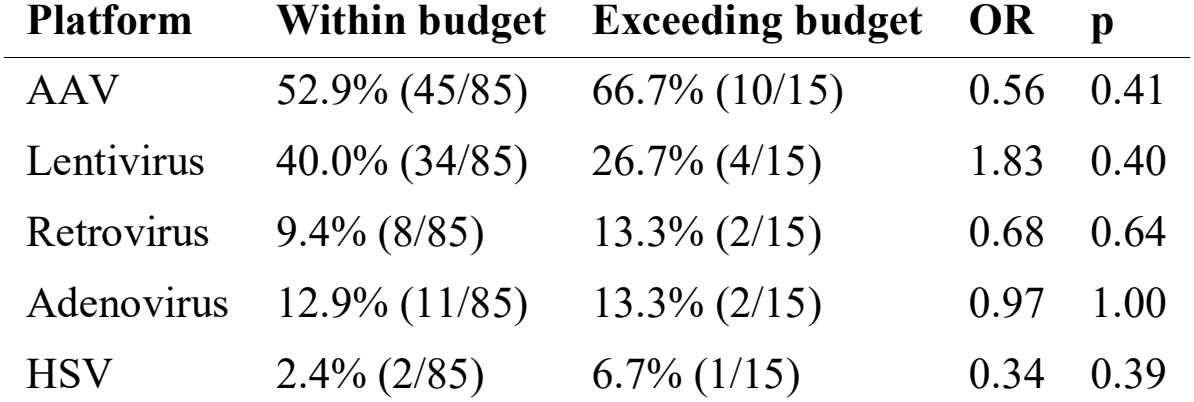
Candidate platform mentions among 100 linked panel genes (within-budget vs above-budget OR).

Among AAV candidate links, shortened-construct keywords occurred in 6/21 above-budget and 0/86 within-budget links. Inspection of the six positive intervention descriptions confirmed explicit shortened-transgene language for four DMD and two ATP7B links (Supplementary Data S3). The positive links represented two distinct genes: 2/10 versus 0/45 at gene level. These counts are descriptive because the remaining links and negative classifications have not been systematically validated; repeated links cannot be treated as independent observations.

Negative keywords do not establish full-length constructs; candidate linkage can err in either direction. The original nominal pair-level and gene-level Fisher results are preserved as exploratory calculations in Supplementary Note.

### 10. Exploratory protein annotation and interval-screen sensitivity

The G2P LOF set contained 203 genes in the nominal >3,785 to ≤7,270-bp range, of which 202 were included in the source interval screen. The archived output reports 39/202 (19.3%) screen-positive genes when broad intervals were retained versus 80/202 (39.6%) when broad annotations were excluded at the main criterion. The exported main flags reproduce 80/202; inheritance-specific counts are 31/70 monoallelic and 49/132 biallelic (OR 1.35, P = 0.365), not the 34/70 and 53/132 associated with a different screen setting in the original narrative. The notebook also reports a range of 17.8–43.1% across additional settings. This is an exploratory measure of annotation coverage, not a demonstration of feasible or infeasible multi-vector reconstitution.

The screen is an exploratory annotation statistic.

Of 1,615 G2P LOF genes, the exported InterPro table covers 967 (59.9%): 193/370 monoallelic and 774/1,245 biallelic genes. The Spearman correlation of count with length in this subset was 0.475 (P = 1.53 × 10□□). In the subset, the unadjusted inheritance OR was 2.72 (95% CI 1.90–3.90); adding log accession count reduced it to 2.14, adding chromatin tag alone to 2.01, and adding both to 1.66 (95% CI 1.07–2.57, P = 0.0225). The joint adjusted count OR was 5.50 (95% CI 3.81–7.94) per one-unit increase in log(1 + count). This coefficient concerns a proxy for annotation complexity; different predictor units preclude declaring it the strongest causal determinant. The coverage-selected model is not representative of all 1,615 genes. The larger notebook model is documented separately (Supplementary Note 1.

### 11. Clinical evidence does not provide a direct cross-family validation of molecular suitability

The archived 21-product cohort comprised seven AAV, ten lentiviral, two gammaretroviral, one adenoviral and one HSV product. Of 66 unordered comparisons among the 12 inherited-disease products, 39 were cross-family; five shared an endpoint domain, four a selected design and none a broad indication or gene. Family indicators added zero rank after inclusion of gene or broad-indication categories. An adjusted family effect cannot be estimated from this particular set without additional assumptions or data. The clinical cohort was selected historically and does not represent all experimental or discontinued products.

Under the archived journal selection, the number of products satisfying the four selected documentation criteria increased from zero to three to six as the comparator definition broadened. Including an additional five-year conference report yielded one, four and seven, respectively (Table 7) [29]. Excluding Beqvez because its selected long-term report concerns an earlier population [30] reduced the broadest comparator counts to five and six. These are source-dependent documentation results, not estimates of efficacy, durability or platform superiority.

**Table 7.**
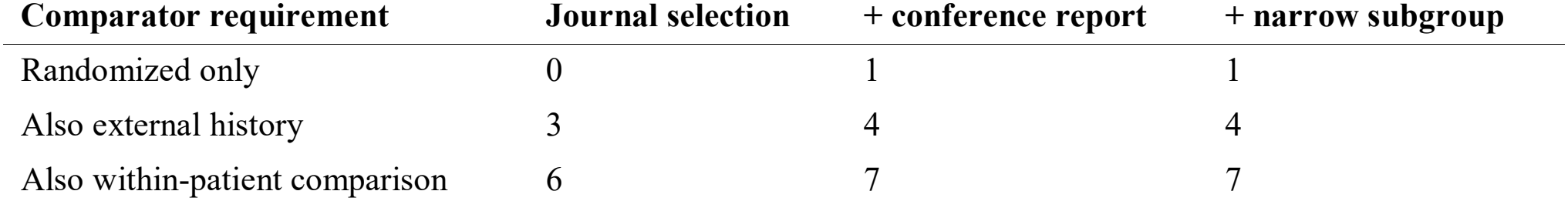
Product-level documentation sensitivity (12 inherited-disease products).

The earlier supplementary analyses reinforce the distinction between efficacy and incomplete outcome reporting. In two hemophilia B trials, bounds on the intersection of bleeding-free status and absence of recorded indication-specific reactive steroid use were 25–34/54 and 1–17/45 among treated participants; the observation windows and clinical management definitions differed. The results describe possible joint participant classifications, not causal treatment effects [31, 32, 33, 34]. Separate safety and antibody-missingness analyses are archived but are not central evidence for the molecular hypothesis.

## Discussion

### Principal contribution: annotation granularity changes the apparent molecular landscape

The clearest empirical result is the change in molecular annotation when the same disease relationships are interpreted at different levels of aggregation. The 37.5% relative increase in non-LOF labels is not a change in the underlying biology; it is induced by the computational choice to extend annotations across disorders of a gene. Because the absolute increase is 21 pairs among 713, both relative and absolute effects are important. A gene-based pipeline that excludes any non-LOF annotation would alter the classification of 16 LOF-labelled pairs in this snapshot. Whether such changes are appropriate requires disease- and variant-specific evidence.

The incomplete mitigation achieved by allelic matching demonstrates that a common allelic requirement is not sufficient to establish a shared molecular mechanism. The preliminary review further indicates that a simple interpretation of all added labels as false is inappropriate: some additions have plausible support in the target disorder, while others are associated with distinct disease mechanisms. A defensible interpretation requires preserving provenance for both the target and donor annotations, explicitly marking uncertain mechanism assignments and avoiding automatic transfer of labels into decisions about gene replacement.

ClinGen, G2P and GENE TARGET already recognise disease-specific mechanisms and the importance of therapeutic suitability [1, 2, 3, 4, 5, 6]. Our contribution is the magnitude and direction of annotation sensitivity measured on a fixed matched cohort, the partial mitigation under allelic restriction, and the preliminary review of added annotations. We do not claim that disease-specific mechanisms were previously unrecognised or that the review establishes a biological error rate.

### Fixed-cohort missingness and transcript choice

Matching MANE lengths to the unchanged strict cohort narrows the bounds to +12.15 to +13.22 percentage points and identifies the direction within that cohort.

The earlier complete-case comparison need not generalize to missing genes. Holding classification fixed avoids confounding recovery with changing gene selection. MANE Select is a representative transcript standard but does not resolve disease-specific isoform choice [18].

### Functional annotations and publication-history associations

GO enrichment supports nonuniform representation of functional annotations among genes above modeled thresholds. The annotated-background analysis indicates that the two genes without exported functional terms do not explain the enrichment. Nonetheless, study-dependent GO annotation density may alter individual term frequencies [22]. In the broader G2P cohort, incomplete GO coverage alters observed tag frequencies and attenuation estimates; neither the available InterPro model nor the notebook model establishes a causal proportion explained.

The publication-history interaction supports variation in continuous CDS length but the binary interaction is imprecise. The strong attenuation after DD-panel omission further establishes sensitivity to cohort composition. These findings argue against interpreting the observed contrast as a universal property of inheritance. They do not determine whether ascertainment, protein functions, disease composition or their combination is responsible. Direct testing would require verified discovery dates, panel-composition adjustment and mutability data [23].

### Numerical capacity is distinct from clinical feasibility

Larger nominal budgets improve arithmetic coverage but do not demonstrate delivery, nor imply that a gene requires a particular platform. Biological suitability depends on disease, target tissue, expression and safety.

Registry results provide an exploratory signal of construct-related language concentrated in two genes; false matches and repeated trials limit interpretation. The interval screen measures annotation-dependent classifications rather than functional reconstitution.

### From molecular interpretation to clinical evidence

Molecular annotations, coding-length constraints and vector capacities cannot validate clinical performance. Conversely, historical product outcomes cannot resolve the biological effects of all possible gene-level annotations. The absence of indication overlap across vector families in the selected inherited-disease cohort demonstrates the limits of a disease-adjusted clinical comparison. Product-level joint documentation is also sensitive to comparator and follow-up inclusion rules. These analyses provide a translational boundary for the genomic results: they do not demonstrate superior delivery platforms or generalizable clinical eligibility.

An integrated assessment should therefore record at least four separate kinds of evidence: disease-specific molecular requirement and its support; transcript-defined coding length with explicit treatment of missingness; the vector platform assumed by any payload threshold, with its clinical status; and indication-specific clinical evidence, with study population, endpoint and observation duration retained. Unmeasured biological properties should remain unmeasured rather than be treated as failed requirements. This interpretation retains the broader motivation of improving gene therapy assessment while avoiding the claim that an ideal vector has been established.

### Limitations

This retrospective study uses finite, curated snapshots rather than random samples of genetic disease. ClinGen and G2P share literature and curation activities; exact identifier matching may omit equivalent or hierarchically related diseases. The G2P panels overlap and are weighted toward developmental disorders, which is itself part of the ascertainment effect under study.

Confidence and mechanism-support labels measure curation states, not complete experimental evidence. The review of 46 pairs was single-reviewer and targeted; independent adjudication is outstanding. Panel omission changes both available records and the membership of the broader LOF cohort, and cannot isolate a causal panel effect.

MANE Select does not necessarily identify the relevant therapeutic isoform and a few genes remain missing. GO coverage is panel-restricted and the InterPro export lacks a second batch. Unobserved annotations are not negative findings. PMID is a citation proxy; functional associations and attenuation are observational, not causal mediation.

Modeled capacities do not demonstrate delivery. Registry linkage contains known false matches and likely missed records; the direction of bias is unknown. Repeated gene–trial links are clustered. The interval screen cannot establish structural or therapeutic feasibility.

The historical clinical cohort is small, purposively extracted and heterogeneous; some follow-up reports concern different participants. Neither the clinical comparisons nor the logical bounds establish causal treatment effects. The 46 computational checks establish reproducibility against archived inputs rather than source-level or biological validity. The targeted literature assessment cannot establish publication priority; the preliminary case interpretations and clinical classifications require independent adjudication.

## Conclusion

Gene-level mechanism pooling changed molecular labels within a fixed matched disease cohort, and allelic restriction only partly mitigated this change. Improved transcript coverage identified the direction of a coding-length contrast in the strict cohort. In the broader cohort, the contrast was sensitive to developmental-disorders panel inclusion, and specific functional annotations were enriched among longer genes. These observations distinguish annotation granularity, curated cohort composition, numerical accommodation and clinical evidence as separate sources of uncertainty in gene therapy assessment.

## Declarations

### Author contributions (CRediT)

Ernest Achab-Awelana: Conceptualization, Methodology, Software, Data curation, Formal analysis, Investigation, Visualization, Validation, Project administration, Writing – original draft, Writing – review & editing. Emmanuel Kodom Yeboah: Formal analysis, Writing – original draft, Writing – review & editing. Lucy Binnah Owusu Ansah: Formal analysis, Writing – original draft, Writing – review & editing. Christian Tetteh Aryeh: Formal analysis, Writing – original draft, Writing – review & editing. Abednego Essandoh: Formal analysis, Writing – original draft, Writing – review & editing.

### Ethics approval and consent to participate

No individuals were recruited or directly contacted, and the analyses were restricted to publicly released or archived gene–disease curation, transcript and functional annotations, trial registry records and aggregate published clinical information. No identifiable participant-level data were accessed, and no new participant consent was collected.

### Consent for publication

Not applicable; the study contains no identifiable individual participant information.

### Data availability statement

The accompanying reproducibility archive contains the input snapshots, source notebook, analysis scripts, derived data, figures, metadata, file checksums and prior analytical records. The primary resources include ClinGen gene–disease validity and dosage sensitivity records, Gene2Phenotype panel exports (10 December 2026), Ensembl BioMart release 116 MANE Select coding-sequence lengths, Gene Ontology and InterPro annotations, and ClinicalTrials.gov API v2 records. Supplementary Data S1–S4 provide panel-omission results, annotated-background enrichment, reviewed keyword-positive registry records and fixed-cohort missingness, respectively. Supplementary Note 1 describes analyses that cannot yet be fully reproduced or independently adjudicated. The full InterPro model cannot be reproduced without the second annotation batch. A persistent public repository accession has not yet been assigned.

## Acknowledgments

No acknowledgments are reported.

---

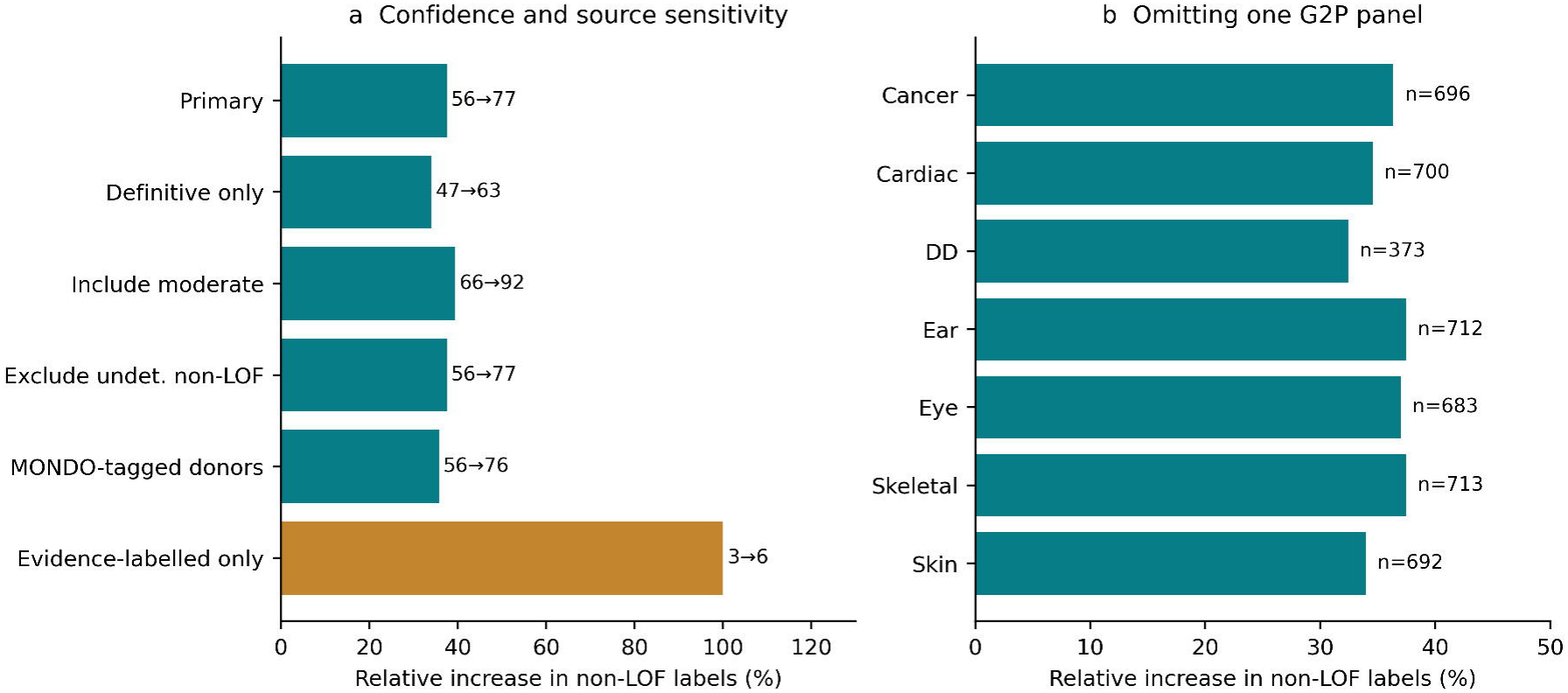

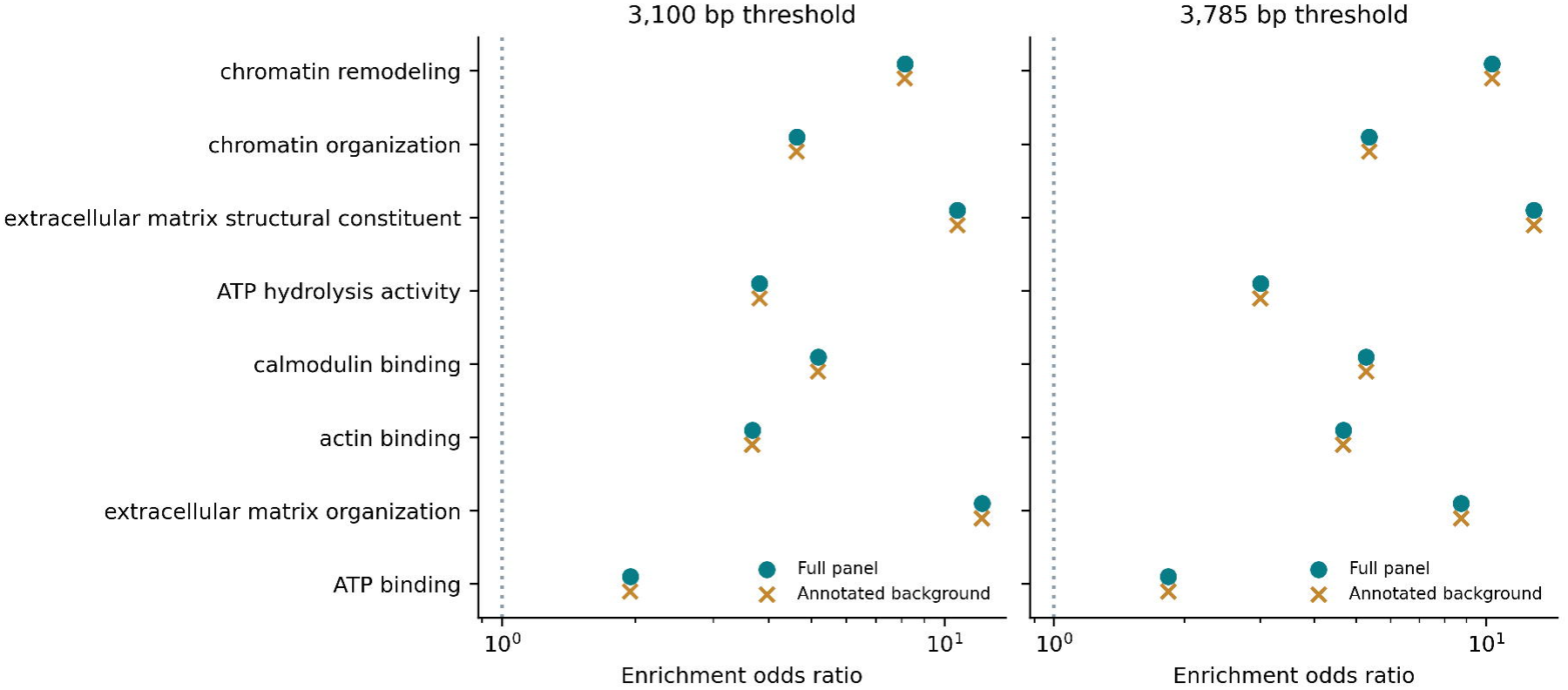

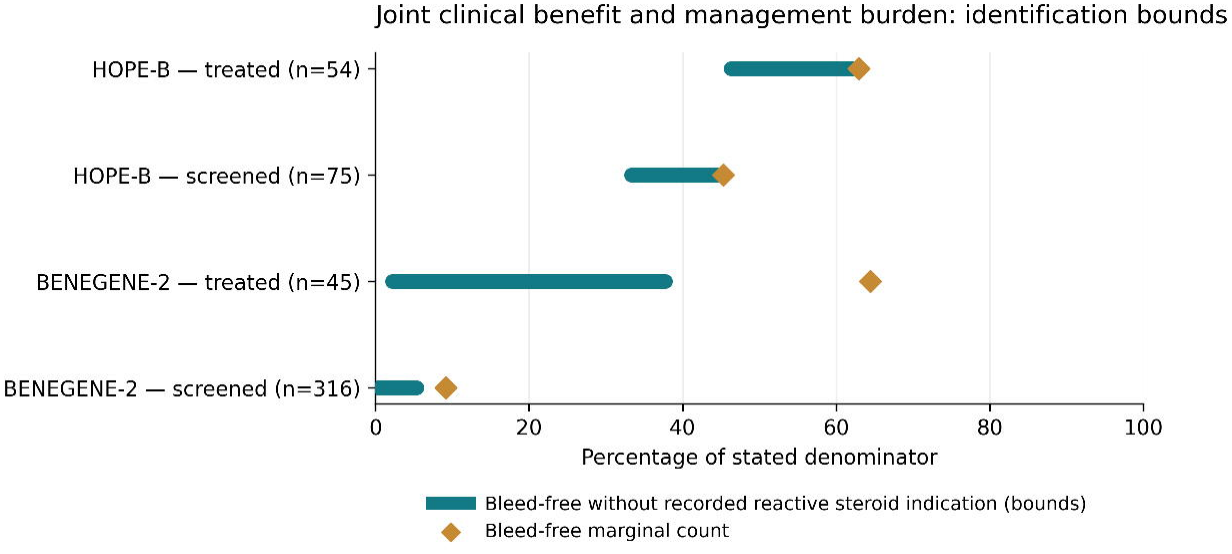

