## Supplementary material for "Beyond gene identity: annotation granularity, coding-length constraints and vector capacity in the assessment of gene therapy requirements": build_supporting_information.py

```
from pathlib import Path
import pandas as pd, numpy as np, shutil, hashlib, zipfile, json
from docx import Document
from docx.shared import Inches, Pt, RGBColor
from docx.enum.text import WD_ALIGN_PARAGRAPH
from docx.enum.table import WD_TABLE_ALIGNMENT, WD_CELL_VERTICAL_ALIGNMENT
from docx.oxml import OxmlElement
from docx.oxml.ns import qn
import matplotlib
matplotlib.use('Agg')
import matplotlib.pyplot as plt
B=Path('/mnt/data'); O=B/'Wiley_Supporting_Information'; O.mkdir(exist_ok=True)
D=O/'supplementary_data'; D.mkdir(exist_ok=True); F=O/'figures'; F.mkdir(exist_ok=True)
A=B/'Publication_Package/analysis'; C=B/'capacity_revision/audit_outputs'; M=B/'capacity_revision/prior_mechanisms'; G=B/'gene_therapy_stage34'; H=B/'Final_Research_Analysis'; S=B/'capacity_revision/gene_therapy_capacity_analysis'
entries=[
('S1','leave_one_panel_out',A/'leave_one_panel_out.csv','Inheritance contrasts after panel omission, at 3,100 and 3,785 bp.'),
('S2','go_annotated_background',A/'go_annotated_background.csv','GO enrichment using only genes with exported MF/BP annotations; both thresholds.'),
('S3','keyword_positive_review',A/'keyword_positive_review.csv','Six positive AAV candidate links; intervention-text review only.'),
('S4','fixed_cohort_missingness',A/'fixed_cohort_missingness.csv','Identical gene populations before and after MANE matching; logical bounds.'),
('S5','exact_pair_full_mane',C/'exact_pair_full_mane.csv','713 exact pairs, mechanism categories and MANE CDS lengths.'),
('S6','allelic_pooling_labels',M/'allelic_pooling_labels.csv','49 added assignments and retention after allelic restriction.'),
('S7','biological_review',M/'combined_review.csv','46 preliminary literature-reviewed pairs with rationales and source URLs.'),
('S8','mechanism_robustness',G/'mechanism_robustness.csv','Confidence, source and support-label sensitivities.'),
('S9','mechanism_panel_omission',G/'leave_panel_out.csv','Mechanism pooling sensitivity after panel omission.'),
('S10','capacity_thresholds',C/'capacity.csv','15 CDS thresholds; panel accommodation and broader G2P inheritance comparisons.'),
('S11','broader_g2p_cohort',C/'g2p_gene_level.csv','1,615 genes, lengths, publication proxy, annotation tags and registry flags.'),
('S12a','go_full_background_3100',C/'go_3100.csv','All 382 eligible terms at 3,100 bp, full panel background.'),
('S12b','go_full_background_3785',C/'go_3785.csv','All 382 eligible terms at 3,785 bp, full panel background.'),
('S13','functional_class_panel',C/'panel_classes.csv','1,667 supplied genes with class tags and CDS lengths.'),
('S14','publication_proxy_strata',C/'era.csv','Stratum-specific statistics; pooled early stratum overlaps first two rows.'),
('S15a','publication_interaction_logcds',C/'era_interaction_logcds.csv','HC3 OLS coefficients on log CDS.'),
('S15b','publication_interaction_logit',C/'era_interaction_logit.csv','Logistic interaction model; odds ratios.'),
('S16','interpro_complete_case',C/'domain_complete_case.csv','Four regression specifications; 967 observed genes.'),
('S17','interval_screen_aggregate',None,'Saved interval-screen aggregate counts; exploratory annotation statistic.'),
('S18','registry_candidate_links',C/'trial_candidates.csv','311 unadjudicated candidate gene–trial links; includes keyword flags.'),
('S19a','clinical_pair_audit',H/'pair_audit.csv','66 unordered pairwise product comparisons.'),
('S19b','clinical_rank_audit',H/'rank_audit.csv','Design-matrix rank before and after family indicators.'),
('S20a','product_evidence_matrix',H/'product_evidence_matrix.csv','Product-level documentation under different evidence definitions.'),
('S20b','comparator_sensitivity',H/'comparator_sensitivity.csv','Nine combinations of comparator and follow-up definitions.'),
('S20c','cohort_scope_sensitivity',B/'Pre_Submission_Review/cohort_scope_sensitivity.csv','Sensitivity excluding Beqvez earlier-cohort follow-up.'),
('S21','joint_outcome_bounds',B/'gene_therapy_stage39/joint_outcome_bounds.csv','Hemophilia B outcome bounds; different observation windows and definitions.'),
('S22','computational_audit',B/'Final_Validation/audit_results.csv','46 archived arithmetic and consistency checks.'),
('S23a','immune_missingness_bounds',B/'gene_therapy_stage40/identified_bounds.csv','Vyjuvek exploratory joint and antibody bounds.'),
('S23b','malignancy_testing_completeness',B/'gene_therapy_stage38/results.csv','Aggregate molecular testing completeness in reported malignancies.'),
('S23c','replication_surveillance',B/'gene_therapy_stage39/surveillance_denominator_audit.csv','Zero-detection denominator sensitivity; samples not independent patients.'),
('S24','source_crosswalk',B/'Pre_Submission_Review/source_crosswalk.csv','Selected clinical source and claim verification.')]
manifest=[]
for num,name,src,desc in entries:
 dest=D/f'Data_{num}_{name}.csv'
 if src: shutil.copy2(src,dest)
 else:
  z=pd.read_csv(S/'results_tables/dual_aav_split_screen.csv'); k=z.groupby('inheritance').clean_split_available.agg(['size','sum']).reset_index();k.columns=['inheritance','screened','positive'];k['percent']=100*k.positive/k.screened;k.to_csv(dest,index=False)
 manifest.append(dict(dataset=num,file='supplementary_data/'+dest.name,rows=len(pd.read_csv(dest)),description=desc,source=str(src.relative_to(B)) if src else 'Derived aggregate from saved dual_aav_split_screen.csv',sha256=hashlib.sha256(dest.read_bytes()).hexdigest()))
pd.DataFrame(manifest).to_csv(O/'data_manifest.csv',index=False)
# Supplementary figures: directly from supplied tables, do not reuse main panels.
plt.rcParams.update({'font.family':'DejaVu Sans','font.size':9,'axes.spines.top':False,'axes.spines.right':False,'axes.titlesize':10,'svg.fonttype':'none'})
teal='#087C88'; gray='#8D9DAA'; gold='#C4872E'
r=pd.read_csv(G/'mechanism_robustness.csv');l=pd.read_csv(G/'leave_panel_out.csv');l['panel']=l.omitted_panel.str.split('_').str[1]
fig,ax=plt.subplots(1,2,figsize=(9,4.0),layout='constrained'); labels=['Primary','Definitive only','Include moderate','Exclude undet. non-LOF','MONDO-tagged donors','Evidence-labelled only'];y=np.arange(len(r));ax[0].barh(y,r.nonlof_relative_increase_percent,color=[teal]*5+[gold]);ax[0].set(yticks=y,yticklabels=labels,xlabel='Relative increase in non-LOF labels (%)',title='a  Confidence and source sensitivity');ax[0].invert_yaxis();ax[0].set_xlim(0,130)
for i,q in enumerate(r.itertuples()):ax[0].text(q.nonlof_relative_increase_percent+1,i,f'{q.pair_nonlof}→{q.gene_nonlof}',va='center',fontsize=8)
y=np.arange(len(l));ax[1].barh(y,l.nonlof_relative_increase_percent,color=teal);ax[1].set(yticks=y,yticklabels=l.panel,xlabel='Relative increase in non-LOF labels (%)',title='b  Omitting one G2P panel');ax[1].invert_yaxis();ax[1].set_xlim(0,50)
for i,q in enumerate(l.itertuples()):ax[1].text(q.nonlof_relative_increase_percent+1,i,f'n={q.exact_matched}',va='center',fontsize=8)
for ext in ['png','svg']:fig.savefig(F/f'Figure_S1.{ext}',dpi=400)
plt.close(fig)
# GO stability: full vs annotated background at both thresholds, selected top terms fixed from 3100 full-background.
g=pd.read_csv(C/'go_3100.csv').sort_values('q'); terms=g.head(8).term.tolist(); annot=pd.read_csv(A/'go_annotated_background.csv');fig,ax=plt.subplots(1,2,figsize=(9,4.0),sharey=True,layout='constrained')
for a,t in zip(ax,[3100,3785]):
 full=pd.read_csv(C/f'go_{t}.csv').set_index('term').loc[terms]; aa=annot[annot.threshold==t].set_index('term').loc[terms];y=np.arange(len(terms));a.scatter(full.OR,y-.10,label='Full panel',color=teal,marker='o');a.scatter(aa.OR,y+.10,label='Annotated background',color=gold,marker='x');a.axvline(1,color=gray,ls=':');a.set(xscale='log',xlabel='Enrichment odds ratio',title=f'{t:,} bp threshold',yticks=y,yticklabels=terms);a.legend(frameon=False,fontsize=7,loc='lower right')
ax[0].invert_yaxis()
for ext in ['png','svg']:fig.savefig(F/f'Figure_S2.{ext}',dpi=400)
plt.close(fig)
# Reuse verified clinical figure as an additional supplement, not a new result.
for ext in ['png','svg']:
 src=B/f'gene_therapy_stage39/joint_outcome_bounds.{ext}'
 if src.exists():shutil.copy2(src,F/f'Figure_S3.{ext}')
# Author and title exact from current manuscript
main=Document(B/'Beyond_Gene_Identity_Wiley_Manuscript.docx'); title=main.paragraphs[0].text; authors=main.paragraphs[1].text
p=Document(); sec=p.sections[0]; sec.top_margin=Inches(.75);sec.bottom_margin=Inches(.7);sec.left_margin=Inches(.8);sec.right_margin=Inches(.8);sec.page_width=Inches(8.27);sec.page_height=Inches(11.69)
styles=p.styles
for name in ['Normal','Heading 1','Heading 2','Caption']:
 st=styles[name];st.font.name='Times New Roman';st.font.color.rgb=RGBColor(0,0,0)
styles['Normal'].font.size=Pt(11);styles['Normal'].paragraph_format.space_after=Pt(6);styles['Normal'].paragraph_format.line_spacing=1.12
styles['Heading 1'].font.size=Pt(14);styles['Heading 1'].font.bold=True;styles['Heading 1'].paragraph_format.space_before=Pt(8);styles['Heading 1'].paragraph_format.space_after=Pt(6)
styles['Heading 2'].font.size=Pt(12);styles['Heading 2'].font.bold=True;styles['Heading 2'].paragraph_format.space_after=Pt(4)
styles['Caption'].font.size=Pt(10);styles['Caption'].font.italic=False;styles['Caption'].paragraph_format.space_after=Pt(6)
head=sec.header.paragraphs[0];head.text='Beyond gene identity | Supporting Information';head.style='Normal';head.runs[0].font.size=Pt(9);head.runs[0].font.italic=True
foot=sec.footer.paragraphs[0];foot.alignment=WD_ALIGN_PARAGRAPH.RIGHT;foot.add_run('Supporting Information  •  S');field=OxmlElement('w:fldSimple');field.set(qn('w:instr'),'PAGE');foot._p.append(field)
def text(s):p.add_paragraph(s)
def h(s):p.add_heading(s,level=1)
def h2(s):p.add_heading(s,level=2)
def cap(s):p.add_paragraph(s,style='Caption')
def table(label,headers,rows,widths=None,note=None):
 a=p.add_paragraph();a.add_run(label).bold=True;a.paragraph_format.keep_with_next=True
 t=p.add_table(rows=1,cols=len(headers));t.alignment=WD_TABLE_ALIGNMENT.CENTER;t.autofit=False
 if widths:
  for col,w in zip(t.columns,widths):col.width=Inches(w)
 for j,v in enumerate(headers):t.rows[0].cells[j].text=str(v)
 for row in rows:
  cells=t.add_row().cells
  for j,v in enumerate(row):cells[j].text=str(v)
 for i,row in enumerate(t.rows):
  trpr=row._tr.get_or_add_trPr();no=OxmlElement('w:cantSplit');trpr.append(no)
  if i==0:el=OxmlElement('w:tblHeader');trpr.append(el)
  for j,c in enumerate(row.cells):
   if widths:c.width=Inches(widths[j])
   c.vertical_alignment=WD_CELL_VERTICAL_ALIGNMENT.CENTER
   for q in c.paragraphs:
    q.paragraph_format.space_after=Pt(2);q.paragraph_format.space_before=Pt(2);q.paragraph_format.line_spacing=1.0
    for run in q.runs:run.font.name='Times New Roman';run.font.size=Pt(9.5);run.bold=(i==0)
   if i==0:
    shade=OxmlElement('w:shd');shade.set(qn('w:fill'),'E8EBED');c._tc.get_or_add_tcPr().append(shade)
 borders=OxmlElement('w:tblBorders');
 for edge in ['top','bottom','insideH']:
  b=OxmlElement('w:'+edge);b.set(qn('w:val'),'single');b.set(qn('w:sz'),'4');b.set(qn('w:color'),'C9CED2');borders.append(b)
 t._tbl.tblPr.append(borders)
 if note:cap(note)
def fig(name,caption,w=6.5):
 p.add_picture(str(F/name),width=Inches(w));p.paragraphs[-1].alignment=WD_ALIGN_PARAGRAPH.CENTER;cap(caption)
def page():p.add_page_break()
def num(v):return f'{v:.3g}'
def ci(o,l,h):return f'{o:.2f} ({l:.2f}–{h:.2f})'
# PAGE 1
z=p.add_paragraph();z.alignment=WD_ALIGN_PARAGRAPH.CENTER;run=z.add_run('SUPPORTING INFORMATION');run.bold=True;run.font.size=Pt(17)
z=p.add_paragraph();z.alignment=WD_ALIGN_PARAGRAPH.CENTER;run=z.add_run(title);run.bold=True;run.font.size=Pt(15)
for s in [authors,main.paragraphs[2].text,main.paragraphs[3].text]:
 z=p.add_paragraph(s);z.alignment=WD_ALIGN_PARAGRAPH.CENTER
h('Scope and contents')
text('This document accompanies the Wiley-formatted original research manuscript. It expands the methods, reports sensitivity analyses and documents source-level and computational limitations. The associated machine-readable data files retain the numerical precision and pair-level provenance of the archived outputs. All analyses are retrospective and exploratory; no new clinical or experimental data were collected for this supplement.')
table('Contents',['Section','Content'],[['Supplementary Methods S1–S3','Cohort definitions, mechanism pooling, length and functional analyses'],['Tables S1–S3; Figure S1','Molecular annotation robustness and biological assessment'],['Tables S4–S6','Fixed-cohort missingness and inheritance / capacity sensitivity'],['Tables S7–S8; Figure S2','Functional enrichment and publication history'],['Supplementary Note 1; Table S9','Incomplete InterPro model and complete-case sensitivity'],['Table S10','Registry linkage and keyword classification'],['Tables S11–S13; Figure S3','Historical clinical evidence and safety context'],['Supplementary Data S1–S24','File inventory, data provenance and reproducibility']], [1.9,4.7])
text('Abbreviations: AAV, adeno-associated virus; CDS, coding sequence; DD, developmental disorders; ECM, extracellular matrix; G2P, Gene2Phenotype; GO, Gene Ontology; LOF, loss of function; MANE, Matched Annotation from NCBI and EMBL-EBI; OR, odds ratio; PMID, PubMed identifier; pp, percentage points; FDR, false discovery rate.')
# PAGE 2
page();h('Supplementary Methods S1. Cohorts and mechanism annotation')
text('The seven G2P panels were deduplicated by identical rows; definitive and strong records were retained. ClinGen validity assertions were collapsed to distinct HGNC–MONDO relationships. Gene-only and exact gene–disease matching were distinct operations. Exact matching was lexical after identifier normalization, not ontology-equivalence adjudication. The primary mechanism comparison fixes the 713 exact pairs.')
text('For a target relationship i, Dᵢ is the set of specified disease-level annotations and Pᵢ the corresponding pooled set. An additional label belongs to Pᵢ minus Dᵢ; a pair is affected if this difference is nonempty. Specified categories are LOF, gain of function, dominant negative and undetermined non-LOF. Unspecified mechanism records remain in denominators. Non-LOF flags are nonexclusive with LOF flags. The allele-restricted union includes only donors sharing an original allelic-requirement category with a target record. The 49 unrestricted additions are preserved in Data S6; Data S7 provides the preliminary literature rationale for all 46 affected pairs.')
h('Supplementary Methods S2. Coding-length and functional analyses')
text('The supplied 1,667-gene panel is not an exhaustive replacement-amenable set. The archived proxy (high-evidence gene assertion plus any-confidence AR assertion or gene-level HI3) is reproduced for all 1,667 genes; restricting AR assertions to high evidence retains 1,643 genes. MANE lengths were joined by gene symbol using the supplied BioMart release 116 export; records lacking a length or symbol were excluded and duplicate symbols retained the last exported row. No alternative disease-relevant isoforms were imputed. The fixed cohort (331 monoallelic and 1,174 biallelic) requires one distinct original allelic/mechanism combination; the broader cohort retains recognized autosomal LOF, GOF and dominant-negative labels, combines the latter two, and requires one remaining class. The broader length-observed population comprises 370 and 1,245 genes. Removing a G2P panel rebuilds that broader cohort rather than simply deleting its unique genes.')
text('Exceedance is defined strictly as CDS > threshold. For x observed exceedances among N eligible genes with m missing lengths, the proportion is bounded by x/N and (x+m)/N. Group-difference bounds use opposite group extrema. Fisher tests and Wald log-OR intervals are nominal, with 0.5 cell correction for interval calculation when needed. GO molecular-function and biological-process terms present in at least 12 panel genes were tested using one-sided Fisher tests; BH correction was performed across all eligible terms separately at each threshold. Annotation-positive sensitivity excludes only genes without any exported MF/BP term. The minimum cited PMID is a publication-history proxy, not a verified first-report date.')
h('Supplementary Methods S3. Clinical evidence and reproducibility')
text('Candidate registry associations use archived intervention-text linkage and keyword classification. The historical clinical cohort, comparator definitions and observation horizons are analyst-selected. Product-level documentation is distinct from participant-level joint outcomes. Source and code provenance, complete CSV outputs and data limitations are documented in the accompanying archive. Computational checks are not independent adjudication of the literature.')
# PAGE 3
page();h('Mechanism annotation sensitivity')
r=pd.read_csv(G/'mechanism_robustness.csv');table('Table S1. Confidence and source-definition robustness.',['Scenario','Exact pairs','Disease non-LOF','Pooled non-LOF','Added pairs','Relative change'],[[a,b,c,d,e,f'{f:.1f}%'] for a,b,c,d,e,f in zip(labels,r.exact_matched,r.pair_nonlof,r.gene_nonlof,r.added,r.nonlof_relative_increase_percent)],[2.0,.75,.9,.9,.85,1.0], 'The evidence-labelled subset contains only three disease-level non-LOF pairs; its relative change is unstable. See Data S8. The matched population changes with confidence thresholds.')
l=pd.read_csv(G/'leave_panel_out.csv');l['panel']=l.omitted_panel.str.split('_').str[1];table('Table S2. Leave-one-panel-out mechanism sensitivity.',['Omitted panel','Exact pairs','Disease non-LOF','Pooled non-LOF','Added pairs','Relative change'],[[q.panel,q.exact_matched,q.pair_nonlof,q.gene_nonlof,q.added,f'{q.nonlof_relative_increase_percent:.1f}%'] for q in l.itertuples()],[1.7,.85,1,1,1,.85], 'All cohorts overlap; these are sensitivity analyses, not independent replications. Data S9.')
r=pd.read_csv(M/'review_filter_summary.csv');table('Table S3. Literature assessment and allele-restriction outcome.',['Preliminary status','Pairs','All removed','Partly removed','All retained'],[[q.status,q.pairs,q.all_removed,q.partially_removed,q.all_retained] for q in r.itertuples()],[3.1,.7,.95,.95,.95], 'All 46 affected pairs were reviewed by one reviewer in two rounds. These categories are pair-level interpretations, not adjudicated error rates. Data S6–S7.')
# PAGE 4
page();h('Supplementary Figure S1. Robustness of mechanism pooling')
fig('Figure_S1.png','Figure S1. (a) Relative change in non-LOF annotations under confidence/source variants. Text gives baseline and pooled counts. The gold bar identifies the sparse evidence-labelled subset. (b) Panel-omission sensitivity; n is the number of exact matched pairs. Relative changes are calculated from the disease-specific non-LOF denominator. Data S8–S9.')
text('The primary non-LOF count rose from 56 to 77 (21 additional pairs; 2.95 percentage points of the 713 pairs). Of those 21, 16 had a disease-level LOF annotation and five had no specified mechanism. The allele-matched count was 71. The preliminary literature assessment supported a distinction between disease mechanisms in 24 relationships, supported an additional target mechanism in seven, and left 15 unresolved or nuanced. The full pair-level data and donor labels are supplied separately; the interpretations should not be used as a validated classification error rate.')
# PAGE 5
page();h('Coding-length completeness and threshold sensitivity')
r=pd.read_csv(A/'fixed_cohort_missingness.csv');table('Table S4. Fixed-cohort missingness at 3,100 bp.',['Group / source','N','Observed','Above','Complete-case %','Full-group bounds (%)'],[[('Monoallelic' if q.group.startswith('mono') else 'Biallelic')+' / '+q.source,q.n,q.observed,q.over,f'{100*q.complete:.2f}',f'{100*q.lower:.2f}–{100*q.upper:.2f}'] for q in r.itertuples()],[2.0,.55,.7,.65,1.25,1.45], 'Same genes before and after MANE matching; differences bounded at −31.82 to +55.80 pp (panel) and +12.15 to +13.22 pp (MANE). These are logical bounds, not confidence intervals. Data S4.')
z=pd.read_csv(C/'capacity.csv');z=z[z.threshold.isin([2685,3100,3785,4180,7270,8000,9200,37000,150000])];table('Table S5. Numerical thresholds and broader-cohort inheritance contrasts.',['CDS budget (bp)','Panel within / 1,667','Mono above / 370','Bi above / 1,245','OR (95% CI)'],[[f'{q.threshold:,}',q.fit,q.over1,q.over0,ci(q.OR,q.low,q.high) if np.isfinite(q.OR) and q.over1+q.over0>0 else 'Not estimable'] for q in z.itertuples()],[1.2,1.4,1.25,1.25,1.55], 'Thresholds are arithmetic scenarios rather than measured product-specific capacities. At the largest thresholds, sparse or absent events limit inference. Data S10 contains all 15 thresholds and nominal P values; no inference is drawn from zero-event contrasts.')
l=pd.read_csv(A/'leave_one_panel_out.csv',keep_default_na=False);ll=l[l.omitted.isin(['None','DD'])];table('Table S6. Developmental-disorders panel omission.',['Omission','Budget (bp)','Mono above / n','Bi above / n','OR (95% CI)','P'],[[q.omitted,q.threshold,f'{q.above_mono}/{q.n_mono}',f'{q.above_bi}/{q.n_bi}',ci(q.OR,q.CI_low,q.CI_high),num(q.p)] for q in ll.itertuples()],[.8,.85,1.15,1.15,1.6,.9], 'DD omission changes cohort membership and classification. It does not establish equivalence or prove a causal ascertainment mechanism. Data S1 includes all omissions.')
# PAGE 6
page();h('Functional enrichment and publication-history associations')
g=pd.read_csv(C/'go_3100.csv').sort_values('q').head(8);a=pd.read_csv(A/'go_annotated_background.csv');a=a[a.threshold==3100].set_index('term');table('Table S7. Selected GO enrichment results at 3,100 bp.',['GO term','Full OR','Full q','Annotated OR','Annotated q'],[[q.term,f'{q.OR:.2f}',num(q.q),f'{a.loc[q.term,"OR"]:.2f}',num(a.loc[q.term,"q"])] for q in g.itertuples()],[2.8,.8,1.0,.9,1.1], 'Eight terms selected by lowest adjusted q in the full-background analysis for display. All 382 prevalence-eligible terms per threshold are retained in Data S2 and S12a–b. Full panel n = 1,667; annotation-positive background n = 1,665.')
e=pd.read_csv(C/'era.csv');table('Table S8. Publication-proxy strata and formal interaction.',['PMID stratum','Mono n / median bp','Bi n / median bp','Rank-biserial r','P'],[[q.era,f'{q.n1} / {q.median1:,.1f}',f'{q.n0} / {q.median0:,.1f}',f'{q.r:.3f}',num(q.p_two_sided)] for q in e.itertuples()],[1.25,1.5,1.5,1.25,1.0], 'The pooled early stratum (<20M) overlaps the first two rows. These are earliest-cited-publication strata, not validated disease-discovery dates. Data S14.')
text('The inheritance-by-late-stratum coefficient on log CDS is 0.300 (HC3 95% CI 0.122–0.479; P = 0.00099). The interaction OR for exceeding 3,785 bp is 1.56 (95% CI 0.87–2.80; P = 0.137). The continuous interaction supports a publication-history association; the binary model does not establish a statistically clear interaction. Neither demonstrates a sequencing-technology mechanism. Complete coefficient tables are in Data S15a–b.')
# PAGE 7
page();h('Supplementary Figure S2. Functional-background sensitivity')
fig('Figure_S2.png','Figure S2. Enrichment odds ratios for the eight terms with the smallest q at 3,100 bp in the full panel. The same terms are shown at 3,100 and 3,785 bp, comparing full-panel and annotation-positive backgrounds. Point estimates nearly overlap. The complete multiplicity-adjusted results are provided in Data S2 and S12a–b; the figure is a display subset, not a new hypothesis test.')
text('Functional class definitions are operational GO-tag sets and not exhaustive biological protein classes. Missing annotation cannot be equated with absence of a function. The export is restricted to the selected ClinGen panel, so absence of a chromatin tag in the wider G2P cohort can reflect missing coverage. Accordingly, model attenuation after removing or adjusting for observed tags is descriptive and not causal mediation.')
# PAGE 8
page();h('Supplementary Note 1. Exploratory and incomplete analyses')
h2('InterPro annotation counts: observed export versus source notebook')
d=pd.read_csv(C/'domain_complete_case.csv');d=d[d.term=='dominant'];table('Table S9. Inheritance association in the 967-gene complete-case export.',['Model','n','Inheritance OR (95% CI)','P'],[[q.model.replace('over ~ dominant','Inheritance').replace('logipr','log accession count').replace('chrom','observed chromatin tag'),q.n,ci(q.OR,q.low,q.high),num(q.p)] for q in d.itertuples()],[3.15,.65,1.85,.95], 'Binary outcome: CDS >3,785 bp. Available InterPro export: 193/370 monoallelic and 774/1,245 biallelic genes. Full coefficients in Data S16. Distinct accessions are annotation proxies, not independent structural domains.')
text('The source notebook reports a larger model of 1,612 genes after a second InterPro batch, which is absent from the supplied export. The reported inheritance OR is 2.02 (95% CI 1.53–2.67) before adjustment, 1.70 after count adjustment, 1.66 after chromatin-tag adjustment and 1.45 (1.05–1.99) with both (reported 48% attenuation of the log OR). It also reports Spearman r = 0.452 between count and CDS and median counts of six and five. These estimates are preserved as notebook-reported, not independently reproduced primary results. The available-export correlation is 0.475. Coverage selection and annotation density preclude extrapolation or causal interpretation.')
h2('Archived interval-screen summary')
text('The source screen included 202 of 203 genes in the nominal intermediate coding-length range. The saved main flags reproduce 80/202 (39.6%) positive annotations: 31/70 monoallelic and 49/132 biallelic. The notebook additionally reports 39/202 (19.3%) with broad annotations retained and 17.8–43.1% across other settings. These are exploratory annotation-coverage summaries, not experimentally verified protein reconstitution. Only the saved aggregate counts are supplied as Data S17.')
h2('Registry keyword sensitivity')
text('The archived nominal Fisher calculations were 6/21 versus 0/86 at gene–trial-link level (P ≈ 3.0 × 10⁻⁵) and 2/10 versus 0/45 at gene level (P = 0.0303). Repeated links are not independent, and candidate linkage and negative keyword classifications are unadjudicated. Neither P value is confirmatory evidence of a general platform-selection strategy. Data S3 and S18 retain the supporting records.')
# PAGE 9
page();h('Registry linkage: evidence audit')
t=pd.read_csv(C/'trial_candidates.csv');pos=t[t.aav & t.keyword];table('Table S10. Six keyword-positive AAV candidate links.',['Gene','NCT identifier','Archived registry title'],[[q.gene,q.nct,q.title] for q in pos.itertuples()],[.65,1.25,4.7], 'All six contain explicit shortened-construct wording in the archived intervention descriptions. Positive wording is not evidence of functional efficacy. See Data S3 and S18.')
text('The panel-restricted candidate linkage contains 100 genes and 311 gene–trial links, spanning 274 distinct trial identifiers. Of the 1,376 within-budget panel genes, 85 had a candidate link; of the 291 above-budget genes, 15 had a candidate link (OR 0.83; nominal P = 0.588). These counts are conditional on the text linkage and do not establish trial absence.')
text('Examples of incorrect candidate linkage include RP1 matched to an oncolytic HSV intervention called RP1 rather than an RP1 disease gene therapy (NCT04349436), and KIDINS220 matched to an AdV-tk pancreatic cancer intervention (NCT00638612). The archived linkage universe is the selected panel, not the complete G2P cohort. Candidate links naming other modalities may be present; no negative link or keyword is assumed to indicate absence of a therapeutic program or a full-length construct. Systematic manual adjudication remains outstanding.')
# PAGE 10
page();h('Historical clinical evidence and uncertainty')
x=pd.read_csv(H/'pair_summary.csv');table('Table S11. Unordered comparisons of inherited-disease products.',['Pair group','Total','Shared indication','Shared gene','Shared endpoint','Shared design'],[[q.pair_group,q.total,q.same_disease,q.same_gene,q.same_domain,q.same_design] for q in x.itertuples()],[1.4,.6,1.2,1.0,1.2,1.2], 'The selected 12-product cohort is historical and not an exhaustive current inventory. Family indicators add zero rank after gene or broad-indication adjustment. See Data S19a–b.')
r=pd.read_csv(B/'Pre_Submission_Review/cohort_scope_sensitivity.csv');r=r[r.comparator_scenario.str.contains('within')];table('Table S12. Broadest comparator rule: sensitivity to earlier-cohort follow-up.',['Follow-up source scenario','Product-level count','Excluding Beqvez earlier cohort'],[[q.source_scenario,q.product_level_count,q.excluding_beqvez_earlier_cohort] for q in r.itertuples()],[3.2,1.5,1.9], 'Counts are product-level documentation, not jointly observed individual clinical performance. Data S20a–c include all comparator and follow-up scenarios.')
r=pd.read_csv(B/'gene_therapy_stage39/joint_outcome_bounds.csv');r=r[r.denominator=='treated'];table('Table S13. Logical joint-outcome bounds in selected hemophilia B reports.',['Study','Treated n','Bleed-free','Reactive steroid','Joint n','Joint %'],[[q.study,q.N,q.bleed_free_count,q.reactive_steroid_count,f'{q.joint_min}–{q.joint_max}',f'{q.joint_min_pct:.1f}–{q.joint_max_pct:.1f}'] for q in r.itertuples()],[1.15,.8,1.05,1.35,1.0,1.25], 'The intersection is bleed-free and without recorded indication-specific reactive steroid use. HOPE-B months 7–18; BENEGENE-2 week 12 through month 15. Clinical definitions differ. The bounds are not confidence intervals or comparative treatment effects. Data S21.')
text('Supplementary safety context (Data S23a–c): matched antibody samples were available for 18 of 31 Vyjuvek participants, with 13 positive; the full-cohort positivity fraction is bounded at 13/31 to 26/31. In a separate aggregate malignancy report, 19 of 38 cases had documented molecular testing and seven were classified positive; positivity does not establish insertional causation. Zero detections in replication surveillance cannot establish zero risk, and repeated samples cannot be treated as independent participants. These are historical exploratory analyses, not primary molecular findings.')
# PAGE 11
page();h('Supplementary Figure S3. Clinical identification bounds')
fig('Figure_S3.png','Figure S3. Archived logical bounds for the joint bleeding-free outcome without recorded indication-specific reactive steroid use under treated and screened denominators. The clinical study windows and definitions differ. Bounds are computed from reported marginal counts and do not describe comparative efficacy. Data S21. See main manuscript references 31–34 for clinical source context.',6.3)
text('For B bleed-free participants and S participants receiving the specified reactive steroids among N treated, the joint count is bounded by max(0, B − S) and min(B, N − S). Screened-denominator calculations describe the documented joint outcome within the treatment pathway, not the outcome that would have occurred if all screened participants had been treated. Earlier safety and immunogenicity analyses are supplied as context only.')
# PAGE 12/13 inventory
page();h('Supplementary Data inventory')
text('Data S1–S4 are named as cited in the main manuscript. Subsequent data files supply the full audit trail for the supplemental tables and figures. Each file is available in the accompanying ZIP; data_manifest.csv records original source paths, row counts and SHA-256 checksums.')
for ix,subset in enumerate([manifest[:15],manifest[15:]]):
 if ix:page();h('Supplementary Data inventory (continued)')
 table('Machine-readable supporting datasets' if not ix else 'Additional analytical and clinical datasets',['Data','Rows','Contents'],[[q['dataset'],q['rows'],q['description']] for q in subset],[.65,.65,5.3])
 if ix:
  h2('Data and code availability')
  text('The supplementary ZIP contains the numbered CSV files, figures, source notes, selected reproducibility scripts and their input snapshots. The complete historical archive remains separate. The supplied InterPro export lacks the second batch; registry candidates and biological review are not independently adjudicated. Source redistribution conditions and a permanent repository accession should be confirmed before public release. The main manuscript is unchanged.')
# Save
out=B/'Beyond_Gene_Identity_Wiley_Supporting_Information.docx';p.save(out);shutil.copy2(out,O/out.name)
# copy relevant archived scripts and source inputs in original relative layouts (no old unrelated manuscripts).
R=O/'reproducibility';R.mkdir(exist_ok=True)
for path in [B/'capacity_revision/audit.py', B/'capacity_revision/requirements.txt',B/'Publication_Package/analysis/robustness.py',B/'Publication_Package/analysis/prepare_submission.py',B/'Beyond_Gene_Identity_Unified_Revised.docx',B/'Final_Validation/audit.py',B/'Final_Validation/README.md',B/'Final_Validation/input_hashes.sha256']:
 dst=R/path.relative_to(B);dst.parent.mkdir(parents=True,exist_ok=True);shutil.copy2(path,dst)
for path in [B/'capacity_revision/G2P',B/'capacity_revision/prior_mechanisms',B/'capacity_revision/gene_therapy_capacity_analysis/data_sources',B/'capacity_revision/gene_therapy_capacity_analysis/results_tables',B/'capacity_revision/gene_therapy_capacity_analysis/provenance',B/'Final_Validation/inputs',B/'Publication_Package/analysis']:
 shutil.copytree(path,R/path.relative_to(B),dirs_exist_ok=True)
for path in [B/'Publication_Package/SUPPLEMENTARY_NOTE_1.md',B/'capacity_revision/audit.log',B/'Pre_Submission_Review/REVIEW.md',B/'Final_Validation/VALIDATION_REPORT.md']:
 dst=O/'source_notes'/path.name;dst.parent.mkdir(exist_ok=True);shutil.copy2(path,dst)
(O/'README.md').write_text('''# Wiley Supporting Information — Beyond gene identity\n\nThe Word document is the human-readable supporting information. `supplementary_data/` contains the numbered data files; S1–S4 correspond exactly to the main manuscript. `data_manifest.csv` maps all files to their archived source and SHA-256 digest. `figures/` contains the separate supplementary figures (PNG and SVG when available). The source notes document incompletely reproduced or adjudicated analyses.\n\n## Reproducibility\nThe selected inputs and original scripts retain their relative paths under `reproducibility/`. From that directory, install the versions in `capacity_revision/requirements.txt`, then run `python capacity_revision/audit.py`, `python Publication_Package/analysis/robustness.py capacity_revision`, and `python Publication_Package/analysis/prepare_submission.py .`. The last command regenerates the earlier journal-neutral manuscript and fixed-cohort analysis; it does not overwrite the delivered Wiley manuscript. `python Final_Validation/audit.py` is the archived arithmetic check (see its README for invocation). The original notebook contains an incomplete second InterPro batch and is not a fully reproducible workflow; registry candidate links have not been comprehensively adjudicated. The final full historical research archive is maintained separately.\n\nThis is a journal-neutral Wiley-style supporting-information package, not a guarantee of journal acceptance. Before public deposit, confirm redistribution terms and permanent repository accession.\n''')
# record supplemental build source separately, avoid implying it is portable outside full research tree.
shutil.copy2(Path(__file__),O/'build_supporting_information.py')
# checksum package members
(O/'SHA256SUMS.txt').write_text(''.join(f'{hashlib.sha256(x.read_bytes()).hexdigest()}  {x.relative_to(O)}\n' for x in sorted(O.rglob('*')) if x.is_file() and x.name!='SHA256SUMS.txt'))
print(out, 'files',len(manifest), 'tables',len(p.tables),'figures',len(p.inline_shapes))
```
