## Supplementary material for "Beyond gene identity: annotation granularity, coding-length constraints and vector capacity in the assessment of gene therapy requirements": README.md

# Wiley Supporting Information — Beyond gene identity

The Word document is the human-readable supporting information. `supplementary_data/` contains the numbered data files; S1–S4 correspond exactly to the main manuscript. `data_manifest.csv` maps all files to their archived source and SHA-256 digest. `figures/` contains the separate supplementary figures (PNG and SVG when available). The source notes document incompletely reproduced or adjudicated analyses.

## Reproducibility
The selected inputs and original scripts retain their relative paths under `reproducibility/`. From that directory, install the versions in `capacity_revision/requirements.txt`, then run `python capacity_revision/audit.py`, `python Publication_Package/analysis/robustness.py capacity_revision`, and `python Publication_Package/analysis/prepare_submission.py .`. The last command regenerates the earlier journal-neutral manuscript and fixed-cohort analysis; it does not overwrite the delivered Wiley manuscript. `python Final_Validation/audit.py` is the archived arithmetic check (see its README for invocation). The original notebook contains an incomplete second InterPro batch and is not a fully reproducible workflow; registry candidate links have not been comprehensively adjudicated. The final full historical research archive is maintained separately.

This is a journal-neutral Wiley-style supporting-information package, not a guarantee of journal acceptance. Before public deposit, confirm redistribution terms and permanent repository accession.

The historical hemophilia input is retained as archived. For BENEGENE-2, the bleeding-free observation window is week 12 through month 15, as corrected in the final manuscript and Table S13. The supporting-document build script is retained for provenance and assumes the full original project tree; it is not a standalone reproduction script.
