## Supplementary material for "Beyond gene identity: annotation granularity, coding-length constraints and vector capacity in the assessment of gene therapy requirements": Beyond_Gene_Identity_Unified_Revised.docx

Original research • Retrospective computational analysis

10 December 2026

*Author and affiliation details pending confirmation.*

### Abstract

**Background:** Gene-level annotations and coding-sequence length are frequently used to inform gene therapy assessment, but neither alone captures the molecular requirements of a particular disorder. We quantified how annotation granularity, missing coding-length data, vector capacity assumptions and clinical evidence definitions influence interpretation of therapeutic requirements.

**Methods:** ClinGen and seven Gene2Phenotype (G2P) panels were integrated by exact gene and disease identifiers. Disease-specific mechanism assignments were compared with unrestricted and allelic-matched pooling; additions received preliminary literature assessment. Archived MANE Select coding sequences were matched to a fixed inheritance cohort; a broader LOF cohort supported functional and publication-proxy analyses. Numerical vector-capacity scenarios, exploratory registry linkage and historical clinical evidence contextualised the genomic findings.

**Results:** Among 713 exact matches, unrestricted pooling added 49 labels to 46 pairs, increasing non-LOF labelling from 56 to 77 (37.5%); allelic matching reduced this to 71, with 16 of 24 distinction-supported pairs remaining affected. Holding the strictly classified cohort fixed, MANE matching narrowed the logical bounds on the monoallelic–biallelic difference in exceedance of 3.1 kb from −31.82 to +55.80 percentage points to +12.15 to +13.22 points. In a broader LOF cohort, 98/370 monoallelic and 187/1,245 biallelic genes exceeded 3,785 bp (OR 2.04, 95% CI 1.54–2.69). Chromatin remodeling and extracellular matrix constituent annotations were enriched above 3.1 kb (OR 8.14 and 10.70; adjusted q = 2.09 × 10⁻¹⁰ and 4.67 × 10⁻⁶). A formal interaction supported differences in log CDS across publication-proxy strata (P = 0.00099), but the binary interaction was imprecise (P = 0.137). In the selected 1,667-gene panel, 82.5% fit the 3,785-bp scenario; registry linkage remained exploratory.

**Conclusions:** Annotation granularity alters apparent molecular requirements. Coding-length constraints differ across curated inheritance groups and functional annotations, with associations varying across publication-proxy strata. Numerical fit, molecular suitability and clinical translation are distinct. These findings motivate disease-specific, provenance-aware assessment rather than binary claims of therapeutic feasibility.

**Keywords:** gene therapy; molecular mechanism; gene–disease relationships; ClinGen; Gene2Phenotype; coding sequence; vector capacity; annotation sensitivity; clinical evidence.

### Introduction

The clinical rationale for genetic intervention depends on the molecular consequence of disease-associated variation. A disorder associated with reduced functional gene product may have different requirements from one associated with altered or increased activity, even when both are linked to the same gene. ClinGen disease delineation and G2P curation explicitly recognize differences in inheritance, phenotypes and molecular mechanisms [1–4]. Disease-specific therapeutic prioritization is also established in GENE TARGET and related multidimensional frameworks [5–7]. The question addressed here is therefore not whether molecular mechanism matters, but how much the apparent distribution of molecular requirements changes when information is aggregated across disorders.

Coding-sequence length is another measurable dimension of genetic intervention. Numerical payload thresholds permit transparent sensitivity analysis, but do not account for transcript choice, regulatory requirements, delivery, expression or clinical suitability. A curated length panel can also introduce ascertainment and selection biases when used to compare disease groups. These limitations are particularly relevant when using public resources to estimate the breadth of possible gene-replacement applications.

Missing coding lengths can make group contrasts unidentifiable without assumptions. A second issue is that any numerical threshold encodes a specific capacity scenario. AAV and other viral vector systems differ in nominal cargo space and biological and clinical properties [20–26]; numerical fit cannot establish delivery feasibility.

#### Vector capacity ladder

Payload thresholds were sourced to primary measurements rather than assumed. Dong and colleagues assayed DNA content of AAV particles across a size series and reported an optimal vector size of 4.1 to 4.9 kb, with packaging possible to 5.2 kb at sharply reduced efficiency [20]. Wu and colleagues examined vectors from 4.7 to 8.7 kb across AAV2, AAV5 and AAV8 capsids and found packaged genomes never exceeded 5.2 kb regardless of construct or capsid [21]. Taking 4.9 kb as the usable genome and subtracting inverted terminal repeats (2 × 145 bp), polyadenylation signal and promoter gives coding-sequence budgets of 2,685 bp (CAG promoter), 3,785 bp (CMV promoter) and 4,180 bp (minimal cassette). Dual AAV was modelled as twice the CMV budget less a 300 bp recombination overlap. For lentivirus a practical budget of 8,000 bp was used; Hirch and colleagues packaged the 9.2 kb *ATM* coding sequence in lentiviral and gammaretroviral particles, with titres falling as transgene size rose [22]. Helper-dependent adenoviral cloning capacity was taken as 37 kb [23,24] and the HSV-1 amplicon as approximately 150 kb, the size of the virus genome [25,26].

All figures are modeled numerical budgets, not measured therapeutic performance. Clinical maturity is a separate contextual field; the dual-vector scenario is investigational rather than a licensed product. Larger-capacity scenarios do not imply comparable approved in vivo replacement.

#### Exploratory InterPro annotation analysis

Distinct InterPro accessions were treated as annotation-count proxies, not structural domain counts [30]. The exported table covers 967 of 1,615 broader-cohort genes. Complete-case logistic models included inheritance, log(1 + accession count), observed chromatin tag and their combinations. The larger notebook model relied on a second annotation batch absent from the export. Saved interval-screen flags were counted as exploratory annotation statistics, not evidence of functional construct reconstitution.

#### Trial linkage

Trial records came from the ClinicalTrials.gov API v2 (9,854 studies). An initial linkage matching gene symbols and aliases against titles and summaries proved unreliable: the alias set contains 1,011 terms of three characters or fewer, and disease abbreviations coincide with gene symbols. It was discarded; the specific failures are reported in the Results. The linkage used here matches against intervention names and descriptions only, requiring the official symbol or an alias of at least four characters that is not a bare alphabetic short code. Vector platform was read from title, summary and intervention text by keyword. Exon-skipping, antisense, editing, observational and genetic-testing studies were excluded. Shortened or split constructs were detected by keyword in the same fields. The linkage was built from the ClinGen panel; unmatched G2P-only genes cannot be interpreted as having no trials. Residual false matches were identified and candidate gene–trial links were also examined at the distinct-gene level.

#### Supporting clinical analysis

We retained the historical 2017–2024 US cohort of 21 products from the earlier project; 12 inherited-disease products were used in detailed comparisons. The cohort is not a current exhaustive inventory. All unordered pairs were compared for vector family, gene, broad indication, endpoint domain and selected study design. Design-matrix rank increments were evaluated after adding family indicators to categorical gene or indication indicators. Product-level documentation of a finite initial course, broad age representation, an observation horizon of at least five years and comparative evidence was evaluated under three comparator definitions (randomized only, adding external natural-history controls, and adding within-patient comparisons) and three follow-up source selections. Documentation may refer to different cohorts of the same product. This does not measure joint clinical performance or equate different study designs.

For selected clinical outcomes reported only as marginal counts, the intersection of two events with counts a and b in a common denominator N was bounded by max(0, a+b−N) and min(a,b). Earlier clinical safety, immune-management and surveillance analyses were retained as supplementary context. Clinical reports were purposively extracted rather than identified through a registered systematic search; the estimates are conditional on the archived classifications.

#### Statistics

Proportions were compared by Fisher exact test and distributions by Mann-Whitney U. Odds ratio intervals are Wald intervals on the log odds ratio, with Haldane correction in enrichment analyses. Gene Ontology enrichment used Fisher exact tests, Benjamini-Hochberg controlled. Logistic models were fitted by Newton-Raphson. The enrichment correction included 382 eligible terms per threshold. Other tests are exploratory and nominal; repeated gene–trial links are not independent. Interaction models are described above.

#### Reproducibility and evidence verification

Archived inputs, scripts, derived outputs and SHA-256 manifests are preserved. A separate implementation passed 46 arithmetic and consistency checks against archived results. This confirms computational consistency, not independent review of the curation decisions or clinical extractions. The transcript, ontology, vector-capacity and trial retrievals performed for this version are recorded in a computational notebook with every cell and output, and the derived tables are released alongside it. Targeted literature searches examined overlap with existing frameworks and source claims; they were not exhaustive. A subsequent export audit identified a missing InterPro batch and residual registry errors. The notebook is not a fully portable workflow. The fixed-cohort correction is separately archived.

### Results

#### 1. Disease-identity matching reduces apparent annotation overlap

The seven G2P exports comprised 5,022 rows, reduced to 3,861 unique records after removal of 1,161 identical duplicates. Of these, 2,929 definitive/strong records represented 2,458 HGNC identifiers. Among the high-confidence records, 1,980 had a LOF label, 166 gain of function, 107 dominant negative, seven undetermined non-LOF and 669 undetermined. Only 87 records had both a specified category and an explicit evidence support label. Seventy-nine genes carried more than one specified mechanism across records.

ClinGen contained 2,404 high-evidence distinct HGNC–MONDO pairs representing 2,197 genes. Of these, 1,714 (71.3%) shared a gene with high-confidence G2P, but only 713 (29.7%) shared both gene and disease identifiers, a 58.4% relative reduction in the number of matches. Within the 713 exact pairs, 706 had a coarse inheritance-compatible annotation, 620 additionally had a specified mechanism, and 21 met the further evidence-label condition (Fig. 1a). This is an annotation-overlap analysis, not a measure of agreement about biological truth or disease coverage.

#### 2. Gene-level pooling changes molecular mechanism assignment

Of the 713 exact-matched pairs, 627 had at least one specified disease-level category. Unrestricted gene pooling added 49 specified assignments across 46 pairs (6.45%): 32 already had a specified category and 14 acquired their first specified label. LOF-labelled pairs increased from 576 to 599 (+4.0%); non-LOF-labelled pairs increased from 56 to 77 (+37.5%, or 2.95 percentage points of all matched pairs). Among the 21 pairs newly assigned non-LOF, 16 previously had a LOF label and five had no specified category (Fig. 1b,c). These groups are not mutually exclusive mechanism classes in the overall dataset.

**Table 1.** Mechanism annotation under three rules in the fixed set of 713 pairs.

| Annotation rule | Pairs with non-LOF | Pairs with additional labels | Additional assignments |
| --- | --- | --- | --- |
| Disease-specific | 56 | 0 | 0 |
| Allelic-matched pooling | 71 | 33 | 35 |
| Unrestricted gene pooling | 77 | 46 | 49 |

Allelic matching reduced affected pairs from 46 to 33 and additional labels from 49 to 35. However, non-LOF annotation remained 26.79% higher than under the disease-specific rule. Across the confidence and source-definition sensitivity analyses (excluding the very small evidence-labelled subset), relative non-LOF increases ranged from 34.0% to 39.4%; leave-one-panel-out estimates ranged from 32.4% to 37.5%. The evidence-labelled subset was too small to support a general robustness claim.

#### 3. Biological assessment identifies both non-transferable and potentially informative additions

Preliminary literature assessment classified 24 of 46 pairs as supporting a disease mechanism distinction, seven as supporting an added mechanism in the target and 15 as unresolved or nuanced. Following allelic matching, 16 of the 24 distinction-supported relationships still acquired additional annotations, as did six of seven with supporting evidence for an added category and 11 of 15 unresolved relationships (Fig. 1d). All added labels disappeared in eight, one and four cases, respectively; one of the seven added-category-supported cases also lost only part of its additional labels. Thus, restricting by allelic category neither eliminates potentially inappropriate transfers nor guarantees retention of all informative additions.

The archived case assessment includes SETBP1, where Schinzel–Giedion syndrome and a haploinsufficiency-associated developmental disorder have distinct mechanistic evidence [15]; SMAD4, where Myhre syndrome differs from juvenile polyposis/hereditary hemorrhagic telangiectasia [16]; and SCN5A-related dilated cardiomyopathy, for which both gain- and loss-of-function mechanisms have been reported [17]. The first two illustrate disease distinctions, whereas the third illustrates why an additional label is not necessarily an error. These examples are preliminary interpretations with source links recorded in the case-level review table, not independently adjudicated variant-specific assignments.

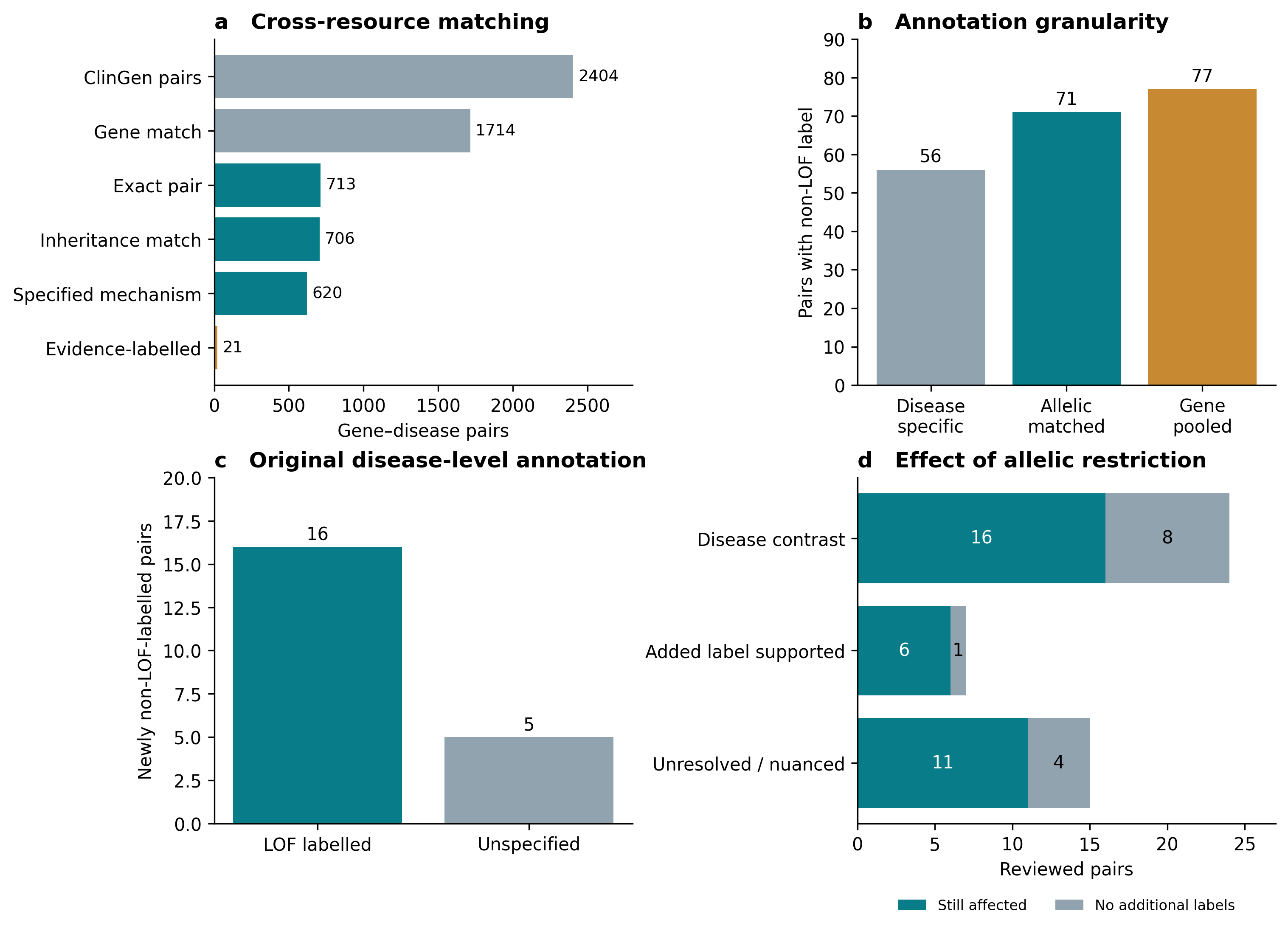

**Figure 1.** Disease identity, mechanism aggregation and preliminary biological assessment. (a) Sequential annotation filters, with counts relative to the 2,404 ClinGen pairs. (b) Non-LOF labels on the same 713 exact pairs under three pooling rules. (c) Original disease-level labels for the 21 pairs acquiring their first non-LOF assignment. (d) Effect of allelic restriction on the 46 reviewed pairs, by preliminary literature category. “Still affected” denotes at least one additional label; it is not a measure of biological error.

#### 4. Coding-length constraints in the supplied panel

The selected 1,667-gene panel (median 1,776 bp) reproduced the archived proxy definition of a high-evidence gene assertion plus any-confidence autosomal recessive (AR) assertion or gene-level haploinsufficiency score of 3 (HI3). Restricting AR assertions themselves to high evidence retained 1,643 genes. Neither proxy establishes disease-specific LOF or clinical eligibility. Threshold exceedance ranged from 477 (28.61%) at 2,700 bp to 89 (5.34%) at 7,500 bp (Table 2).

**Table 2.** Exceedance of modeled coding-length thresholds in the supplied 1,667-gene panel.

| Threshold (bp) | Genes exceeding | Percentage |
| --- | --- | --- |
| 2,700 | 477 | 28.61 |
| 3,100 | 394 | 23.64 |
| 3,600 | 320 | 19.20 |
| 7,000 | 106 | 6.36 |
| 7,500 | 89 | 5.34 |

In the fixed matched set, the prior panel provided lengths for 529/576 LOF-labelled pairs (126 above 3,100 bp). MANE provided lengths for 572/576; 137 exceeded 3,100 bp (24.0%) and 102 exceeded 3,785 bp (17.8%). Among the 16 LOF pairs acquiring non-LOF annotations, all had lengths and four exceeded each threshold. Molecular classification and numerical fit operate on partially overlapping populations.

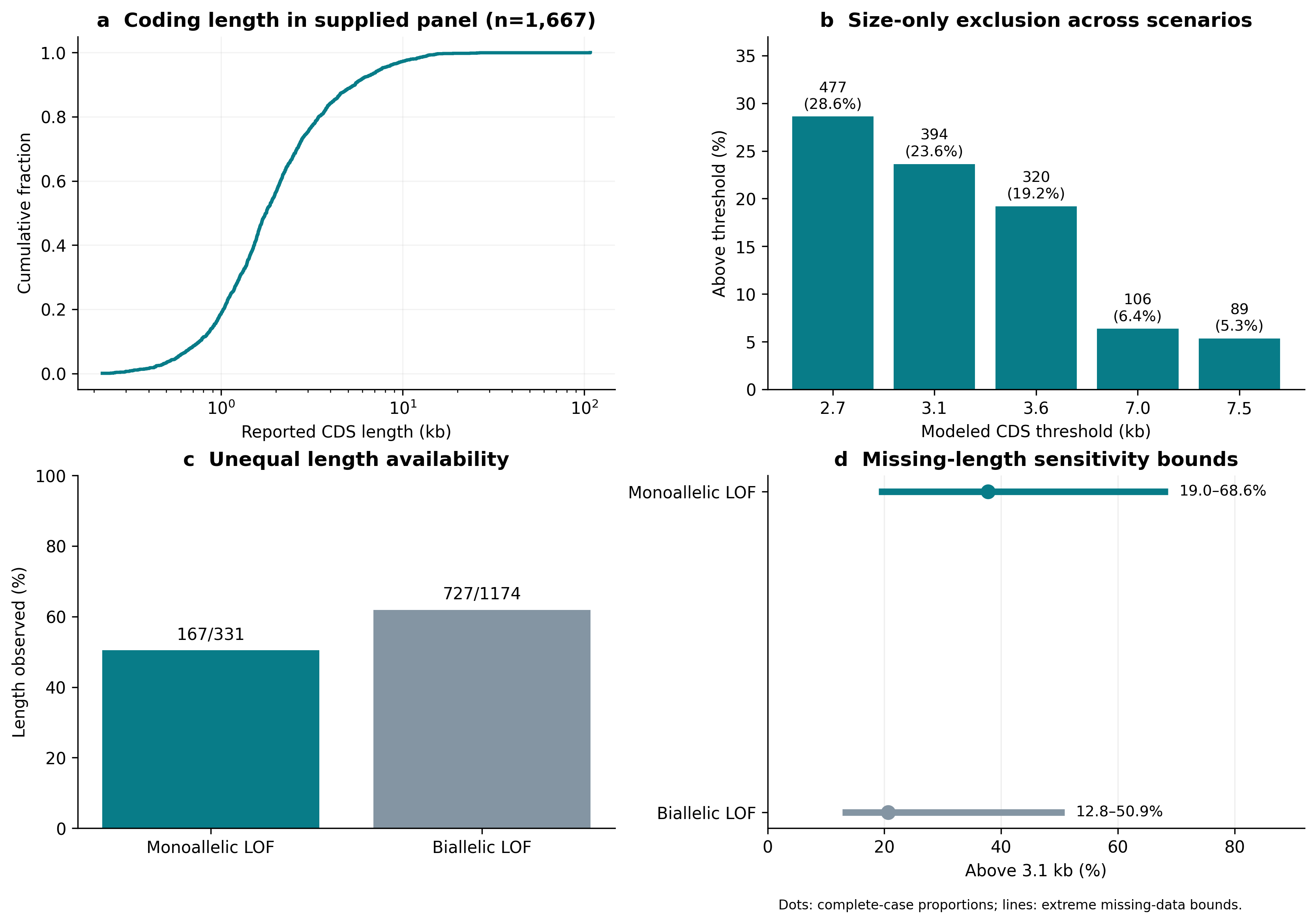

**Figure 2.** Coding-length distribution and selection sensitivity in the supplied panel. (a) Empirical cumulative distribution of available coding lengths. (b) Exceedance under five numerical scenarios. (c) Length availability for strict G2P LOF groups as supplied. (d) Complete-case estimates and logical missing-data bounds. Thresholds are illustrative coding-length budgets; the bounds are not confidence intervals. Panels c and d motivate the independent retrieval reported in Section 5.

#### 5. Fixed-cohort transcript matching identifies the inheritance contrast

In the supplied panel, lengths were available for 167 of 331 monoallelic LOF genes (50.5%) and 727 of 1,174 biallelic LOF genes (61.9%). The complete-case exceedance proportions at 3,100 bp were 37.72% and 20.63% (OR 2.33), but the full-group difference was bounded by −31.82 to +55.80 percentage points. The sign of the difference was therefore not determined by the data.

Matching the MANE export to the same 331 and 1,174 genes yielded lengths for 328 (99.1%) and 1,172 (99.8%). The complete-case OR was 1.91; logical bounds narrowed to +12.15 to +13.22 percentage points. Separately, the broader recognized-category cohort comprised 370 monoallelic and 1,245 biallelic genes with lengths; its 3,100-bp OR was 1.91 (95% CI 1.48–2.46).

Table 3. Missingness sensitivity in the same strictly classified G2P cohort.

| Quantity | Supplied panel | MANE Select |
| --- | --- | --- |
| Monoallelic LOF genes | 331 | 331 |
| Monoallelic with length | 167 (50.5%) | 328 (99.1%) |
| Biallelic LOF genes | 1,174 | 1,174 |
| Biallelic with length | 727 (61.9%) | 1,172 (99.8%) |
| Monoallelic median length | 2,286 bp | 2,152 bp |
| Biallelic median length | 1,656 bp | 1,648 bp |
| Complete-case exceedance, monoallelic | 37.72% | 33.23% |
| Complete-case exceedance, biallelic | 20.63% | 20.65% |
| Complete-case odds ratio | 2.33 | 1.91 |
| Logical bounds on difference | −31.82 to +55.80 pp | +12.15 to +13.22 pp |
| Bound width | 87.62 pp | 1.08 pp |

The fixed-cohort bounds no longer admit a negative difference. Holding gene membership fixed isolates the effect of improved length availability, unlike comparing different classification definitions.

#### 6. Functional annotation associations with coding-length constraints

In the 1,667-gene panel, chromatin/transcription-tagged genes (n = 169) had median CDS 2,619 bp, ECM-tagged genes (n = 40) 4,398 bp and other genes (n = 1,458) 1,674 bp. Across 382 eligible GO terms, chromatin remodeling (OR 8.14, q = 2.09 × 10⁻¹⁰) and extracellular matrix structural constituent (OR 10.70, q = 4.67 × 10⁻⁶) remained enriched above 3,100 bp.

The archived analysis recorded 77/370 monoallelic and 28/1,245 biallelic genes tagged as chromatin/transcription regulators (20.8% versus 2.2%, OR 11.42). The count is reproducible, but the GO export was restricted to the ClinGen panel: 194/370 monoallelic genes (52.4%) and 774/1,245 biallelic genes (62.2%) overlap this panel. Thus, the full-cohort calculation treats many unobserved genes as tag-negative. Within the intersection of 968 genes, the observed tag proportions were 77/194 (39.7%) and 28/774 (3.6%), OR 17.53 (P = 4.30 × 10⁻³⁷). The different magnitude demonstrates coverage sensitivity rather than independently validating a population-wide enrichment estimate. Using the archived tag coding, excluding the 105 observed chromatin-tagged G2P genes lowered the 3,785-bp inheritance OR from 2.04 to 1.53 (95% CI 1.11–2.11), corresponding to 41% attenuation of the log OR; the earlier 3,100-bp threshold gave 1.91 to 1.48 (40%). These results reproduce a descriptive comparison under the original incomplete-annotation definition. They must not be interpreted as the proportion of a causal effect mediated by chromatin biology or as proof that the remaining genes are nonchromatin proteins. The archived rise in monoallelic tag frequency across PMID strata (15.1% to 24.5%) is subject to the same limitation. Full G2P-wide GO coverage, evidence-code stratification and adjustment for panel membership would be needed for a stronger biological decomposition.

#### 7. Inheritance-associated coding lengths vary across publication-proxy strata

The publication proxy was available for 1,588 of 1,615 genes under the reproduced rule. The later stratum showed a larger contrast (Table 4). The formal log-CDS interaction was β = 0.300 (95% CI 0.122–0.479; P = 0.00099), but the binary interaction at 3,785 bp was imprecise (OR 1.56, 95% CI 0.87–2.80; P = 0.137). Earlier nonsignificant strata do not establish absence of a difference.

Table 4. Coding length by inheritance and earliest cited PMID stratum.

| PMID stratum | Monoallelic median (bp) | n | Biallelic median (bp) | n | Rank-biserial r | P |
| --- | --- | --- | --- | --- | --- | --- |
| <11M | 1,582.5 | 86 | 1,584.0 | 293 | +0.036 | 0.61 |
| 11–20M | 1,563.0 | 70 | 1,626.0 | 363 | +0.029 | 0.704 |
| ≥20M | 2,473.5 | 208 | 1,749.0 | 568 | +0.262 | 2.31e-08 |

Trio sequencing expanded discovery of de novo developmental disorders [29], a plausible context rather than a tested causal explanation. The proxy measures citation history, not verified discovery date or technology, and panel composition may confound the association.

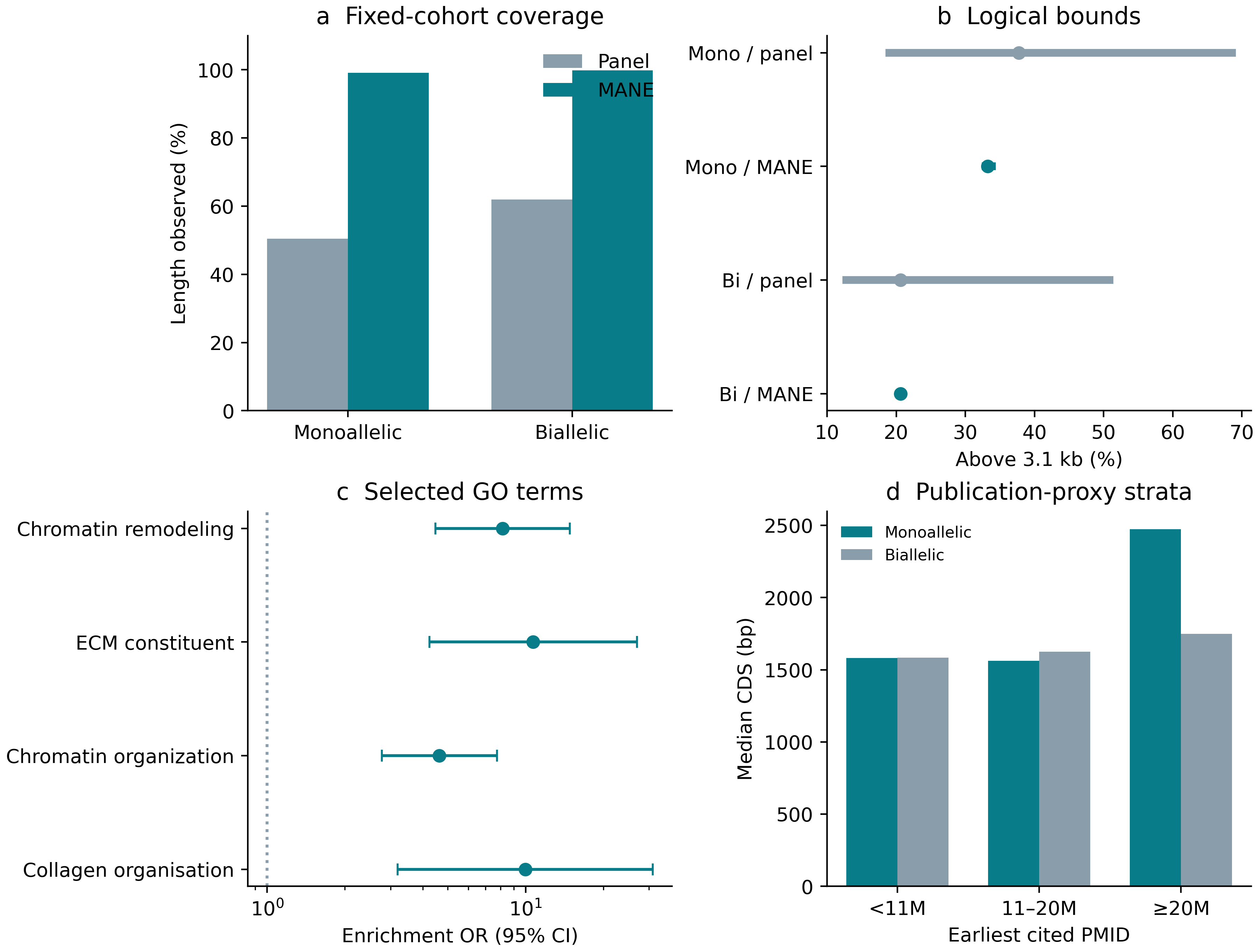

Figure 3. Fixed-cohort length recovery and functional and publication-proxy analyses. (a) Observed length availability in the strict cohort. (b) Complete-case estimates and logical bounds. (c) Selected GO enrichment odds ratios. (d) Broader-cohort median CDS by earliest cited PMID.

#### 8. Numerical accommodation across modeled vector-capacity scenarios

Mapping the panel across modeled numerical CDS budgets estimates arithmetic accommodation, not delivery or clinical eligibility (Table 5).

Table 5. Numerical accommodation under modeled capacity scenarios.

| Platform | CDS budget (bp) | Above budget | Within budget | Clinical context |
| --- | --- | --- | --- | --- |
| AAV, CAG promoter | 2,685 | 483 (29.0%) | 71.0% | approved in vivo |
| AAV, CMV promoter | 3,785 | 291 (17.5%) | 82.5% | approved in vivo |
| AAV, minimal cassette | 4,180 | 249 (14.9%) | 85.1% | approved in vivo |
| Dual AAV (split) | 7,270 | 96 (5.8%) | 94.2% | Investigational |
| Lentivirus, practical | 8,000 | 76 (4.6%) | 95.4% | approved ex vivo |
| Helper-dependent adenovirus | 37,000 | 1 (0.1%) | 99.9% | no approved product |
| HSV-1 amplicon | 150,000 | 0 (0.0%) | 100.0% | no approved product |

Of 1,667 genes, 1,376 (82.5%) fit 3,785 bp; another 215 fit 8,000 bp, 75 fit 37,000 bp and one fits 150,000 bp. These are numerical bands, not requirements for a specific platform or proof of deliverability.

The inheritance OR varied by threshold: 1.74 at 2,685 bp, 2.04 at 3,785 bp, 2.18 at 4,180 bp, 1.70 at 7,270 bp and 1.28 at 8,000 bp. The last interval was wide (0.73–2.27); nonsignificance does not establish that the disparity disappears.

These budgets remain modeled. The AAV figures derive from direct packaging assays [20,21]; the helper-dependent adenovirus and HSV figures are cloning capacities reported in reviews [23–26] and were not verified against primary packaging data. Efficiency also falls well before the ceiling in every system, so a hard threshold overstates what is achievable near the limit.

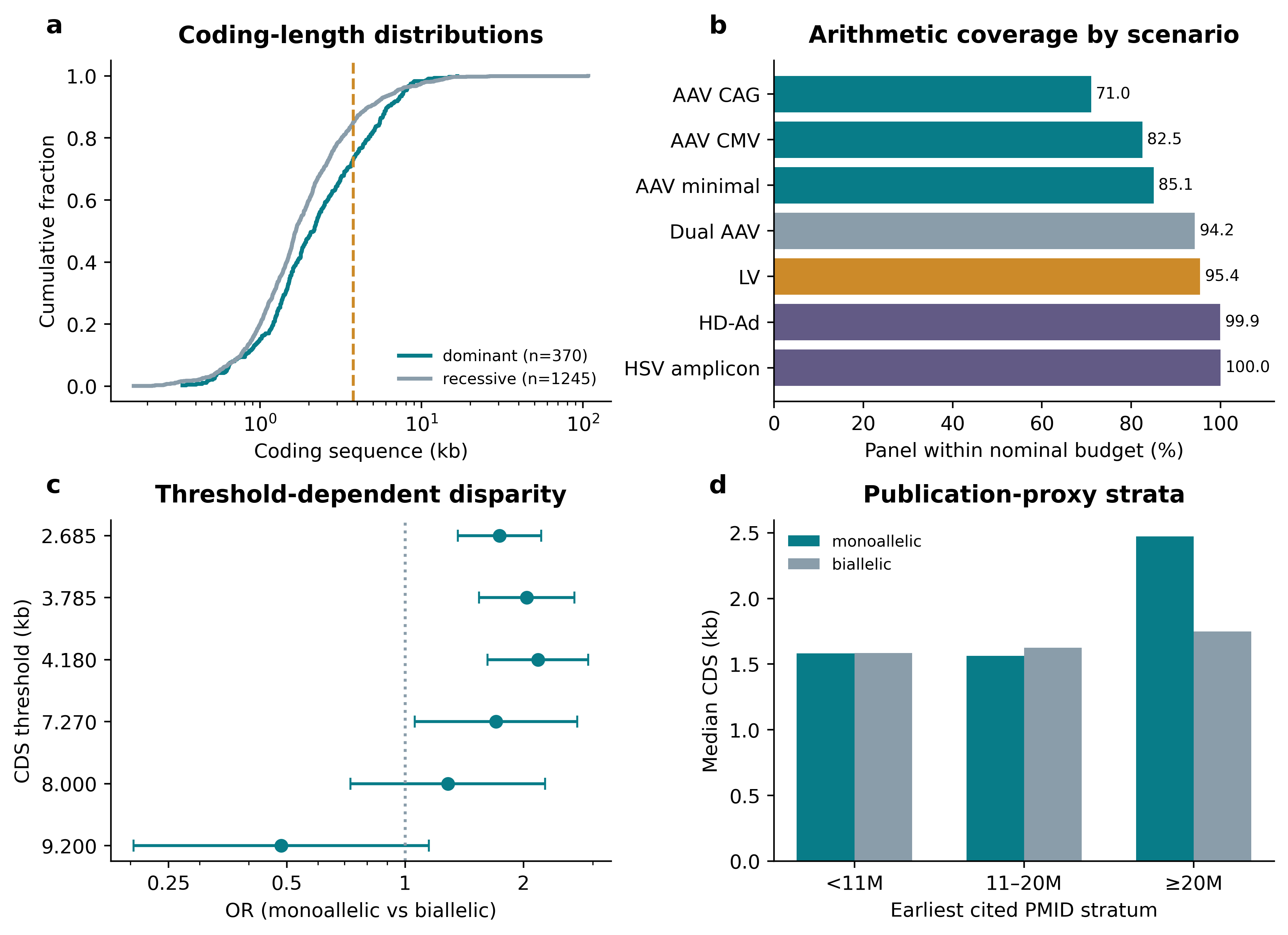

Figure 4. Numerical capacity and inheritance. (a) Empirical CDS distributions in the broader G2P cohort. (b) Arithmetic coverage in the selected 1,667-gene panel. (c) Threshold-specific inheritance ORs with 95% Wald intervals. (d) Median lengths by publication-proxy stratum.

#### 9. Registry linkage and unit-of-analysis sensitivity

The original permissive gene matching was revised after false alias matches were detected. The revised candidate-link table contains 100 panel genes linked to 311 gene–trial pairs (274 distinct NCT IDs), including 85 genes at or below 3,785 bp and 15 above. Candidate links in the ClinGen panel corresponded to 85/1,376 within budget and 15/291 above (OR 0.83, P = 0.588); the G2P overlap reproduced the notebook OR 0.48 (P = 0.141; five linked above and 48 linked within budget), but the latter is affected by panel-restricted alias ascertainment. Neither analysis demonstrates that size does not affect development.

In the ClinGen panel, candidate links occurred in 85/1,376 within-budget and 15/291 above-budget genes (OR 0.83, P = 0.588). The source G2P overlap estimate (OR 0.48, P = 0.141) is affected by panel-restricted ascertainment. Residual false matches include RP1 (an oncolytic product) and KIDINS220 (an unrelated pancreatic cancer intervention). Table 6 describes candidate platform mentions, not adjudicated gene replacement.

Table 6. Candidate platform mentions among 100 linked panel genes.

| Platform | Within budget | Exceeding budget | OR | p |
| --- | --- | --- | --- | --- |
| AAV | 52.9% (45/85) | 66.7% (10/15) | 0.56 | 0.41 |
| Lentivirus | 40.0% (34/85) | 26.7% (4/15) | 1.83 | 0.40 |
| Retrovirus | 9.4% (8/85) | 13.3% (2/15) | 0.68 | 0.64 |
| Adenovirus | 12.9% (11/85) | 13.3% (2/15) | 0.97 | 1.00 |
| HSV | 2.4% (2/85) | 6.7% (1/15) | 0.34 | 0.39 |

The source table classified AAV mentions in 45/85 within-budget genes and 10/15 above-budget genes; lentiviral mentions in 34/85 and 4/15, respectively. These are candidate text-derived platform labels, not adjudicated interventions. Among AAV-linked candidate gene–trial pairs, shortened/split keywords occurred in 6/21 above-budget links and 0/86 within-budget links. Six positive links corresponded to only two genes, DMD (four links) and ATP7B (two links). A gene-level analysis gives 2/10 versus 0/45 (nominal two-sided Fisher P = 0.0303), compared with the original gene–trial P = 3.0 × 10⁻⁵. Repeated trials and imperfect text classification preclude using the pair-level P value as confirmatory evidence. Negative keywords do not establish full-length constructs.

Registry labels are not confirmed interventions. Negative keywords do not establish full-length constructs; linkage can err in either direction.

#### 10. Exploratory protein annotation and interval-screen sensitivity

The G2P LOF set contained 203 genes in the nominal >3,785 to ≤7,270-bp range, of which 202 were included in the source interval screen. The archived output reports 39/202 (19.3%) screen-positive genes when broad intervals were retained versus 80/202 (39.6%) when broad annotations were excluded at the main criterion. The exported main flags reproduce 80/202; inheritance-specific counts are 31/70 monoallelic and 49/132 biallelic (OR 1.35, P = 0.365), not the 34/70 and 53/132 associated with a different screen setting in the original narrative. The notebook also reports a range of 17.8–43.1% across additional settings. This is an exploratory measure of annotation coverage, not a demonstration of feasible or infeasible multi-vector reconstitution. No unannotated region should be equated with an experimentally verified linker.

The screen is an exploratory annotation statistic, not evidence of whether a functional therapeutic construct is feasible.

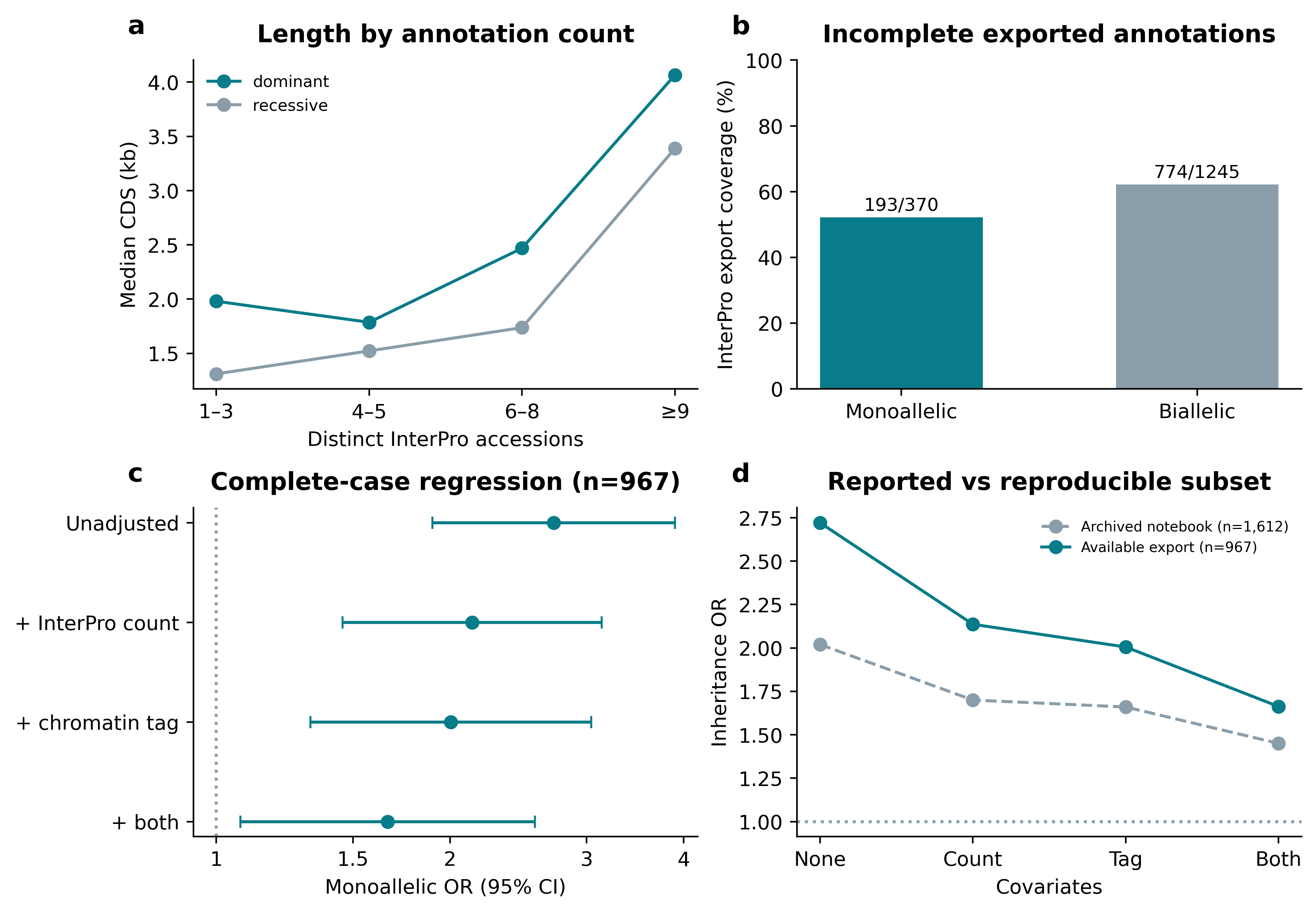

Figure 5. Exploratory InterPro annotation analysis. (a) Median CDS by accession count in the available export. (b) Coverage by inheritance. (c) Complete-case regression estimates and Wald intervals. (d) Comparison with notebook-reported larger-cohort estimates, which require the missing annotation batch.

Of 1,615 G2P LOF genes, the exported InterPro table covers 967 (59.9%): 193/370 monoallelic and 774/1,245 biallelic genes. The Spearman correlation of count with length in this subset was 0.475 (P = 1.53 × 10⁻⁵⁵). In the subset, the unadjusted inheritance OR was 2.72 (95% CI 1.90–3.90); adding log accession count reduced it to 2.14, adding chromatin tag alone to 2.01, and adding both to 1.66 (95% CI 1.07–2.57, P = 0.0225). The joint adjusted count OR was 5.50 (95% CI 3.81–7.94) per one-unit increase in log(1 + count). This coefficient concerns a proxy for annotation complexity; different predictor units preclude declaring it the strongest causal determinant. The coverage-selected model is not representative of all 1,615 genes. For completeness, the original notebook reports a model based on 1,612 genes after acquisition of the missing second batch. In that model, the unadjusted inheritance OR was 2.02 (95% CI 1.53–2.67), the count-adjusted OR 1.70, tag-adjusted OR 1.66 and jointly adjusted OR 1.45 (95% CI 1.05–1.99); the notebook describes 48% log-OR attenuation. It additionally reports a count–CDS Spearman correlation of 0.452, median counts of 6 and 5 and a larger inheritance-associated count difference in later PMID strata. Of 105 observed chromatin-tagged genes, 58 had above-median counts; this overlap does not prove independence or additivity. These values are retained as notebook-reported findings, not independently reproduced primary results. The complete second-batch InterPro table must be recovered before using these estimates for publication as verified findings.

#### 11. Clinical evidence does not provide a direct cross-family validation of molecular suitability

The archived 21-product cohort comprised seven AAV, ten lentiviral, two gammaretroviral, one adenoviral and one HSV product. Of 66 unordered comparisons among the 12 inherited-disease products, 39 were cross-family; five shared an endpoint domain, four a selected design and none a broad indication or gene. Family indicators added zero rank after inclusion of gene or broad-indication categories. An adjusted family effect cannot be estimated from this particular set without additional assumptions or data. The clinical cohort was selected historically and does not represent all experimental or discontinued products.

Under the archived journal selection, the number of products satisfying the four selected documentation criteria increased from zero to three to six as the comparator definition broadened. Including an additional five-year conference report yielded one, four and seven, respectively (Table 7) [18]. Excluding Beqvez because its selected long-term report concerns an earlier population [19] reduced the broadest comparator counts to five and six. These are source-dependent documentation results, not estimates of efficacy, durability or platform superiority.

**Table 7.** Product-level documentation sensitivity (12 inherited-disease products).

| Comparator requirement | Journal selection | + conference report | + narrow subgroup |
| --- | --- | --- | --- |
| Randomized only | 0 | 1 | 1 |
| Also external history | 3 | 4 | 4 |
| Also within-patient comparison | 6 | 7 | 7 |

ClinGen, G2P and GENE TARGET already recognize disease-specific molecular considerations [1–6]. The candidate originality of this investigation is the measured magnitude of aggregation sensitivity, its persistence under allelic matching, and the targeted assessment of the affected relationships in a fixed cross-resource cohort. We do not claim priority over all prior work. The literature assessment was targeted and the biological review preliminary; an independent review should assess each target–donor relationship and report agreement and disagreements before any biological error-rate interpretation is attempted.

#### Fixed-cohort missingness and transcript choice

Matching MANE lengths to the unchanged strict cohort narrows the bounds to +12.15 to +13.22 percentage points and identifies the direction within that cohort.

The earlier complete-case comparison need not generalize to missing genes. Holding classification fixed avoids confounding recovery with changing gene selection. MANE Select is a representative transcript standard but does not resolve disease-specific isoform choice [14].

#### Functional annotations and publication-history associations

GO enrichment supports nonuniform coding-length constraints in the selected panel. Incomplete annotation coverage alters observed tag frequencies and the magnitude of attenuation. Neither the InterPro complete-case model nor the notebook-reported results establish a causal proportion explained.

Formal interaction testing supports variation in the continuous CDS contrast across publication-proxy strata, but the binary interaction is imprecise. Citation history is not a verified discovery date. Ascertainment remains a hypothesis requiring actual discovery dates, mutability and panel-composition adjustment [29].

The historical clinical cohort is small, purposively extracted and heterogeneous; some follow-up reports concern different participants. Neither the clinical comparisons nor the logical bounds establish causal treatment effects. The 46 computational checks establish reproducibility against archived inputs rather than source-level or biological validity. A comprehensive novelty assessment and external scientific review remain necessary.

### Conclusion

Gene-level mechanism pooling materially changed molecular classification of the fixed matched disease pairs, and allelic matching only partly mitigated the change. Fixed-cohort MANE matching identified an inheritance-associated coding-length contrast; broader-cohort analyses demonstrated threshold dependence and associations with functional annotations and publication history. Numerical capacity, molecular requirements and clinical evidence remain distinct. These findings support disease-specific, provenance-aware assessment, with explicit transcript, missingness and vector assumptions. Independent adjudication and complete annotation recovery remain necessary.

### Data availability and declarations

The accompanying research archive contains the supplied snapshots, analysis scripts, input manifests, pair-level mechanism and review tables, length sensitivity outputs, historical clinical records and computational audit. Key files from the earlier analysis include gene_therapy_stage31/mapping_funnel.csv, gene_therapy_stage34/mechanism_robustness.csv, gene_therapy_stage36/combined_review.csv, gene_therapy_stage37/review_filter_summary.csv, revised_research/joint_annotation_size.csv, revised_research/inheritance_missingness.csv, Final_Research_Analysis/comparator_sensitivity.csv and Final_Validation/audit_results.csv.

The source capacity archive includes MANE, GO, InterPro and registry exports, notebook, source figures and candidate link tables. The separate audit supplies derived statistics and code, and the fixed-cohort correction is supplied separately. The second InterPro batch remains unavailable. No public repository accession has been assigned. No new participant-level data were collected. Authorship, affiliations, funding, conflicts, institutional declarations and AI-assisted drafting/programming disclosure require author confirmation.

*Additional case-specific and clinical references are recorded in the archived source crosswalks. Bibliographic details and journal style require final author verification.*
