## Supplementary material for "Beyond gene identity: annotation granularity, coding-length constraints and vector capacity in the assessment of gene therapy requirements": audit.py

```
from pathlib import Path
import pandas as pd, numpy as np, re, json, math, glob
from scipy.stats import fisher_exact,mannwhitneyu,spearmanr
from statsmodels.stats.multitest import multipletests
import statsmodels.formula.api as smf
from collections import defaultdict
BASE=Path(__file__).parent; S=BASE/'gene_therapy_capacity_analysis'; O=BASE/'audit_outputs'; O.mkdir(exist_ok=True)
R=S/'results_tables'; D=S/'data_sources'
p=pd.read_csv(R/'disease_gene_capacity_panel.csv'); mane=pd.read_csv(D/'mane_select_cds.tsv',sep='\t'); mane= mane.dropna(subset=['cds_length','external_gene_name']); cds=mane.drop_duplicates('external_gene_name',keep='last').set_index('external_gene_name').cds_length.astype(int)
print('MANE numeric',len(mane),'unique symbols',len(cds),'panel',len(p),'matches',sum(p.cds_length_bp==p.gene_symbol.map(cds)))
files=list((BASE/'G2P').glob('G2P_*.csv')) or list(Path('/mnt/data').glob('G2P_*.csv'))
g=pd.concat([pd.read_csv(f,dtype=str).fillna('') for f in files],ignore_index=True).drop_duplicates(); g=g[g.confidence.isin(['definitive','strong'])].copy(); g['a']=g['allelic requirement'].map({'monoallelic_autosomal':'dominant','biallelic_autosomal':'recessive'}); g['m']=g['molecular mechanism'].map({'loss of function':'LOF','gain of function':'nonLOF','dominant negative':'nonLOF'}); x=g.dropna(subset=['a','m']); ann=x.groupby('gene symbol').apply(lambda t:set(zip(t.a,t.m)),include_groups=False); lof={k:next(iter(v))[0] for k,v in ann.items() if len(v)==1 and next(iter(v))[1]=='LOF' and k in cds}; df=pd.DataFrame({'gene':list(lof),'inheritance':list(lof.values())}); df['length']=df.gene.map(cds); df['dominant']=(df.inheritance=='dominant').astype(int); df['over']=(df.length>3785).astype(int)
# PMID proxy within recognized annotations
pm=x.groupby('gene symbol').publications.apply(lambda z:min([int(v) for text in z for v in re.findall(r'\b(\d{5,8})\b',text)] or [np.nan])); df['pmid']=df.gene.map(pm); df['era']=pd.cut(df.pmid,[-np.inf,10999999,19999999,np.inf],labels=['<11M','11–20M','≥20M']); df['late']=(df.pmid>=20000000).astype(int)
print('G2P',len(g),'LOF',df.inheritance.value_counts().to_dict())
def contrast(a,b,threshold):
 a=np.asarray(a); b=np.asarray(b); aa=int((a>threshold).sum()); bb=int((b>threshold).sum()); table=[[aa,len(a)-aa],[bb,len(b)-bb]]; OR,pv=fisher_exact(table); z=np.array(table,float); z=z+.5 if (z==0).any() else z; lor=np.log(z[0,0]*z[1,1]/z[0,1]/z[1,0]); se=np.sqrt((1/z).sum()); return dict(n1=len(a),n0=len(b),over1=aa,over0=bb,OR=OR,p=pv,low=np.exp(lor-1.96*se),high=np.exp(lor+1.96*se))
rows=[]
for t in [2685,2700,3100,3600,3785,4180,4480,4700,7000,7270,7500,8000,9200,37000,150000]:
 rows.append(dict(threshold=t,fit=int((p.cds_length_bp<=t).sum()),total=len(p),**contrast(df[df.dominant==1].length,df[df.dominant==0].length,t)))
pd.DataFrame(rows).to_csv(O/'capacity.csv',index=False); print(pd.DataFrame(rows).to_string(index=False))
h=p.haploinsufficiency_code.astype(str).str.replace(r'\.0$','',regex=True).eq('3'); ar=p.mode_of_inheritance.str.split('/').apply(lambda x:'AR' in x); print('ClinGen contrast',contrast(p[h&~ar].cds_length_bp,p[ar&~h].cds_length_bp,3785),'both',sum(h&ar))
# era test; formal interaction on log CDS, robust standard errors, and logit
rr=[]
for label,s in list(df.groupby('era',observed=True))+[('pre20M',df[df.pmid<20000000])]:
 a=s[s.dominant==1].length;b=s[s.dominant==0].length;u,pv=mannwhitneyu(a,b,alternative='two-sided');rr.append(dict(era=label,n1=len(a),n0=len(b),median1=a.median(),median0=b.median(),r=2*u/(len(a)*len(b))-1,p_two_sided=pv,**{k:v for k,v in contrast(a,b,3785).items() if k not in ('n1','n0')}))
pd.DataFrame(rr).to_csv(O/'era.csv',index=False); print(pd.DataFrame(rr).to_string(index=False)); de=df.dropna(subset=['pmid']).copy(); de['logcds']=np.log(de.length); fit=smf.ols('logcds ~ dominant * late',de).fit(cov_type='HC3'); logit=smf.logit('over ~ dominant * late',de).fit(disp=0); print('interaction logcds',fit.params['dominant:late'],fit.conf_int().loc['dominant:late'].tolist(),fit.pvalues['dominant:late']); print('interaction logit',np.exp(logit.params['dominant:late']),np.exp(logit.conf_int().loc['dominant:late']).tolist(),logit.pvalues['dominant:late']); pd.DataFrame({'coef':fit.params,'low':fit.conf_int()[0],'high':fit.conf_int()[1],'p':fit.pvalues}).to_csv(O/'era_interaction_logcds.csv'); pd.DataFrame({'OR':np.exp(logit.params),'low':np.exp(logit.conf_int()[0]),'high':np.exp(logit.conf_int()[1]),'p':logit.pvalues}).to_csv(O/'era_interaction_logit.csv')
# GO no outcome-dependent prefilter; BH over all terms >=12 panel genes
GO=pd.read_csv(D/'go_terms.tsv',sep='\t').dropna(subset=['name_1006']); CHROM={'chromatin remodeling','chromatin organization','chromatin binding','histone modifying activity','methyltransferase activity','methylation','transcription coregulator activity','transcription coactivator activity'}; ECM={'extracellular matrix structural constituent','collagen fibril organization','extracellular matrix organization'}; chrom=set(GO[GO.name_1006.isin(CHROM)].external_gene_name); ecm=set(GO[GO.name_1006.isin(ECM)].external_gene_name)-chrom; p['class']=np.select([p.gene_symbol.isin(chrom),p.gene_symbol.isin(ecm)],['chromatin','ECM'],'other'); print('protein classes',p.groupby('class').cds_length_bp.agg(['size','median']).to_string());df['chrom']=df.gene.isin(chrom).astype(int); print('chrom observed',pd.crosstab(df.inheritance,df.chrom)); print('GO coverage',pd.crosstab(df.inheritance,df.gene.isin(set(GO.external_gene_name))))
for t in [3100,3785]:
 fg=set(p[p.cds_length_bp>t].gene_symbol);bg=set(p[p.cds_length_bp<=t].gene_symbol); er=[]
 for term,z in GO[GO.namespace_1003.isin(['molecular_function','biological_process'])].groupby('name_1006'):
  genes=set(z.external_gene_name);a=len(genes&fg);c=len(genes&bg)
  if a+c<12:continue
  table=[[a,len(fg)-a],[c,len(bg)-c]];o,pv=fisher_exact(table,alternative='greater'); zz=np.array(table,float);zz+=.5 if (zz==0).any() else 0;ll=np.log(zz[0,0]*zz[1,1]/zz[0,1]/zz[1,0]);se=np.sqrt((1/zz).sum());er.append(dict(term=term,over=a,within=c,OR=o,p=pv,low=np.exp(ll-1.96*se),high=np.exp(ll+1.96*se)))
 e=pd.DataFrame(er);e['q']=multipletests(e.p,method='fdr_bh')[1];e.sort_values('q').to_csv(O/f'go_{t}.csv',index=False);print('GO',t,len(e),e.sort_values('q').head(12).to_string(index=False)); print('removal',t,contrast(df[df.dominant==1].length,df[df.dominant==0].length,t),contrast(df[(df.dominant==1)&(df.chrom==0)].length,df[(df.dominant==0)&(df.chrom==0)].length,t))
# domain incomplete export, complete case sensitivity only
ip=pd.read_csv(R/'interpro_domains.tsv',sep='\t');df['ipr']=df.gene.map(ip.set_index('gene_symbol').n_interpro_domains); dd=df.dropna(subset=['ipr']).copy();dd['logipr']=np.log1p(dd.ipr); print('domain coverage',pd.crosstab(df.inheritance,df.ipr.notna()));print('rho',spearmanr(dd.ipr,dd.length)); models=[]
for formula in ['over ~ dominant','over ~ dominant + logipr','over ~ dominant + chrom','over ~ dominant + logipr + chrom']:
 m=smf.logit(formula,dd).fit(disp=0); ci=m.conf_int();
 for term in m.params.index:models.append(dict(model=formula,n=len(dd),term=term,OR=np.exp(m.params[term]),low=np.exp(ci.loc[term,0]),high=np.exp(ci.loc[term,1]),p=m.pvalues[term]))
pd.DataFrame(models).to_csv(O/'domain_complete_case.csv',index=False); print(pd.DataFrame(models).to_string(index=False));
# central interval screen: verify only saved aggregate flags; no structural inference
sp=pd.read_csv(R/'dual_aav_split_screen.csv');print('interval screen',len(sp),sp.clean_split_available.sum(),pd.crosstab(sp.inheritance,sp.clean_split_available)); print('range count',sum((df.length>3785)&(df.length<=7270)))
# trial tables candidate matches, not confirmed replacement. gene-level denominators
tr=pd.read_csv(R/'trial_linkage_strict.csv'); df['linked']=df.gene.isin(tr.gene_symbol); print('trial linked G2P',pd.crosstab(df.over,df.linked));print('trial linked panel',pd.crosstab(p.cds_length_bp>3785,p.gene_symbol.isin(tr.gene_symbol))); ct=json.load(open(D/'ct_gov_gene_therapy.json'));ct=ct['studies'] if isinstance(ct,dict) else ct; idx={s['protocolSection']['identificationModule']['nctId']:s['protocolSection'] for s in ct}; print('registry records',len(idx)); pats={'AAV':r'\baav\b|adeno-?associated','lentivirus':r'\blenti|lentiviral','retrovirus':r'\bgamma-?retrovir|\bretroviral\b|\bmlv\b','adenovirus':r'\badenovir(us|al)\b|\bad5\b','HSV':r'\bhsv\b|herpes simplex'}; mini=r'micro-?dystrophin|mini-?dystrophin|minigene|mini-?gene|truncat|shorten|dual[- ]vector|dual[- ]aav|split[- ]?(aav|vector|intein)|overlapping vector|trans-?splic|abbreviated'; ts=[]
for r in tr.itertuples():
 for n in r.nct_ids.split(';'):
  z=idx[n]; iv=' '.join((v.get('name','')+' '+v.get('description','')) for v in z.get('armsInterventionsModule',{}).get('interventions',[])); title=z['identificationModule'].get('briefTitle',''); blob=' '.join([title,z['identificationModule'].get('officialTitle',''),z.get('descriptionModule',{}).get('briefSummary',''),iv]).lower(); aav=bool(re.search(pats['AAV'],blob)); flag=bool(re.search(mini,blob));ts.append(dict(gene=r.gene_symbol,nct=n,oversized=r.exceeds_aav_cmv_budget,aav=aav,keyword=flag,title=title,interventions=iv))
ts=pd.DataFrame(ts);ts.to_csv(O/'trial_candidates.csv',index=False);a=ts[ts.aav];print('aav',pd.crosstab(a.oversized,a.keyword)); print('hits',a[a.keyword][['gene','nct','title']].to_string(index=False));print('gene level',pd.crosstab(a.groupby(['gene','oversized']).keyword.any().reset_index().oversized,a.groupby(['gene','oversized']).keyword.any().reset_index().keyword)); print('suspects',ts[ts.gene.isin(['RP1','KIDINS220'])][['gene','nct','title','interventions']].to_string(index=False,max_colwidth=150));df.to_csv(O/'g2p_gene_level.csv',index=False);p.to_csv(O/'panel_classes.csv',index=False)
# Rebuild panel from raw, preserving original definition, then restrict AR evidence to strong/definitive assertions.
v=pd.read_csv(D/'clingen_gene_validity.csv');dos=pd.read_csv(D/'clingen_dosage.csv',dtype=str);hi=set(dos[dos.haplo_code=='3'].symbol); strong=set(v[v.classification.isin(['Definitive','Strong'])].gene_symbol); anyar=set(v[v.moi=='AR'].gene_symbol); strongar=set(v[(v.moi=='AR')&v.classification.isin(['Definitive','Strong'])].gene_symbol);orig=(strong&(anyar|hi))&set(cds.index); restrict=(strong&(strongar|hi))&set(cds.index);print('panel reconstructed',len(orig),'equal',orig==set(p.gene_symbol),'strong AR restricted',len(restrict),'over',sum(cds.loc[list(restrict)]>3785));print('panel membership by G2P',pd.crosstab(df.inheritance,df.gene.isin(orig)));z=df[df.gene.isin(orig)];print('chrom within eligible panel',fisher_exact([[sum((z.dominant==1)&(z.chrom==1)),sum((z.dominant==1)&(z.chrom==0))],[sum((z.dominant==0)&(z.chrom==1)),sum((z.dominant==0)&(z.chrom==0))]]));print('trial all candidate counts',len(ts),ts.nct.nunique()); print('G2P coverage full',len(df));
# exact disease pairs independent reuse of archived outputs, source file retained separately
strict_ann=g.groupby('gene symbol').apply(lambda z:set(zip(z['allelic requirement'],z['molecular mechanism'])),include_groups=False); strict=df[df.gene.map(strict_ann).apply(lambda x:len(x)==1)];print('all-record strict sensitivity',contrast(strict[strict.dominant==1].length,strict[strict.dominant==0].length,3785));
mech_path=BASE/'prior_mechanisms'/'mechanism_audit.csv';mech_path=mech_path if mech_path.exists() else Path('/mnt/data/revised_research/mechanism_audit.csv');m=pd.read_csv(mech_path); hg=g[['hgnc id','gene symbol']].drop_duplicates();hg['hgnc_id']='HGNC:'+hg['hgnc id'].str.removeprefix('HGNC:');hg['length']=hg['gene symbol'].map(cds);assert not hg.hgnc_id.duplicated().any();m=m.merge(hg[['hgnc_id','gene symbol','length']],on='hgnc_id',how='left');m.to_csv(O/'exact_pair_full_mane.csv',index=False);print('matched full MANE',m.length.notna().sum(),'LOF',m[m.lof].length.notna().sum(), 'LOF over 3100',sum(m[m.lof].length>3100),'LOF over 3785',sum(m[m.lof].length>3785));print('additional nonlof',sum(m.new_nonlof),'baseline LOF',sum(m.new_nonlof&m.lof),'unknown',sum(m.new_nonlof&~m.lof),'baseline LOF lengths',m[m.new_nonlof&m.lof].length.notna().sum(),'over3100',sum(m[m.new_nonlof&m.lof].length>3100),'over3785',sum(m[m.new_nonlof&m.lof].length>3785))
```
