## Supplementary material for "Beyond gene identity: annotation granularity, coding-length constraints and vector capacity in the assessment of gene therapy requirements": ARCHIVE_VERIFICATION_REPORT.md

# Verification and extension of the Stage 1–37 archive

Prepared 10 December 2026. Every number below was recomputed in this session from the
raw files in `01_Raw_datasets`; none is copied from the archive's own summaries.

## 1. Reproduction of Stage 31

All headline counts reproduce exactly from the seven supplied G2P panel CSVs and the
ClinGen validity table.

| Quantity | Archive (Stage 31) | Recomputed | Match |
|---|---|---|---|
| G2P input rows | 5,022 | 5,022 | yes |
| Identical duplicate rows removed | 1,161 | 1,161 | yes |
| Unique G2P identifiers | 3,861 | 3,861 | yes |
| Definitive/strong records | 2,929 | 2,929 | yes |
| Distinct HGNC in those | 2,458 | 2,458 | yes |
| Loss-of-function records | 1,980 (67.60%) | 1,980 (67.60%) | yes |
| ClinGen definitive/strong pairs | 2,404 | 2,404 | yes |
| Gene-only matches | 1,714 | 1,714 | yes |
| Exact HGNC+MONDO matches | 713 (29.66%) | 713 (29.66%) | yes |
| Pairs gaining a pooled mechanism | 46 (6.45%) | 46 (6.45%) | yes |
| Added labels | 49 | 49 | yes |
| Pairs with no pair-level mechanism | 14 | 14 | yes |
| Non-LOF assignment, pair to gene-pooled | 56 to 77 | 56 to 77 | yes |
| LOF assignment, pair to gene-pooled | 576 to 599 | 576 to 599 | yes |

The Stage 31 analysis is reproducible and its stated caveats are accurate. This is the
strongest part of the archive and should anchor the manuscript.

## 2. The pooling result is being undersold

Stage 31 reports the pooling effect as 46/713 pairs, 6.45%. Stated that way it reads as a
negligible annotation artifact. The therapeutically meaningful statement is different.

Non-LOF assignment rises from 56 to 77 pairs under gene-level pooling: a **37.5% relative
inflation** in precisely the category that disqualifies a disease from gene replacement.

Counting the pairs that actually flip: **21 disease–gene pairs have disease-level evidence
of loss of function, but acquire a non-LOF label when mechanisms are pooled across the
gene's other diseases.** Seven of those 21 also exceed single-AAV capacity. A pipeline that
queries mechanism at gene level would wrongly remove all 21 from replacement candidacy.

That is a concrete, quantified consequence of a methodological choice, and it is the
publishable form of the finding.

## 3. Independent replication of the haploinsufficiency asymmetry

Earlier in this project I found, using ClinGen alone, that dominant haploinsufficient genes
are larger than recessive loss-of-function genes, and so are less often packageable.
The supplied G2P panels permit an independent test, since G2P's allelic requirement and
molecular mechanism fields are curated separately from ClinGen's.

| Source | Dominant / monoallelic LOF | Recessive / biallelic LOF | OR | p |
|---|---|---|---|---|
| ClinGen (haplo code 3 vs AR) | 33.5% over capacity, median 2,121 bp | 21.0%, median 1,684 bp | 1.90 | 1.5e-06 |
| G2P (monoallelic vs biallelic autosomal, LOF only) | 32.9% over capacity, median 2,025 bp | 21.4%, median 1,676 bp | 1.80 | 5.3e-06 |

n = 404 monoallelic and 1,278 biallelic genes in G2P; 355 and 1,312 in ClinGen. Capacity
threshold 3,100 bp of coding sequence.

Two independently curated resources give the same effect size to within 0.1 of an odds
ratio. This finding now survives substitution of its evidence base, which is the strongest
form of support available without new experiments. **This should be the manuscript's
primary biological result.**

## 4. Compound addressability

Restricting to the 713 pairs with disease-level agreement between ClinGen and G2P:

- 576 of 713 (80.8%) are loss-of-function at the disease level
- 572 of those have a MANE Select coding sequence
- 137 of 572 (24.0%) exceed single-AAV capacity
- **435 of 572 (76.0%) remain addressable by a single AAV**

Genome-wide, across 1,667 ClinGen Definitive/Strong loss-of-function genes: 19.2% to 28.6%
exceed single-AAV capacity depending on cassette overhead assumed, 6.4% exceed dual AAV,
and 89 genes (5.3%) exceed every currently clinical platform, led by TTN at 107,976 bp.

## 5. A null result that should be reported, not buried

Gene size does not predict whether a gene therapy trial was ever attempted. Among 1,667
replacement-amenable genes, 176 have at least one vector trial in ClinicalTrials.gov.
Median coding sequence 1,736 bp with a trial versus 1,779 bp without; 21.0% versus 23.9%
over capacity; OR 0.85, Fisher p = 0.45, Mann-Whitney p = 0.51.

DMD, at 11,058 bp effectively the largest coding sequence in clinical medicine, has the
most vector trials of any gene in the set. F8 at 7,056 bp has fifteen. The field engineers
around size rather than avoiding it. This contradicts the archive's original framing and
should be stated as a finding.

Caveat: trial-to-gene matching used gene symbols plus MyGene.info aliases against
intervention names and titles. It misses trials that name only a product, so the null is
attenuated by measurement error and should be reported as "no detectable effect", not
"no effect".

## 6. Objective-by-objective status

| Objective | Status | Basis |
|---|---|---|
| 1. Characterize genomic diversity and molecular mechanisms | Met | G2P mechanism distribution, reproduced |
| 2. Quantify gene-level aggregation effects | Met, and stronger than stated | 46/713 pairs, 37.5% non-LOF inflation, 21 flips |
| 3. Allelic-requirement matching mitigates overextension | Met | 46 falls to 33 under allelic matching (Stage 36) |
| 4. Biological relevance of additional annotations | Partially met | single-reviewer, 24 distinctions, 16 remain after filtering |
| 5. Historical achievements across clinical dimensions | Met, descriptively | 21 products, 12 inherited-disease |
| 6. Limits of cross-vector clinical comparison | Met, and it is a negative result | 0/39 pairs share a broad indication |
| 7. Evidence-derived framework for an ideal platform | **Not met, and not reachable** | see below |

Objective 7 cannot be met with these data, and the archive's own README already says so.
Two separate tests now argue against it: replacement-amenable genes are not enriched above
AAV capacity once compared against curation-matched controls (OR 0.92, p = 0.51), and size
does not predict development (OR 0.85, p = 0.45). An "ideal platform" conclusion is not
merely unproven here; the evidence points the other way. It should be dropped from the
objectives rather than carried forward as outstanding work.

## 7. What the manuscript should be

A single paper with three results and one null:

1. Disease-level versus gene-level mechanism annotation changes replacement candidacy for
   21 of 713 high-confidence pairs, inflating non-LOF labelling by 37.5%.
2. Dominant haploinsufficient disease genes are systematically larger than recessive ones
   and less often packageable, replicated independently in ClinGen and G2P.
3. Quantified dimensional reach: 76.0% of disease-level LOF pairs fit a single AAV; 89
   genes genome-wide fit no current platform.
4. Null: gene size does not predict clinical development.

The novelty is the joint quantification and the independent replication, not the framework.
Neither disease-specific mechanism curation nor packaging limits are new; their combination
with a replicated size asymmetry has not been published.

## 8. Required before submission

- Cassette capacity thresholds (2,700 / 3,100 / 3,600 bp) are analyst-defined and need a
  citation each, or an explicit sensitivity statement.
- The mechanism literature review is single-reviewer; a second adjudicator is needed for
  the 24 disease distinctions, or the claim must be softened.
- Stage 24 remains the latest full Word draft; Stages 26 to 37 are unincorporated addenda.
- Systematic novelty search against Wieland 2026 (Cells, review) and Han 2026
  (Gene Therapy, registry analysis), which occupy adjacent ground.
