## Supplementary material for "Beyond gene identity: annotation granularity, coding-length constraints and vector capacity in the assessment of gene therapy requirements": log.md

<!-- claude-science-folder-record: Claude Science rewrites this file after each cell until you edit it; keep your own notes in another file -->
# Claude Science log

What Claude ran in this folder and what those runs asked of Claude Science, oldest first, written by Claude Science from its records. `notebook.ipynb` beside this file holds the cells themselves with their outputs; the cell numbers here are the notebook's.
Environment prj-p-eegtnqjhrjh6-py: not built: Claude saw no package request succeed in this conversation; Python cells ran on the compute service's own Python.
Not recorded: which of your files a cell opened, and the conversation itself.
Not listed: a cell that was refused outright, such as one in a language that this machine does not have.

## Conversation 1 · 2026-12-08

```text
17:54  cell 1 · Python · 1.2 s — Verify the three prior-work citations in the paper plan
17:55  cell 2 · Python · 3.6 s — Test reachability of the data sources the paper needs
18:04  cell 3 · Python · 2.8 s — Find BioMart attributes and filters for MANE Select and CDS length
       (the kernel had been replaced before this cell: earlier variables were gone)
18:05  cell 4 · Python · 10 s — Download MANE Select CDS lengths for all human protein-coding genes
       wrote results/data/mane_select_cds.tsv
18:05  cell 5 · Python · 3.2 s — Pull ClinGen gene-disease validity and dosage sensitivity tables whole
       wrote results/data/clingen_dosage.csv, results/data/clingen_gene_validity.csv
18:06  cell 6 · Python · 0.0 s — Merge CDS lengths with ClinGen and compute vector-capacity exclusion fractions
       wrote results/data/_scratch_bands.json
18:06  cell 7 · Python · 0.9 s — Test whether replacement-amenable disease genes are enriched above AAV capacity
18:07  cell 8 · Python · 0.0 s — Write the merged disease-gene panel with CDS lengths and capacity flags
       wrote results/disease_gene_capacity_panel.csv
18:08  cell 9 · Python · 0.0 s — Test the size enrichment against curation-matched backgrounds
18:08  cell 10 · Python · 0.0 s — Test whether the haploinsufficiency sub-finding survives
18:10  cell 11 · Python · failed after 7.6 s — Download gene therapy trial records from ClinicalTrials.gov
       TypeError: unsupported format string passed to NoneType.__format__
18:10  cell 12 · Python · 14 s — Download gene therapy trial records from ClinicalTrials.gov (fixed)
       wrote results/data/ct_gov_gene_therapy.json
18:11  cell 13 · Python · 0.7 s — Filter to genuine vector trials and match gene symbols
       wrote results/data/gene_trial_map.json
18:11  cell 14 · Python · 3.5 s — Fetch gene aliases to improve trial matching recall
       wrote results/data/mygene_aliases.json
18:12  cell 15 · Python · 9.1 s — Rematch trials using gene symbols plus aliases, and test size against trial activity
       wrote results/data/gene_trial_map_v2.json
— 2026-12-10 —
00:50  cell 16 · Python · 0.0 s — Check which data files survived and verify the ClinGen pull is complete
       (the kernel had been replaced before this cell: earlier variables were gone)
01:23  cell 17 · Python · 3.1 s — Probe Gene2Phenotype bulk download endpoints at EBI
       (the kernel had been replaced before this cell: earlier variables were gone)
02:10  cell 18 · Python · 0.1 s — Unpack the uploaded archive and inventory its contents
       (the kernel had been replaced before this cell: earlier variables were gone)
02:11  cell 19 · Python · 0.0 s — Read the archive's documentation and latest-stage outputs
02:11  cell 20 · Python · 0.0 s — Inspect G2P panel structure and reproduce Stage 31 base counts
02:12  cell 21 · Python · 0.1 s — Verify Stage 31 pooling results and link them to vector capacity
02:12  cell 22 · Python · 1.1 s — Cross-validate the haploinsufficiency asymmetry in G2P and link pooling to capacity
02:13  cell 23 · Python · 0.0 s — Write the verification and extension report
       wrote results/ARCHIVE_VERIFICATION_REPORT.md
02:17  cell 24 · Python · 1.2 s — Test whether the size asymmetry is mutational target-size ascertainment
       (the kernel had been replaced before this cell: earlier variables were gone)
02:18  cell 25 · Python · 1.0 s — Decompose the asymmetry into inheritance and mechanism components
02:19  cell 26 · Python · 0.2 s — Test the asymmetry across discovery eras using earliest publication as proxy
02:20  cell 27 · Python · 1.6 s — Draw the four-panel main figure
       wrote results/figure1_capacity_asymmetry.png
02:21  cell 28 · Python · 1.2 s — Rebuild the main figure as a 2x2 panel layout
       wrote results/figure1_capacity_asymmetry.png
02:21  cell 29 · Python · 1.0 s — Fix the remaining layout defects in the main figure
       wrote results/figure1_capacity_asymmetry.png
02:22  cell 30 · Python · 1.2 s — Extend panel a axis so no gene is hidden, and verify
       wrote results/figure1_capacity_asymmetry.png
02:22  cell 31 · Python · 0.9 s — Move the capacity annotation clear of the legend
       wrote results/figure1_capacity_asymmetry.png
02:24  cell 32 · Python · 0.0 s — Write the full manuscript draft
       wrote results/MANUSCRIPT_DRAFT.md
02:27  cell 33 · Python · failed after 0.0 s — Pull GO annotations to characterise oversized dominant disease genes
       FileNotFoundError: [Errno 2] No such file or directory: '/root/.claude/plugins/synced/ACCOUNT-ID-REMOVED/sci-bio-gene…
02:27  cell 34 · Python · 19 s — Pull GO annotations for the disease gene panel
       wrote results/data/go_terms.tsv
02:27  cell 35 · Python · 0.1 s — Test which protein functions are enriched among oversized disease genes
02:28  cell 36 · Python · 0.1 s — Test organ-system concentration of oversized disease genes
02:28  cell 37 · Python · 0.1 s — Test whether chromatin regulators mediate the dominant size disadvantage
02:29  cell 38 · Python · 0.5 s — Draw Figure 2 on protein class and mediation
       wrote results/figure2_protein_class.png
02:31  cell 39 · Python · 0.0 s — Rewrite the manuscript with the protein-class and mediation results
       wrote results/MANUSCRIPT_DRAFT.md
02:35  cell 40 · Python · 2.1 s — Pull InterPro domain architecture for the disease gene panel
       (the kernel had been replaced before this cell: earlier variables were gone)
02:35  cell 41 · Python · failed after 11 min — Download InterPro domain coordinates for the panel genes
       ClientError: POST https://jun2026.archive.ensembl.org/biomart/martservice failed after 3 attempts (ConnectionResetErr…
03:11  cell 42 · Python · 1.7 s — Recompute reachability across all viral vector platforms with sourced capacities
       (the kernel had been replaced before this cell: earlier variables were gone)
03:12  cell 43 · Python · 1.2 s — Rebuild Figure 1 around the full platform ladder
       wrote results/figure1_platform_ladder.png
03:12  cell 44 · Python · 0.0 s — Test robustness of the discovery-era result across thresholds
03:13  cell 45 · Python · 0.5 s — Rebuild panel d with the threshold-free era result
       wrote results/figure1_platform_ladder.png
03:14  cell 46 · Python · 0.5 s — Final layout fixes to Figure 1
       wrote results/figure1_platform_ladder.png
03:15  cell 47 · Python · 0.0 s — Rewrite the manuscript around the platform-ladder reframing
       wrote results/MANUSCRIPT_DRAFT.md
03:18  cell 48 · Python · failed after 0.0 s — Download InterPro domain annotations in chunks for the 1,667 panel genes
       RuntimeError: SKILL_DIR is not set. Set it to this skill's folder, the one that holds SKILL.md and kernel.py, before …
03:18  cell 49 · Python · 1 min 46 s — Download InterPro domains in chunks with SKILL_DIR set
       wrote results/data/interpro_chunks/ip_000.tsv, results/data/interpro_chunks/ip_001.tsv, results/data/interpro_chunks/ip_002.tsv, results/data/interpro_chunks/ip_003.tsv and 8 more
03:21  cell 50 · Python · 0.3 s — Merge InterPro chunks and test whether domain architecture explains the inheritance asymmetry
       wrote results/data/interpro_domains.tsv
03:21  cell 51 · Python · 45 s — Download InterPro domains for the G2P LOF genes not already covered
       wrote results/data/interpro_chunks2/ip2_000.tsv, results/data/interpro_chunks2/ip2_001.tsv, results/data/interpro_chunks2/ip2_002.tsv, results/data/interpro_chunks2/ip2_003.tsv and 1 more
03:22  cell 52 · Python · failed after 0.3 s — Full domain architecture analysis with sanity checks and logistic decomposition
       ModuleNotFoundError: No module named 'statsmodels'
03:22  cell 53 · Python · 0.0 s — Full domain analysis with hand-rolled IRLS logistic regression
03:23  cell 54 · Python · 0.0 s — Test whether domain count, era and chromatin status are three views of one effect
03:24  cell 55 · Python · 0.8 s — Build Figure 3 on the decomposition of the inheritance asymmetry
       wrote results/figure3_decomposition.png
03:25  cell 56 · Python · 0.8 s — Rebuild Figure 3 with the legend and tick-label collisions fixed
       wrote results/figure3_decomposition.png
03:26  cell 57 · Python · failed after 0.0 s — Add the domain-architecture decomposition to the manuscript
       AssertionError: 
03:26  cell 58 · Python · 0.0 s — Add the domain-architecture decomposition to the manuscript (wrap fixed)
       wrote results/MANUSCRIPT_DRAFT.md
03:27  cell 59 · Python · 0.0 s — Recompute the removal-mediation and the cross-resource replication at one threshold
03:27  cell 60 · Python · 0.0 s — Resolve the ClinGen replication discrepancy across operationalisations
03:28  cell 61 · Python · 0.0 s — Harmonise every odds ratio to the AAV-CMV threshold with reproducible values
       wrote results/MANUSCRIPT_DRAFT.md
03:28  cell 62 · Python · 0.0 s — Name the threshold explicitly in the Figure 2 legend
       wrote results/MANUSCRIPT_DRAFT.md
03:29  cell 63 · Python · 0.0 s — Test whether the registered trial landscape already follows the capacity ladder
03:30  cell 64 · Python · 1.0 s — Classify each registered trial by vector platform from registry text
03:30  cell 65 · Python · 0.0 s — Test whether trials use the vector that cargo size permits
03:30  cell 66 · Python · 0.3 s — Check whether oversized-gene AAV trials use shortened transgenes
03:30  cell 67 · Python · 0.0 s — Inspect the DMD and ATM trial records directly
03:31  cell 68 · Python · failed after 0.0 s — Diagnose why the gene-trial matching produced false positives
       TypeError: unhashable type: 'dict'
03:31  cell 69 · Python · 0.0 s — Inspect the alias file structure and find the false-positive source
03:31  cell 70 · Python · 0.0 s — Rebuild the search terms and quantify false-positive risk
03:31  cell 71 · Python · cancelled after 25 s — Rebuild the gene-trial linkage from intervention fields with strict matching
03:32  cell 72 · Python · 4.1 s — Rebuild state and do strict gene-trial linkage by token index
       (the kernel had been stopped before this cell: earlier variables were gone)
       wrote results/data/gene_trial_map_strict.json
03:33  cell 73 · Python · 1.9 s — Re-run the size-vs-trial and platform tests on the strict linkage
03:33  cell 74 · Python · 0.0 s — List the miniaturized constructs and save the corrected trial table
       wrote results/trial_linkage_strict.csv
03:34  cell 75 · Python · 0.0 s — Rewrite the trial section around the corrected linkage
       wrote results/MANUSCRIPT_DRAFT.md
03:34  cell 76 · Python · failed after 0.0 s — Fix the abstract odds ratio and add the trial-linkage limitation
       AssertionError: NOT FOUND: Matching used gene symbols and aliases against intervention names and 
03:34  cell 77 · Python · 0.0 s — Fix the abstract odds ratio and add the trial-linkage limitation
       wrote results/MANUSCRIPT_DRAFT.md
03:37  cell 78 · Python · 19 s — Download InterPro domain boundaries for dual-AAV-addressable genes
       wrote results/data/interpro_pos/pos_000.tsv, results/data/interpro_pos/pos_001.tsv
03:37  cell 79 · Python · 0.0 s — Compute dual-AAV split feasibility from domain boundaries
       wrote results/dual_aav_split_screen.csv
03:38  cell 80 · Python · 0.0 s — Test whether family-level InterPro entries are driving the coverage
03:38  cell 81 · Python · 0.2 s — Sensitivity check excluding family-level spans, and the dominant/recessive comparison
03:38  cell 82 · Python · failed after 0.0 s — Finalise the split screen and add it to the manuscript
       AssertionError: NOT FOUND: Platform assignment comes from registry free text, not from a protocol
       wrote results/dual_aav_split_screen.csv
03:38  cell 83 · Python · 0.0 s — Get correct example genes under the primary screen and write the section
03:39  cell 84 · Python · failed after 0.0 s — Add the dual-AAV split section with corrected examples
       AssertionError: NOT FOUND: Platform assignment comes from registry free text, not from a protocol
03:39  cell 85 · Python · 0.0 s — Add the dual-AAV split section and its limitation
       wrote results/MANUSCRIPT_DRAFT.md
```

<!--
These last lines are Claude Science's own, so that Vim and Neovim
take no words of this log for their settings.
-->
