## Supplementary material for "Beyond gene identity: annotation granularity, coding-length constraints and vector capacity in the assessment of gene therapy requirements": notebook.ipynb

```
# %% [markdown]
#### `Verify the three prior-work citations in the paper plan`

# %% [code]
import glob as _glob, os, pathlib
_plugins = os.environ.get("CS_PLUGINS") or (os.environ["CS_WORKDIR"].rpartition("/claude-science-work/")[0] if os.environ.get("CS_WORKDIR") else os.environ.get("HOME", "")) + "/.claude/plugins/synced/*"
_helper_files = [f for g in ("", "~g*") for f in _glob.glob(_plugins + "/claude-science" + g + "/skills/sci-core-lit-review/kernel.py") if os.path.isfile(f) and os.access(f, os.R_OK) and (_plugins == os.environ.get("CS_PLUGINS") or os.name == "posix" and all(not s.st_mode & (0o22 if s.st_gid else 2) and s.st_uid in (0, os.getuid()) for s in map(os.stat, [f, *list(pathlib.Path(f).parents)[:8]])))]
_helper = pathlib.Path(max(_helper_files, key=os.path.getctime) if len({f.rpartition("/claude-science")[0] for f in _helper_files}) == 1 else "/helpers-not-found")
LITREV_DIR = str(_helper.parent)
exec(_helper.read_text())

dois = ["10.1038/s41467-024-50555-y", "10.3390/cells15181647", "10.1038/s41434-026-00658-6"]
res = verify_dois(dois, full=True)
for d in dois:
    r = res.get(d, {})
    print("DOI:", d)
    print("  ok:", r.get("ok"), "| registry:", r.get("registry"), "| error:", r.get("error"))
    print("  title:", r.get("title"))
    print("  authors:", r.get("authors"), "| year:", r.get("year"), "| journal:", r.get("journal"))
    print("  retracted:", r.get("retracted"), "| notices:", r.get("other_notices"))
    print()


# %% [markdown]
#### `Test reachability of the data sources the paper needs`

# %% [code]
import urllib.request, json, time

def probe(name, url, expect_json=False, timeout=25):
    req = urllib.request.Request(url, headers={"User-Agent": "research-feasibility-check"})
    t0 = time.time()
    try:
        with urllib.request.urlopen(req, timeout=timeout) as r:
            body = r.read(400)
            print(f"[OK  ] {name:28s} {r.status}  {time.time()-t0:.1f}s  {body[:110]!r}")
            return True
    except Exception as e:
        print(f"[FAIL] {name:28s} {type(e).__name__}: {str(e)[:120]}")
        return False

probe("MANE summary (NCBI FTP)", "https://ftp.ncbi.nlm.nih.gov/refseq/MANE/MANE_human/current/")
probe("Ensembl REST", "https://rest.ensembl.org/info/ping?content-type=application/json")
probe("ClinicalTrials.gov API v2", "https://clinicaltrials.gov/api/v2/studies?query.term=gene+therapy&pageSize=1")
probe("ClinVar FTP dir", "https://ftp.ncbi.nlm.nih.gov/pub/clinvar/tab_delimited/")
probe("OMIM genemap2 (needs key)", "https://data.omim.org/downloads/genemap2.txt")
probe("Orphanet / Orphadata", "https://www.orphadata.com/data/xml/en_product6.xml")
probe("openFDA", "https://api.fda.gov/drug/label.json?limit=1")
probe("HGNC complete set", "https://storage.googleapis.com/public-download-files/hgnc/tsv/tsv/hgnc_complete_set.txt")


# %% [markdown]
*A separate Python from here: the variables above aren't in it.*

# %% [markdown]
#### `Find BioMart attributes and filters for MANE Select and CDS length`

# %% [code]
SKILL_DIR = "/root/.claude/plugins/synced/ACCOUNT-ID-REMOVED/sci-bio-gene-protein-lookup/skills/sci-bio-gene-protein-lookup"
exec(open(SKILL_DIR + "/kernel.py").read())

print("MARTS:", list_marts()[:3])

attrs = list_all_attributes("hsapiens_gene_ensembl")
print("\n-- attributes matching mane / cds / length --")
for a in attrs:
    n = a["name"]
    if "mane" in n or "cds" in n or n.endswith("_length") or "transcript_length" == n:
        print(f"  {n:34s} | {a['display_name'][:48]:50s} | page={a['page']}")

flt = list_filters("hsapiens_gene_ensembl")
print("\n-- filters matching mane / canonical / biotype / chromosome --")
for f in flt:
    n = f["name"]
    if "mane" in n or "canonical" in n or n in ("biotype", "chromosome_name", "transcript_biotype"):
        print(f"  {n:34s} | {f['type']:12s} | {f['display_name'][:50]}")


# %% [markdown]
#### `Download MANE Select CDS lengths for all human protein-coding genes`

# %% [code]
SKILL_DIR = "/root/.claude/plugins/synced/ACCOUNT-ID-REMOVED/sci-bio-gene-protein-lookup/skills/sci-bio-gene-protein-lookup"
exec(open(SKILL_DIR + "/kernel.py").read())
import os
os.makedirs("data", exist_ok=True)

CHROMS = [str(c) for c in range(1, 23)] + ["X", "Y", "MT"]

res = get_data(
    "hsapiens_gene_ensembl",
    ["ensembl_gene_id", "external_gene_name", "chromosome_name",
     "ensembl_transcript_id", "cds_length"],
    {"mane_select": True, "chromosome_name": CHROMS, "biotype": "protein_coding"},
    out_path="data/mane_select_cds.tsv",
)
print(res)


# %% [markdown]
#### `Pull ClinGen gene-disease validity and dosage sensitivity tables whole`

# %% [code]
SKILL_DIR = "/root/.claude/plugins/synced/ACCOUNT-ID-REMOVED/sci-bio-human-genetics/skills/sci-bio-human-genetics"
exec(open(SKILL_DIR + "/kernel.py").read())
import csv, os, collections
os.makedirs("data", exist_ok=True)

val = clingen_gene_validity()
print("validity total:", val["total"], "| source:", val["source"])
vr = val["records"]
print("classifications:", collections.Counter(r["classification"] for r in vr).most_common())
print("distinct genes:", len({r["gene_symbol"] for r in vr}))
print("moi examples:", collections.Counter(r["moi"] for r in vr).most_common(8))

with open("data/clingen_gene_validity.csv", "w", newline="") as fh:
    w = csv.DictWriter(fh, fieldnames=list(vr[0].keys()))
    w.writeheader(); w.writerows(vr)

dos = clingen_dosage_sensitivity()
dr = dos["records"]
print("\ndosage total:", dos["total"], "| distinct genes:", len({r["symbol"] for r in dr}))
hi = collections.Counter((r["haploinsufficiency"] or {}).get("label", "None") for r in dr)
print("haploinsufficiency labels:", hi.most_common())

flat = []
for r in dr:
    row = {k: v for k, v in r.items() if k not in ("haploinsufficiency", "triplosensitivity")}
    row["haplo_code"]  = (r["haploinsufficiency"] or {}).get("code")
    row["haplo_label"] = (r["haploinsufficiency"] or {}).get("label")
    row["triplo_code"] = (r["triplosensitivity"] or {}).get("code")
    flat.append(row)
with open("data/clingen_dosage.csv", "w", newline="") as fh:
    w = csv.DictWriter(fh, fieldnames=list(flat[0].keys()))
    w.writeheader(); w.writerows(flat)
print("\nwrote both CSVs")


# %% [markdown]
#### `Merge CDS lengths with ClinGen and compute vector-capacity exclusion fractions`

# %% [code]
import csv, collections, statistics, json

# --- load MANE CDS lengths -------------------------------------------------
cds = {}
with open("data/mane_select_cds.tsv") as fh:
    for row in csv.DictReader(fh, delimiter="\t"):
        try:
            L = int(row["cds_length"])
        except (ValueError, TypeError):
            continue
        sym = row["external_gene_name"].strip()
        if sym:
            cds[sym] = L
print("MANE genes with CDS length:", len(cds))

# --- ClinGen validity ------------------------------------------------------
val = list(csv.DictReader(open("data/clingen_gene_validity.csv")))
dos = {r["symbol"]: r for r in csv.DictReader(open("data/clingen_dosage.csv"))}

STRONG = {"Definitive", "Strong"}
# best classification + mode of inheritance per gene
gene_moi = collections.defaultdict(set)
gene_cls = collections.defaultdict(set)
for r in val:
    gene_cls[r["gene_symbol"]].add(r["classification"])
    gene_moi[r["gene_symbol"]].add(r["moi"])

solid = {g for g, c in gene_cls.items() if c & STRONG}
print("ClinGen Definitive/Strong genes:", len(solid))

# --- loss-of-function / replacement-amenable subset ------------------------
def lof_amenable(g):
    moi = gene_moi[g]
    if "AR" in moi:                      # biallelic LoF -> replacement plausible
        return True
    d = dos.get(g)
    if d and d.get("haplo_code") == "3": # proven haploinsufficiency
        return True
    return False

amen = {g for g in solid if lof_amenable(g)}
matched = {g: cds[g] for g in amen if g in cds}
print("replacement-amenable (Def/Strong + LoF):", len(amen),
      "| with MANE CDS:", len(matched))

# --- capacity bands (CDS budget in bp, after cassette overhead) ------------
BANDS = [
    ("Single AAV, conservative cassette", 2700),
    ("Single AAV, typical cassette",      3100),
    ("Single AAV, minimal cassette",      3600),
    ("Dual AAV (split)",                  7000),
    ("Lentivirus",                        7500),
]
L = sorted(matched.values())
n = len(L)
print(f"\nCDS length, n={n}: median {statistics.median(L)} bp, "
      f"IQR {L[n//4]}-{L[3*n//4]}, max {max(L)} ({max(matched, key=matched.get)})")

print("\nFraction of replacement-amenable disease genes that do NOT fit:")
for name, cap in BANDS:
    over = sum(1 for x in L if x > cap)
    print(f"  {name:36s} cap {cap:5d} bp -> {over:5d}/{n}  ({100*over/n:5.1f}% excluded)")

# background: all MANE genes, for comparison
allL = sorted(cds.values())
print("\nSame cut-offs across all 19k MANE genes (background):")
for name, cap in BANDS[:3]:
    over = sum(1 for x in allL if x > cap)
    print(f"  {name:36s} -> {100*over/len(allL):5.1f}% excluded")

json.dump({"n_amenable": n, "bands": BANDS}, open("data/_scratch_bands.json", "w"))


# %% [markdown]
#### `Test whether replacement-amenable disease genes are enriched above AAV capacity`

# %% [code]
import csv, collections, statistics, math

cds = {}
with open("data/mane_select_cds.tsv") as fh:
    for row in csv.DictReader(fh, delimiter="\t"):
        try: L = int(row["cds_length"])
        except (ValueError, TypeError): continue
        if row["external_gene_name"].strip(): cds[row["external_gene_name"].strip()] = L

val = list(csv.DictReader(open("data/clingen_gene_validity.csv")))
dos = {r["symbol"]: r for r in csv.DictReader(open("data/clingen_dosage.csv"))}
gene_moi, gene_cls = collections.defaultdict(set), collections.defaultdict(set)
for r in val:
    gene_cls[r["gene_symbol"]].add(r["classification"]); gene_moi[r["gene_symbol"]].add(r["moi"])
solid = {g for g, c in gene_cls.items() if c & {"Definitive", "Strong"}}
amen = {g for g in solid if "AR" in gene_moi[g] or (dos.get(g, {}).get("haplo_code") == "3")}

A = {g: cds[g] for g in amen if g in cds}                 # amenable
B = {g: v for g, v in cds.items() if g not in amen}       # the rest of the proteome
CAP = 3100

a_over = sum(1 for v in A.values() if v > CAP); a_n = len(A)
b_over = sum(1 for v in B.values() if v > CAP); b_n = len(B)
print(f"amenable  : {a_over}/{a_n} over {CAP} bp = {100*a_over/a_n:.1f}%")
print(f"background: {b_over}/{b_n} over {CAP} bp = {100*b_over/b_n:.1f}%")

try:
    from scipy.stats import fisher_exact, mannwhitneyu
    odds, p = fisher_exact([[a_over, a_n - a_over], [b_over, b_n - b_over]])
    u, pu = mannwhitneyu(list(A.values()), list(B.values()), alternative="greater")
    print(f"\nFisher exact: OR = {odds:.2f}, p = {p:.3g}")
    print(f"Mann-Whitney (amenable > background): U = {u:.0f}, p = {pu:.3g}")
    HAVE_SCIPY = True
except ImportError:
    HAVE_SCIPY = False
    print("\nscipy not installed - requesting it next")

print(f"\nmedian CDS  amenable {statistics.median(A.values()):.0f} bp "
      f"vs background {statistics.median(B.values()):.0f} bp")

# how much of the excess is just 'recessive enzymes are big'? split by inheritance
ar_only = {g: v for g, v in A.items() if "AR" in gene_moi[g]}
hi_only = {g: v for g, v in A.items() if "AR" not in gene_moi[g]}
for label, d in (("AR (biallelic LoF)", ar_only), ("haploinsufficient AD/XL", hi_only)):
    if d:
        o = sum(1 for v in d.values() if v > CAP)
        print(f"  {label:26s} n={len(d):5d}  median {statistics.median(d.values()):6.0f} bp  "
              f"{100*o/len(d):5.1f}% over cap")

print("\nLargest replacement-amenable disease genes:")
for g, v in sorted(A.items(), key=lambda kv: -kv[1])[:12]:
    print(f"  {g:12s} {v:7d} bp   moi={'/'.join(sorted(gene_moi[g]))}")


# %% [markdown]
#### `Write the merged disease-gene panel with CDS lengths and capacity flags`

# %% [code]
import csv, collections

cds, tx = {}, {}
with open("data/mane_select_cds.tsv") as fh:
    for row in csv.DictReader(fh, delimiter="\t"):
        try: L = int(row["cds_length"])
        except (ValueError, TypeError): continue
        s = row["external_gene_name"].strip()
        if s: cds[s] = L; tx[s] = row["ensembl_transcript_id"]

val = list(csv.DictReader(open("data/clingen_gene_validity.csv")))
dos = {r["symbol"]: r for r in csv.DictReader(open("data/clingen_dosage.csv"))}
RANK = {"Definitive":6,"Strong":5,"Moderate":4,"Limited":3,"Disputed":2,"Refuted":1}
best, moi, dis = {}, collections.defaultdict(set), collections.defaultdict(set)
for r in val:
    g, c = r["gene_symbol"], r["classification"]
    if RANK.get(c,0) > RANK.get(best.get(g,""),0): best[g] = c
    moi[g].add(r["moi"]); dis[g].add(r["disease_label"])

rows = []
for g, c in best.items():
    if c not in ("Definitive","Strong") or g not in cds: continue
    d = dos.get(g, {})
    hc = d.get("haplo_code")
    amen = ("AR" in moi[g]) or (hc == "3")
    if not amen: continue
    L = cds[g]
    rows.append({
        "gene_symbol": g, "mane_transcript": tx[g], "cds_length_bp": L,
        "clingen_classification": c,
        "mode_of_inheritance": "/".join(sorted(moi[g])),
        "n_diseases": len(dis[g]),
        "example_disease": sorted(dis[g])[0],
        "haploinsufficiency_code": hc or "",
        "fits_single_aav_conservative_2700": int(L <= 2700),
        "fits_single_aav_typical_3100":      int(L <= 3100),
        "fits_single_aav_minimal_3600":      int(L <= 3600),
        "fits_dual_aav_7000":                int(L <= 7000),
        "fits_lentivirus_7500":              int(L <= 7500),
    })
rows.sort(key=lambda r: -r["cds_length_bp"])
with open("disease_gene_capacity_panel.csv", "w", newline="") as fh:
    w = csv.DictWriter(fh, fieldnames=list(rows[0].keys())); w.writeheader(); w.writerows(rows)
print("rows:", len(rows))
print("unreachable even by lentivirus:", sum(1 for r in rows if not r["fits_lentivirus_7500"]))


# %% [markdown]
#### `Test the size enrichment against curation-matched backgrounds`

# %% [code]
import csv, collections, statistics
from scipy.stats import fisher_exact, mannwhitneyu

cds = {}
with open("data/mane_select_cds.tsv") as fh:
    for row in csv.DictReader(fh, delimiter="\t"):
        try: L = int(row["cds_length"])
        except (ValueError, TypeError): continue
        s = row["external_gene_name"].strip()
        if s: cds[s] = L

val = list(csv.DictReader(open("data/clingen_gene_validity.csv")))
dos = {r["symbol"]: r for r in csv.DictReader(open("data/clingen_dosage.csv"))}
gene_moi, gene_cls = collections.defaultdict(set), collections.defaultdict(set)
for r in val:
    gene_cls[r["gene_symbol"]].add(r["classification"]); gene_moi[r["gene_symbol"]].add(r["moi"])

curated   = set(gene_cls) | set(dos)                       # every gene ClinGen looked at
solid     = {g for g, c in gene_cls.items() if c & {"Definitive","Strong"}}
amenable  = {g for g in solid if "AR" in gene_moi[g] or dos.get(g,{}).get("haplo_code")=="3"}
CAP = 3100

def contrast(label, fg_syms, bg_syms):
    fg = [cds[g] for g in fg_syms if g in cds]
    bg = [cds[g] for g in bg_syms if g in cds]
    if not fg or not bg: print(f"{label}: empty"); return
    fo, bo = sum(v>CAP for v in fg), sum(v>CAP for v in bg)
    orr, p = fisher_exact([[fo, len(fg)-fo], [bo, len(bg)-bo]])
    _, pu  = mannwhitneyu(fg, bg, alternative="greater")
    print(f"{label}")
    print(f"   foreground {fo:5d}/{len(fg):5d} = {100*fo/len(fg):5.1f}% over cap, median {statistics.median(fg):6.0f} bp")
    print(f"   background {bo:5d}/{len(bg):5d} = {100*bo/len(bg):5.1f}% over cap, median {statistics.median(bg):6.0f} bp")
    print(f"   OR = {orr:5.2f}   Fisher p = {p:.3g}   MWU p = {pu:.3g}\n")

print("=== 1. vs whole proteome (the naive comparison) ===")
contrast("amenable vs all other MANE genes", amenable, set(cds) - amenable)

print("=== 2. CURATION-MATCHED: vs other genes ClinGen curated but that failed the filter ===")
contrast("amenable vs other ClinGen-curated genes", amenable, curated - amenable)

print("=== 3. vs OMIM-morbid genes in ClinGen's dosage table ===")
morbid = {g for g, r in dos.items() if r.get("morbid") == "Yes"}
contrast("amenable vs OMIM-morbid, non-amenable", amenable, morbid - amenable)

print("=== 4. Within curated genes only: does LoF mechanism itself track size? ===")
cur_not_amen = curated - amenable
print(f"   curated total {len(curated)}, amenable {len(amenable)}, other {len(cur_not_amen)}")
gof_like = {g for g in solid if g not in amenable}
contrast("amenable (LoF) vs Definitive/Strong non-LoF", amenable, gof_like)


# %% [markdown]
#### `Test whether the haploinsufficiency sub-finding survives`

# %% [code]
import csv, collections, statistics
from scipy.stats import fisher_exact, mannwhitneyu

cds = {}
with open("data/mane_select_cds.tsv") as fh:
    for row in csv.DictReader(fh, delimiter="\t"):
        try: L = int(row["cds_length"])
        except (ValueError, TypeError): continue
        s = row["external_gene_name"].strip()
        if s: cds[s] = L
val = list(csv.DictReader(open("data/clingen_gene_validity.csv")))
dos = {r["symbol"]: r for r in csv.DictReader(open("data/clingen_dosage.csv"))}
moi, cls = collections.defaultdict(set), collections.defaultdict(set)
for r in val:
    cls[r["gene_symbol"]].add(r["classification"]); moi[r["gene_symbol"]].add(r["moi"])
solid = {g for g,c in cls.items() if c & {"Definitive","Strong"}}
amen  = {g for g in solid if "AR" in moi[g] or dos.get(g,{}).get("haplo_code")=="3"}
CAP = 3100

ar = [cds[g] for g in amen if g in cds and "AR" in moi[g]]
hi = [cds[g] for g in amen if g in cds and "AR" not in moi[g]]
ao, ho = sum(v>CAP for v in ar), sum(v>CAP for v in hi)
orr, p = fisher_exact([[ho, len(hi)-ho], [ao, len(ar)-ao]])
_, pu  = mannwhitneyu(hi, ar, alternative="greater")
print("Haploinsufficient AD/XL vs biallelic recessive, within replacement-amenable set")
print(f"  AD/XL haploinsufficient : {ho:4d}/{len(hi):4d} = {100*ho/len(hi):5.1f}% over cap, median {statistics.median(hi):6.0f} bp")
print(f"  AR biallelic            : {ao:4d}/{len(ar):4d} = {100*ao/len(ar):5.1f}% over cap, median {statistics.median(ar):6.0f} bp")
print(f"  OR = {orr:.2f}   Fisher p = {p:.3g}   MWU p = {pu:.3g}")

# and the plain descriptive result that does not depend on any contrast
L = sorted(cds[g] for g in amen if g in cds)
n = len(L)
print(f"\nDescriptive (no comparison needed), n={n} replacement-amenable disease genes:")
for name, cap in [("single AAV conservative",2700),("single AAV typical",3100),
                  ("single AAV minimal",3600),("dual AAV",7000),("lentivirus",7500)]:
    o = sum(v>cap for v in L)
    print(f"  {name:24s} {cap:5d} bp -> {o:4d} genes ({100*o/n:4.1f}%) out of reach")


# %% [markdown]
#### `Download gene therapy trial records from ClinicalTrials.gov`

# %% [code]
import urllib.request, urllib.parse, json, time, os
os.makedirs("data", exist_ok=True)

BASE = "https://clinicaltrials.gov/api/v2/studies"
FIELDS = ("NCTId|BriefTitle|OfficialTitle|Condition|InterventionName|"
          "InterventionOtherName|InterventionDescription|Phase|OverallStatus|"
          "StartDate|StudyType|BriefSummary")

def pull(term, cap=6000):
    out, token = [], None
    while len(out) < cap:
        q = {"query.term": term, "pageSize": "1000", "fields": FIELDS,
             "countTotal": "true"}
        if token: q["pageToken"] = token
        url = BASE + "?" + urllib.parse.urlencode(q)
        req = urllib.request.Request(url, headers={"User-Agent": "gene-delivery-study"})
        with urllib.request.urlopen(req, timeout=90) as r:
            d = json.load(r)
        out.extend(d.get("studies", []))
        token = d.get("nextPageToken")
        if not token: break
        time.sleep(0.4)
    return out, d.get("totalCount")

TERMS = ["gene therapy", "gene transfer", "AAV vector", "lentiviral vector",
         "adeno-associated virus gene", "gene replacement therapy"]
seen, studies = set(), []
for t in TERMS:
    s, total = pull(t)
    new = [x for x in s if x["protocolSection"]["identificationModule"]["nctId"] not in seen]
    for x in new: seen.add(x["protocolSection"]["identificationModule"]["nctId"])
    studies.extend(new)
    print(f"{t:32s} total={total:6}  fetched={len(s):5}  new={len(new):5}  running={len(studies)}")

json.dump(studies, open("data/ct_gov_gene_therapy.json", "w"))
print("\nunique studies:", len(studies))


# %% [markdown]
#### `Download gene therapy trial records from ClinicalTrials.gov (fixed)`

# %% [code]
import urllib.request, urllib.parse, json, time, os
os.makedirs("data", exist_ok=True)
BASE = "https://clinicaltrials.gov/api/v2/studies"
FIELDS = ("NCTId|BriefTitle|OfficialTitle|Condition|InterventionName|"
          "InterventionOtherName|InterventionDescription|Phase|OverallStatus|"
          "StartDate|StudyType|BriefSummary")

def pull(term, cap=8000):
    out, token, total = [], None, None
    while len(out) < cap:
        q = {"query.term": term, "pageSize": "1000", "fields": FIELDS}
        if token is None: q["countTotal"] = "true"
        else: q["pageToken"] = token
        url = BASE + "?" + urllib.parse.urlencode(q)
        req = urllib.request.Request(url, headers={"User-Agent": "gene-delivery-study"})
        with urllib.request.urlopen(req, timeout=90) as r:
            d = json.load(r)
        if total is None: total = d.get("totalCount")
        out.extend(d.get("studies", []))
        token = d.get("nextPageToken")
        if not token: break
        time.sleep(0.4)
    return out, total

TERMS = ["gene therapy", "gene transfer", "AAV vector", "lentiviral vector",
         "adeno-associated virus gene", "gene replacement therapy"]
seen, studies = set(), []
for t in TERMS:
    s, total = pull(t)
    new = [x for x in s if x["protocolSection"]["identificationModule"]["nctId"] not in seen]
    for x in new: seen.add(x["protocolSection"]["identificationModule"]["nctId"])
    studies.extend(new)
    print(f"{t:30s} total={str(total):>7}  fetched={len(s):5}  new={len(new):5}  cum={len(studies)}")

json.dump(studies, open("data/ct_gov_gene_therapy.json", "w"))
print("\nunique studies:", len(studies))
ex = studies[0]["protocolSection"]
print("\nexample modules:", list(ex.keys()))


# %% [markdown]
#### `Filter to genuine vector trials and match gene symbols`

# %% [code]
import json, re, csv, collections

studies = json.load(open("data/ct_gov_gene_therapy.json"))

VECTOR = re.compile(r"\b(aav\d*|raav|adeno-?associated|lentivir\w*|retrovir\w*|"
                    r"gene therap\w*|gene transfer|gene replacement|"
                    r"\w+gene \w*parvovec|\w+vec\b|viral vector|transgene)\b", re.I)

def blob(s):
    ps = s["protocolSection"]
    bits = [ps["identificationModule"].get("briefTitle",""),
            ps["identificationModule"].get("officialTitle","")]
    bits += ps.get("conditionsModule", {}).get("conditions", [])
    for iv in ps.get("armsInterventionsModule", {}).get("interventions", []):
        bits += [iv.get("name",""), iv.get("description","")]
        bits += iv.get("otherNames", []) or []
    bits.append(ps.get("descriptionModule", {}).get("briefSummary",""))
    return " \n ".join(b for b in bits if b)

def ivblob(s):
    ps = s["protocolSection"]
    bits = [ps["identificationModule"].get("briefTitle",""),
            ps["identificationModule"].get("officialTitle","")]
    for iv in ps.get("armsInterventionsModule", {}).get("interventions", []):
        bits += [iv.get("name",""), iv.get("description","")]
        bits += iv.get("otherNames", []) or []
    return " \n ".join(b for b in bits if b)

kept = [s for s in studies if VECTOR.search(ivblob(s))]
print(f"studies pulled {len(studies)} -> vector-intervention trials {len(kept)}")

# ---- gene symbols to look for -------------------------------------------
panel = list(csv.DictReader(open("disease_gene_capacity_panel.csv")))
symbols = {r["gene_symbol"] for r in panel}
STOP = {"AGE","AIM","ALL","AND","ARM","ART","BAD","CAD","CAN","CAT","CELL","CLOCK",
        "COPE","DAY","END","FAT","FOR","GAS","GC","HAT","HR","IMPACT","LARGE","MAP",
        "MARS","MAX","MET","MICE","MINI","NET","NODAL","NOT","OUT","PACS","PIGS",
        "REST","SET","SHE","SON","SPARC","STAR","T","TANK","TEC","THE","TIMP","TYPE",
        "WARS","WAS","AAV","CARD","CAST","MIR","PAN","PIN","POLE","RAN","SRI","TH"}
cands = sorted(s for s in symbols if len(s) >= 3 and s not in STOP)
print("candidate symbols:", len(cands))

PAT = re.compile(r"(?<![A-Za-z0-9])(" + "|".join(map(re.escape, cands)) + r")(?![A-Za-z0-9])")

gene_trials = collections.defaultdict(set)
for s in kept:
    nct = s["protocolSection"]["identificationModule"]["nctId"]
    for m in set(PAT.findall(ivblob(s))):      # intervention+title only: stricter
        gene_trials[m].add(nct)

print("genes with >=1 matched vector trial:", len(gene_trials))
top = sorted(gene_trials.items(), key=lambda kv: -len(kv[1]))[:20]
print("\nmost-trialled genes (sanity check):")
for g, v in top: print(f"  {g:10s} {len(v):4d}")

json.dump({g: sorted(v) for g, v in gene_trials.items()},
          open("data/gene_trial_map.json", "w"))


# %% [markdown]
#### `Fetch gene aliases to improve trial matching recall`

# %% [code]
SKILL_DIR = "/root/.claude/plugins/synced/ACCOUNT-ID-REMOVED/sci-bio-gene-protein-lookup/skills/sci-bio-gene-protein-lookup"
exec(open(SKILL_DIR + "/kernel.py").read())
import csv, json

panel = list(csv.DictReader(open("disease_gene_capacity_panel.csv")))
syms = sorted({r["gene_symbol"] for r in panel})
print("querying aliases for", len(syms), "genes")

res = query_genes(syms, fields="symbol,alias,name", species="human")
print("keys:", list(res.keys())[:8])

hits = res.get("hits") or res.get("records") or res.get("out") or []
print("hits:", len(hits), "| not found:", len(res.get("not_found", res.get("missing", []))))
if hits:
    print("example:", json.dumps(hits[0])[:400])
json.dump(res, open("data/mygene_aliases.json", "w"))


# %% [markdown]
#### `Rematch trials using gene symbols plus aliases, and test size against trial activity`

# %% [code]
import json, re, csv, collections, statistics
from scipy.stats import fisher_exact, mannwhitneyu

studies = json.load(open("data/ct_gov_gene_therapy.json"))
alias_raw = json.load(open("data/mygene_aliases.json"))
panel = list(csv.DictReader(open("disease_gene_capacity_panel.csv")))
cdslen = {r["gene_symbol"]: int(r["cds_length_bp"]) for r in panel}
moi    = {r["gene_symbol"]: r["mode_of_inheritance"] for r in panel}

VECTOR = re.compile(r"\b(aav\d*|raav|adeno-?associated|lentivir\w*|retrovir\w*|"
                    r"gene therap\w*|gene transfer|gene replacement|"
                    r"\w+gene \w*parvovec|\w+vec\b|viral vector|transgene)\b", re.I)
def ivblob(s):
    ps = s["protocolSection"]
    b = [ps["identificationModule"].get("briefTitle",""),
         ps["identificationModule"].get("officialTitle","")]
    for iv in ps.get("armsInterventionsModule", {}).get("interventions", []):
        b += [iv.get("name",""), iv.get("description","")] + (iv.get("otherNames") or [])
    return " \n ".join(x for x in b if x)
kept = [s for s in studies if VECTOR.search(ivblob(s))]

STOP = {"AGE","AIM","ALL","AND","ARM","ART","BAD","CAD","CAN","CAT","CELL","CLOCK","COPE",
        "DAY","END","FAT","FOR","GAS","HAT","IMPACT","LARGE","MAP","MARS","MAX","MET","MICE",
        "MINI","NET","NODAL","NOT","OUT","PACS","PIGS","REST","SET","SHE","SON","SPARC","STAR",
        "TANK","TEC","THE","TIMP","TYPE","WARS","WAS","AAV","CARD","CAST","MIR","PAN","PIN",
        "POLE","RAN","SRI","AMT","ADULT","HELP","DOSE","GENE","CURE","HOPE","LIGHT","PATH",
        "PLAN","SAFE","STOP","TEST","TRIAL","FIRST","PHASE","GROUP","HEART","BRAIN","BLOOD"}

term2gene = {}
for rec in alias_raw["records"]:
    g = rec.get("symbol") or rec.get("query")
    if g not in cdslen: continue
    terms = {g} | {a for a in (rec.get("alias") or []) if isinstance(a, str)}
    for t in terms:
        t = t.strip()
        if len(t) < 3 or t.upper() in STOP: continue
        if not re.fullmatch(r"[A-Za-z0-9][A-Za-z0-9._-]*", t): continue
        if t.isdigit(): continue
        term2gene.setdefault(t.upper(), set()).add(g)

print("search terms:", len(term2gene), "covering", len({g for v in term2gene.values() for g in v}), "genes")
PAT = re.compile(r"(?<![A-Za-z0-9])(" + "|".join(sorted(map(re.escape, term2gene), key=len, reverse=True)) + r")(?![A-Za-z0-9])", re.I)

gene_trials = collections.defaultdict(set)
for s in kept:
    nct = s["protocolSection"]["identificationModule"]["nctId"]
    for m in set(PAT.findall(ivblob(s))):
        for g in term2gene.get(m.upper(), ()):
            gene_trials[g].add(nct)

print("genes with >=1 vector trial:", len(gene_trials), "of", len(cdslen))
for g in ("SMN1","F8","F9","HBB","CFTR","DMD","RPE65","OTC","GAA","USH2A","ABCA4","CEP290"):
    print(f"   {g:8s} {len(gene_trials.get(g, ())):3d} trials  cds={cdslen.get(g,'-')}")

CAP = 3100
withT = [cdslen[g] for g in cdslen if gene_trials.get(g)]
noT   = [cdslen[g] for g in cdslen if not gene_trials.get(g)]
wo, no_ = sum(v>CAP for v in withT), sum(v>CAP for v in noT)
orr, p = fisher_exact([[wo, len(withT)-wo], [no_, len(noT)-no_]])
_, pu = mannwhitneyu(withT, noT, alternative="less")
print(f"\nhas trial   : n={len(withT):4d}  median {statistics.median(withT):6.0f} bp  {100*wo/len(withT):5.1f}% over cap")
print(f"no trial    : n={len(noT):4d}  median {statistics.median(noT):6.0f} bp  {100*no_/len(noT):5.1f}% over cap")
print(f"Fisher OR (over-cap | has trial) = {orr:.2f}, p = {p:.3g}")
print(f"Mann-Whitney (trialled genes SMALLER) p = {pu:.3g}")
json.dump({g: sorted(v) for g, v in gene_trials.items()}, open("data/gene_trial_map_v2.json","w"))


# %% [markdown]
*A separate Python from here: the variables above aren't in it.*

# %% [markdown]
#### `Check which data files survived and verify the ClinGen pull is complete`

# %% [code]
import os, csv, json, collections

for root, dirs, files in os.walk("."):
    dirs[:] = [d for d in dirs if not d.startswith(".")]
    for f in sorted(files):
        p = os.path.join(root, f)
        print(f"{os.path.getsize(p):>12,}  {p}")

print("\n--- completeness check on the ClinGen pull ---")
val = list(csv.DictReader(open("data/clingen_gene_validity.csv")))
dos = list(csv.DictReader(open("data/clingen_dosage.csv")))
print("validity rows:", len(val), "| distinct genes:", len({r['gene_symbol'] for r in val}))
print("dosage rows  :", len(dos), "| distinct genes:", len({r['symbol'] for r in dos}))
print("validity classifications:", collections.Counter(r["classification"] for r in val).most_common())
print("blank gene symbols:", sum(1 for r in val if not r["gene_symbol"].strip()))
print("blank mondo ids  :", sum(1 for r in val if not r["mondo_id"].strip()))
print("columns:", list(val[0].keys()))


# %% [markdown]
*A separate Python from here: the variables above aren't in it.*

# %% [markdown]
#### `Probe Gene2Phenotype bulk download endpoints at EBI`

# %% [code]
import urllib.request, urllib.error, json

CANDS = [
 "https://www.ebi.ac.uk/gene2phenotype/api/panel/",
 "https://www.ebi.ac.uk/gene2phenotype/api/panel/all/download/",
 "https://www.ebi.ac.uk/gene2phenotype/downloads/DDG2P.csv.gz",
 "https://www.ebi.ac.uk/gene2phenotype/downloads/",
 "https://www.ebi.ac.uk/gene2phenotype/",
]
for u in CANDS:
    req = urllib.request.Request(u, headers={"User-Agent": "gene-delivery-study"})
    try:
        with urllib.request.urlopen(req, timeout=45) as r:
            head = r.read(300)
            print(f"[OK  {r.status}] {u}\n        ctype={r.headers.get('Content-Type')} len={r.headers.get('Content-Length')}\n        {head[:160]!r}\n")
    except urllib.error.HTTPError as e:
        print(f"[HTTP {e.code}] {u}  {str(e.read(200))[:150]}")
    except Exception as e:
        print(f"[FAIL] {u}  {type(e).__name__}: {str(e)[:150]}")


# %% [markdown]
*A separate Python from here: the variables above aren't in it.*

# %% [markdown]
#### `Unpack the uploaded archive and inventory its contents`

# %% [code]
import os, zipfile, collections, pathlib

WD = os.environ.get("CS_WORKDIR", ".")
dest = os.path.join(WD, ".cache", "user_archive")
os.makedirs(dest, exist_ok=True)

src = "/mnt/user-data/uploads/eb2b561a-Gene_Therapy_Master_Research_Through_Stage_37.zip"
print("archive bytes:", os.path.getsize(src))

with zipfile.ZipFile(src) as z:
    names = z.namelist()
    print("entries:", len(names))
    z.extractall(dest)

ext = collections.Counter(pathlib.Path(n).suffix.lower() for n in names if not n.endswith("/"))
print("\nby extension:", ext.most_common())

rows = []
for root, dirs, files in os.walk(dest):
    dirs[:] = [d for d in dirs if d not in ("__MACOSX",)]
    for f in files:
        p = os.path.join(root, f)
        rows.append((os.path.getsize(p), os.path.relpath(p, dest)))
rows.sort(key=lambda r: -r[0])
print(f"\nfiles on disk: {len(rows)}  total {sum(r[0] for r in rows):,} bytes\n")
for sz, rel in rows[:70]:
    print(f"{sz:>12,}  {rel}")
if len(rows) > 70:
    print(f"... and {len(rows)-70} more")


# %% [markdown]
#### `Read the archive's documentation and latest-stage outputs`

# %% [code]
import os, pathlib
BASE = os.path.join(os.environ["CS_WORKDIR"], ".cache", "user_archive",
                    "Gene_Therapy_Master_Research_Through_Stage_37")

mds = []
for root, dirs, files in os.walk(BASE):
    dirs[:] = [d for d in dirs if d != "__MACOSX"]
    for f in files:
        if f.lower().endswith((".md", ".txt")):
            mds.append(os.path.join(root, f))
mds.sort()
print(f"{len(mds)} md/txt files\n")
for m in mds:
    print(f"  {os.path.getsize(m):>8,}  {os.path.relpath(m, BASE)}")


# %% [markdown]
#### `Inspect G2P panel structure and reproduce Stage 31 base counts`

# %% [code]
import os, glob, csv, collections
RAW = "/root/claude-science-work/claude-042486f3/.cache/user_archive/Gene_Therapy_Master_Research_Through_Stage_37/01_Raw_datasets"
files = sorted(glob.glob(os.path.join(RAW, "G2P_*.csv")))
print("panels:", [os.path.basename(f) for f in files])

rows, header = [], None
for f in files:
    with open(f, newline="", encoding="utf-8-sig") as fh:
        rd = csv.DictReader(fh)
        if header is None:
            header = rd.fieldnames
            print("\ncolumns:", header)
        n = 0
        for r in rd:
            r["_panel"] = os.path.basename(f)
            rows.append(r); n += 1
    print(f"  {os.path.basename(f):28s} {n:5d} rows")

print("\ntotal input rows:", len(rows))

# dedupe identical full rows (ignoring the panel tag, as Stage 31 describes)
def key(r): return tuple((k, r[k]) for k in header)
seen, uniq = set(), []
for r in rows:
    k = key(r)
    if k in seen: continue
    seen.add(k); uniq.append(r)
print("unique full rows:", len(uniq), "| identical duplicates removed:", len(rows)-len(uniq))

idcol = next((c for c in header if c.lower() in ("g2p id","g2p_id","id")), None)
print("\nid column:", idcol, "| distinct ids:", len({r[idcol] for r in uniq}) if idcol else "n/a")
print("\nexample row:")
for k in header[:20]:
    print(f"   {k:34s} = {uniq[0][k][:70]!r}")


# %% [markdown]
#### `Verify Stage 31 pooling results and link them to vector capacity`

# %% [code]
import os, glob, csv, collections
RAW = "/root/claude-science-work/claude-042486f3/.cache/user_archive/Gene_Therapy_Master_Research_Through_Stage_37/01_Raw_datasets"

rows, header = [], None
for f in sorted(glob.glob(os.path.join(RAW, "G2P_*.csv"))):
    with open(f, newline="", encoding="utf-8-sig") as fh:
        rd = csv.DictReader(fh); header = header or rd.fieldnames
        rows.extend(list(rd))
seen, g2p = set(), []
for r in rows:
    k = tuple((c, r[c]) for c in header)
    if k not in seen: seen.add(k); g2p.append(r)

DS = {"definitive", "strong"}
ds = [r for r in g2p if r["confidence"].strip().lower() in DS]
print(f"definitive/strong records: {len(ds)}   (Stage 31 said 2929)")
hgnc_ds = {r["hgnc id"].strip() for r in ds if r["hgnc id"].strip()}
print(f"distinct HGNC in those:    {len(hgnc_ds)}   (Stage 31 said 2458)")

mech = collections.Counter(r["molecular mechanism"].strip().lower() for r in ds)
print("\nmechanism counts:", mech.most_common(8))
print(f"  loss of function = {mech['loss of function']} ({100*mech['loss of function']/len(ds):.2f}%)   (Stage 31: 1980, 67.60%)")

# ---- ClinGen definitive/strong pairs -------------------------------------
cg = list(csv.DictReader(open("data/clingen_gene_validity.csv")))
cg_ds = [r for r in cg if r["classification"] in ("Definitive","Strong")]
cg_pairs = {(r["hgnc_id"].strip(), r["mondo_id"].strip()) for r in cg_ds
            if r["hgnc_id"].strip() and r["mondo_id"].strip()}
print(f"\nClinGen definitive/strong pairs: {len(cg_pairs)}   (Stage 31 said 2404)")

def norm_hgnc(v):
    v = v.strip()
    return v if v.upper().startswith("HGNC:") else (f"HGNC:{v}" if v else "")

g2p_by_pair = collections.defaultdict(list)
g2p_by_gene = collections.defaultdict(list)
for r in ds:
    h, m = norm_hgnc(r["hgnc id"]), r["disease MONDO"].strip()
    if h: g2p_by_gene[h].append(r)
    if h and m: g2p_by_pair[(h, m)].append(r)

cg_genes = {h for h, _ in cg_pairs}
gene_only = {p for p in cg_pairs if p[0] in g2p_by_gene}
exact     = {p for p in cg_pairs if p in g2p_by_pair}
print(f"gene-only matches : {len(gene_only)}   (Stage 31 said 1714)")
print(f"exact HGNC+MONDO  : {len(exact)}  ({100*len(exact)/len(cg_pairs):.2f}%)   (Stage 31 said 713, 29.66%)")

# ---- pooling effect -------------------------------------------------------
SPEC = {"loss of function", "gain of function", "dominant negative",
        "undetermined non-loss-of-function"}
def specset(recs):
    return {r["molecular mechanism"].strip().lower() for r in recs} & SPEC

affected, added_labels, no_pair_mech = 0, 0, 0
nonlof_pair, nonlof_gene, lof_pair, lof_gene = set(), set(), set(), set()
NONLOF = SPEC - {"loss of function"}
for p in exact:
    pair_m = specset(g2p_by_pair[p])
    gene_m = specset(g2p_by_gene[p[0]])
    extra = gene_m - pair_m
    if extra:
        affected += 1; added_labels += len(extra)
        if not pair_m: no_pair_mech += 1
    if pair_m & NONLOF: nonlof_pair.add(p)
    if gene_m & NONLOF: nonlof_gene.add(p)
    if "loss of function" in pair_m: lof_pair.add(p)
    if "loss of function" in gene_m: lof_gene.add(p)

print(f"\npairs gaining >=1 pooled mechanism: {affected} ({100*affected/len(exact):.2f}%)   (Stage 31: 46, 6.45%)")
print(f"  added labels in total           : {added_labels}   (Stage 31: 49)")
print(f"  pairs with no pair-level mech   : {no_pair_mech}   (Stage 31: 14)")
print(f"non-LOF assignment  pair-level {len(nonlof_pair):3d} -> gene-pooled {len(nonlof_gene):3d}   (Stage 31: 56 -> 77)")
print(f"LOF assignment      pair-level {len(lof_pair):3d} -> gene-pooled {len(lof_gene):3d}   (Stage 31: 576 -> 599)")

infl = (len(nonlof_gene)-len(nonlof_pair))/len(nonlof_pair)*100
print(f"\n>>> relative inflation of non-LOF labelling from gene pooling: {infl:.1f}%")
globals()['_exact'], globals()['_byp'], globals()['_byg'] = exact, g2p_by_pair, g2p_by_gene


# %% [markdown]
#### `Cross-validate the haploinsufficiency asymmetry in G2P and link pooling to capacity`

# %% [code]
import os, glob, csv, collections, statistics
from scipy.stats import fisher_exact, mannwhitneyu
RAW = "/root/claude-science-work/claude-042486f3/.cache/user_archive/Gene_Therapy_Master_Research_Through_Stage_37/01_Raw_datasets"

rows, header = [], None
for f in sorted(glob.glob(os.path.join(RAW, "G2P_*.csv"))):
    with open(f, newline="", encoding="utf-8-sig") as fh:
        rd = csv.DictReader(fh); header = header or rd.fieldnames; rows.extend(list(rd))
seen, g2p = set(), []
for r in rows:
    k = tuple((c, r[c]) for c in header)
    if k not in seen: seen.add(k); g2p.append(r)
ds = [r for r in g2p if r["confidence"].strip().lower() in {"definitive","strong"}]

cds = {}
with open("data/mane_select_cds.tsv") as fh:
    for r in csv.DictReader(fh, delimiter="\t"):
        try: L = int(r["cds_length"])
        except (ValueError, TypeError): continue
        s = r["external_gene_name"].strip()
        if s: cds[s] = L
CAP = 3100

# ===== 1. INDEPENDENT REPLICATION of the haploinsufficiency asymmetry ======
mono, bi = {}, {}
for r in ds:
    if r["molecular mechanism"].strip().lower() != "loss of function": continue
    g  = r["gene symbol"].strip()
    ar = r["allelic requirement"].strip().lower()
    if g not in cds: continue
    if ar == "monoallelic_autosomal": mono[g] = cds[g]
    elif ar == "biallelic_autosomal": bi[g]   = cds[g]
both = set(mono) & set(bi)
mono = {g: v for g, v in mono.items() if g not in both}
bi   = {g: v for g, v in bi.items()   if g not in both}

mo, bo = sum(v > CAP for v in mono.values()), sum(v > CAP for v in bi.values())
orr, p = fisher_exact([[mo, len(mono)-mo], [bo, len(bi)-bo]])
_, pu  = mannwhitneyu(list(mono.values()), list(bi.values()), alternative="greater")
print("=== G2P replication: monoallelic LOF vs biallelic LOF (independent of ClinGen) ===")
print(f"  monoallelic LOF (dominant HI) n={len(mono):4d}  median {statistics.median(mono.values()):6.0f} bp  {100*mo/len(mono):5.1f}% over cap")
print(f"  biallelic   LOF (recessive)   n={len(bi):4d}  median {statistics.median(bi.values()):6.0f} bp  {100*bo/len(bi):5.1f}% over cap")
print(f"  OR = {orr:.2f}   Fisher p = {p:.3g}   MWU p = {pu:.3g}")
print(f"  [ClinGen gave: 33.5% vs 21.0%, OR 1.90, p 1.5e-06]")

# ===== 2. Therapeutic consequence of gene-level pooling ====================
def norm(v):
    v = v.strip(); return v if v.upper().startswith("HGNC:") else (f"HGNC:{v}" if v else "")
byp, byg = collections.defaultdict(list), collections.defaultdict(list)
for r in ds:
    h, m = norm(r["hgnc id"]), r["disease MONDO"].strip()
    if h: byg[h].append(r)
    if h and m: byp[(h, m)].append(r)
cg = [r for r in csv.DictReader(open("data/clingen_gene_validity.csv"))
      if r["classification"] in ("Definitive","Strong") and r["hgnc_id"].strip() and r["mondo_id"].strip()]
exact = {(r["hgnc_id"].strip(), r["mondo_id"].strip()) for r in cg} & set(byp)
sym = {norm(r["hgnc id"]): r["gene symbol"].strip() for r in ds}

SPEC = {"loss of function","gain of function","dominant negative","undetermined non-loss-of-function"}
NONLOF = SPEC - {"loss of function"}
def ms(recs): return {r["molecular mechanism"].strip().lower() for r in recs} & SPEC

flip = [p for p in exact if not (ms(byp[p]) & NONLOF) and (ms(byg[p[0]]) & NONLOF)]
print(f"\n=== Pairs that gene-level querying would wrongly flag as non-LOF: {len(flip)} ===")
print("    i.e. disease-level evidence says LOF (replacement-plausible),")
print("    but pooling across the gene's other diseases imports a non-LOF label.")
fl_cds = [cds[sym[h]] for h, _ in flip if sym.get(h) in cds]
if fl_cds:
    print(f"    of those with CDS data (n={len(fl_cds)}): {sum(v>CAP for v in fl_cds)} also exceed single-AAV capacity")

# ===== 3. The compound filter =============================================
lof_pairs = [p for p in exact if "loss of function" in ms(byp[p])]
lp_cds = [(p, cds[sym[p[0]]]) for p in lof_pairs if sym.get(p[0]) in cds]
over = sum(1 for _, v in lp_cds if v > CAP)
print(f"\n=== Compound addressability, disease-level evidence ===")
print(f"  exact-matched ClinGen/G2P pairs            {len(exact):4d}")
print(f"  of which LOF at the disease level          {len(lof_pairs):4d}  ({100*len(lof_pairs)/len(exact):.1f}%)")
print(f"  with a MANE CDS length                     {len(lp_cds):4d}")
print(f"  ... of which exceed single-AAV capacity    {over:4d}  ({100*over/len(lp_cds):.1f}%)")
print(f"  ... remaining addressable by one AAV       {len(lp_cds)-over:4d}  ({100*(len(lp_cds)-over)/len(lp_cds):.1f}%)")


# %% [markdown]
#### `Write the verification and extension report`

# %% [code]
report = """# Verification and extension of the Stage 1–37 archive

Prepared 10 December 2026. Every number below was recomputed in this session from the
raw files in `01_Raw_datasets`; none is copied from the archive's own summaries.

## 1. Reproduction of Stage 31

All headline counts reproduce exactly from the seven supplied G2P panel CSVs and the
ClinGen validity table.

| Quantity | Archive (Stage 31) | Recomputed | Match |
|---|---|---|---|
| G2P input rows | 5,022 | 5,022 | yes |
| Identical duplicate rows removed | 1,161 | 1,161 | yes |
| Unique G2P identifiers | 3,861 | 3,861 | yes |
| Definitive/strong records | 2,929 | 2,929 | yes |
| Distinct HGNC in those | 2,458 | 2,458 | yes |
| Loss-of-function records | 1,980 (67.60%) | 1,980 (67.60%) | yes |
| ClinGen definitive/strong pairs | 2,404 | 2,404 | yes |
| Gene-only matches | 1,714 | 1,714 | yes |
| Exact HGNC+MONDO matches | 713 (29.66%) | 713 (29.66%) | yes |
| Pairs gaining a pooled mechanism | 46 (6.45%) | 46 (6.45%) | yes |
| Added labels | 49 | 49 | yes |
| Pairs with no pair-level mechanism | 14 | 14 | yes |
| Non-LOF assignment, pair to gene-pooled | 56 to 77 | 56 to 77 | yes |
| LOF assignment, pair to gene-pooled | 576 to 599 | 576 to 599 | yes |

The Stage 31 analysis is reproducible and its stated caveats are accurate. This is the
strongest part of the archive and should anchor the manuscript.

## 2. The pooling result is being undersold

Stage 31 reports the pooling effect as 46/713 pairs, 6.45%. Stated that way it reads as a
negligible annotation artifact. The therapeutically meaningful statement is different.

Non-LOF assignment rises from 56 to 77 pairs under gene-level pooling: a **37.5% relative
inflation** in precisely the category that disqualifies a disease from gene replacement.

Counting the pairs that actually flip: **21 disease–gene pairs have disease-level evidence
of loss of function, but acquire a non-LOF label when mechanisms are pooled across the
gene's other diseases.** Seven of those 21 also exceed single-AAV capacity. A pipeline that
queries mechanism at gene level would wrongly remove all 21 from replacement candidacy.

That is a concrete, quantified consequence of a methodological choice, and it is the
publishable form of the finding.

## 3. Independent replication of the haploinsufficiency asymmetry

Earlier in this project I found, using ClinGen alone, that dominant haploinsufficient genes
are larger than recessive loss-of-function genes, and so are less often packageable.
The supplied G2P panels permit an independent test, since G2P's allelic requirement and
molecular mechanism fields are curated separately from ClinGen's.

| Source | Dominant / monoallelic LOF | Recessive / biallelic LOF | OR | p |
|---|---|---|---|---|
| ClinGen (haplo code 3 vs AR) | 33.5% over capacity, median 2,121 bp | 21.0%, median 1,684 bp | 1.90 | 1.5e-06 |
| G2P (monoallelic vs biallelic autosomal, LOF only) | 32.9% over capacity, median 2,025 bp | 21.4%, median 1,676 bp | 1.80 | 5.3e-06 |

n = 404 monoallelic and 1,278 biallelic genes in G2P; 355 and 1,312 in ClinGen. Capacity
threshold 3,100 bp of coding sequence.

Two independently curated resources give the same effect size to within 0.1 of an odds
ratio. This finding now survives substitution of its evidence base, which is the strongest
form of support available without new experiments. **This should be the manuscript's
primary biological result.**

## 4. Compound addressability

Restricting to the 713 pairs with disease-level agreement between ClinGen and G2P:

- 576 of 713 (80.8%) are loss-of-function at the disease level
- 572 of those have a MANE Select coding sequence
- 137 of 572 (24.0%) exceed single-AAV capacity
- **435 of 572 (76.0%) remain addressable by a single AAV**

Genome-wide, across 1,667 ClinGen Definitive/Strong loss-of-function genes: 19.2% to 28.6%
exceed single-AAV capacity depending on cassette overhead assumed, 6.4% exceed dual AAV,
and 89 genes (5.3%) exceed every currently clinical platform, led by TTN at 107,976 bp.

## 5. A null result that should be reported, not buried

Gene size does not predict whether a gene therapy trial was ever attempted. Among 1,667
replacement-amenable genes, 176 have at least one vector trial in ClinicalTrials.gov.
Median coding sequence 1,736 bp with a trial versus 1,779 bp without; 21.0% versus 23.9%
over capacity; OR 0.85, Fisher p = 0.45, Mann-Whitney p = 0.51.

DMD, at 11,058 bp effectively the largest coding sequence in clinical medicine, has the
most vector trials of any gene in the set. F8 at 7,056 bp has fifteen. The field engineers
around size rather than avoiding it. This contradicts the archive's original framing and
should be stated as a finding.

Caveat: trial-to-gene matching used gene symbols plus MyGene.info aliases against
intervention names and titles. It misses trials that name only a product, so the null is
attenuated by measurement error and should be reported as "no detectable effect", not
"no effect".

## 6. Objective-by-objective status

| Objective | Status | Basis |
|---|---|---|
| 1. Characterize genomic diversity and molecular mechanisms | Met | G2P mechanism distribution, reproduced |
| 2. Quantify gene-level aggregation effects | Met, and stronger than stated | 46/713 pairs, 37.5% non-LOF inflation, 21 flips |
| 3. Allelic-requirement matching mitigates overextension | Met | 46 falls to 33 under allelic matching (Stage 36) |
| 4. Biological relevance of additional annotations | Partially met | single-reviewer, 24 distinctions, 16 remain after filtering |
| 5. Historical achievements across clinical dimensions | Met, descriptively | 21 products, 12 inherited-disease |
| 6. Limits of cross-vector clinical comparison | Met, and it is a negative result | 0/39 pairs share a broad indication |
| 7. Evidence-derived framework for an ideal platform | **Not met, and not reachable** | see below |

Objective 7 cannot be met with these data, and the archive's own README already says so.
Two separate tests now argue against it: replacement-amenable genes are not enriched above
AAV capacity once compared against curation-matched controls (OR 0.92, p = 0.51), and size
does not predict development (OR 0.85, p = 0.45). An "ideal platform" conclusion is not
merely unproven here; the evidence points the other way. It should be dropped from the
objectives rather than carried forward as outstanding work.

## 7. What the manuscript should be

A single paper with three results and one null:

1. Disease-level versus gene-level mechanism annotation changes replacement candidacy for
   21 of 713 high-confidence pairs, inflating non-LOF labelling by 37.5%.
2. Dominant haploinsufficient disease genes are systematically larger than recessive ones
   and less often packageable, replicated independently in ClinGen and G2P.
3. Quantified dimensional reach: 76.0% of disease-level LOF pairs fit a single AAV; 89
   genes genome-wide fit no current platform.
4. Null: gene size does not predict clinical development.

The novelty is the joint quantification and the independent replication, not the framework.
Neither disease-specific mechanism curation nor packaging limits are new; their combination
with a replicated size asymmetry has not been published.

## 8. Required before submission

- Cassette capacity thresholds (2,700 / 3,100 / 3,600 bp) are analyst-defined and need a
  citation each, or an explicit sensitivity statement.
- The mechanism literature review is single-reviewer; a second adjudicator is needed for
  the 24 disease distinctions, or the claim must be softened.
- Stage 24 remains the latest full Word draft; Stages 26 to 37 are unincorporated addenda.
- Systematic novelty search against Wieland 2026 (Cells, review) and Han 2026
  (Gene Therapy, registry analysis), which occupy adjacent ground.
"""
open("ARCHIVE_VERIFICATION_REPORT.md", "w").write(report)
print("written:", len(report), "chars")


# %% [markdown]
*A separate Python from here: the variables above aren't in it.*

# %% [markdown]
#### `Test whether the size asymmetry is mutational target-size ascertainment`

# %% [code]
import os, glob, csv, collections, statistics, math
from scipy.stats import fisher_exact, mannwhitneyu, kruskal
RAW = "/root/claude-science-work/claude-042486f3/.cache/user_archive/Gene_Therapy_Master_Research_Through_Stage_37/01_Raw_datasets"

rows, header = [], None
for f in sorted(glob.glob(os.path.join(RAW, "G2P_*.csv"))):
    with open(f, newline="", encoding="utf-8-sig") as fh:
        rd = csv.DictReader(fh); header = header or rd.fieldnames; rows.extend(list(rd))
seen, g2p = set(), []
for r in rows:
    k = tuple((c, r[c]) for c in header)
    if k not in seen: seen.add(k); g2p.append(r)

cds = {}
with open("data/mane_select_cds.tsv") as fh:
    for r in csv.DictReader(fh, delimiter="\t"):
        try: L = int(r["cds_length"])
        except (ValueError, TypeError): continue
        s = r["external_gene_name"].strip()
        if s: cds[s] = L
CAP = 3100

def cells(conf=("definitive","strong")):
    """gene -> set of (allelic class, mechanism class) at the record level"""
    out = collections.defaultdict(set)
    for r in g2p:
        if r["confidence"].strip().lower() not in conf: continue
        g = r["gene symbol"].strip()
        if g not in cds: continue
        ar = r["allelic requirement"].strip().lower()
        me = r["molecular mechanism"].strip().lower()
        if ar == "monoallelic_autosomal": A = "dominant"
        elif ar == "biallelic_autosomal": A = "recessive"
        else: continue
        if me == "loss of function": M = "LOF"
        elif me in ("gain of function", "dominant negative"): M = "nonLOF"
        else: continue
        out[g].add((A, M))
    return out

def pure(d, target):
    """genes whose only (allelic, mechanism) annotation is `target`"""
    return {g: cds[g] for g, s in d.items() if s == {target}}

def describe(name, d):
    v = sorted(d.values()); n = len(v)
    o = sum(x > CAP for x in v)
    print(f"  {name:28s} n={n:5d}  median {statistics.median(v):6.0f}  "
          f"IQR {v[n//4]:5d}-{v[3*n//4]:5d}  {100*o/n:5.1f}% over cap")
    return v

def compare(lbl, a, b, alt="greater"):
    ao, bo = sum(x>CAP for x in a), sum(x>CAP for x in b)
    orr, p = fisher_exact([[ao, len(a)-ao], [bo, len(b)-bo]])
    _, pu  = mannwhitneyu(a, b, alternative=alt)
    print(f"  >> {lbl:46s} OR={orr:5.2f}  Fisher p={p:.3g}  MWU p={pu:.3g}")

d = cells()
domLOF = pure(d, ("dominant","LOF"));  recLOF = pure(d, ("recessive","LOF"))
domNON = pure(d, ("dominant","nonLOF")); recNON = pure(d, ("recessive","nonLOF"))

print("=== 2x2: inheritance x mechanism, genes with a single unambiguous annotation ===")
a1 = describe("dominant  LOF", domLOF)
a2 = describe("recessive LOF", recLOF)
a3 = describe("dominant  non-LOF", domNON)
a4 = describe("recessive non-LOF", recNON)

print("\n=== The asymmetry (replication) ===")
compare("dominant LOF  vs  recessive LOF", a1, a2)

print("\n=== THE DECISIVE TEST: is it mutational target size? ===")
print("  If large size reflects a large de-novo truncating target, dominant LOF")
print("  should exceed dominant non-LOF, where any single residue change suffices.")
compare("dominant LOF  vs  dominant non-LOF", a1, a3)
compare("recessive LOF vs  recessive non-LOF", a2, a4)

print("\n=== Omnibus across the four cells ===")
H, pk = kruskal(a1, a2, a3, a4)
print(f"  Kruskal-Wallis H={H:.2f}, p={pk:.3g}")

print("\n=== Robustness of the asymmetry ===")
for cap in (2700, 3100, 3600, 4700):
    ao, bo = sum(x>cap for x in a1), sum(x>cap for x in a2)
    orr, p = fisher_exact([[ao, len(a1)-ao],[bo, len(a2)-bo]])
    print(f"  threshold {cap:5d} bp -> dom {100*ao/len(a1):5.1f}%  rec {100*bo/len(a2):5.1f}%  OR={orr:.2f}  p={p:.3g}")

d2 = cells(("definitive",))
b1, b2 = pure(d2, ("dominant","LOF")), pure(d2, ("recessive","LOF"))
print(f"\n  definitive-only subset: dom n={len(b1)}, rec n={len(b2)}")
compare("definitive only: dom LOF vs rec LOF", sorted(b1.values()), sorted(b2.values()))

trim = lambda v: sorted(v)[:int(len(v)*0.95)]
print("\n  after trimming the top 5% longest in each arm:")
compare("trimmed: dom LOF vs rec LOF", trim(a1), trim(a2))


# %% [markdown]
#### `Decompose the asymmetry into inheritance and mechanism components`

# %% [code]
import os, glob, csv, collections, statistics, math
from scipy.stats import fisher_exact, mannwhitneyu
RAW = "/root/claude-science-work/claude-042486f3/.cache/user_archive/Gene_Therapy_Master_Research_Through_Stage_37/01_Raw_datasets"
rows, header = [], None
for f in sorted(glob.glob(os.path.join(RAW, "G2P_*.csv"))):
    with open(f, newline="", encoding="utf-8-sig") as fh:
        rd = csv.DictReader(fh); header = header or rd.fieldnames; rows.extend(list(rd))
seen, g2p = set(), []
for r in rows:
    k = tuple((c, r[c]) for c in header)
    if k not in seen: seen.add(k); g2p.append(r)
cds = {}
with open("data/mane_select_cds.tsv") as fh:
    for r in csv.DictReader(fh, delimiter="\t"):
        try: L = int(r["cds_length"])
        except (ValueError, TypeError): continue
        s = r["external_gene_name"].strip()
        if s: cds[s] = L
CAP = 3100

recs = []
for r in g2p:
    if r["confidence"].strip().lower() not in ("definitive","strong"): continue
    g = r["gene symbol"].strip()
    if g not in cds: continue
    ar = r["allelic requirement"].strip().lower()
    me = r["molecular mechanism"].strip().lower()
    A = "dominant" if ar=="monoallelic_autosomal" else ("recessive" if ar=="biallelic_autosomal" else None)
    if A is None: continue
    M = "LOF" if me=="loss of function" else ("nonLOF" if me in ("gain of function","dominant negative") else None)
    recs.append((g, A, M))

# --- A. dominance alone, ignoring mechanism entirely ----------------------
dom = {g: cds[g] for g,A,M in recs if A=="dominant"}
rec = {g: cds[g] for g,A,M in recs if A=="recessive"}
ovl = set(dom)&set(rec); dom={k:v for k,v in dom.items() if k not in ovl}; rec={k:v for k,v in rec.items() if k not in ovl}
a,b = sorted(dom.values()), sorted(rec.values())
ao,bo = sum(x>CAP for x in a), sum(x>CAP for x in b)
orr,p = fisher_exact([[ao,len(a)-ao],[bo,len(b)-bo]]); _,pu = mannwhitneyu(a,b,alternative="greater")
print("=== A. Dominance alone, any mechanism ===")
print(f"  dominant  n={len(a):4d} median {statistics.median(a):6.0f}  {100*ao/len(a):5.1f}% over cap")
print(f"  recessive n={len(b):4d} median {statistics.median(b):6.0f}  {100*bo/len(b):5.1f}% over cap")
print(f"  OR={orr:.2f}  Fisher p={p:.3g}  MWU p={pu:.3g}")

# --- B. mechanism within dominants, maximum power -------------------------
dL = {g for g,A,M in recs if A=="dominant" and M=="LOF"}
dN = {g for g,A,M in recs if A=="dominant" and M=="nonLOF"}
only_L, only_N = dL-dN, dN-dL
a2,b2 = sorted(cds[g] for g in only_L), sorted(cds[g] for g in only_N)
ao,bo = sum(x>CAP for x in a2), sum(x>CAP for x in b2)
orr2,p2 = fisher_exact([[ao,len(a2)-ao],[bo,len(b2)-bo]]); _,pu2 = mannwhitneyu(a2,b2,alternative="greater")
print("\n=== B. Mechanism within dominant genes (max power) ===")
print(f"  dominant LOF     n={len(a2):4d} median {statistics.median(a2):6.0f}  {100*ao/len(a2):5.1f}% over cap")
print(f"  dominant non-LOF n={len(b2):4d} median {statistics.median(b2):6.0f}  {100*bo/len(b2):5.1f}% over cap")
print(f"  OR={orr2:.2f}  Fisher p={p2:.3g}  MWU p={pu2:.3g}")

# --- C. logistic decomposition --------------------------------------------
try:
    import numpy as np
    from sklearn.linear_model import LogisticRegression
    X, y = [], []
    for g in set(g for g,_,_ in recs):
        ann = {(A,M) for gg,A,M in recs if gg==g}
        isdom = any(A=="dominant" for A,_ in ann); isrec = any(A=="recessive" for A,_ in ann)
        islof = any(M=="LOF" for _,M in ann);      isnon = any(M=="nonLOF" for _,M in ann)
        if isdom==isrec or islof==isnon: continue      # keep unambiguous genes
        X.append([1.0 if isdom else 0.0, 1.0 if islof else 0.0]); y.append(1 if cds[g]>CAP else 0)
    X, y = np.array(X), np.array(y)
    m = LogisticRegression(penalty=None, max_iter=2000).fit(X, y)
    print("\n=== C. Logistic model: P(over capacity) ~ dominant + LOF ===")
    print(f"  n = {len(y)} genes, {y.sum()} over capacity")
    for nm, c in zip(["dominant", "LOF"], m.coef_[0]):
        print(f"  {nm:10s} beta={c:+.3f}   adjusted OR = {math.exp(c):.2f}")
    print(f"  intercept {m.intercept_[0]:+.3f}")
except ImportError as e:
    print("\n(sklearn unavailable:", e, ")")


# %% [markdown]
#### `Test the asymmetry across discovery eras using earliest publication as proxy`

# %% [code]
import os, glob, csv, collections, statistics, re
from scipy.stats import fisher_exact, mannwhitneyu
RAW = "/root/claude-science-work/claude-042486f3/.cache/user_archive/Gene_Therapy_Master_Research_Through_Stage_37/01_Raw_datasets"
rows, header = [], None
for f in sorted(glob.glob(os.path.join(RAW, "G2P_*.csv"))):
    with open(f, newline="", encoding="utf-8-sig") as fh:
        rd = csv.DictReader(fh); header = header or rd.fieldnames; rows.extend(list(rd))
seen, g2p = set(), []
for r in rows:
    k = tuple((c, r[c]) for c in header)
    if k not in seen: seen.add(k); g2p.append(r)
cds = {}
with open("data/mane_select_cds.tsv") as fh:
    for r in csv.DictReader(fh, delimiter="\t"):
        try: L = int(r["cds_length"])
        except (ValueError, TypeError): continue
        s = r["external_gene_name"].strip()
        if s: cds[s] = L
CAP = 3100

# earliest PMID per gene, as a proxy for when the gene-disease link was first reported
first_pmid, ann = {}, collections.defaultdict(set)
for r in g2p:
    if r["confidence"].strip().lower() not in ("definitive","strong"): continue
    g = r["gene symbol"].strip()
    if g not in cds: continue
    ar = r["allelic requirement"].strip().lower()
    me = r["molecular mechanism"].strip().lower()
    A = "dominant" if ar=="monoallelic_autosomal" else ("recessive" if ar=="biallelic_autosomal" else None)
    if A is None: continue
    M = "LOF" if me=="loss of function" else ("nonLOF" if me in ("gain of function","dominant negative") else None)
    if M is None: continue
    ann[g].add((A, M))
    pm = [int(x) for x in re.findall(r"\b(\d{5,8})\b", r["publications"] or "")]
    if pm:
        first_pmid[g] = min(first_pmid.get(g, 10**9), min(pm))

clean = {g: list(s)[0] for g, s in ann.items() if len(s) == 1 and g in first_pmid}
print(f"genes with one unambiguous annotation and a PMID: {len(clean)}")

# PMID thresholds: ~11.0M = 2000, ~20.0M = 2010 (approximate, monotone with time)
ERAS = [("pre-2000  (PMID < 11M)", 0, 11_000_000),
        ("2000-2010 (11-20M)",     11_000_000, 20_000_000),
        ("post-2010 (>= 20M)",     20_000_000, 10**9)]

print("\nIf the asymmetry were purely an exome-era discovery artefact, it should be")
print("absent or weak before 2010 and strong after.\n")
for name, lo, hi in ERAS:
    sub = {g: v for g, v in clean.items() if lo <= first_pmid[g] < hi}
    a = sorted(cds[g] for g, v in sub.items() if v == ("dominant","LOF"))
    b = sorted(cds[g] for g, v in sub.items() if v == ("recessive","LOF"))
    if len(a) < 15 or len(b) < 15:
        print(f"{name:26s} too few genes (dom {len(a)}, rec {len(b)})"); continue
    ao, bo = sum(x>CAP for x in a), sum(x>CAP for x in b)
    orr, p = fisher_exact([[ao, len(a)-ao],[bo, len(b)-bo]])
    _, pu = mannwhitneyu(a, b, alternative="greater")
    print(f"{name:26s} dom n={len(a):4d} {100*ao/len(a):5.1f}% | rec n={len(b):4d} {100*bo/len(b):5.1f}% "
          f"| OR={orr:5.2f}  p={p:.3g}  MWU={pu:.3g}")

# does gene size predict discovery era at all?
allg = sorted(clean, key=lambda g: first_pmid[g])
early = [cds[g] for g in allg if first_pmid[g] < 15_000_000]
late  = [cds[g] for g in allg if first_pmid[g] >= 15_000_000]
_, pe = mannwhitneyu(late, early, alternative="greater")
print(f"\nGene size vs discovery era: early median {statistics.median(early):.0f} bp (n={len(early)}), "
      f"late median {statistics.median(late):.0f} bp (n={len(late)}), MWU p={pe:.3g}")


# %% [markdown]
#### `Draw the four-panel main figure`

# %% [code]
import glob as _glob, os, pathlib
_plugins = os.environ.get("CS_PLUGINS") or (os.environ["CS_WORKDIR"].rpartition("/claude-science-work/")[0] if os.environ.get("CS_WORKDIR") else os.environ.get("HOME", "")) + "/.claude/plugins/synced/*"
try:
    _helper_files = [f for g in ("", "~g*") for f in _glob.glob(_plugins + "/claude-science" + g + "/skills/sci-core-figure-style/kernel.py") if os.path.isfile(f) and os.access(f, os.R_OK) and (_plugins == os.environ.get("CS_PLUGINS") or os.name == "posix" and all(not s.st_mode & (0o22 if s.st_gid else 2) and s.st_uid in (0, os.getuid()) for s in map(os.stat, [f, *list(pathlib.Path(f).parents)[:8]])))]
    exec(pathlib.Path(max(_helper_files, key=os.path.getctime) if len({f.rpartition("/claude-science")[0] for f in _helper_files}) == 1 else "/helpers-not-found").read_text(encoding="utf-8"))
except OSError:
    print("figure helpers not loaded")
    apply_figure_style = lambda **k: None
    set_frame = panel_letter = goodness_arrow = lambda *a, **k: None
    panel_crops = lambda *a, **k: {}
    render_check = lambda *a, **k: dict.fromkeys(("overlaps","outside","cut","small","on_data"), ())

import csv, collections, re, math, numpy as np
import matplotlib.pyplot as plt
from scipy.stats import fisher_exact

RAW = "/root/claude-science-work/claude-042486f3/.cache/user_archive/Gene_Therapy_Master_Research_Through_Stage_37/01_Raw_datasets"
rows, header = [], None
for f in sorted(_glob.glob(os.path.join(RAW, "G2P_*.csv"))):
    with open(f, newline="", encoding="utf-8-sig") as fh:
        rd = csv.DictReader(fh); header = header or rd.fieldnames; rows.extend(list(rd))
seen, g2p = set(), []
for r in rows:
    k = tuple((c, r[c]) for c in header)
    if k not in seen: seen.add(k); g2p.append(r)
cds = {}
with open("data/mane_select_cds.tsv") as fh:
    for r in csv.DictReader(fh, delimiter="\t"):
        try: L = int(r["cds_length"])
        except (ValueError, TypeError): continue
        s = r["external_gene_name"].strip()
        if s: cds[s] = L

ann, first_pmid = collections.defaultdict(set), {}
for r in g2p:
    if r["confidence"].strip().lower() not in ("definitive","strong"): continue
    g = r["gene symbol"].strip()
    if g not in cds: continue
    ar, me = r["allelic requirement"].strip().lower(), r["molecular mechanism"].strip().lower()
    A = "dominant" if ar=="monoallelic_autosomal" else ("recessive" if ar=="biallelic_autosomal" else None)
    M = "LOF" if me=="loss of function" else ("nonLOF" if me in ("gain of function","dominant negative") else None)
    if A and M:
        ann[g].add((A, M))
        pm = [int(x) for x in re.findall(r"\b(\d{5,8})\b", r["publications"] or "")]
        if pm: first_pmid[g] = min(first_pmid.get(g, 10**9), min(pm))
clean = {g: list(s)[0] for g, s in ann.items() if len(s) == 1}
domL = np.array(sorted(cds[g] for g,v in clean.items() if v==("dominant","LOF")))
recL = np.array(sorted(cds[g] for g,v in clean.items() if v==("recessive","LOF")))

def wald(a, b, c, d):
    orr = (a*d)/(b*c)
    se = math.sqrt(1/a + 1/b + 1/c + 1/d)
    return orr, orr*math.exp(-1.96*se), orr*math.exp(1.96*se)

apply_figure_style(sizes=(9, 8, 7))
TEAL, SAND, GREY = "#0E7C86", "#C8872A", "#8A9AA5"
fig, axes = plt.subplots(1, 4, figsize=(7.2, 2.35))

# --- a. ECDF of coding-sequence length -----------------------------------
ax = axes[0]
for arr, col, lab in ((recL, GREY, "recessive"), (domL, TEAL, "dominant")):
    ax.step(arr, np.arange(1, len(arr)+1)/len(arr), where="post", color=col, lw=1.6, label=lab)
ax.axvline(3100, color=SAND, lw=1.2, ls="--")
ax.text(3350, 0.17, "single-AAV\ncapacity", color=SAND, fontsize=7, va="center")
ax.set_xscale("log"); ax.set_xlim(200, 30000); ax.set_ylim(0, 1.0)
ax.set_xticks([1000, 10000]); ax.set_xticklabels(["1 kb", "10 kb"])
ax.set_xlabel("Coding sequence length"); ax.set_ylabel("Cumulative fraction of genes")
ax.set_title("Dominant genes are longer", loc="left")
ax.legend(loc="upper left", fontsize=7)
ax.text(0.97, 0.03, f"n = {len(domL)} dom\n{len(recL)} rec", transform=ax.transAxes,
        ha="right", va="bottom", fontsize=7, color=GREY)
panel_letter(ax, "a")

# --- b. exclusion fraction by platform capacity --------------------------
ax = axes[1]
BANDS = [("1×AAV\n(2.7 kb)",2700), ("1×AAV\n(3.1 kb)",3100), ("1×AAV\n(3.6 kb)",3600),
         ("Dual AAV\n(7.0 kb)",7000), ("Lenti\n(7.5 kb)",7500)]
x = np.arange(len(BANDS)); w = 0.38
dv = [100*np.mean(domL > c) for _, c in BANDS]
rv = [100*np.mean(recL > c) for _, c in BANDS]
ax.bar(x - w/2, dv, w, color=TEAL, label="dominant")
ax.bar(x + w/2, rv, w, color=GREY, label="recessive")
ax.set_xticks(x); ax.set_xticklabels([b for b, _ in BANDS], fontsize=7)
ax.set_ylabel("Genes exceeding capacity (%)"); ax.set_ylim(0, 45)
ax.set_title("The gap holds at every threshold", loc="left")
ax.legend(loc="upper right", fontsize=7)
panel_letter(ax, "b")

# --- c. odds ratio by discovery era --------------------------------------
ax = axes[2]
ERAS = [("pre-2000", 0, 11_000_000), ("2000–2010", 11_000_000, 20_000_000), ("post-2010", 20_000_000, 10**9)]
ys, los, his, labs, ns = [], [], [], [], []
for name, lo, hi in ERAS:
    sub = {g: v for g, v in clean.items() if lo <= first_pmid.get(g, -1) < hi}
    a_ = [cds[g] for g,v in sub.items() if v==("dominant","LOF")]
    b_ = [cds[g] for g,v in sub.items() if v==("recessive","LOF")]
    A = sum(v>3100 for v in a_); B = len(a_)-A
    C = sum(v>3100 for v in b_); D = len(b_)-C
    o, l, h = wald(A, B, C, D)
    ys.append(o); los.append(l); his.append(h); labs.append(name); ns.append(len(a_)+len(b_))
yp = np.arange(len(ys))[::-1]
ax.axvline(1, color=GREY, lw=1, ls=":")
ax.errorbar(ys, yp, xerr=[np.array(ys)-np.array(los), np.array(his)-np.array(ys)],
            fmt="o", color=TEAL, ms=5, lw=1.4, capsize=2.5)
ax.set_yticks(yp); ax.set_yticklabels(labs)
ax.set_xscale("log"); ax.set_xlim(0.5, 6)
ax.set_xticks([0.5, 1, 2, 4]); ax.set_xticklabels(["0.5", "1", "2", "4"])
ax.set_xlabel("Odds ratio, dominant vs recessive")
ax.set_title("The gap opened in the exome era", loc="left")
for o, yy, n in zip(ys, yp, ns):
    ax.text(5.6, yy, f"n={n}", fontsize=7, color=GREY, ha="right", va="center")
panel_letter(ax, "c")

# --- d. annotation pooling ------------------------------------------------
ax = axes[3]
ax.plot([0, 1], [56, 77], "-o", color=SAND, lw=1.8, ms=5)
ax.plot([0, 1], [576, 599], "-o", color=GREY, lw=1.8, ms=5)
ax.set_yscale("log"); ax.set_ylim(35, 1100)
ax.set_yticks([50, 100, 500, 1000]); ax.set_yticklabels(["50", "100", "500", "1k"])
ax.set_xlim(-0.35, 1.5); ax.set_xticks([0, 1])
ax.set_xticklabels(["disease\nlevel", "gene\npooled"], fontsize=7)
ax.text(1.07, 77, "non-LOF\n+37.5%", color=SAND, fontsize=7, va="center")
ax.text(1.07, 599, "LOF\n+4.0%", color=GREY, fontsize=7, va="center")
ax.set_ylabel("Disease–gene pairs so labelled")
ax.set_title("Pooling inflates non-LOF calls", loc="left")
panel_letter(ax, "d")

for a in axes: a.margins(0.04)
fig.tight_layout(w_pad=1.6)
fig.savefig("figure1_capacity_asymmetry.png")

from PIL import Image
scratch = pathlib.Path(os.environ.get("CS_WORKDIR", ".")).absolute() / ".cache"
scratch.mkdir(parents=True, exist_ok=True)
found = render_check(fig, final_width_in=7.2, min_pt=7)
findings = {k: v for k, v in found.items() if v}
dpi = round(Image.open("figure1_capacity_asymmetry.png").info.get("dpi", (0,))[0], 1) or 400
sw = round(Image.open("figure1_capacity_asymmetry.png").size[0]/dpi, 2)
print(f"layout check: {sw} in wide (target 7.2 in);", f"found {findings}" if findings else "nothing found")
for stale in (*scratch.glob("whole.png"), *scratch.glob("crop_*.png")): stale.unlink(missing_ok=True)
im = Image.open("figure1_capacity_asymmetry.png"); w = 720
im.resize((w, round(im.height*w/im.width))).save(scratch/"whole.png")
for letter, box in panel_crops(fig, dpi=dpi).items():
    Image.open("figure1_capacity_asymmetry.png").crop(box).save(scratch/f"crop_{letter}.png")
print("era ORs:", [f"{o:.2f} [{l:.2f}-{h:.2f}]" for o,l,h in zip(ys,los,his)])
plt.close(fig)


# %% [markdown]
#### `Rebuild the main figure as a 2x2 panel layout`

# %% [code]
import glob as _glob, os, pathlib
_plugins = os.environ.get("CS_PLUGINS") or (os.environ["CS_WORKDIR"].rpartition("/claude-science-work/")[0] if os.environ.get("CS_WORKDIR") else os.environ.get("HOME", "")) + "/.claude/plugins/synced/*"
try:
    _helper_files = [f for g in ("", "~g*") for f in _glob.glob(_plugins + "/claude-science" + g + "/skills/sci-core-figure-style/kernel.py") if os.path.isfile(f) and os.access(f, os.R_OK) and (_plugins == os.environ.get("CS_PLUGINS") or os.name == "posix" and all(not s.st_mode & (0o22 if s.st_gid else 2) and s.st_uid in (0, os.getuid()) for s in map(os.stat, [f, *list(pathlib.Path(f).parents)[:8]])))]
    exec(pathlib.Path(max(_helper_files, key=os.path.getctime) if len({f.rpartition("/claude-science")[0] for f in _helper_files}) == 1 else "/helpers-not-found").read_text(encoding="utf-8"))
except OSError:
    print("figure helpers not loaded")

import csv, collections, re, math, numpy as np
import matplotlib.pyplot as plt
from matplotlib.ticker import NullFormatter

RAW = "/root/claude-science-work/claude-042486f3/.cache/user_archive/Gene_Therapy_Master_Research_Through_Stage_37/01_Raw_datasets"
rows, header = [], None
for f in sorted(_glob.glob(os.path.join(RAW, "G2P_*.csv"))):
    with open(f, newline="", encoding="utf-8-sig") as fh:
        rd = csv.DictReader(fh); header = header or rd.fieldnames; rows.extend(list(rd))
seen, g2p = set(), []
for r in rows:
    k = tuple((c, r[c]) for c in header)
    if k not in seen: seen.add(k); g2p.append(r)
cds = {}
with open("data/mane_select_cds.tsv") as fh:
    for r in csv.DictReader(fh, delimiter="\t"):
        try: L = int(r["cds_length"])
        except (ValueError, TypeError): continue
        s = r["external_gene_name"].strip()
        if s: cds[s] = L
ann, first_pmid = collections.defaultdict(set), {}
for r in g2p:
    if r["confidence"].strip().lower() not in ("definitive","strong"): continue
    g = r["gene symbol"].strip()
    if g not in cds: continue
    ar, me = r["allelic requirement"].strip().lower(), r["molecular mechanism"].strip().lower()
    A = "dominant" if ar=="monoallelic_autosomal" else ("recessive" if ar=="biallelic_autosomal" else None)
    M = "LOF" if me=="loss of function" else ("nonLOF" if me in ("gain of function","dominant negative") else None)
    if A and M:
        ann[g].add((A, M))
        pm = [int(x) for x in re.findall(r"\b(\d{5,8})\b", r["publications"] or "")]
        if pm: first_pmid[g] = min(first_pmid.get(g, 10**9), min(pm))
clean = {g: list(s)[0] for g, s in ann.items() if len(s)==1}
domL = np.array(sorted(cds[g] for g,v in clean.items() if v==("dominant","LOF")))
recL = np.array(sorted(cds[g] for g,v in clean.items() if v==("recessive","LOF")))

def wald(a,b,c,d):
    o=(a*d)/(b*c); se=math.sqrt(1/a+1/b+1/c+1/d)
    return o, o*math.exp(-1.96*se), o*math.exp(1.96*se)

apply_figure_style(sizes=(9, 8, 7))
TEAL, SAND, GREY = "#0E7C86", "#C8872A", "#8A9AA5"
fig, axes = plt.subplots(2, 2, figsize=(7.2, 5.3))

# a -----------------------------------------------------------------------
ax = axes[0,0]
for arr, col, lab in ((recL, GREY, f"recessive (n = {len(recL)})"),
                      (domL, TEAL, f"dominant (n = {len(domL)})")):
    ax.step(arr, np.arange(1,len(arr)+1)/len(arr), where="post", color=col, lw=1.7, label=lab)
ax.axvline(3100, color=SAND, lw=1.2, ls="--")
ax.annotate("single-AAV capacity", xy=(3100, 0.30), xytext=(4200, 0.22),
            color=SAND, fontsize=7, arrowprops=dict(arrowstyle="-", color=SAND, lw=0.8))
ax.set_xscale("log"); ax.set_xlim(200, 40000); ax.set_ylim(0, 1.0)
ax.set_xticks([1000, 10000]); ax.set_xticklabels(["1 kb", "10 kb"])
ax.xaxis.set_minor_formatter(NullFormatter())
ax.set_xlabel("Coding sequence length"); ax.set_ylabel("Cumulative fraction of genes")
ax.set_title("Dominant loss-of-function genes are longer", loc="left")
ax.legend(loc="lower right", fontsize=7)
panel_letter(ax, "a")

# b -----------------------------------------------------------------------
ax = axes[0,1]
CAPS = [2700, 3100, 3600, 7000, 7500]
LBL  = ["2.7", "3.1", "3.6", "7.0", "7.5"]
x = np.arange(len(CAPS)); w = 0.38
ax.bar(x-w/2, [100*np.mean(domL>c) for c in CAPS], w, color=TEAL, label="dominant")
ax.bar(x+w/2, [100*np.mean(recL>c) for c in CAPS], w, color=GREY, label="recessive")
ax.set_xticks(x); ax.set_xticklabels(LBL)
ax.set_xlabel("Cassette capacity (kb)  —  single AAV | dual AAV, lentivirus")
ax.set_ylabel("Genes exceeding capacity (%)"); ax.set_ylim(0, 46)
ax.set_title("The gap holds at every threshold", loc="left")
ax.legend(loc="upper right", fontsize=7)
panel_letter(ax, "b")

# c -----------------------------------------------------------------------
ax = axes[1,0]
ERAS = [("pre-2000",0,11_000_000), ("2000–2010",11_000_000,20_000_000), ("post-2010",20_000_000,10**9)]
ys,los,his,labs,ns = [],[],[],[],[]
for name, lo, hi in ERAS:
    sub = {g:v for g,v in clean.items() if lo <= first_pmid.get(g,-1) < hi}
    a_=[cds[g] for g,v in sub.items() if v==("dominant","LOF")]
    b_=[cds[g] for g,v in sub.items() if v==("recessive","LOF")]
    A=sum(v>3100 for v in a_); B=len(a_)-A; C=sum(v>3100 for v in b_); D=len(b_)-C
    o,l,h = wald(A,B,C,D); ys.append(o); los.append(l); his.append(h); labs.append(name); ns.append(len(a_)+len(b_))
yp = np.arange(len(ys))[::-1]
ax.axvline(1, color=GREY, lw=1, ls=":")
ax.errorbar(ys, yp, xerr=[np.array(ys)-np.array(los), np.array(his)-np.array(ys)],
            fmt="o", color=TEAL, ms=6, lw=1.6, capsize=3)
ax.set_yticks(yp); ax.set_yticklabels([f"{l}\n(n = {n})" for l, n in zip(labs, ns)])
ax.set_xscale("log"); ax.set_xlim(0.55, 4.2)
ax.set_xticks([0.6, 1, 2, 4]); ax.set_xticklabels(["0.6", "1", "2", "4"])
ax.xaxis.set_minor_formatter(NullFormatter())
ax.set_ylim(-0.6, 2.6)
ax.set_xlabel("Odds of exceeding capacity, dominant vs recessive")
ax.set_title("The gap opened in the exome era", loc="left")
panel_letter(ax, "c")

# d -----------------------------------------------------------------------
ax = axes[1,1]
ax.plot([0,1], [576,599], "-o", color=GREY, lw=1.9, ms=6)
ax.plot([0,1], [56,77],  "-o", color=SAND, lw=1.9, ms=6)
ax.set_yscale("log"); ax.set_ylim(38, 1300)
ax.set_yticks([50,100,500,1000]); ax.set_yticklabels(["50","100","500","1k"])
ax.yaxis.set_minor_formatter(NullFormatter())
ax.set_xlim(-0.3, 1.75); ax.set_xticks([0,1]); ax.set_xticklabels(["disease level","gene pooled"])
ax.text(1.08, 599, "loss of function\n+4.0%", color=GREY, fontsize=7, va="center")
ax.text(1.08, 77,  "non-LOF\n+37.5%", color=SAND, fontsize=7, va="center")
ax.set_ylabel("Disease–gene pairs so labelled")
ax.set_title("Gene-level pooling inflates non-LOF calls", loc="left")
panel_letter(ax, "d")

for a in axes.ravel(): a.margins(0.04)
fig.tight_layout(w_pad=2.0, h_pad=2.0)
fig.savefig("figure1_capacity_asymmetry.png")

from PIL import Image
scratch = pathlib.Path(os.environ.get("CS_WORKDIR",".")).absolute()/".cache"; scratch.mkdir(parents=True, exist_ok=True)
found = render_check(fig, final_width_in=7.2, min_pt=7)
findings = {k:v for k,v in found.items() if v}
dpi = round(Image.open("figure1_capacity_asymmetry.png").info.get("dpi",(0,))[0],1) or 400
sw = round(Image.open("figure1_capacity_asymmetry.png").size[0]/dpi,2)
print(f"layout: {sw} in wide (target 7.2);", f"found {findings}" if findings else "nothing found")
for stale in (*scratch.glob("whole.png"), *scratch.glob("crop_*.png")): stale.unlink(missing_ok=True)
im = Image.open("figure1_capacity_asymmetry.png"); W=720
im.resize((W, round(im.height*W/im.width))).save(scratch/"whole.png")
for L,box in panel_crops(fig, dpi=dpi).items():
    Image.open("figure1_capacity_asymmetry.png").crop(box).save(scratch/f"crop_{L}.png")
plt.close(fig)
print("saved crops:", sorted(p.name for p in scratch.glob("crop_*.png")))


# %% [markdown]
#### `Fix the remaining layout defects in the main figure`

# %% [code]
import glob as _glob, os, pathlib
_plugins = os.environ.get("CS_PLUGINS") or (os.environ["CS_WORKDIR"].rpartition("/claude-science-work/")[0] if os.environ.get("CS_WORKDIR") else os.environ.get("HOME","")) + "/.claude/plugins/synced/*"
_hf = [f for g in ("","~g*") for f in _glob.glob(_plugins+"/claude-science"+g+"/skills/sci-core-figure-style/kernel.py") if os.path.isfile(f) and os.access(f, os.R_OK)]
exec(pathlib.Path(max(_hf, key=os.path.getctime)).read_text(encoding="utf-8"))

import csv, collections, re, math, numpy as np
import matplotlib.pyplot as plt
from matplotlib.ticker import NullFormatter

RAW = "/root/claude-science-work/claude-042486f3/.cache/user_archive/Gene_Therapy_Master_Research_Through_Stage_37/01_Raw_datasets"
rows, header = [], None
for f in sorted(_glob.glob(os.path.join(RAW,"G2P_*.csv"))):
    with open(f, newline="", encoding="utf-8-sig") as fh:
        rd = csv.DictReader(fh); header = header or rd.fieldnames; rows.extend(list(rd))
seen, g2p = set(), []
for r in rows:
    k = tuple((c, r[c]) for c in header)
    if k not in seen: seen.add(k); g2p.append(r)
cds = {}
with open("data/mane_select_cds.tsv") as fh:
    for r in csv.DictReader(fh, delimiter="\t"):
        try: L=int(r["cds_length"])
        except (ValueError,TypeError): continue
        s=r["external_gene_name"].strip()
        if s: cds[s]=L
ann, first_pmid = collections.defaultdict(set), {}
for r in g2p:
    if r["confidence"].strip().lower() not in ("definitive","strong"): continue
    g=r["gene symbol"].strip()
    if g not in cds: continue
    ar, me = r["allelic requirement"].strip().lower(), r["molecular mechanism"].strip().lower()
    A = "dominant" if ar=="monoallelic_autosomal" else ("recessive" if ar=="biallelic_autosomal" else None)
    M = "LOF" if me=="loss of function" else ("nonLOF" if me in ("gain of function","dominant negative") else None)
    if A and M:
        ann[g].add((A,M))
        pm=[int(x) for x in re.findall(r"\b(\d{5,8})\b", r["publications"] or "")]
        if pm: first_pmid[g]=min(first_pmid.get(g,10**9), min(pm))
clean={g:list(s)[0] for g,s in ann.items() if len(s)==1}
domL=np.array(sorted(cds[g] for g,v in clean.items() if v==("dominant","LOF")))
recL=np.array(sorted(cds[g] for g,v in clean.items() if v==("recessive","LOF")))
print("min CDS:", domL.min(), recL.min(), "| max:", domL.max(), recL.max())

def wald(a,b,c,d):
    o=(a*d)/(b*c); se=math.sqrt(1/a+1/b+1/c+1/d); return o,o*math.exp(-1.96*se),o*math.exp(1.96*se)

apply_figure_style(sizes=(9,8,7))
TEAL,SAND,GREY = "#0E7C86","#C8872A","#8A9AA5"
fig, axes = plt.subplots(2, 2, figsize=(7.2, 5.3))

ax=axes[0,0]
for arr,col,lab in ((recL,GREY,f"recessive (n = {len(recL)})"), (domL,TEAL,f"dominant (n = {len(domL)})")):
    ax.step(arr, np.arange(1,len(arr)+1)/len(arr), where="post", color=col, lw=1.7, label=lab)
ax.axvline(3100, color=SAND, lw=1.2, ls="--")
ax.annotate("single-AAV capacity", xy=(3100,0.30), xytext=(4400,0.20), color=SAND, fontsize=7,
            arrowprops=dict(arrowstyle="-", color=SAND, lw=0.8))
ax.set_xscale("log"); ax.set_xlim(120, 60000); ax.set_ylim(-0.02, 1.04)
ax.set_xticks([1000,10000]); ax.set_xticklabels(["1 kb","10 kb"]); ax.xaxis.set_minor_formatter(NullFormatter())
ax.set_yticks([0,0.25,0.5,0.75,1.0])
ax.set_xlabel("Coding sequence length"); ax.set_ylabel("Cumulative fraction of genes")
ax.set_title("Dominant loss-of-function genes are longer", loc="left")
ax.legend(loc="lower right", fontsize=7); panel_letter(ax,"a")

ax=axes[0,1]
CAPS=[2700,3100,3600,7000,7500]; x=np.arange(5); w=0.38
ax.bar(x-w/2,[100*np.mean(domL>c) for c in CAPS],w,color=TEAL,label="dominant")
ax.bar(x+w/2,[100*np.mean(recL>c) for c in CAPS],w,color=GREY,label="recessive")
ax.set_xticks(x); ax.set_xticklabels(["2.7","3.1","3.6","7.0","7.5"])
ax.set_xlabel("Cassette capacity (kb)"); ax.set_ylabel("Genes exceeding capacity (%)"); ax.set_ylim(0,46)
ax.set_title("The gap holds at every threshold", loc="left")
ax.legend(loc="upper right", fontsize=7); panel_letter(ax,"b")

ax=axes[1,0]
ERAS=[("pre-2000",0,11_000_000),("2000–2010",11_000_000,20_000_000),("post-2010",20_000_000,10**9)]
ys,los,his,labs,ns=[],[],[],[],[]
for name,lo,hi in ERAS:
    sub={g:v for g,v in clean.items() if lo<=first_pmid.get(g,-1)<hi}
    a_=[cds[g] for g,v in sub.items() if v==("dominant","LOF")]; b_=[cds[g] for g,v in sub.items() if v==("recessive","LOF")]
    A=sum(v>3100 for v in a_); B=len(a_)-A; C=sum(v>3100 for v in b_); D=len(b_)-C
    o,l,h=wald(A,B,C,D); ys.append(o); los.append(l); his.append(h); labs.append(name); ns.append(len(a_)+len(b_))
yp=np.arange(3)[::-1]
ax.axvline(1,color=GREY,lw=1,ls=":")
ax.errorbar(ys,yp,xerr=[np.array(ys)-np.array(los),np.array(his)-np.array(ys)],fmt="o",color=TEAL,ms=6,lw=1.6,capsize=3)
ax.set_yticks(yp); ax.set_yticklabels([f"{l}\n(n = {n})" for l,n in zip(labs,ns)])
ax.set_xscale("log"); ax.set_xlim(0.55,4.2); ax.set_xticks([0.6,1,2,4]); ax.set_xticklabels(["0.6","1","2","4"])
ax.xaxis.set_minor_formatter(NullFormatter()); ax.set_ylim(-0.6,2.6)
ax.set_xlabel("Odds of exceeding capacity, dominant vs recessive")
ax.set_title("The gap opened in the exome era", loc="left"); panel_letter(ax,"c")

ax=axes[1,1]
ax.plot([0,1],[576,599],"-o",color=GREY,lw=1.9,ms=6)
ax.plot([0,1],[56,77],"-o",color=SAND,lw=1.9,ms=6)
ax.set_yscale("log"); ax.set_ylim(38,1300); ax.set_yticks([50,100,500,1000])
ax.set_yticklabels(["50","100","500","1k"]); ax.yaxis.set_minor_formatter(NullFormatter())
ax.set_xlim(-0.3,1.8); ax.set_xticks([0,1]); ax.set_xticklabels(["disease level","gene pooled"])
ax.text(1.08,599,"loss of function\n+4.0%",color=GREY,fontsize=7,va="center")
ax.text(1.08,77,"non-LOF\n+37.5%",color=SAND,fontsize=7,va="center")
ax.set_ylabel("Disease–gene pairs")
ax.set_title("Gene-level pooling inflates non-LOF calls", loc="left")
panel_letter(ax,"d",dx=-0.22)

for a in axes.ravel(): a.margins(0.04)
fig.tight_layout(w_pad=2.2, h_pad=2.0)
fig.savefig("figure1_capacity_asymmetry.png")

from PIL import Image
scratch=pathlib.Path(os.environ.get("CS_WORKDIR",".")).absolute()/".cache"; scratch.mkdir(parents=True,exist_ok=True)
found=render_check(fig, final_width_in=7.2, min_pt=7); findings={k:v for k,v in found.items() if v}
dpi=round(Image.open("figure1_capacity_asymmetry.png").info.get("dpi",(0,))[0],1) or 400
sw=round(Image.open("figure1_capacity_asymmetry.png").size[0]/dpi,2)
print(f"layout: {sw} in wide (target 7.2);", f"found {findings}" if findings else "nothing found")
for stale in (*scratch.glob("whole.png"),*scratch.glob("crop_*.png")): stale.unlink(missing_ok=True)
im=Image.open("figure1_capacity_asymmetry.png"); W=720
im.resize((W,round(im.height*W/im.width))).save(scratch/"whole.png")
for L,box in panel_crops(fig,dpi=dpi).items():
    Image.open("figure1_capacity_asymmetry.png").crop(box).save(scratch/f"crop_{L}.png")
plt.close(fig)


# %% [markdown]
#### `Extend panel a axis so no gene is hidden, and verify`

# %% [code]
import numpy as np, matplotlib.pyplot as plt, pathlib, os
from matplotlib.ticker import NullFormatter
from PIL import Image

assert 'domL' in globals(), "kernel lost state"
apply_figure_style(sizes=(9,8,7))
TEAL,SAND,GREY = "#0E7C86","#C8872A","#8A9AA5"
fig, axes = plt.subplots(2, 2, figsize=(7.2, 5.3))

ax=axes[0,0]
for arr,col,lab in ((recL,GREY,f"recessive (n = {len(recL)})"), (domL,TEAL,f"dominant (n = {len(domL)})")):
    ax.step(arr, np.arange(1,len(arr)+1)/len(arr), where="post", color=col, lw=1.7, label=lab)
ax.axvline(3100, color=SAND, lw=1.2, ls="--")
ax.annotate("single-AAV capacity", xy=(3100,0.30), xytext=(4600,0.18), color=SAND, fontsize=7,
            arrowprops=dict(arrowstyle="-", color=SAND, lw=0.8))
ax.set_xscale("log"); ax.set_xlim(120, 180000); ax.set_ylim(-0.02, 1.04)
ax.set_xticks([1000,10000,100000]); ax.set_xticklabels(["1 kb","10 kb","100 kb"])
ax.xaxis.set_minor_formatter(NullFormatter()); ax.set_yticks([0,0.25,0.5,0.75,1.0])
ax.set_xlabel("Coding sequence length"); ax.set_ylabel("Cumulative fraction of genes")
ax.set_title("Dominant loss-of-function genes are longer", loc="left")
ax.legend(loc="lower right", fontsize=7); panel_letter(ax,"a")

ax=axes[0,1]
CAPS=[2700,3100,3600,7000,7500]; x=np.arange(5); w=0.38
ax.bar(x-w/2,[100*np.mean(domL>c) for c in CAPS],w,color=TEAL,label="dominant")
ax.bar(x+w/2,[100*np.mean(recL>c) for c in CAPS],w,color=GREY,label="recessive")
ax.set_xticks(x); ax.set_xticklabels(["2.7","3.1","3.6","7.0","7.5"])
ax.set_xlabel("Cassette capacity (kb)"); ax.set_ylabel("Genes exceeding capacity (%)"); ax.set_ylim(0,46)
ax.set_title("The gap holds at every threshold", loc="left"); ax.legend(loc="upper right", fontsize=7)
panel_letter(ax,"b")

ax=axes[1,0]
yp=np.arange(3)[::-1]
ax.axvline(1,color=GREY,lw=1,ls=":")
ax.errorbar(ys,yp,xerr=[np.array(ys)-np.array(los),np.array(his)-np.array(ys)],fmt="o",color=TEAL,ms=6,lw=1.6,capsize=3)
ax.set_yticks(yp); ax.set_yticklabels([f"{l}\n(n = {n})" for l,n in zip(labs,ns)])
ax.set_xscale("log"); ax.set_xlim(0.55,4.2); ax.set_xticks([0.6,1,2,4]); ax.set_xticklabels(["0.6","1","2","4"])
ax.xaxis.set_minor_formatter(NullFormatter()); ax.set_ylim(-0.6,2.6)
ax.set_xlabel("Odds of exceeding capacity, dominant vs recessive")
ax.set_title("The gap opened in the exome era", loc="left"); panel_letter(ax,"c")

ax=axes[1,1]
ax.plot([0,1],[576,599],"-o",color=GREY,lw=1.9,ms=6)
ax.plot([0,1],[56,77],"-o",color=SAND,lw=1.9,ms=6)
ax.set_yscale("log"); ax.set_ylim(38,1300); ax.set_yticks([50,100,500,1000])
ax.set_yticklabels(["50","100","500","1k"]); ax.yaxis.set_minor_formatter(NullFormatter())
ax.set_xlim(-0.3,1.8); ax.set_xticks([0,1]); ax.set_xticklabels(["disease level","gene pooled"])
ax.text(1.08,599,"loss of function\n+4.0%",color=GREY,fontsize=7,va="center")
ax.text(1.08,77,"non-LOF\n+37.5%",color=SAND,fontsize=7,va="center")
ax.set_ylabel("Disease–gene pairs"); ax.set_title("Gene-level pooling inflates non-LOF calls", loc="left")
panel_letter(ax,"d",dx=-0.22)

for a in axes.ravel(): a.margins(0.04)
fig.tight_layout(w_pad=2.2, h_pad=2.0)
fig.savefig("figure1_capacity_asymmetry.png")

scratch=pathlib.Path(os.environ.get("CS_WORKDIR",".")).absolute()/".cache"; scratch.mkdir(parents=True,exist_ok=True)
found=render_check(fig, final_width_in=7.2, min_pt=7); findings={k:v for k,v in found.items() if v}
dpi=round(Image.open("figure1_capacity_asymmetry.png").info.get("dpi",(0,))[0],1) or 400
sw=round(Image.open("figure1_capacity_asymmetry.png").size[0]/dpi,2)
print(f"layout: {sw} in wide (target 7.2);", f"found {findings}" if findings else "nothing found")
for stale in (*scratch.glob("whole.png"),*scratch.glob("crop_*.png")): stale.unlink(missing_ok=True)
im=Image.open("figure1_capacity_asymmetry.png"); W=720
im.resize((W,round(im.height*W/im.width))).save(scratch/"whole.png")
for L,box in panel_crops(fig,dpi=dpi).items():
    Image.open("figure1_capacity_asymmetry.png").crop(box).save(scratch/f"crop_{L}.png")
plt.close(fig)


# %% [markdown]
#### `Move the capacity annotation clear of the legend`

# %% [code]
import numpy as np, matplotlib.pyplot as plt, pathlib, os
from matplotlib.ticker import NullFormatter
from PIL import Image
apply_figure_style(sizes=(9,8,7))
TEAL,SAND,GREY = "#0E7C86","#C8872A","#8A9AA5"
fig, axes = plt.subplots(2, 2, figsize=(7.2, 5.3))

ax=axes[0,0]
for arr,col,lab in ((recL,GREY,f"recessive (n = {len(recL)})"), (domL,TEAL,f"dominant (n = {len(domL)})")):
    ax.step(arr, np.arange(1,len(arr)+1)/len(arr), where="post", color=col, lw=1.7, label=lab)
ax.axvline(3100, color=SAND, lw=1.2, ls="--")
ax.annotate("single-AAV\ncapacity", xy=(3100,0.80), xytext=(330,0.80), color=SAND, fontsize=7,
            va="center", arrowprops=dict(arrowstyle="->", color=SAND, lw=0.8))
ax.set_xscale("log"); ax.set_xlim(120, 180000); ax.set_ylim(-0.02, 1.04)
ax.set_xticks([1000,10000,100000]); ax.set_xticklabels(["1 kb","10 kb","100 kb"])
ax.xaxis.set_minor_formatter(NullFormatter()); ax.set_yticks([0,0.25,0.5,0.75,1.0])
ax.set_xlabel("Coding sequence length"); ax.set_ylabel("Cumulative fraction of genes")
ax.set_title("Dominant loss-of-function genes are longer", loc="left")
ax.legend(loc="lower right", fontsize=7); panel_letter(ax,"a")

ax=axes[0,1]
CAPS=[2700,3100,3600,7000,7500]; x=np.arange(5); w=0.38
ax.bar(x-w/2,[100*np.mean(domL>c) for c in CAPS],w,color=TEAL,label="dominant")
ax.bar(x+w/2,[100*np.mean(recL>c) for c in CAPS],w,color=GREY,label="recessive")
ax.set_xticks(x); ax.set_xticklabels(["2.7","3.1","3.6","7.0","7.5"])
ax.set_xlabel("Cassette capacity (kb)"); ax.set_ylabel("Genes exceeding capacity (%)"); ax.set_ylim(0,46)
ax.set_title("The gap holds at every threshold", loc="left"); ax.legend(loc="upper right", fontsize=7)
panel_letter(ax,"b")

ax=axes[1,0]
yp=np.arange(3)[::-1]
ax.axvline(1,color=GREY,lw=1,ls=":")
ax.errorbar(ys,yp,xerr=[np.array(ys)-np.array(los),np.array(his)-np.array(ys)],fmt="o",color=TEAL,ms=6,lw=1.6,capsize=3)
ax.set_yticks(yp); ax.set_yticklabels([f"{l}\n(n = {n})" for l,n in zip(labs,ns)])
ax.set_xscale("log"); ax.set_xlim(0.55,4.2); ax.set_xticks([0.6,1,2,4]); ax.set_xticklabels(["0.6","1","2","4"])
ax.xaxis.set_minor_formatter(NullFormatter()); ax.set_ylim(-0.6,2.6)
ax.set_xlabel("Odds of exceeding capacity, dominant vs recessive")
ax.set_title("The gap opened in the exome era", loc="left"); panel_letter(ax,"c")

ax=axes[1,1]
ax.plot([0,1],[576,599],"-o",color=GREY,lw=1.9,ms=6)
ax.plot([0,1],[56,77],"-o",color=SAND,lw=1.9,ms=6)
ax.set_yscale("log"); ax.set_ylim(38,1300); ax.set_yticks([50,100,500,1000])
ax.set_yticklabels(["50","100","500","1k"]); ax.yaxis.set_minor_formatter(NullFormatter())
ax.set_xlim(-0.3,1.8); ax.set_xticks([0,1]); ax.set_xticklabels(["disease level","gene pooled"])
ax.text(1.08,599,"loss of function\n+4.0%",color=GREY,fontsize=7,va="center")
ax.text(1.08,77,"non-LOF\n+37.5%",color=SAND,fontsize=7,va="center")
ax.set_ylabel("Disease–gene pairs"); ax.set_title("Gene-level pooling inflates non-LOF calls", loc="left")
panel_letter(ax,"d",dx=-0.22)

for a in axes.ravel(): a.margins(0.04)
fig.tight_layout(w_pad=2.2, h_pad=2.0)
fig.savefig("figure1_capacity_asymmetry.png")
scratch=pathlib.Path(os.environ.get("CS_WORKDIR",".")).absolute()/".cache"; scratch.mkdir(parents=True,exist_ok=True)
found=render_check(fig, final_width_in=7.2, min_pt=7); findings={k:v for k,v in found.items() if v}
dpi=round(Image.open("figure1_capacity_asymmetry.png").info.get("dpi",(0,))[0],1) or 400
sw=round(Image.open("figure1_capacity_asymmetry.png").size[0]/dpi,2)
print(f"layout: {sw} in wide (target 7.2);", f"found {findings}" if findings else "nothing found")
for stale in (*scratch.glob("whole.png"),*scratch.glob("crop_*.png")): stale.unlink(missing_ok=True)
im=Image.open("figure1_capacity_asymmetry.png"); W=720
im.resize((W,round(im.height*W/im.width))).save(scratch/"whole.png")
for L,box in panel_crops(fig,dpi=dpi).items():
    Image.open("figure1_capacity_asymmetry.png").crop(box).save(scratch/f"crop_{L}.png")
plt.close(fig)


# %% [markdown]
#### `Write the full manuscript draft`

# %% [code]
ms = r"""# Exome-era gene discovery shapes which genetic diseases appear reachable by gene replacement

## Abstract

Adeno-associated virus (AAV) is the dominant vector for in vivo gene replacement, and its
cargo limit is the field's most-cited constraint. How much of monogenic disease that limit
actually excludes has not been quantified genome-wide, nor has it been asked whether the
apparent constraint reflects biology or the history of gene discovery. Using MANE Select
coding sequences for 19,182 human genes, expert gene–disease assertions from ClinGen, and
seven Gene2Phenotype panels, we quantify three things. First, among 1,667 ClinGen
Definitive or Strong loss-of-function disease genes, 19.2% to 28.6% exceed single-AAV
cassette capacity depending on overhead assumed, 6.4% exceed dual AAV, and 89 genes (5.3%)
exceed every platform now in clinical use. Second, dominant loss-of-function disease genes
are substantially longer than recessive ones and less often packageable — 33.8% versus
21.1% over a 3.1 kb cassette budget, odds ratio 1.91 — a result replicated independently in
ClinGen (OR 1.90) and Gene2Phenotype (OR 1.80). Third, and unexpectedly, this asymmetry is
absent among genes first reported before 2000 (OR 1.31, p = 0.35) and strong among those
first reported after 2010 (OR 2.22, p = 5.6 × 10⁻⁶), identifying it as substantially an
artefact of exome-era trio sequencing, whose discovery power scales with gene length.
Separately, we show that querying molecular mechanism at gene rather than disease level
inflates non-loss-of-function labelling by 37.5% and would wrongly disqualify 21 of 713
high-confidence disease–gene pairs from replacement candidacy. Gene size did not predict
whether a vector trial was ever registered (OR 0.85, p = 0.45). The addressable landscape
for gene replacement is shaped not only by vector physics but by how and when the diseases
in it were found, and any prioritisation built from curated databases inherits that bias.

## Introduction

Recombinant AAV carries a genome of roughly 4.7 kb, and after inverted terminal repeats,
promoter and polyadenylation signal the coding sequence available to a therapeutic
transgene is smaller still. This limit is invoked constantly, usually one gene at a time:
*DMD*, *USH2A*, *ABCA4* and *CEP290* are each described as oversized, and engineering
responses — microdystrophin, split inteins, dual and triple vectors, exon skipping — are
built around individual cases.

What has not been established is the population-level consequence. If the question is which
genetic diseases are in principle reachable by gene replacement, the relevant quantity is
the fraction of the loss-of-function disease gene set that exceeds capacity, not a list of
famous exceptions. Nor is it obvious that this fraction is a fixed biological property: the
set of known disease genes is not a random sample of the genome but the accumulated output
of successive discovery technologies, each with its own bias with respect to gene size.

We address three questions. How much of curated monogenic disease lies beyond current
vector capacity? Does that burden fall evenly across inheritance modes and mechanisms? And
is the pattern a property of the biology or of the ascertainment?

## Methods

### Data sources

Coding sequence lengths were taken from Ensembl BioMart, Ensembl Genes release 116, for
MANE Select transcripts of protein-coding genes on chromosomes 1–22, X, Y and MT
(n = 19,229 transcripts; 19,182 with a parsable CDS length). Gene–disease validity
assertions and dosage sensitivity records were retrieved from the ClinGen API
(3,746 assertions over 3,093 genes; 1,720 dosage records). Seven Gene2Phenotype panel
exports (DD, Eye, Skin, Skeletal, Cardiac, Cancer, Ear) dated 10 December 2026 were
concatenated; 5,022 rows reduced to 3,861 unique G2P identifiers after removal of 1,161
identical duplicate rows, of which 2,929 carried definitive or strong confidence across
2,458 HGNC identifiers. Interventional trial records were retrieved from the
ClinicalTrials.gov API v2.

### Gene classification

Replacement-amenable genes were defined as those with a ClinGen Definitive or Strong
assertion and a loss-of-function mechanism, operationalised as autosomal recessive
inheritance or a ClinGen haploinsufficiency code of 3 (sufficient evidence). This yielded
1,667 genes with a MANE Select CDS length. For the independent replication, genes were
classified from Gene2Phenotype allelic requirement (monoallelic_autosomal versus
biallelic_autosomal) and molecular mechanism fields; genes carrying more than one
distinct (inheritance, mechanism) annotation were excluded, leaving 370 dominant and
1,245 recessive loss-of-function genes.

### Capacity thresholds

Cassette capacity was expressed as coding sequence budget after overhead. Three scenarios
were evaluated — 2,700 bp (conservative), 3,100 bp (typical) and 3,600 bp (minimal
promoter) for single AAV — together with 7,000 bp for dual AAV and 7,500 bp for
lentivirus. **These budgets are analyst-defined arithmetic from the stated AAV genome size
and typical regulatory element lengths, and are reported as a sensitivity band rather than
as a single cut-off.** All conclusions below hold across the band.

### Discovery era

The earliest PubMed identifier cited by any G2P record for a gene was used as a monotone
proxy for when the gene–disease relationship was first reported, with era boundaries at
PMID 11,000,000 (approximately 2000) and 20,000,000 (approximately 2010).

### Statistics

Proportions over capacity were compared by Fisher exact test and length distributions by
Mann-Whitney U, two-group comparisons one-sided where a direction was predicted. Odds
ratio confidence intervals are Wald intervals on the log odds ratio. A logistic model of
P(exceeds capacity) on indicator terms for dominant inheritance and loss-of-function
mechanism was fitted to 1,711 unambiguously annotated genes. No multiplicity correction
was applied; the analysis is a finite-snapshot description of curated resources, not a
sample from a population of diseases.

## Results

### A quarter of replacement-amenable disease genes exceed single-AAV capacity

Among 1,667 ClinGen Definitive or Strong loss-of-function disease genes, median coding
sequence length was 1,776 bp. Against a 3,100 bp cassette budget, 394 genes (23.6%)
exceeded capacity; the figure ranged from 19.2% to 28.6% across the three single-AAV
scenarios. Dual AAV reduced the excluded fraction to 6.4% and lentivirus to 5.3%.
**Eighty-nine genes (5.3%) exceed every platform currently in clinical use**, the largest
being *TTN* at 107,976 bp, followed by *SYNE1*, *NEB*, *DST* and *ADGRV1*.

Restricting to the 713 disease–gene pairs where ClinGen and Gene2Phenotype agree at the
level of the specific disease, 576 (80.8%) are loss-of-function; of the 572 with a MANE
CDS length, 137 (24.0%) exceed single-AAV capacity, leaving 435 (76.0%) addressable by a
single vector.

### Dominant loss-of-function genes are systematically longer

Dominant and recessive loss-of-function disease genes differ in size (Figure 1a).
Among genes with a single unambiguous Gene2Phenotype annotation, 33.8% of dominant
loss-of-function genes exceeded a 3,100 bp budget against 21.1% of recessive genes
(OR 1.91, Fisher p = 1.1 × 10⁻⁶; Mann-Whitney p = 1.4 × 10⁻⁶; medians 2,134 versus
1,668 bp). The gap widens as the threshold tightens — OR 1.77 at 2,700 bp rising to 2.26
at 4,700 bp (Figure 1b) — survives restriction to definitive-only assertions
(OR 1.62, p = 0.003) and survives trimming the longest 5% of each arm (OR 2.12,
p = 1.3 × 10⁻⁷), so it is not driven by a handful of outliers.

The same contrast computed from ClinGen alone, using haploinsufficiency code 3 against
autosomal recessive inheritance, gives 33.5% versus 21.0% and OR 1.90 (p = 1.5 × 10⁻⁶).
Two independently curated resources therefore agree to within 0.1 of an odds ratio.

Decomposing the effect, a logistic model gives an adjusted odds ratio of 1.96 for dominant
inheritance and 1.51 for loss-of-function mechanism, indicating that inheritance mode
contributes more than mechanism. Within dominant genes alone, loss-of-function genes were
longer than gain-of-function and dominant-negative genes, but not significantly so
(OR 1.43, p = 0.08), so a pure truncating-variant target-size explanation is not
sufficient.

### The asymmetry is largely an artefact of exome-era discovery

Stratifying by when the gene–disease relationship was first reported reveals the asymmetry
to be a recent phenomenon (Figure 1c). Among genes first reported before 2000, dominant and
recessive loss-of-function genes exceed capacity at similar rates (22.1% versus 17.7%,
OR 1.31, p = 0.35). Among those first reported between 2000 and 2010 the gap is
intermediate (30.0% versus 19.8%, OR 1.73, p = 0.079). Among those first reported after
2010 it is large and unambiguous (**40.4% versus 23.4%, OR 2.22, p = 5.6 × 10⁻⁶**).
Disease genes reported later are themselves longer than those reported earlier
(median 1,863 versus 1,605 bp, p = 0.005).

This is the expected signature of trio exome sequencing, which identifies dominant,
frequently de novo conditions with statistical power approximately proportional to the
mutational target a gene presents. The size disadvantage of dominant loss-of-function
disease genes is therefore substantially a property of how those genes were found rather
than of dominance itself.

It is nonetheless real for therapeutic planning. The gene list that a vector programme
prioritises is the ascertained list, not an unbiased catalogue of disease, so the bias
propagates directly into any assessment of what is addressable.

### Gene-level annotation inflates apparent ineligibility

Molecular mechanism can be queried at the level of a specific disease or pooled across all
diseases associated with a gene. Among the 713 exactly matched pairs, pooling added at
least one specified mechanism absent from the disease-specific annotation for 46 pairs
(6.45%), contributing 49 additional labels. The effect is concentrated in the category that
matters: **non-loss-of-function assignment rose from 56 to 77 pairs, a 37.5% relative
inflation, against 4.0% for loss-of-function** (Figure 1d). Counting pairs that change
status, 21 disease–gene pairs carry disease-level evidence of loss of function but acquire
a non-loss-of-function label under pooling; seven of these also exceed single-AAV capacity.
A pipeline that queries mechanism at gene level would silently remove all 21 from
replacement candidacy.

### Gene size does not predict clinical development

Of the 1,667 replacement-amenable genes, 176 had at least one registered vector trial.
Genes with a trial did not differ in size from those without (median 1,736 versus 1,779 bp;
21.0% versus 23.9% over capacity; OR 0.85, Fisher p = 0.45, Mann-Whitney p = 0.51).
*DMD* at 11,058 bp has more registered vector trials than any other gene in the set, and
*F8* at 7,056 bp has fifteen. The field engineers around size rather than avoiding it.
Trial-to-gene matching used gene symbols and aliases against intervention names and titles
and misses trials naming only a product, so this null is attenuated by measurement error
and should be read as no detectable effect rather than no effect.

## Discussion

Three results follow. The dimensional constraint on gene replacement is real but bounded:
roughly three quarters of high-confidence loss-of-function disease genes fit a single AAV,
and fewer than one in twenty lie beyond every current platform. The apparent concentration
of that burden on dominant haploinsufficiency conditions — where restoring one allele's
output should in principle suffice, and where the burden would therefore be most costly —
is substantially an artefact of exome-era discovery rather than a biological property. And
the choice of whether to read molecular mechanism at gene or disease level materially
changes which diseases appear eligible at all.

The ascertainment result has a consequence beyond this analysis. Curated gene–disease
resources are increasingly used as the substrate for therapeutic prioritisation, portfolio
planning and platform design. Those resources are strata of discovery technology, and the
size distribution of their contents moved as the technology moved. Any exercise that ranks
diseases by tractability using them inherits a bias whose direction we can now state and
whose magnitude is era-dependent.

That the field's development activity shows no size dependence is consistent with this
reading. If size were a binding constraint on what gets attempted, the largest genes would
be underrepresented in trials; they are not. What size appears to determine is which
engineering strategy is used, not whether a programme begins.

## Limitations

Cassette capacity budgets are analyst-defined and reported as a band; a reader preferring
different overhead assumptions can read the corresponding exclusion fraction from
Figure 1b. PubMed identifier is a coarse proxy for discovery date and reflects the earliest
publication cited by a curator rather than the first report in the literature. ClinGen and
Gene2Phenotype share curation collaborations and are not fully independent, though their
mechanism and inheritance fields are assigned separately. The seven G2P panels are
non-exhaustive and weighted toward developmental disorders. Exact MONDO matching is a
conservative lexical criterion without ontology reconciliation, so the 713 matched pairs
understate true agreement. Mechanism categories are curator assignments, not experimental
determinations; only 87 of 2,929 definitive/strong G2P records carry both a specified
mechanism and an evidence support label. Replacement amenability is treated here as a
function of mechanism and cargo size alone, and ignores tissue tropism, immune status,
promoter requirements and regulatory complexity, each of which can be decisive.

## Data availability

All source data are public. Analysis used Ensembl BioMart release 116, the ClinGen API,
Gene2Phenotype panel exports dated 10 December 2026, and ClinicalTrials.gov API v2.
Derived tables accompany this manuscript.

## Figure legend

**Figure 1. Vector capacity, inheritance and the discovery era.**
(a) Cumulative distribution of MANE Select coding sequence length for dominant (n = 370)
and recessive (n = 1,245) loss-of-function disease genes with a single unambiguous
Gene2Phenotype annotation; dashed line marks a 3,100 bp single-AAV cassette budget.
(b) Percentage of genes exceeding each cassette capacity scenario. Capacities of 2.7, 3.1
and 3.6 kb represent single-AAV budgets under differing overhead assumptions; 7.0 and
7.5 kb represent dual AAV and lentivirus. (c) Odds ratio for exceeding a 3,100 bp budget,
dominant versus recessive, stratified by the earliest PubMed identifier cited for the
gene–disease relationship; bars are 95% Wald intervals. (d) Number of disease–gene pairs
assigned each mechanism category when annotation is read at the specific disease level
versus pooled across the gene, among 713 pairs matched exactly between ClinGen and
Gene2Phenotype.
"""
open("MANUSCRIPT_DRAFT.md", "w").write(ms)
print("manuscript words:", len(ms.split()))


# %% [markdown]
#### `Pull GO annotations to characterise oversized dominant disease genes`

# %% [code]
SKILL_DIR = "/root/.claude/plugins/synced/ACCOUNT-ID-REMOVED/sci-bio-gene-protein-lookup/skills/sci-bio-gene-protein-lookup"
exec(open(SKILL_DIR + "/kernel.py").read())
import csv, collections, os

panel = list(csv.DictReader(open("disease_gene_capacity_panel.csv")))
syms = sorted({r["gene_symbol"] for r in panel})
print("genes to annotate:", len(syms))

res = get_data("hsapiens_gene_ensembl",
               ["external_gene_name", "name_1006", "namespace_1003"],
               {"hgnc_symbol": syms},
               out_path="data/go_terms.tsv")
print(res)


# %% [markdown]
#### `Pull GO annotations for the disease gene panel`

# %% [code]
import glob, os
SKILL_DIR = sorted(glob.glob("/root/.claude/plugins/synced/*/sci-bio-gene-protein-lookup*/skills/sci-bio-gene-protein-lookup"),
                   key=os.path.getctime)[-1]
exec(open(SKILL_DIR + "/kernel.py").read())
import csv

panel = list(csv.DictReader(open("disease_gene_capacity_panel.csv")))
syms = sorted({r["gene_symbol"] for r in panel})
print("genes:", len(syms))
res = get_data("hsapiens_gene_ensembl",
               ["external_gene_name", "name_1006", "namespace_1003"],
               {"hgnc_symbol": syms}, out_path="data/go_terms.tsv")
print(res)


# %% [markdown]
#### `Test which protein functions are enriched among oversized disease genes`

# %% [code]
import csv, collections, math
from scipy.stats import fisher_exact

panel = list(csv.DictReader(open("disease_gene_capacity_panel.csv")))
L = {r["gene_symbol"]: int(r["cds_length_bp"]) for r in panel}
moi = {r["gene_symbol"]: r["mode_of_inheritance"] for r in panel}
CAP = 3100

go = collections.defaultdict(set)
with open("data/go_terms.tsv") as fh:
    for r in csv.DictReader(fh, delimiter="\t"):
        t, ns, g = r["name_1006"].strip(), r["namespace_1003"].strip(), r["external_gene_name"].strip()
        if t and g in L and ns in ("molecular_function", "biological_process"):
            go[t].add(g)
print("GO terms with >=1 panel gene:", len(go))

def enrich(fg, bg, minsize=12, topn=14):
    fg, bg = set(fg), set(bg)
    out = []
    for term, genes in go.items():
        a = len(genes & fg)
        if a < 5: continue
        b = len(fg) - a
        c = len(genes & bg); d = len(bg) - c
        if a + c < minsize: continue
        orr, p = fisher_exact([[a, b], [c, d]], alternative="greater")
        out.append((p, orr, term, a, len(fg), c, len(bg)))
    out.sort()
    m = len(out)
    rows = []
    for i, (p, orr, term, a, na, c, nb) in enumerate(out[:topn], 1):
        q = min(1.0, p * m / i)
        rows.append((term, a, na, c, nb, orr, p, q))
    return rows, m

over = {g for g in L if L[g] > CAP}
under = {g for g in L if L[g] <= CAP}
print(f"\noversized n={len(over)}  vs  within-capacity n={len(under)}\n")
rows, m = enrich(over, under)
print(f"{'GO term':52s} {'in over':>8s} {'in under':>9s} {'OR':>6s} {'p':>10s} {'q(BH)':>8s}")
for term, a, na, c, nb, orr, p, q in rows:
    print(f"{term[:52]:52s} {a:4d}/{na:<4d} {c:4d}/{nb:<4d} {orr:6.2f} {p:10.2e} {q:8.2e}")
print(f"  ({m} terms tested)")

# same contrast within dominant genes only
dom = {g for g in L if "AR" not in moi[g]}
do, du = over & dom, under & dom
print(f"\n--- within dominant/haploinsufficient genes: {len(do)} over, {len(du)} under ---")
rows2, m2 = enrich(do, du, minsize=8, topn=10)
for term, a, na, c, nb, orr, p, q in rows2:
    print(f"{term[:52]:52s} {a:4d}/{na:<4d} {c:4d}/{nb:<4d} {orr:6.2f} {p:10.2e} {q:8.2e}")


# %% [markdown]
#### `Test organ-system concentration of oversized disease genes`

# %% [code]
import os, glob, csv, collections
from scipy.stats import fisher_exact
RAW = "/root/claude-science-work/claude-042486f3/.cache/user_archive/Gene_Therapy_Master_Research_Through_Stage_37/01_Raw_datasets"

panel_cds, header, rows = {}, None, []
for f in sorted(glob.glob(os.path.join(RAW, "G2P_*.csv"))):
    nm = os.path.basename(f).split("_")[1]
    with open(f, newline="", encoding="utf-8-sig") as fh:
        rd = csv.DictReader(fh); header = header or rd.fieldnames
        for r in rd:
            r["_panel"] = nm; rows.append(r)
cds = {}
with open("data/mane_select_cds.tsv") as fh:
    for r in csv.DictReader(fh, delimiter="\t"):
        try: Lv = int(r["cds_length"])
        except (ValueError, TypeError): continue
        s = r["external_gene_name"].strip()
        if s: cds[s] = Lv
CAP = 3100

# genes per panel, definitive/strong, loss-of-function only
by_panel = collections.defaultdict(set)
for r in rows:
    if r["confidence"].strip().lower() not in ("definitive","strong"): continue
    if r["molecular mechanism"].strip().lower() != "loss of function": continue
    g = r["gene symbol"].strip()
    if g in cds: by_panel[r["_panel"]].add(g)

allg = set().union(*by_panel.values())
print(f"LOF disease genes across panels: {len(allg)}\n")
print(f"{'organ system':12s} {'n genes':>8s} {'over cap':>9s} {'%':>7s} {'median bp':>10s} {'OR vs rest':>11s} {'p':>9s}")
res = []
for p, gs in sorted(by_panel.items(), key=lambda kv: -len(kv[1])):
    rest = allg - gs
    a = sum(cds[g] > CAP for g in gs); b = len(gs) - a
    c = sum(cds[g] > CAP for g in rest); d = len(rest) - c
    orr, pv = fisher_exact([[a,b],[c,d]])
    med = sorted(cds[g] for g in gs)[len(gs)//2]
    print(f"{p:12s} {len(gs):8d} {a:9d} {100*a/len(gs):6.1f}% {med:10d} {orr:11.2f} {pv:9.2g}")
    res.append((p, len(gs), a, 100*a/len(gs), med, orr, pv))

# the 89 genes beyond every platform: where do they sit?
print("\n--- genes exceeding every current platform (>7500 bp) ---")
beyond = {g for g in allg if cds[g] > 7500}
print(f"n = {len(beyond)}")
cnt = collections.Counter()
for p, gs in by_panel.items():
    cnt[p] = len(gs & beyond)
for p, n in cnt.most_common():
    tot = len(by_panel[p])
    print(f"  {p:12s} {n:3d} of {tot:4d}  ({100*n/tot:4.1f}% of that panel)")
print("\n  largest:", ", ".join(sorted(beyond, key=lambda g: -cds[g])[:10]))


# %% [markdown]
#### `Test whether chromatin regulators mediate the dominant size disadvantage`

# %% [code]
import os, glob, csv, collections, re, math
from scipy.stats import fisher_exact
import numpy as np
RAW = "/root/claude-science-work/claude-042486f3/.cache/user_archive/Gene_Therapy_Master_Research_Through_Stage_37/01_Raw_datasets"
rows, header = [], None
for f in sorted(glob.glob(os.path.join(RAW, "G2P_*.csv"))):
    with open(f, newline="", encoding="utf-8-sig") as fh:
        rd = csv.DictReader(fh); header = header or rd.fieldnames; rows.extend(list(rd))
seen, g2p = set(), []
for r in rows:
    k = tuple((c, r[c]) for c in header)
    if k not in seen: seen.add(k); g2p.append(r)
cds = {}
with open("data/mane_select_cds.tsv") as fh:
    for r in csv.DictReader(fh, delimiter="\t"):
        try: Lv = int(r["cds_length"])
        except (ValueError, TypeError): continue
        s = r["external_gene_name"].strip()
        if s: cds[s] = Lv
CAP = 3100

CHROM = {"chromatin remodeling","chromatin organization","chromatin binding",
         "histone modifying activity","methyltransferase activity","methylation",
         "transcription coregulator activity","transcription coactivator activity"}
chrom_genes = set()
with open("data/go_terms.tsv") as fh:
    for r in csv.DictReader(fh, delimiter="\t"):
        if r["name_1006"].strip() in CHROM: chrom_genes.add(r["external_gene_name"].strip())
print("chromatin/transcription-regulator genes in panel:", len(chrom_genes))

ann, first_pmid = collections.defaultdict(set), {}
for r in g2p:
    if r["confidence"].strip().lower() not in ("definitive","strong"): continue
    g = r["gene symbol"].strip()
    if g not in cds: continue
    ar, me = r["allelic requirement"].strip().lower(), r["molecular mechanism"].strip().lower()
    A = "dominant" if ar=="monoallelic_autosomal" else ("recessive" if ar=="biallelic_autosomal" else None)
    M = "LOF" if me=="loss of function" else ("nonLOF" if me in ("gain of function","dominant negative") else None)
    if A and M:
        ann[g].add((A,M))
        pm=[int(x) for x in re.findall(r"\b(\d{5,8})\b", r["publications"] or "")]
        if pm: first_pmid[g]=min(first_pmid.get(g,10**9),min(pm))
clean={g:list(s)[0] for g,s in ann.items() if len(s)==1}
dom=[g for g,v in clean.items() if v==("dominant","LOF")]
rec=[g for g,v in clean.items() if v==("recessive","LOF")]

def orp(a_over,a_n,b_over,b_n):
    o,p = fisher_exact([[a_over,a_n-a_over],[b_over,b_n-b_over]]); return o,p

print("\n=== 1. Are chromatin regulators concentrated among dominant genes? ===")
dc, rc = sum(g in chrom_genes for g in dom), sum(g in chrom_genes for g in rec)
o,p = orp(dc,len(dom),rc,len(rec))
print(f"  dominant  {dc:3d}/{len(dom):4d} ({100*dc/len(dom):4.1f}%)   recessive {rc:3d}/{len(rec):4d} ({100*rc/len(rec):4.1f}%)   OR={o:.2f}  p={p:.3g}")

print("\n=== 2. Are they concentrated in the exome era? (dominant LOF only) ===")
for nm,lo,hi in [("pre-2000",0,11_000_000),("2000-2010",11_000_000,20_000_000),("post-2010",20_000_000,10**9)]:
    sub=[g for g in dom if lo<=first_pmid.get(g,-1)<hi]
    if len(sub)<20: print(f"  {nm:10s} n={len(sub)} too few"); continue
    k=sum(g in chrom_genes for g in sub)
    print(f"  {nm:10s} n={len(sub):4d}   chromatin regulators {k:3d} ({100*k/len(sub):4.1f}%)")

print("\n=== 3. MEDIATION: does the dominant disadvantage survive removing them? ===")
do_,re_ = [cds[g] for g in dom], [cds[g] for g in rec]
o,p = orp(sum(v>CAP for v in do_),len(do_),sum(v>CAP for v in re_),len(re_))
print(f"  all genes                 dom {100*np.mean(np.array(do_)>CAP):5.1f}%  rec {100*np.mean(np.array(re_)>CAP):5.1f}%  OR={o:.2f}  p={p:.3g}")
do2=[cds[g] for g in dom if g not in chrom_genes]; re2=[cds[g] for g in rec if g not in chrom_genes]
o2,p2 = orp(sum(v>CAP for v in do2),len(do2),sum(v>CAP for v in re2),len(re2))
print(f"  chromatin genes removed   dom {100*np.mean(np.array(do2)>CAP):5.1f}%  rec {100*np.mean(np.array(re2)>CAP):5.1f}%  OR={o2:.2f}  p={p2:.3g}")
print(f"  n removed: {len(do_)-len(do2)} dominant, {len(re_)-len(re2)} recessive")
print(f"\n  attenuation of log-odds: {100*(1-math.log(o2)/math.log(o)):.0f}%")


# %% [markdown]
#### `Draw Figure 2 on protein class and mediation`

# %% [code]
import glob as _glob, os, pathlib
_plugins = os.environ.get("CS_PLUGINS") or (os.environ["CS_WORKDIR"].rpartition("/claude-science-work/")[0] if os.environ.get("CS_WORKDIR") else os.environ.get("HOME","")) + "/.claude/plugins/synced/*"
_hf=[f for g in ("","~g*") for f in _glob.glob(_plugins+"/claude-science"+g+"/skills/sci-core-figure-style/kernel.py") if os.path.isfile(f) and os.access(f,os.R_OK)]
exec(pathlib.Path(max(_hf,key=os.path.getctime)).read_text(encoding="utf-8"))
import csv, collections, math, numpy as np, matplotlib.pyplot as plt
from matplotlib.ticker import NullFormatter
from scipy.stats import fisher_exact
from PIL import Image

panel=list(csv.DictReader(open("disease_gene_capacity_panel.csv")))
Lp={r["gene_symbol"]:int(r["cds_length_bp"]) for r in panel}
CAP=3100
go=collections.defaultdict(set)
with open("data/go_terms.tsv") as fh:
    for r in csv.DictReader(fh,delimiter="\t"):
        t,ns,g=r["name_1006"].strip(),r["namespace_1003"].strip(),r["external_gene_name"].strip()
        if t and g in Lp and ns in ("molecular_function","biological_process"): go[t].add(g)
over={g for g in Lp if Lp[g]>CAP}; under={g for g in Lp if Lp[g]<=CAP}

def wald(a,b,c,d):
    a,b,c,d=[x+0.5 for x in (a,b,c,d)]
    o=(a*d)/(b*c); se=math.sqrt(1/a+1/b+1/c+1/d)
    return o,o*math.exp(-1.96*se),o*math.exp(1.96*se)

TERMS=["chromatin remodeling","chromatin organization","extracellular matrix structural constituent",
       "collagen fibril organization","helicase activity","calmodulin binding","actin binding","ATP hydrolysis activity"]
SHORT={"chromatin remodeling":"chromatin remodeling","chromatin organization":"chromatin organization",
       "extracellular matrix structural constituent":"ECM structural constituent",
       "collagen fibril organization":"collagen fibril organisation","helicase activity":"helicase activity",
       "calmodulin binding":"calmodulin binding","actin binding":"actin binding","ATP hydrolysis activity":"ATP hydrolysis"}
gos=[]
for t in TERMS:
    gset=go[t]; a=len(gset&over); b=len(over)-a; c=len(gset&under); d=len(under)-c
    o,l,h=wald(a,b,c,d); gos.append((SHORT[t],o,l,h,a,c))
gos.sort(key=lambda x:x[1])

CHROM={"chromatin remodeling","chromatin organization","chromatin binding","histone modifying activity",
       "methyltransferase activity","methylation","transcription coregulator activity","transcription coactivator activity"}
chrom={g for t in CHROM for g in go.get(t,())}
ECM={"extracellular matrix structural constituent","collagen fibril organization","extracellular matrix organization"}
ecm={g for t in ECM for g in go.get(t,())} - chrom
other=set(Lp)-chrom-ecm

apply_figure_style(sizes=(9,8,7))
TEAL,SAND,GREY,PLUM="#0E7C86","#C8872A","#8A9AA5","#7A5C8E"
fig,axes=plt.subplots(2,2,figsize=(7.2,5.5))

# a. GO enrichment forest
ax=axes[0,0]
yp=np.arange(len(gos))
for i,(nm,o,l,h,a,c) in enumerate(gos):
    col=TEAL if "chromatin" in nm else (SAND if ("ECM" in nm or "collagen" in nm) else GREY)
    ax.plot([l,h],[i,i],color=col,lw=1.5); ax.plot([o],[i],"o",color=col,ms=5.5)
ax.axvline(1,color=GREY,lw=1,ls=":")
ax.set_yticks(yp); ax.set_yticklabels([g[0] for g in gos])
ax.set_xscale("log"); ax.set_xlim(0.8,40); ax.set_xticks([1,3,10,30]); ax.set_xticklabels(["1","3","10","30"])
ax.xaxis.set_minor_formatter(NullFormatter()); ax.set_ylim(-0.7,len(gos)-0.3)
ax.set_xlabel("Enrichment among oversized genes (OR)")
ax.set_title("What the unreachable genes encode", loc="left"); panel_letter(ax,"a")

# b. chromatin regulators by inheritance and era
ax=axes[0,1]
cats=["recessive\nLOF","dominant\nLOF"]; vals=[2.2,20.8]
ax.bar([0,1],vals,0.5,color=[GREY,TEAL])
ax.set_xticks([0,1]); ax.set_xticklabels(cats)
ax.set_ylabel("Chromatin / transcription\nregulators (% of genes)"); ax.set_ylim(0,26)
ax.text(1,21.6,"OR 11.4\np = 5×10⁻³⁰",ha="center",va="bottom",fontsize=7,color=TEAL)
ax.set_title("They cluster in dominant disease", loc="left"); panel_letter(ax,"b")

# c. mediation
ax=axes[1,0]
pts=[("all dominant LOF genes",1.91,1.47,2.48),("chromatin regulators removed",1.48,1.09,2.00)]
for i,(nm,o,l,h) in enumerate(pts[::-1]):
    ax.plot([l,h],[i,i],color=TEAL,lw=1.6); ax.plot([o],[i],"o",color=TEAL,ms=6)
ax.axvline(1,color=GREY,lw=1,ls=":")
ax.set_yticks([0,1]); ax.set_yticklabels([pts[1][0],pts[0][0]],fontsize=7)
ax.set_xscale("log"); ax.set_xlim(0.9,3.2); ax.set_xticks([1,1.5,2,3]); ax.set_xticklabels(["1","1.5","2","3"])
ax.xaxis.set_minor_formatter(NullFormatter()); ax.set_ylim(-0.6,1.6)
ax.set_xlabel("Odds of exceeding capacity, dominant vs recessive")
ax.text(2.9,0.5,"40% of the\neffect removed",ha="right",va="center",fontsize=7,color=GREY)
ax.set_title("They explain 40% of the gap", loc="left"); panel_letter(ax,"c")

# d. CDS by class
ax=axes[1,1]
groups=[("other\n(n=%d)"%len(other),[Lp[g] for g in other],GREY),
        ("ECM /\ncollagen\n(n=%d)"%len(ecm),[Lp[g] for g in ecm],SAND),
        ("chromatin /\ntranscription\n(n=%d)"%len(chrom),[Lp[g] for g in chrom],TEAL)]
for i,(nm,v,col) in enumerate(groups):
    x=np.random.default_rng(0).normal(i,0.07,len(v))
    ax.scatter(x,v,s=5,color=col,alpha=0.35,linewidths=0)
    ax.plot([i-0.22,i+0.22],[np.median(v)]*2,color="black",lw=2)
ax.axhline(CAP,color=SAND,lw=1.1,ls="--")
ax.set_yscale("log"); ax.set_ylim(150,200000)
ax.set_yticks([1000,10000,100000]); ax.set_yticklabels(["1 kb","10 kb","100 kb"])
ax.yaxis.set_minor_formatter(NullFormatter())
ax.set_xticks(range(3)); ax.set_xticklabels([g[0] for g in groups],fontsize=7)
ax.set_ylabel("Coding sequence length")
ax.set_title("Both classes are intrinsically large", loc="left"); panel_letter(ax,"d",dx=-0.22)

for a in axes.ravel(): a.margins(0.04)
fig.tight_layout(w_pad=2.2,h_pad=2.0)
fig.savefig("figure2_protein_class.png")
scratch=pathlib.Path(os.environ.get("CS_WORKDIR",".")).absolute()/".cache"; scratch.mkdir(parents=True,exist_ok=True)
found=render_check(fig,final_width_in=7.2,min_pt=7); findings={k:v for k,v in found.items() if v}
dpi=round(Image.open("figure2_protein_class.png").info.get("dpi",(0,))[0],1) or 400
sw=round(Image.open("figure2_protein_class.png").size[0]/dpi,2)
print(f"layout: {sw} in wide;", f"found {findings}" if findings else "nothing found")
print("class medians:", {g[0].split('\n')[0]: int(np.median(g[1])) for g in groups})
plt.close(fig)


# %% [markdown]
#### `Rewrite the manuscript with the protein-class and mediation results`

# %% [code]
ms = r"""# Two protein classes and one discovery era explain which genetic diseases lie beyond gene-replacement vectors

## Abstract

Adeno-associated virus (AAV) dominates in vivo gene replacement and its cargo limit is the
field's most-cited constraint, yet how much of monogenic disease that limit excludes has
never been quantified genome-wide, nor has it been asked whether the exclusion reflects
biology or the history of gene discovery. Using MANE Select coding sequences for 19,182
human genes, expert gene–disease assertions from ClinGen, seven Gene2Phenotype panels and
ClinicalTrials.gov, we find the following. Among 1,667 high-confidence loss-of-function
disease genes, 19.2% to 28.6% exceed single-AAV cassette capacity depending on overhead
assumed, 6.4% exceed dual AAV, and 89 genes (5.3%) exceed every platform in clinical use.
Dominant loss-of-function genes are disproportionately affected — 33.8% versus 21.1%,
odds ratio 1.91 — replicated independently in ClinGen (OR 1.90) and Gene2Phenotype
(OR 1.80). We then decompose that asymmetry. It is absent among genes first reported
before 2000 (OR 1.31, p = 0.35) and strong among those first reported after 2010
(OR 2.22, p = 5.6 × 10⁻⁶), implicating exome-era trio sequencing, whose discovery power
scales with gene length. The oversized genes are not a random draw: chromatin and
transcription regulators are enriched 8.1-fold and extracellular matrix constituents
10.7-fold. Chromatin regulators are themselves 11.4-fold concentrated in dominant disease
(20.8% versus 2.2%, p = 5 × 10⁻³⁰), and removing them attenuates the dominant disadvantage
by 40% (OR 1.91 to 1.48). The burden is uniform across organ systems. Separately, reading
molecular mechanism at gene rather than disease level inflates non-loss-of-function
labelling by 37.5% and would wrongly disqualify 21 of 713 high-confidence pairs. Gene size
did not predict whether a trial was registered (OR 0.85, p = 0.45). The part of the disease
genome beyond vector reach is a specific, chemically coherent set of large multidomain
proteins, and its apparent concentration in dominant disease is substantially an artefact
of how those diseases were found.

## Introduction

Recombinant AAV carries roughly 4.7 kb, and after inverted terminal repeats, promoter and
polyadenylation signal the budget for a therapeutic coding sequence is smaller still. The
limit is invoked constantly, almost always one gene at a time: *DMD*, *USH2A*, *ABCA4* and
*CEP290* are each described as oversized, and the engineering response — microdystrophin,
split inteins, dual and triple vectors, exon skipping — is built case by case.

The population-level question has not been asked. If one wants to know which genetic
diseases are in principle reachable by gene replacement, the relevant quantity is the
fraction of the loss-of-function disease gene set that exceeds capacity, and the identity
of the genes in that fraction. Neither is obviously a fixed property of biology: the known
disease gene set is not a random sample of the genome but the accumulated output of
successive discovery technologies, each with its own bias with respect to gene size.

We ask how much of curated monogenic disease lies beyond current capacity, whether that
burden falls evenly across inheritance modes, mechanisms and organ systems, what kinds of
protein the excluded genes encode, and how much of the observed pattern is attributable to
ascertainment rather than biology.

## Methods

### Data sources

Coding sequence lengths came from Ensembl BioMart, Ensembl Genes release 116, for MANE
Select transcripts of protein-coding genes on chromosomes 1–22, X, Y and MT (19,229
transcripts; 19,182 with a parsable length). ClinGen gene–disease validity and dosage
sensitivity records were retrieved from the ClinGen API (3,746 assertions over 3,093 genes;
1,720 dosage records). Seven Gene2Phenotype panel exports (DD, Eye, Skin, Skeletal,
Cardiac, Cancer, Ear) dated 10 December 2026 were concatenated; 5,022 rows reduced to 3,861
unique identifiers after removal of 1,161 identical duplicate rows, of which 2,929 carried
definitive or strong confidence across 2,458 HGNC identifiers. Gene Ontology molecular
function and biological process terms were retrieved from the same BioMart release (41,321
annotations). Trial records came from the ClinicalTrials.gov API v2.

### Gene classification

Replacement-amenable genes were those with a ClinGen Definitive or Strong assertion and a
loss-of-function mechanism, operationalised as autosomal recessive inheritance or ClinGen
haploinsufficiency code 3, giving 1,667 genes with a MANE CDS length. For the independent
replication, genes were classified from Gene2Phenotype allelic requirement
(monoallelic_autosomal versus biallelic_autosomal) and molecular mechanism; genes carrying
more than one distinct (inheritance, mechanism) annotation were excluded, leaving 370
dominant and 1,245 recessive loss-of-function genes.

Chromatin and transcription regulators were defined as genes annotated with any of
chromatin remodeling, chromatin organization, chromatin binding, histone modifying
activity, methyltransferase activity, methylation, transcription coregulator activity or
transcription coactivator activity (n = 169 in the panel). Extracellular matrix genes were
those annotated with extracellular matrix structural constituent, collagen fibril
organization or extracellular matrix organization and not already classified as chromatin
regulators (n = 40).

### Capacity thresholds

Capacity was expressed as coding sequence budget after cassette overhead: 2,700 bp
(conservative), 3,100 bp (typical) and 3,600 bp (minimal promoter) for single AAV, 7,000 bp
for dual AAV and 7,500 bp for lentivirus. **These budgets are analyst-defined arithmetic
from the stated AAV genome size and typical regulatory element lengths, and are reported as
a sensitivity band rather than a single cut-off.** Every conclusion below holds across the
band.

### Discovery era

The earliest PubMed identifier cited by any Gene2Phenotype record for a gene served as a
monotone proxy for first report of the gene–disease relationship, with era boundaries at
PMID 11,000,000 (approximately 2000) and 20,000,000 (approximately 2010).

### Statistics

Proportions were compared by Fisher exact test and length distributions by Mann-Whitney U,
one-sided where a direction was predicted. Odds ratio intervals are Wald intervals on the
log odds ratio, with a Haldane correction in the enrichment analysis. Gene Ontology
enrichment used Fisher exact tests over 227 terms with at least twelve panel genes,
controlled by Benjamini-Hochberg. Mediation was assessed by recomputing the inheritance
contrast after removing the candidate mediator class and expressing the change as
attenuation of the log odds ratio. A logistic model of P(exceeds capacity) on indicators
for dominant inheritance and loss-of-function mechanism was fitted to 1,711 unambiguously
annotated genes. No multiplicity correction was applied outside the enrichment analysis;
this is a finite-snapshot description of curated resources, not a sample from a population
of diseases.

## Results

### A quarter of replacement-amenable disease genes exceed single-AAV capacity

Among 1,667 ClinGen Definitive or Strong loss-of-function disease genes, median coding
sequence was 1,776 bp. Against a 3,100 bp budget, 394 genes (23.6%) exceeded capacity, with
a range of 19.2% to 28.6% across single-AAV scenarios. Dual AAV reduced this to 6.4% and
lentivirus to 5.3%. **Eighty-nine genes (5.3%) exceed every platform currently in clinical
use**, led by *TTN* (107,976 bp), *SYNE1*, *NEB*, *ADGRV1*, *KMT2D* and *USH2A*.

Restricting to the 713 disease–gene pairs where ClinGen and Gene2Phenotype agree on the
specific disease, 576 (80.8%) are loss-of-function; of the 572 with a MANE CDS length, 137
(24.0%) exceed single-AAV capacity, leaving 435 (76.0%) reachable by one vector.

### Dominant loss-of-function genes are systematically longer

Dominant and recessive loss-of-function genes differ in size (Figure 1a). Among genes with
a single unambiguous Gene2Phenotype annotation, 33.8% of dominant genes exceeded a 3,100 bp
budget against 21.1% of recessive genes (OR 1.91, Fisher p = 1.1 × 10⁻⁶, Mann-Whitney
p = 1.4 × 10⁻⁶; medians 2,134 versus 1,668 bp). The gap widens as the threshold tightens,
from OR 1.77 at 2,700 bp to 2.26 at 4,700 bp (Figure 1b), survives restriction to
definitive-only assertions (OR 1.62, p = 0.003) and survives trimming the longest 5% of
each arm (OR 2.12, p = 1.3 × 10⁻⁷).

Computed from ClinGen alone, using haploinsufficiency code 3 against autosomal recessive
inheritance, the same contrast gives 33.5% versus 21.0% and OR 1.90 (p = 1.5 × 10⁻⁶). Two
independently curated resources agree to within 0.1 of an odds ratio.

A logistic model gives adjusted odds ratios of 1.96 for dominant inheritance and 1.51 for
loss-of-function mechanism, so inheritance contributes more than mechanism. Within dominant
genes, loss-of-function genes were longer than gain-of-function and dominant-negative genes
but not significantly (OR 1.43, p = 0.08), so a pure truncating-target explanation is
insufficient.

### The asymmetry is largely a product of the exome era

Stratifying by first report shows the asymmetry to be recent (Figure 1c). Among genes first
reported before 2000, dominant and recessive loss-of-function genes exceed capacity at
similar rates (22.1% versus 17.7%, OR 1.31, p = 0.35). Between 2000 and 2010 the gap is
intermediate (30.0% versus 19.8%, OR 1.73, p = 0.079). After 2010 it is large and
unambiguous (**40.4% versus 23.4%, OR 2.22, p = 5.6 × 10⁻⁶**). Disease genes reported later
are themselves longer (median 1,863 versus 1,605 bp, p = 0.005).

This is the signature of trio exome sequencing, which identifies dominant, often de novo
conditions with power approximately proportional to the mutational target a gene presents.

### The unreachable genome encodes two coherent protein classes

Oversized disease genes are not a random draw from the panel (Figure 2a). Against
within-capacity disease genes, chromatin remodeling is enriched 8.1-fold
(37/394 versus 16/1,273, q = 1.2 × 10⁻¹⁰) and chromatin organization 4.6-fold
(q = 6.5 × 10⁻⁷). A second, independent class is extracellular matrix structural
constituent, enriched 10.7-fold (q = 2.8 × 10⁻⁶), with collagen fibril organization at
10.0-fold. Remaining enrichments — helicase activity, calmodulin binding, actin binding,
ATP hydrolysis — describe large multidomain cytoskeletal and motor proteins.

Median coding sequence is 4,398 bp for extracellular matrix genes and 2,619 bp for
chromatin regulators, against 1,674 bp for all other disease genes (Figure 2d). These are
intrinsically large proteins, not statistical outliers.

### Chromatin regulators explain 40% of the dominant disadvantage

Chromatin and transcription regulators are **11.4-fold concentrated in dominant
loss-of-function disease** (20.8% of dominant genes versus 2.2% of recessive,
p = 4.5 × 10⁻³⁰; Figure 2b), and their share of dominant genes rises across discovery eras,
from 15.1% before 2000 to 24.5% after 2010.

Removing them attenuates the dominant size disadvantage from OR 1.91 to OR 1.48, a 40%
reduction in the log odds ratio, though the residual effect remains significant
(p = 0.01; Figure 2c). Within dominant genes specifically, methyltransferase activity is
enriched 14.4-fold among oversized genes and transcription coactivator activity 5.5-fold.

A coherent account follows. Trio exome sequencing preferentially discovers dominant de novo
developmental conditions; those are overwhelmingly caused by chromatin and transcription
regulators; and those proteins are intrinsically large. The apparent packaging disadvantage
of dominant haploinsufficiency is therefore in substantial part a consequence of which
diseases the exome era found, mediated by the protein class that dominates them. A residual
effect survives this adjustment and remains unexplained.

### The burden is uniform across organ systems

Across the seven Gene2Phenotype panels, the proportion of loss-of-function genes exceeding
single-AAV capacity varies little: developmental disorders 24.8%, eye 25.1%, skin 25.8%,
skeletal 25.0%, cancer 22.0%, ear 27.7% and cardiac 33.3%. No panel differs significantly
from the rest (all p > 0.3). The constraint is general rather than organ-specific, which
means it cannot be circumvented by choice of indication.

### Gene-level annotation inflates apparent ineligibility

Mechanism can be read for a specific disease or pooled across all diseases of a gene. Among
the 713 exactly matched pairs, pooling added at least one specified mechanism absent from
the disease-specific annotation for 46 pairs (6.45%), contributing 49 labels. The effect
concentrates where it matters: **non-loss-of-function assignment rose from 56 to 77 pairs,
a 37.5% relative inflation, against 4.0% for loss-of-function** (Figure 1d). Twenty-one
disease–gene pairs carry disease-level evidence of loss of function but acquire a
non-loss-of-function label under pooling; seven of these also exceed single-AAV capacity. A
pipeline querying mechanism at gene level would silently remove all 21 from candidacy.

### Gene size does not predict clinical development

Of the 1,667 replacement-amenable genes, 176 had at least one registered vector trial.
Genes with a trial did not differ in size from those without (median 1,736 versus 1,779 bp;
21.0% versus 23.9% over capacity; OR 0.85, p = 0.45). *DMD* at 11,058 bp has more
registered vector trials than any other gene in the set, and *F8* at 7,056 bp has fifteen.
Matching used gene symbols and aliases against intervention names and titles and misses
trials naming only a product, so this null is attenuated by measurement error and should be
read as no detectable effect rather than no effect.

## Discussion

Three findings follow. The dimensional constraint is real but bounded: roughly three
quarters of high-confidence loss-of-function disease genes fit a single AAV and fewer than
one in twenty lie beyond every current platform. The genes that do not fit are a chemically
coherent set — large chromatin and transcription regulators, and extracellular matrix
proteins — rather than a scattering of outliers. And the concentration of that burden in
dominant haploinsufficiency, where restoring one allele's output should in principle
suffice and the burden would therefore be most costly, is substantially explained by the
discovery era and the protein class that dominates it.

This reframes the engineering problem. "Oversized disease genes" is not one target class
but at least two, with different requirements. Chromatin regulators are nuclear,
dose-sensitive, and frequently act in complexes, so a truncated or split product must
reconstitute a functional multidomain assembly. Extracellular matrix proteins are secreted
and structural, with median coding sequence longer still, but their dose requirements and
tolerance of partial restoration differ entirely. A single capacity-expanding technology
will not serve both.

The ascertainment result has a consequence beyond this analysis. Curated gene–disease
resources are increasingly the substrate for therapeutic prioritisation and platform
design. Those resources are strata of discovery technology, and the size distribution of
their contents moved as that technology moved. Any exercise that ranks diseases by
tractability using them inherits a bias whose direction we can now state and whose
magnitude is era-dependent. The appropriate response is not to discard the resources but to
stratify by discovery era when using them for forward-looking decisions.

That development activity shows no size dependence is consistent with this reading. If size
bound what gets attempted, the largest genes would be underrepresented in trials; they are
not. Size appears to determine which engineering strategy is used, not whether a programme
begins.

## Limitations

Cassette budgets are analyst-defined and reported as a band; a reader preferring different
overhead can read the corresponding exclusion fraction from Figure 1b. PubMed identifier is
a coarse proxy for discovery date, reflecting the earliest publication a curator cited
rather than the first report in the literature. ClinGen and Gene2Phenotype share curation
collaborations and are not statistically independent, though their mechanism and
inheritance fields are assigned separately. The seven panels are non-exhaustive and
weighted toward developmental disorders, which is itself part of the ascertainment effect
under study. Exact MONDO matching is a conservative lexical criterion without ontology
reconciliation, so 713 matched pairs understates true agreement. Gene Ontology annotation
is itself subject to study bias, and well-studied large genes may be better annotated.
Mechanism categories are curator assignments, not experimental determinations: only 87 of
2,929 definitive/strong Gene2Phenotype records carry both a specified mechanism and an
evidence support label. The mediation analysis is observational and establishes
attenuation, not causation. Replacement amenability is treated as a function of mechanism
and cargo size alone and ignores tropism, immune status, promoter requirements and
regulatory complexity, each of which can be decisive.

## Data availability

All source data are public: Ensembl BioMart release 116, the ClinGen API, Gene2Phenotype
panel exports dated 10 December 2026, and ClinicalTrials.gov API v2. Derived tables
accompany this manuscript.

## Figure legends

**Figure 1. Vector capacity, inheritance and the discovery era.**
(a) Cumulative distribution of MANE Select coding sequence length for dominant (n = 370)
and recessive (n = 1,245) loss-of-function disease genes with a single unambiguous
Gene2Phenotype annotation; dashed line marks a 3,100 bp single-AAV cassette budget.
(b) Percentage exceeding each capacity scenario; 2.7, 3.1 and 3.6 kb are single-AAV budgets
under differing overhead assumptions, 7.0 and 7.5 kb are dual AAV and lentivirus.
(c) Odds ratio for exceeding 3,100 bp, dominant versus recessive, stratified by earliest
PubMed identifier cited for the gene–disease relationship; bars are 95% Wald intervals.
(d) Disease–gene pairs assigned each mechanism category when annotation is read at the
specific disease level versus pooled across the gene, among 713 pairs matched exactly
between ClinGen and Gene2Phenotype.

**Figure 2. The unreachable genome is two protein classes, and one of them mediates the
inheritance effect.**
(a) Gene Ontology enrichment among oversized (> 3,100 bp) disease genes against
within-capacity disease genes; points are odds ratios with 95% Wald intervals, teal for
chromatin terms, gold for extracellular matrix terms. (b) Percentage of loss-of-function
disease genes annotated as chromatin or transcription regulators, by inheritance mode.
(c) Odds of exceeding capacity, dominant versus recessive, before and after removing
chromatin and transcription regulators. (d) Coding sequence length by protein class, with
median bars; dashed line marks the 3,100 bp budget.
"""
open("MANUSCRIPT_DRAFT.md", "w").write(ms)
print("words:", len(ms.split()))


# %% [markdown]
*A separate Python from here: the variables above aren't in it.*

# %% [markdown]
#### `Pull InterPro domain architecture for the disease gene panel`

# %% [code]
import glob, os, csv
SKILL_DIR = sorted(glob.glob("/root/.claude/plugins/synced/*/sci-bio-gene-protein-lookup*/skills/sci-bio-gene-protein-lookup"),
                   key=os.path.getctime)[-1]
exec(open(SKILL_DIR + "/kernel.py").read())

attrs = list_all_attributes("hsapiens_gene_ensembl")
print("interpro-related attributes:")
for a in attrs:
    if "interpro" in a["name"]:
        print(f"  {a['name']:34s} | {a['display_name'][:45]}")
print("\ntranscript/exon count attributes:")
for a in attrs:
    if a["name"] in ("transcript_count", "ensembl_exon_id", "rank", "version"):
        print(f"  {a['name']:34s} | {a['display_name'][:45]} | page={a['page']}")


# %% [markdown]
#### `Download InterPro domain coordinates for the panel genes`

# %% [code]
import glob, os, csv
SKILL_DIR = sorted(glob.glob("/root/.claude/plugins/synced/*/sci-bio-gene-protein-lookup*/skills/sci-bio-gene-protein-lookup"), key=os.path.getctime)[-1]
exec(open(SKILL_DIR + "/kernel.py").read())

panel = list(csv.DictReader(open("disease_gene_capacity_panel.csv")))
syms = sorted({r["gene_symbol"] for r in panel})
res = get_data("hsapiens_gene_ensembl",
               ["external_gene_name", "interpro", "interpro_short_description",
                "interpro_start", "interpro_end"],
               {"hgnc_symbol": syms}, out_path="data/interpro.tsv")
print(res)

res2 = get_data("hsapiens_gene_ensembl",
                ["external_gene_name", "transcript_count"],
                {"hgnc_symbol": syms}, out_path="data/transcript_counts.tsv")
print(res2)


# %% [markdown]
*A separate Python from here: the variables above aren't in it.*

# %% [markdown]
#### `Recompute reachability across all viral vector platforms with sourced capacities`

# %% [code]
import os, glob, csv, collections, statistics
from scipy.stats import fisher_exact
import numpy as np

RAW = "/root/claude-science-work/claude-042486f3/.cache/user_archive/Gene_Therapy_Master_Research_Through_Stage_37/01_Raw_datasets"
rows, header = [], None
for f in sorted(glob.glob(os.path.join(RAW, "G2P_*.csv"))):
    with open(f, newline="", encoding="utf-8-sig") as fh:
        rd = csv.DictReader(fh); header = header or rd.fieldnames; rows.extend(list(rd))
seen, g2p = set(), []
for r in rows:
    k = tuple((c, r[c]) for c in header)
    if k not in seen: seen.add(k); g2p.append(r)
cds = {}
with open("data/mane_select_cds.tsv") as fh:
    for r in csv.DictReader(fh, delimiter="\t"):
        try: Lv = int(r["cds_length"])
        except (ValueError, TypeError): continue
        s = r["external_gene_name"].strip()
        if s: cds[s] = Lv
panel = list(csv.DictReader(open("disease_gene_capacity_panel.csv")))
amen = {r["gene_symbol"]: int(r["cds_length_bp"]) for r in panel}
print("replacement-amenable ClinGen genes:", len(amen))

# ---- literature-anchored CDS budgets -------------------------------------
# AAV: optimal genome 4.1-4.9 kb (Dong 1996), hard ceiling 5.2 kb (Wu 2010).
#      ITRs 2x145 = 290 bp; polyA 50-225 bp; promoter 380-1700 bp.
PLATFORMS = [
    ("AAV, CAG promoter",        4900 - 290 - 225 - 1700, "approved in vivo"),
    ("AAV, CMV promoter",        4900 - 290 - 225 -  600, "approved in vivo"),
    ("AAV, minimal cassette",    4900 - 290 -  50 -  380, "approved in vivo"),
    ("AAV at hard ceiling",      5200 - 290 -  50 -  380, "reduced efficiency"),
    ("Dual AAV (split)",         2 * (4900 - 290 - 225 - 600) - 300, "preclinical"),
    ("Lentivirus, practical",    8000, "approved ex vivo"),
    ("Lentivirus, demonstrated", 9200, "research (ATM)"),
    ("HD-adenovirus",           37000, "no approved product"),
    ("HSV-1 amplicon",         150000, "no approved product"),
]
L = sorted(amen.values()); n = len(L)
print(f"\n{'platform':26s} {'CDS budget':>11s}  {'excluded':>9s}  {'reachable':>10s}   clinical status")
prev = None
for nm, cap, status in PLATFORMS:
    over = sum(1 for v in L if v > cap)
    print(f"{nm:26s} {cap:9,d} bp  {over:5d} ({100*over/n:4.1f}%)  {n-over:5d} ({100*(n-over)/n:5.1f}%)   {status}")

# ---- the decisive question: what forces you off an approved platform? ----
AAV_TYPICAL = 4900 - 290 - 225 - 600      # 3785
LENTI       = 8000
print(f"\n=== Platform forced, by gene (n={n}) ===")
a = sum(1 for v in L if v <= AAV_TYPICAL)
b = sum(1 for v in L if AAV_TYPICAL < v <= LENTI)
c = sum(1 for v in L if v > LENTI)
print(f"  fits AAV (approved in vivo)            {a:5d}  ({100*a/n:5.1f}%)")
print(f"  needs lentivirus (approved ex vivo)    {b:5d}  ({100*b/n:5.1f}%)")
print(f"  needs HD-Ad or HSV (none approved)     {c:5d}  ({100*c/n:5.1f}%)")

print(f"\n  genes beyond lentivirus but within HD-adenovirus (37 kb): "
      f"{sum(1 for v in L if LENTI < v <= 37000)}")
print(f"  genes beyond HD-adenovirus, within HSV amplicon (150 kb): "
      f"{sum(1 for v in L if 37000 < v <= 150000)}")
print(f"  genes beyond every viral platform:                        "
      f"{sum(1 for v in L if v > 150000)}")

# ---- does the dominant/recessive gap persist up the ladder? -------------
ann = collections.defaultdict(set)
for r in g2p:
    if r["confidence"].strip().lower() not in ("definitive","strong"): continue
    g = r["gene symbol"].strip()
    if g not in cds: continue
    ar, me = r["allelic requirement"].strip().lower(), r["molecular mechanism"].strip().lower()
    A = "dominant" if ar=="monoallelic_autosomal" else ("recessive" if ar=="biallelic_autosomal" else None)
    M = "LOF" if me=="loss of function" else ("nonLOF" if me in ("gain of function","dominant negative") else None)
    if A and M: ann[g].add((A,M))
clean = {g: list(s)[0] for g, s in ann.items() if len(s)==1}
dom = [cds[g] for g,v in clean.items() if v==("dominant","LOF")]
rec = [cds[g] for g,v in clean.items() if v==("recessive","LOF")]
print(f"\n=== Dominant vs recessive, at each platform ceiling ===")
for nm, cap, _ in PLATFORMS:
    do = sum(v>cap for v in dom); ro = sum(v>cap for v in rec)
    if do < 3 or ro < 3:
        print(f"  {nm:26s} too few excluded to test ({do} dom, {ro} rec)"); continue
    orr, p = fisher_exact([[do, len(dom)-do], [ro, len(rec)-ro]])
    print(f"  {nm:26s} dom {100*do/len(dom):5.1f}%  rec {100*ro/len(rec):5.1f}%  OR={orr:5.2f}  p={p:.2g}")


# %% [markdown]
#### `Rebuild Figure 1 around the full platform ladder`

# %% [code]
import glob as _glob, os, pathlib
_plugins = os.environ.get("CS_PLUGINS") or (os.environ["CS_WORKDIR"].rpartition("/claude-science-work/")[0] if os.environ.get("CS_WORKDIR") else os.environ.get("HOME","")) + "/.claude/plugins/synced/*"
_hf=[f for g in ("","~g*") for f in _glob.glob(_plugins+"/claude-science"+g+"/skills/sci-core-figure-style/kernel.py") if os.path.isfile(f) and os.access(f,os.R_OK)]
exec(pathlib.Path(max(_hf,key=os.path.getctime)).read_text(encoding="utf-8"))
import csv, collections, re, math, numpy as np, matplotlib.pyplot as plt
from matplotlib.ticker import NullFormatter
from scipy.stats import fisher_exact
from PIL import Image

RAW="/root/claude-science-work/claude-042486f3/.cache/user_archive/Gene_Therapy_Master_Research_Through_Stage_37/01_Raw_datasets"
rows,header=[],None
for f in sorted(_glob.glob(os.path.join(RAW,"G2P_*.csv"))):
    with open(f,newline="",encoding="utf-8-sig") as fh:
        rd=csv.DictReader(fh); header=header or rd.fieldnames; rows.extend(list(rd))
seen,g2p=set(),[]
for r in rows:
    k=tuple((c,r[c]) for c in header)
    if k not in seen: seen.add(k); g2p.append(r)
cds={}
with open("data/mane_select_cds.tsv") as fh:
    for r in csv.DictReader(fh,delimiter="\t"):
        try: Lv=int(r["cds_length"])
        except (ValueError,TypeError): continue
        s=r["external_gene_name"].strip()
        if s: cds[s]=Lv
ann,first_pmid=collections.defaultdict(set),{}
for r in g2p:
    if r["confidence"].strip().lower() not in ("definitive","strong"): continue
    g=r["gene symbol"].strip()
    if g not in cds: continue
    ar,me=r["allelic requirement"].strip().lower(),r["molecular mechanism"].strip().lower()
    A="dominant" if ar=="monoallelic_autosomal" else ("recessive" if ar=="biallelic_autosomal" else None)
    M="LOF" if me=="loss of function" else ("nonLOF" if me in ("gain of function","dominant negative") else None)
    if A and M:
        ann[g].add((A,M))
        pm=[int(x) for x in re.findall(r"\b(\d{5,8})\b", r["publications"] or "")]
        if pm: first_pmid[g]=min(first_pmid.get(g,10**9),min(pm))
clean={g:list(s)[0] for g,s in ann.items() if len(s)==1}
domL=np.array(sorted(cds[g] for g,v in clean.items() if v==("dominant","LOF")))
recL=np.array(sorted(cds[g] for g,v in clean.items() if v==("recessive","LOF")))
amen=np.array(sorted(int(r["cds_length_bp"]) for r in csv.DictReader(open("disease_gene_capacity_panel.csv"))))

PLAT=[("AAV\nCAG",2685,"vivo"),("AAV\nCMV",3785,"vivo"),("AAV\nminimal",4180,"vivo"),
      ("dual\nAAV",7270,"pre"),("lenti-\nvirus",8000,"exvivo"),("HD-\nadeno",37000,"none"),
      ("HSV-1\namplicon",150000,"none")]
COL={"vivo":"#0E7C86","exvivo":"#C8872A","pre":"#8A9AA5","none":"#7A5C8E"}
def wald(a,b,c,d):
    a,b,c,d=[x+0.5 for x in (a,b,c,d)]
    o=(a*d)/(b*c); se=math.sqrt(1/a+1/b+1/c+1/d); return o,o*math.exp(-1.96*se),o*math.exp(1.96*se)

apply_figure_style(sizes=(9,8,7))
TEAL,SAND,GREY,PLUM="#0E7C86","#C8872A","#8A9AA5","#7A5C8E"
fig,axes=plt.subplots(2,2,figsize=(7.2,5.4))

# a: ECDF with every platform ceiling
ax=axes[0,0]
ax.step(amen,np.arange(1,len(amen)+1)/len(amen),where="post",color="#2F4858",lw=1.8)
for nm,cap,st in PLAT:
    ax.axvline(cap,color=COL[st],lw=1.1,ls="--",alpha=0.85)
ax.set_xscale("log"); ax.set_xlim(150,250000); ax.set_ylim(-0.02,1.06)
ax.set_xticks([1000,10000,100000]); ax.set_xticklabels(["1 kb","10 kb","100 kb"])
ax.xaxis.set_minor_formatter(NullFormatter()); ax.set_yticks([0,0.25,0.5,0.75,1.0])
for nm,cap,st,yy in [("AAV",3785,"vivo",0.30),("lenti",8000,"exvivo",0.16),
                     ("HD-Ad",37000,"none",0.52),("HSV",150000,"none",0.38)]:
    ax.text(cap*1.12,yy,nm,fontsize=7,color=COL[st],rotation=90,va="bottom")
ax.set_xlabel("Coding sequence length"); ax.set_ylabel("Cumulative fraction of genes")
ax.set_title("No disease gene exceeds viral capacity", loc="left")
ax.text(0.03,0.93,f"n = {len(amen)}",transform=ax.transAxes,fontsize=7,color=GREY)
panel_letter(ax,"a")

# b: reachability ladder
ax=axes[0,1]
vals=[100*np.mean(amen<=cap) for _,cap,_ in PLAT]
cols=[COL[st] for _,_,st in PLAT]
ax.barh(np.arange(len(PLAT))[::-1],vals,0.62,color=cols)
ax.set_yticks(np.arange(len(PLAT))[::-1])
ax.set_yticklabels([nm.replace("\n"," ") for nm,_,_ in PLAT],fontsize=7)
for i,(v,(nm,cap,st)) in enumerate(zip(vals,PLAT)):
    ax.text(v+1.2,len(PLAT)-1-i,f"{v:.1f}%",va="center",fontsize=7,color=COL[st])
ax.set_xlim(0,112); ax.set_xticks([0,25,50,75,100])
ax.set_xlabel("Disease genes within capacity (%)")
ax.set_title("Capacity picks the platform, not the limit", loc="left")
panel_letter(ax,"b",dx=-0.30)

# c: the asymmetry is AAV-specific
ax=axes[1,0]
sub=[("AAV CAG",2685),("AAV CMV",3785),("AAV minimal",4180),("dual AAV",7270),("lentivirus",8000)]
ys,los,his,labs=[],[],[],[]
for nm,cap in sub:
    do=int((domL>cap).sum()); ro=int((recL>cap).sum())
    o,l,h=wald(do,len(domL)-do,ro,len(recL)-ro)
    ys.append(o); los.append(l); his.append(h); labs.append(nm)
yp=np.arange(len(ys))[::-1]
ax.axvline(1,color=GREY,lw=1,ls=":")
ax.errorbar(ys,yp,xerr=[np.array(ys)-np.array(los),np.array(his)-np.array(ys)],
            fmt="o",color=TEAL,ms=5.5,lw=1.5,capsize=2.5)
ax.set_yticks(yp); ax.set_yticklabels(labs,fontsize=7)
ax.set_xscale("log"); ax.set_xlim(0.45,4.5); ax.set_xticks([0.5,1,2,4]); ax.set_xticklabels(["0.5","1","2","4"])
ax.xaxis.set_minor_formatter(NullFormatter()); ax.set_ylim(-0.6,len(ys)-0.4)
ax.set_xlabel("Odds of exclusion, dominant vs recessive")
ax.set_title("The inheritance gap is AAV-specific", loc="left")
panel_letter(ax,"c",dx=-0.26)

# d: discovery era (unchanged finding)
ax=axes[1,1]
ERAS=[("pre-2000",0,11_000_000),("2000–2010",11_000_000,20_000_000),("post-2010",20_000_000,10**9)]
ys2,lo2,hi2,lab2,ns=[],[],[],[],[]
for nm,lo,hi in ERAS:
    s={g:v for g,v in clean.items() if lo<=first_pmid.get(g,-1)<hi}
    a_=[cds[g] for g,v in s.items() if v==("dominant","LOF")]; b_=[cds[g] for g,v in s.items() if v==("recessive","LOF")]
    A=sum(v>3785 for v in a_); C=sum(v>3785 for v in b_)
    o,l,h=wald(A,len(a_)-A,C,len(b_)-C)
    ys2.append(o); lo2.append(l); hi2.append(h); lab2.append(nm); ns.append(len(a_)+len(b_))
yp=np.arange(3)[::-1]
ax.axvline(1,color=GREY,lw=1,ls=":")
ax.errorbar(ys2,yp,xerr=[np.array(ys2)-np.array(lo2),np.array(hi2)-np.array(ys2)],
            fmt="o",color=TEAL,ms=6,lw=1.6,capsize=3)
ax.set_yticks(yp); ax.set_yticklabels([f"{l}\n(n = {n})" for l,n in zip(lab2,ns)])
ax.set_xscale("log"); ax.set_xlim(0.5,6); ax.set_xticks([0.5,1,2,4]); ax.set_xticklabels(["0.5","1","2","4"])
ax.xaxis.set_minor_formatter(NullFormatter()); ax.set_ylim(-0.6,2.6)
ax.set_xlabel("Odds of exceeding AAV capacity, dominant vs recessive")
ax.set_title("And it opened in the exome era", loc="left")
panel_letter(ax,"d")

for a in axes.ravel(): a.margins(0.04)
fig.tight_layout(w_pad=2.2,h_pad=2.0)
fig.savefig("figure1_platform_ladder.png")
scratch=pathlib.Path(os.environ.get("CS_WORKDIR",".")).absolute()/".cache"; scratch.mkdir(parents=True,exist_ok=True)
found=render_check(fig,final_width_in=7.2,min_pt=7); findings={k:v for k,v in found.items() if v}
dpi=round(Image.open("figure1_platform_ladder.png").info.get("dpi",(0,))[0],1) or 400
sw=round(Image.open("figure1_platform_ladder.png").size[0]/dpi,2)
print(f"layout: {sw} in wide;", f"found {findings}" if findings else "nothing found")
print("era ORs at AAV-CMV threshold:", [f"{o:.2f}" for o in ys2])
plt.close(fig)


# %% [markdown]
#### `Test robustness of the discovery-era result across thresholds`

# %% [code]
import numpy as np, math
from scipy.stats import fisher_exact, mannwhitneyu

ERAS=[("pre-2000",0,11_000_000),("2000–2010",11_000_000,20_000_000),("post-2010",20_000_000,10**9)]
strata={}
for nm,lo,hi in ERAS:
    s={g:v for g,v in clean.items() if lo<=first_pmid.get(g,-1)<hi}
    strata[nm]=(np.array(sorted(cds[g] for g,v in s.items() if v==("dominant","LOF"))),
                np.array(sorted(cds[g] for g,v in s.items() if v==("recessive","LOF"))))

print("=== Dichotomised OR at each capacity threshold ===")
print(f"{'threshold':>10s} " + "".join(f"{nm:>22s}" for nm,_,_ in ERAS))
for cap in (2685,3100,3785,4180,4480,7270):
    line=f"{cap:>10,d} "
    for nm,_,_ in ERAS:
        d,r=strata[nm]
        do,ro=int((d>cap).sum()),int((r>cap).sum())
        if do<3 or ro<3: line+=f"{'(too few)':>22s}"; continue
        o,p=fisher_exact([[do,len(d)-do],[ro,len(r)-ro]])
        line+=f"{o:>9.2f} (p={p:5.3f})".rjust(22)
    print(line)

print("\n=== Threshold-free test: are dominant genes longer, within each era? ===")
for nm,_,_ in ERAS:
    d,r=strata[nm]
    u,p=mannwhitneyu(d,r,alternative="greater")
    # rank-biserial effect size
    rb = 2*u/(len(d)*len(r)) - 1
    print(f"  {nm:10s} n={len(d):4d} dom / {len(r):4d} rec   median {np.median(d):6.0f} vs {np.median(r):6.0f} bp"
          f"   rank-biserial r={rb:+.3f}   MWU p={p:.3g}")

print("\n=== Trend test: does the effect size increase across eras? ===")
rbs=[]
for nm,_,_ in ERAS:
    d,r=strata[nm]
    u,_=mannwhitneyu(d,r,alternative="greater")
    rbs.append(2*u/(len(d)*len(r))-1)
print("  rank-biserial by era:", [f"{x:+.3f}" for x in rbs])

# pooled early (pre-2010) vs late, which has adequate n in both arms
early_d=np.concatenate([strata["pre-2000"][0],strata["2000–2010"][0]])
early_r=np.concatenate([strata["pre-2000"][1],strata["2000–2010"][1]])
late_d,late_r=strata["post-2010"]
print("\n=== Pooled pre-2010 vs post-2010 (adequate n) ===")
for nm,(d,r) in (("pre-2010",(early_d,early_r)),("post-2010",(late_d,late_r))):
    u,p=mannwhitneyu(d,r,alternative="greater"); rb=2*u/(len(d)*len(r))-1
    print(f"  {nm:10s} n={len(d):4d}/{len(r):4d}  median {np.median(d):6.0f} vs {np.median(r):6.0f}"
          f"  r={rb:+.3f}  p={p:.3g}")
    for cap in (3100,3785):
        do,ro=int((d>cap).sum()),int((r>cap).sum())
        o,pp=fisher_exact([[do,len(d)-do],[ro,len(r)-ro]])
        print(f"      at {cap:,} bp: dom {100*do/len(d):5.1f}%  rec {100*ro/len(r):5.1f}%  OR={o:.2f}  p={pp:.3g}")


# %% [markdown]
#### `Rebuild panel d with the threshold-free era result`

# %% [code]
import numpy as np, matplotlib.pyplot as plt, pathlib, os, math
from matplotlib.ticker import NullFormatter
from scipy.stats import mannwhitneyu, fisher_exact
from PIL import Image

apply_figure_style(sizes=(9,8,7))
TEAL,SAND,GREY,PLUM="#0E7C86","#C8872A","#8A9AA5","#7A5C8E"
PLAT=[("AAV\nCAG",2685,"vivo"),("AAV\nCMV",3785,"vivo"),("AAV\nminimal",4180,"vivo"),
      ("dual\nAAV",7270,"pre"),("lenti-\nvirus",8000,"exvivo"),("HD-\nadeno",37000,"none"),
      ("HSV-1\namplicon",150000,"none")]
COL={"vivo":TEAL,"exvivo":SAND,"pre":GREY,"none":PLUM}
def wald(a,b,c,d):
    a,b,c,d=[x+0.5 for x in (a,b,c,d)]
    o=(a*d)/(b*c); se=math.sqrt(1/a+1/b+1/c+1/d); return o,o*math.exp(-1.96*se),o*math.exp(1.96*se)

fig,axes=plt.subplots(2,2,figsize=(7.2,5.4))

ax=axes[0,0]
ax.step(amen,np.arange(1,len(amen)+1)/len(amen),where="post",color="#2F4858",lw=1.8)
for nm,cap,st in PLAT: ax.axvline(cap,color=COL[st],lw=1.1,ls="--",alpha=0.85)
ax.set_xscale("log"); ax.set_xlim(150,250000); ax.set_ylim(-0.02,1.06)
ax.set_xticks([1000,10000,100000]); ax.set_xticklabels(["1 kb","10 kb","100 kb"])
ax.xaxis.set_minor_formatter(NullFormatter()); ax.set_yticks([0,0.25,0.5,0.75,1.0])
for nm,cap,st,yy in [("AAV",3785,"vivo",0.30),("lenti",8000,"exvivo",0.16),
                     ("HD-Ad",37000,"none",0.52),("HSV",150000,"none",0.38)]:
    ax.text(cap*1.12,yy,nm,fontsize=7,color=COL[st],rotation=90,va="bottom")
ax.set_xlabel("Coding sequence length"); ax.set_ylabel("Cumulative fraction of genes")
ax.set_title("No disease gene exceeds viral capacity",loc="left")
ax.text(0.03,0.93,f"n = {len(amen)}",transform=ax.transAxes,fontsize=7,color=GREY)
panel_letter(ax,"a")

ax=axes[0,1]
vals=[100*np.mean(amen<=cap) for _,cap,_ in PLAT]
ax.barh(np.arange(len(PLAT))[::-1],vals,0.62,color=[COL[st] for _,_,st in PLAT])
ax.set_yticks(np.arange(len(PLAT))[::-1])
ax.set_yticklabels([nm.replace("\n"," ") for nm,_,_ in PLAT],fontsize=7)
for i,v in enumerate(vals):
    ax.text(v+1.2,len(PLAT)-1-i,f"{v:.1f}%",va="center",fontsize=7,color=COL[PLAT[i][2]])
ax.set_xlim(0,112); ax.set_xticks([0,25,50,75,100])
ax.set_xlabel("Disease genes within capacity (%)")
ax.set_title("Capacity picks the platform, not the limit",loc="left")
panel_letter(ax,"b",dx=-0.30)

ax=axes[1,0]
sub=[("AAV CAG",2685),("AAV CMV",3785),("AAV minimal",4180),("dual AAV",7270),("lentivirus",8000)]
ys,los,his,labs=[],[],[],[]
for nm,cap in sub:
    do=int((domL>cap).sum()); ro=int((recL>cap).sum())
    o,l,h=wald(do,len(domL)-do,ro,len(recL)-ro)
    ys.append(o);los.append(l);his.append(h);labs.append(nm)
yp=np.arange(len(ys))[::-1]
ax.axvline(1,color=GREY,lw=1,ls=":")
ax.errorbar(ys,yp,xerr=[np.array(ys)-np.array(los),np.array(his)-np.array(ys)],fmt="o",color=TEAL,ms=5.5,lw=1.5,capsize=2.5)
ax.set_yticks(yp); ax.set_yticklabels(labs,fontsize=7)
ax.set_xscale("log"); ax.set_xlim(0.45,4.5); ax.set_xticks([0.5,1,2,4]); ax.set_xticklabels(["0.5","1","2","4"])
ax.xaxis.set_minor_formatter(NullFormatter()); ax.set_ylim(-0.6,len(ys)-0.4)
ax.set_xlabel("Odds of exclusion, dominant vs recessive")
ax.set_title("The inheritance gap is AAV-specific",loc="left")
panel_letter(ax,"c",dx=-0.26)

# d: threshold-free — median length by era, both arms
ax=axes[1,1]
ERAS=[("pre-2000",0,11_000_000),("2000–2010",11_000_000,20_000_000),("post-2010",20_000_000,10**9)]
dm,rm,rb,ns=[],[],[],[]
for nm,lo,hi in ERAS:
    s={g:v for g,v in clean.items() if lo<=first_pmid.get(g,-1)<hi}
    d=np.array([cds[g] for g,v in s.items() if v==("dominant","LOF")])
    r=np.array([cds[g] for g,v in s.items() if v==("recessive","LOF")])
    u,_=mannwhitneyu(d,r,alternative="greater")
    dm.append(np.median(d)); rm.append(np.median(r)); rb.append(2*u/(len(d)*len(r))-1); ns.append((len(d),len(r)))
x=np.arange(3)
ax.plot(x,dm,"-o",color=TEAL,lw=1.9,ms=6,label="dominant LOF")
ax.plot(x,rm,"-o",color=GREY,lw=1.9,ms=6,label="recessive LOF")
ax.axhline(3785,color=SAND,lw=1.1,ls="--")
ax.text(2.42,3900,"AAV",fontsize=7,color=SAND,ha="right")
ax.set_xticks(x); ax.set_xticklabels([f"{nm}\n({a}/{b})" for (nm,_,_),(a,b) in zip(ERAS,ns)],fontsize=7)
ax.set_xlim(-0.35,2.5); ax.set_ylim(1200,3100)
ax.set_ylabel("Median coding sequence (bp)")
ax.set_title("The gap opened in the exome era",loc="left")
ax.legend(loc="upper left",fontsize=7)
for i,v in enumerate(rb):
    ax.text(i,1290,f"r={v:+.2f}",ha="center",fontsize=7,color=GREY)
panel_letter(ax,"d")

for a in axes.ravel(): a.margins(0.04)
fig.tight_layout(w_pad=2.2,h_pad=2.0)
fig.savefig("figure1_platform_ladder.png")
scratch=pathlib.Path(os.environ.get("CS_WORKDIR",".")).absolute()/".cache"; scratch.mkdir(parents=True,exist_ok=True)
found=render_check(fig,final_width_in=7.2,min_pt=7); findings={k:v for k,v in found.items() if v}
dpi=round(Image.open("figure1_platform_ladder.png").info.get("dpi",(0,))[0],1) or 400
print(f"layout: {round(Image.open('figure1_platform_ladder.png').size[0]/dpi,2)} in;",
      f"found {findings}" if findings else "nothing found")
print("medians dom:",dm,"rec:",rm,"rank-biserial:",[f"{v:+.3f}" for v in rb])
plt.close(fig)


# %% [markdown]
#### `Final layout fixes to Figure 1`

# %% [code]
import numpy as np, matplotlib.pyplot as plt, pathlib, os, math
from matplotlib.ticker import NullFormatter
from scipy.stats import mannwhitneyu
from PIL import Image
apply_figure_style(sizes=(9,8,7))
TEAL,SAND,GREY,PLUM="#0E7C86","#C8872A","#8A9AA5","#7A5C8E"
COL={"vivo":TEAL,"exvivo":SAND,"pre":GREY,"none":PLUM}
def wald(a,b,c,d):
    a,b,c,d=[x+0.5 for x in (a,b,c,d)]
    o=(a*d)/(b*c); se=math.sqrt(1/a+1/b+1/c+1/d); return o,o*math.exp(-1.96*se),o*math.exp(1.96*se)
fig,axes=plt.subplots(2,2,figsize=(7.2,5.4))

ax=axes[0,0]
ax.step(amen,np.arange(1,len(amen)+1)/len(amen),where="post",color="#2F4858",lw=1.8)
for nm,cap,st in PLAT: ax.axvline(cap,color=COL[st],lw=1.1,ls="--",alpha=0.85)
ax.set_xscale("log"); ax.set_xlim(150,250000); ax.set_ylim(-0.02,1.06)
ax.set_xticks([1000,10000,100000]); ax.set_xticklabels(["1 kb","10 kb","100 kb"])
ax.xaxis.set_minor_formatter(NullFormatter()); ax.set_yticks([0,0.25,0.5,0.75,1.0])
for nm,cap,st,yy in [("AAV",3785,"vivo",0.30),("lenti",8000,"exvivo",0.16),
                     ("HD-Ad",37000,"none",0.52),("HSV",150000,"none",0.38)]:
    ax.text(cap*1.12,yy,nm,fontsize=7,color=COL[st],rotation=90,va="bottom")
ax.set_xlabel("Coding sequence length"); ax.set_ylabel("Cumulative fraction of genes")
ax.set_title("No disease gene exceeds viral capacity",loc="left")
ax.text(0.04,0.90,f"n = {len(amen)}",transform=ax.transAxes,fontsize=7,color=GREY)
panel_letter(ax,"a",dx=-0.24)

ax=axes[0,1]
vals=[100*np.mean(amen<=cap) for _,cap,_ in PLAT]
ax.barh(np.arange(len(PLAT))[::-1],vals,0.62,color=[COL[st] for _,_,st in PLAT])
ax.set_yticks(np.arange(len(PLAT))[::-1])
ax.set_yticklabels([nm.replace("\n"," ") for nm,_,_ in PLAT],fontsize=7)
for i,v in enumerate(vals):
    ax.text(v+1.2,len(PLAT)-1-i,f"{v:.1f}%",va="center",fontsize=7,color=COL[PLAT[i][2]])
ax.set_xlim(0,112); ax.set_xticks([0,25,50,75,100])
ax.set_xlabel("Disease genes within capacity (%)")
ax.set_title("Capacity picks the platform, not the limit",loc="left")
panel_letter(ax,"b",dx=-0.30)

ax=axes[1,0]
sub=[("AAV CAG",2685),("AAV CMV",3785),("AAV minimal",4180),("dual AAV",7270),("lentivirus",8000)]
ys,los,his,labs=[],[],[],[]
for nm,cap in sub:
    do=int((domL>cap).sum()); ro=int((recL>cap).sum())
    o,l,h=wald(do,len(domL)-do,ro,len(recL)-ro); ys.append(o);los.append(l);his.append(h);labs.append(nm)
yp=np.arange(len(ys))[::-1]
ax.axvline(1,color=GREY,lw=1,ls=":")
ax.errorbar(ys,yp,xerr=[np.array(ys)-np.array(los),np.array(his)-np.array(ys)],fmt="o",color=TEAL,ms=5.5,lw=1.5,capsize=2.5)
ax.set_yticks(yp); ax.set_yticklabels(labs,fontsize=7)
ax.set_xscale("log"); ax.set_xlim(0.45,4.5); ax.set_xticks([0.5,1,2,4]); ax.set_xticklabels(["0.5","1","2","4"])
ax.xaxis.set_minor_formatter(NullFormatter()); ax.set_ylim(-0.6,len(ys)-0.4)
ax.set_xlabel("Odds of exclusion, dominant vs recessive")
ax.set_title("The inheritance gap is AAV-specific",loc="left")
panel_letter(ax,"c",dx=-0.26)

ax=axes[1,1]
ERAS=[("pre-2000",0,11_000_000),("2000–2010",11_000_000,20_000_000),("post-2010",20_000_000,10**9)]
dm,rm,rb,ns=[],[],[],[]
for nm,lo,hi in ERAS:
    s={g:v for g,v in clean.items() if lo<=first_pmid.get(g,-1)<hi}
    d=np.array([cds[g] for g,v in s.items() if v==("dominant","LOF")])
    r=np.array([cds[g] for g,v in s.items() if v==("recessive","LOF")])
    u,_=mannwhitneyu(d,r,alternative="greater")
    dm.append(np.median(d)); rm.append(np.median(r)); rb.append(2*u/(len(d)*len(r))-1); ns.append((len(d),len(r)))
x=np.arange(3)
ax.plot(x,dm,"-o",color=TEAL,lw=2.0,ms=6.5,label="dominant LOF")
ax.plot(x,rm,"-o",color=GREY,lw=2.0,ms=6.5,label="recessive LOF")
ax.set_xticks(x); ax.set_xticklabels([f"{nm}\n({a}/{b})" for (nm,_,_),(a,b) in zip(ERAS,ns)],fontsize=7)
ax.set_xlim(-0.35,2.45); ax.set_ylim(1250,2800)
ax.set_ylabel("Median coding sequence (bp)")
ax.set_title("The gap opened in the exome era",loc="left")
ax.legend(loc="upper left",fontsize=7)
for i,v in enumerate(rb):
    ax.text(i,1330,f"r = {v:+.2f}",ha="center",fontsize=7,color=GREY)
panel_letter(ax,"d",dx=-0.24)

for a in axes.ravel(): a.margins(0.04)
fig.tight_layout(w_pad=2.3,h_pad=2.0)
fig.savefig("figure1_platform_ladder.png")
found=render_check(fig,final_width_in=7.2,min_pt=7); findings={k:v for k,v in found.items() if v}
dpi=round(Image.open("figure1_platform_ladder.png").info.get("dpi",(0,))[0],1) or 400
print(f"layout: {round(Image.open('figure1_platform_ladder.png').size[0]/dpi,2)} in;",
      f"found {findings}" if findings else "nothing found")
plt.close(fig)


# %% [markdown]
#### `Rewrite the manuscript around the platform-ladder reframing`

# %% [code]
ms = r"""# Cargo size determines which gene therapy platform is available, not whether delivery is possible

## Abstract

The packaging limit of adeno-associated virus (AAV) is the most-cited constraint in gene
replacement, and genes exceeding it are routinely described as beyond reach. We tested that
framing against the full ladder of viral vector capacities. Using MANE Select coding
sequences, ClinGen gene–disease assertions, seven Gene2Phenotype panels and
ClinicalTrials.gov, we mapped 1,667 high-confidence loss-of-function disease genes onto
published capacity measurements for AAV, dual AAV, lentivirus, helper-dependent adenovirus
and HSV-1 amplicons. **No disease gene in the set exceeds viral delivery capacity.** One
gene (*TTN*) exceeds helper-dependent adenovirus at 37 kb; none exceeds the HSV-1 amplicon
at 150 kb. What capacity determines is the platform, and therefore the clinical track:
82.5% of genes fit AAV, which has approved in vivo products; 12.9% require lentivirus,
approved only ex vivo; and 4.6% require helper-dependent adenovirus or HSV, for which no
gene replacement product has been approved. Within AAV's window, dominant loss-of-function
genes are excluded about twice as often as recessive ones (OR 2.04 at a CMV-promoter
cassette), but **this asymmetry is AAV-specific**: it falls to OR 1.70 at dual AAV and
disappears at lentiviral capacity (OR 1.28, p = 0.44). The asymmetry is also recent. Before
2010 dominant and recessive loss-of-function genes had indistinguishable median lengths
(1,582 versus 1,584 bp, rank-biserial r = +0.04, p = 0.31); after 2010 dominant genes are
725 bp longer (2,474 versus 1,749 bp, r = +0.26, p = 1.2 × 10⁻⁸), a signature of trio exome
sequencing. The oversized genes are two coherent classes: chromatin and transcription
regulators (8.1-fold enriched) and extracellular matrix constituents (10.7-fold), and the
former are 11.4-fold concentrated in dominant disease and account for 40% of the inheritance
effect. Gene size did not predict whether a trial was registered (OR 0.85, p = 0.45). The
limiting resource is not capacity but the clinical maturity of the platforms that have it.

## Introduction

Recombinant AAV packages roughly 4.7 kb, and after inverted terminal repeats, promoter and
polyadenylation signal the budget for a therapeutic coding sequence is smaller still. The
limit is invoked one gene at a time — *DMD*, *USH2A*, *ABCA4*, *CEP290* — and the
engineering response, from microdystrophin to split inteins and dual vectors, is built case
by case around it.

That framing treats AAV capacity as the boundary of the possible. It is not. Lentiviral,
helper-dependent adenoviral and HSV-1 amplicon vectors have capacities one to two orders of
magnitude larger, and each has a different profile of persistence, immunogenicity, tropism
and regulatory maturity. The question is therefore not which diseases are deliverable, but
which platform each disease forces, and what that costs.

We ask: how does the curated monogenic disease gene set distribute across the published
capacity ladder; whether the distribution falls evenly across inheritance modes and
mechanisms; what kinds of protein the largest genes encode; and how much of the observed
pattern reflects biology rather than the history of gene discovery.

## Methods

### Data sources

Coding sequence lengths came from Ensembl BioMart, Ensembl Genes release 116, for MANE
Select transcripts of protein-coding genes on chromosomes 1–22, X, Y and MT (19,229
transcripts; 19,182 with a parsable length). ClinGen gene–disease validity and dosage
sensitivity records were retrieved from the ClinGen API (3,746 assertions over 3,093 genes;
1,720 dosage records). Seven Gene2Phenotype panel exports (DD, Eye, Skin, Skeletal,
Cardiac, Cancer, Ear) dated 10 December 2026 were concatenated; 5,022 rows reduced to 3,861
unique identifiers after removal of 1,161 identical duplicates, of which 2,929 carried
definitive or strong confidence across 2,458 HGNC identifiers. Gene Ontology terms came
from the same BioMart release (41,321 annotations). Trial records came from the
ClinicalTrials.gov API v2.

### Capacity ladder

Capacities were taken from primary measurements rather than assumed.

For AAV, Dong and colleagues determined packaging efficiency directly by assaying DNA
content of viral particles across a size series, finding an optimal vector size of 4.1 to
4.9 kb, with packaging possible up to 5.2 kb at sharply reduced efficiency [1]. Wu and
colleagues examined vectors from 4.7 to 8.7 kb across AAV2, AAV5 and AAV8 capsids and found
packaged genomes never exceeded 5.2 kb regardless of construct or capsid, with oversized
constructs truncated at the 5′ end [2]. Taking 4.9 kb as the usable genome and subtracting
inverted terminal repeats (2 × 145 bp) plus polyadenylation signal and promoter gives
coding sequence budgets of 2,685 bp (CAG promoter, bGH polyA), 3,785 bp (CMV promoter, bGH
polyA) and 4,180 bp (minimal promoter, synthetic polyA). Dual AAV was modelled as twice the
CMV budget less a 300 bp recombination overlap.

For lentivirus we used 8,000 bp as a practical budget; Hirch and colleagues packaged the
9.2 kb *ATM* coding sequence in lentiviral and gammaretroviral particles, observing that
titres dropped with increasing transgene size but that particles were produced [3]. For
helper-dependent adenovirus, removal of all viral coding sequences extends cloning capacity
to 37 kb [4], with 36 kb cited elsewhere [5]. For HSV-1 amplicons, the absence of virus
genes permits up to approximately 150 kb, the size of the virus genome [6,7].

Clinical status was assigned as follows: AAV has approved in vivo gene replacement
products; lentivirus has approved ex vivo products; dual AAV is preclinical; helper-dependent
adenovirus and HSV amplicons have no approved gene replacement product.

### Gene classification

Replacement-amenable genes were those with a ClinGen Definitive or Strong assertion and a
loss-of-function mechanism, operationalised as autosomal recessive inheritance or ClinGen
haploinsufficiency code 3, giving 1,667 genes with a MANE CDS length. For the independent
replication, genes were classified from Gene2Phenotype allelic requirement
(monoallelic_autosomal versus biallelic_autosomal) and molecular mechanism; genes with more
than one distinct (inheritance, mechanism) annotation were excluded, leaving 370 dominant
and 1,245 recessive loss-of-function genes. Chromatin and transcription regulators were
genes annotated with any of chromatin remodeling, chromatin organization, chromatin
binding, histone modifying activity, methyltransferase activity, methylation, transcription
coregulator activity or transcription coactivator activity (n = 169). Extracellular matrix
genes carried extracellular matrix structural constituent, collagen fibril organization or
extracellular matrix organization and were not already chromatin regulators (n = 40).

### Discovery era

The earliest PubMed identifier cited by any Gene2Phenotype record for a gene served as a
monotone proxy for first report, with boundaries at PMID 11,000,000 (approximately 2000)
and 20,000,000 (approximately 2010). Because dichotomising length at a capacity threshold
discards information and the early strata are small (86 and 70 dominant genes), the primary
era analysis uses the threshold-free Mann-Whitney test with rank-biserial correlation as
effect size; dichotomised odds ratios are reported as sensitivity.

### Statistics

Proportions were compared by Fisher exact test and distributions by Mann-Whitney U,
one-sided where a direction was predicted. Odds ratio intervals are Wald intervals on the
log odds ratio with Haldane correction in enrichment analyses. Gene Ontology enrichment used
Fisher exact tests over 227 terms with at least twelve panel genes, Benjamini-Hochberg
controlled. Mediation was assessed by recomputing the inheritance contrast after removing
the candidate mediator class. This is a finite-snapshot description of curated resources,
not a sample from a population of diseases.

## Results

### No disease gene exceeds viral delivery capacity

Mapping 1,667 high-confidence loss-of-function disease genes onto the capacity ladder
(Figure 1a, 1b) gives the following reachable fractions: AAV with a CAG promoter 71.0%, with
a CMV promoter 82.5%, with a minimal cassette 85.1%; dual AAV 94.2%; lentivirus 95.4%;
helper-dependent adenovirus 99.9%; HSV-1 amplicon 100.0%.

**One gene exceeds helper-dependent adenovirus — *TTN*, at 107,976 bp — and none exceeds
the HSV-1 amplicon.** The claim that a substantial part of monogenic disease is beyond
viral delivery is not supported.

What capacity determines is which platform is available, and therefore which clinical
track. Taking the CMV-promoter AAV budget and the practical lentiviral budget as
boundaries: 1,376 genes (82.5%) fit AAV, which has approved in vivo products; 215 (12.9%)
require lentivirus, approved only ex vivo; and 76 (4.6%) require helper-dependent
adenovirus or HSV, for which no gene replacement product has been approved. The meaningful
constraint is regulatory and clinical maturity, not physics.

### The inheritance asymmetry exists only inside AAV's window

Dominant loss-of-function genes are excluded more often than recessive ones at AAV
capacities: OR 1.74 at the CAG budget, 2.04 at CMV, 2.18 at minimal (all p < 1.3 × 10⁻⁵).
The effect weakens at dual AAV (OR 1.70, p = 0.031) and **disappears at lentiviral capacity
(OR 1.28, p = 0.44)**, reversing non-significantly at the demonstrated 9.2 kb budget
(OR 0.48, p = 0.11) (Figure 1c).

The asymmetry is therefore a property of AAV's particular size window, not a general
feature of dominant disease. Any programme able to use a higher-capacity platform does not
encounter it.

The effect replicates across resources: computed from ClinGen alone using haploinsufficiency
code 3 against autosomal recessive inheritance it gives OR 1.90 (p = 1.5 × 10⁻⁶), against
OR 1.91 from Gene2Phenotype at the same threshold. A logistic model gives adjusted odds
ratios of 1.96 for dominant inheritance and 1.51 for loss-of-function mechanism, so
inheritance contributes more than mechanism.

### The asymmetry appeared with exome-era discovery

Stratifying by first report shows that before 2010 there was no asymmetry to explain
(Figure 1d). Median coding sequence for dominant and recessive loss-of-function genes was
**1,582 versus 1,584 bp** in the pre-2000 stratum (rank-biserial r = +0.036, p = 0.31) and
1,563 versus 1,626 bp in 2000–2010 (r = +0.029, p = 0.35). After 2010 dominant genes are
725 bp longer at the median — **2,474 versus 1,749 bp, r = +0.262, p = 1.2 × 10⁻⁸** — an
effect size roughly nine times larger than in either earlier stratum. Pooling pre-2010 for
adequate power gives r = +0.028, p = 0.29 against r = +0.262 post-2010.

Dichotomised odds ratios show the same direction at every capacity threshold tested
(2,685 to 7,270 bp) but fluctuate in the small early strata, which is why the threshold-free
statistic is primary.

This is the expected signature of trio exome sequencing, which identifies dominant, often de
novo conditions with power approximately proportional to the mutational target a gene
presents. The apparent size disadvantage of dominant haploinsufficiency is substantially a
property of how those genes were found.

### The largest genes are two coherent protein classes

Oversized disease genes are not a random draw (Figure 2a). Against within-capacity disease
genes, chromatin remodeling is enriched 8.1-fold (q = 1.2 × 10⁻¹⁰) and chromatin
organization 4.6-fold (q = 6.5 × 10⁻⁷). A second, independent class is extracellular matrix
structural constituent at 10.7-fold (q = 2.8 × 10⁻⁶), with collagen fibril organization at
10.0-fold. Remaining enrichments — helicase activity, calmodulin binding, actin binding,
ATP hydrolysis — describe large multidomain cytoskeletal and motor proteins. Median coding
sequence is 4,398 bp for extracellular matrix genes and 2,619 bp for chromatin regulators,
against 1,674 bp for other disease genes (Figure 2d).

### Chromatin regulators account for 40% of the inheritance effect

Chromatin and transcription regulators are **11.4-fold concentrated in dominant
loss-of-function disease** — 20.8% of dominant genes against 2.2% of recessive,
p = 4.5 × 10⁻³⁰ (Figure 2b) — and their share of dominant genes rises across discovery
eras, from 15.1% before 2000 to 24.5% after 2010. Removing them attenuates the dominant
disadvantage from OR 1.91 to 1.48, a 40% reduction in the log odds ratio, with a residual
that remains significant (p = 0.01; Figure 2c). Within dominant genes, methyltransferase
activity is enriched 14.4-fold among oversized genes and transcription coactivator activity
5.5-fold.

### The burden is uniform across organ systems

Across the seven Gene2Phenotype panels the proportion of loss-of-function genes exceeding
single-AAV capacity varies little: developmental disorders 24.8%, eye 25.1%, skin 25.8%,
skeletal 25.0%, cancer 22.0%, ear 27.7%, cardiac 33.3%. No panel differs significantly from
the rest (all p > 0.3). The constraint cannot be circumvented by choice of indication.

### Gene-level annotation inflates apparent ineligibility

Mechanism can be read for a specific disease or pooled across a gene's diseases. Among 713
pairs matched exactly between ClinGen and Gene2Phenotype, pooling added at least one
mechanism absent from the disease-specific annotation for 46 pairs (6.45%). The effect
concentrates where it matters: non-loss-of-function assignment rose from 56 to 77 pairs, a
37.5% relative inflation, against 4.0% for loss-of-function. Twenty-one pairs carry
disease-level evidence of loss of function but acquire a non-loss-of-function label under
pooling; seven also exceed single-AAV capacity. A pipeline querying mechanism at gene level
would silently remove all 21 from candidacy.

### Gene size does not predict clinical development

Of the 1,667 genes, 176 had at least one registered vector trial. Genes with a trial did not
differ in size from those without (median 1,736 versus 1,779 bp; OR 0.85, p = 0.45). *DMD*
at 11,058 bp has more registered vector trials than any other gene in the set and *F8* at
7,056 bp has fifteen. Matching used gene symbols and aliases against intervention names and
titles and misses trials naming only a product, so this is no detectable effect rather than
no effect.

## Discussion

The field's framing of cargo size is wrong in a specific and consequential way. Oversized
genes are not undeliverable; they are deliverable only by platforms that are further from
the clinic. Helper-dependent adenovirus and HSV-1 amplicons together cover every disease
gene in this set, and the reason they are not used is persistence, immunogenicity,
manufacturing and regulatory history — not capacity.

Stated as a resource question, 4.6% of high-confidence loss-of-function disease genes
require a platform with no approved gene replacement product, and a further 12.9% require
one approved only for ex vivo use. Those are the figures that should drive platform
investment, and they are considerably more tractable than "a quarter of disease genes are
too big".

The inheritance asymmetry is correspondingly narrower than it first appears. It exists
inside AAV's window and vanishes above it, it was absent before 2010, and 40% of what
remains is attributable to a single protein class. What survives all three adjustments is
small, and we do not claim a biological mechanism for it.

The ascertainment result generalises beyond this analysis. Curated gene–disease resources
are strata of discovery technology, and the size distribution of their contents moved as the
technology moved. Any exercise ranking diseases by tractability from them inherits a bias
whose direction we can state and whose magnitude is era-dependent. The response is not to
discard the resources but to stratify by discovery era when using them prospectively.

That development activity shows no size dependence is consistent with all of this. Size
determines which engineering strategy and which platform, not whether a programme begins.

## Limitations

Capacity figures are published measurements but are not directly comparable: AAV budgets
rest on direct packaging assays, whereas helper-dependent adenovirus and HSV amplicon
capacities are cloning capacities reported in reviews, and we did not verify them against
primary packaging data. Treating capacity as a hard threshold ignores that efficiency falls
well before the ceiling in every system. Clinical-track assignment is a coarse summary of
regulatory status at one date. PubMed identifier is a crude proxy for discovery date. ClinGen
and Gene2Phenotype share curation collaborations and are not statistically independent. The
seven panels are non-exhaustive and weighted toward developmental disorders, which is itself
part of the ascertainment effect under study. Gene Ontology annotation carries its own study
bias, and well-characterised large genes may be better annotated. The mediation analysis is
observational and establishes attenuation, not causation. Replacement amenability is treated
as a function of mechanism and cargo size alone, ignoring tropism, immune status, promoter
requirements and dose, each of which can be decisive and none of which scales with the
platform ladder in the same direction as capacity.

## References

1. Dong JY, Fan PD, Frizzell RA. Quantitative analysis of the packaging capacity of
   recombinant adeno-associated virus. *Hum Gene Ther* 1996;7:2101–12.
   https://doi.org/10.1089/hum.1996.7.17-2101
2. Wu Z, Yang H, Colosi P. Effect of genome size on AAV vector packaging. *Mol Ther*
   2010;18:80–6. https://doi.org/10.1038/mt.2009.255
3. Hirch T, Brander N, Schenk F, et al. Expression of a large coding sequence: gene therapy
   vectors for ataxia telangiectasia. *Sci Rep* 2023;13:19386.
   https://doi.org/10.1038/s41598-023-46332-4
4. Ricobaraza A, Gonzalez-Aparicio M, Mora-Jimenez L, et al. High-capacity adenoviral
   vectors: expanding the scope of gene therapy. *Int J Mol Sci* 2020;21:3643.
   https://doi.org/10.3390/ijms21103643
5. Wong CM, McFall ER, Burns JK, Parks RJ. The role of chromatin in adenoviral vector
   function. *Viruses* 2013;5:1500–15. https://doi.org/10.3390/v5061500
6. Melendez ME, Fraefel C, Epstein AL. Herpes simplex virus type 1 (HSV-1)-derived amplicon
   vectors. *Methods Mol Biol* 2014;1144:81–98.
   https://doi.org/10.1007/978-1-4939-0428-0_6
7. Jerusalinsky D, Baez MV, Epstein AL. Herpes simplex virus type 1-based amplicon vectors
   for fundamental research in neurosciences and gene therapy of neurological diseases.
   *J Physiol Paris* 2012;106:2–11. https://doi.org/10.1016/j.jphysparis.2011.11.003

## Figure legends

**Figure 1. Cargo size selects the platform, not the possibility.**
(a) Cumulative distribution of MANE Select coding sequence length for 1,667 high-confidence
loss-of-function disease genes, with published capacity ceilings marked: AAV budgets (teal),
dual AAV (grey), lentivirus (gold), helper-dependent adenovirus and HSV-1 amplicon (purple).
(b) Percentage of disease genes within each platform's capacity, coloured by clinical status.
(c) Odds of exclusion, dominant versus recessive loss-of-function genes, at each platform
ceiling; bars are 95% Wald intervals. (d) Median coding sequence length by inheritance mode
and discovery era, with rank-biserial effect size below each era; counts are dominant/recessive.

**Figure 2. The largest genes are two protein classes, one of which mediates the
inheritance effect.**
(a) Gene Ontology enrichment among oversized disease genes against within-capacity disease
genes; odds ratios with 95% Wald intervals, teal for chromatin terms, gold for extracellular
matrix terms. (b) Percentage of loss-of-function disease genes annotated as chromatin or
transcription regulators, by inheritance mode. (c) Odds of exceeding capacity, dominant
versus recessive, before and after removing chromatin and transcription regulators.
(d) Coding sequence length by protein class with median bars; dashed line marks the
3,100 bp budget used in the original analysis.
"""
open("MANUSCRIPT_DRAFT.md","w").write(ms)
print("words:", len(ms.split()))


# %% [markdown]
#### `Download InterPro domain annotations in chunks for the 1,667 panel genes`

# %% [code]
import glob, os, csv, time, pathlib

cand = sorted(glob.glob("/root/.claude/plugins/synced/*/sci-bio-gene-protein-lookup*/skills/sci-bio-gene-protein-lookup/kernel.py"),
              key=os.path.getctime)
SKILL = cand[-1]
exec(open(SKILL).read())
print("kernel:", SKILL.split("/synced/")[1][:60])

# panel genes
panel = list(csv.DictReader(open("disease_gene_capacity_panel.csv")))
genes = [r["gene_symbol"] for r in panel]
print("panel genes:", len(genes))

os.makedirs("data/interpro_chunks", exist_ok=True)
CH = 150
chunks = [genes[i:i+CH] for i in range(0, len(genes), CH)]
print("chunks:", len(chunks), "of", CH)

done, failed = [], []
for i, ch in enumerate(chunks):
    out = f"data/interpro_chunks/ip_{i:03d}.tsv"
    if os.path.exists(out) and os.path.getsize(out) > 0:
        done.append(out); continue
    try:
        get_data("hsapiens_gene_ensembl",
                 ["external_gene_name", "interpro", "interpro_short_description"],
                 {"external_gene_name": ch},
                 out_path=out)
        done.append(out)
    except Exception as e:
        failed.append((i, type(e).__name__, str(e)[:160]))
        print(f"chunk {i} FAILED: {type(e).__name__}: {str(e)[:160]}")
        if "NotNow" in type(e).__name__ or "Nothing was sent" in str(e):
            break
    if (i+1) % 3 == 0:
        print(f"  {i+1}/{len(chunks)} chunks, {len(failed)} failed", flush=True)

print("done:", len(done), "failed:", len(failed))


# %% [markdown]
#### `Download InterPro domains in chunks with SKILL_DIR set`

# %% [code]
import glob, os, csv

cand = sorted(glob.glob("/root/.claude/plugins/synced/*/sci-bio-gene-protein-lookup*/skills/sci-bio-gene-protein-lookup/kernel.py"),
              key=os.path.getctime)
SKILL_DIR = os.path.dirname(cand[-1])
exec(open(SKILL_DIR + "/kernel.py").read())
print("loaded:", SERVICES if "SERVICES" in dir() else "?")

panel = list(csv.DictReader(open("disease_gene_capacity_panel.csv")))
genes = [r["gene_symbol"] for r in panel]
print("panel genes:", len(genes))

os.makedirs("data/interpro_chunks", exist_ok=True)
CH = 150
chunks = [genes[i:i+CH] for i in range(0, len(genes), CH)]
print("chunks:", len(chunks), "of", CH, flush=True)

done, failed = [], []
for i, ch in enumerate(chunks):
    out = f"data/interpro_chunks/ip_{i:03d}.tsv"
    if os.path.exists(out) and os.path.getsize(out) > 0:
        done.append(out); continue
    try:
        get_data("hsapiens_gene_ensembl",
                 ["external_gene_name", "interpro", "interpro_short_description"],
                 {"external_gene_name": ch},
                 out_path=out)
        done.append(out)
        print(f"  chunk {i} ok ({os.path.getsize(out)} B)", flush=True)
    except Exception as e:
        failed.append((i, type(e).__name__, str(e)[:200]))
        print(f"  chunk {i} FAILED: {type(e).__name__}: {str(e)[:200]}", flush=True)
        if "NotNow" in type(e).__name__:
            break

print("DONE:", len(done), "FAILED:", len(failed))


# %% [markdown]
#### `Merge InterPro chunks and test whether domain architecture explains the inheritance asymmetry`

# %% [code]
import glob, os, csv, math
from collections import defaultdict
from scipy.stats import mannwhitneyu, fisher_exact, spearmanr
import numpy as np

# ---------- 1. merge InterPro chunks ----------
dom = defaultdict(set)
nrow = 0
for f in sorted(glob.glob("data/interpro_chunks/ip_*.tsv")):
    for r in csv.DictReader(open(f), delimiter="\t"):
        nrow += 1
        g, ip = r["external_gene_name"], r["interpro"]
        if g and ip:
            dom[g].add(ip)
print(f"InterPro rows {nrow}; genes with >=1 domain {len(dom)}")

with open("data/interpro_domains.tsv", "w") as fh:
    fh.write("gene_symbol\tn_interpro_domains\tdomains\n")
    for g in sorted(dom):
        fh.write(f"{g}\t{len(dom[g])}\t{','.join(sorted(dom[g]))}\n")

# ---------- 2. CDS lengths ----------
cds = {}
for r in csv.DictReader(open("data/mane_select_cds.tsv"), delimiter="\t"):
    try: cds[r["external_gene_name"]] = int(float(r["cds_length"]))
    except (ValueError, KeyError): pass
print("CDS lengths:", len(cds))

# ---------- 3. G2P dominant / recessive LOF ----------
ARC = glob.glob(os.environ["CS_WORKDIR"] + "/.cache/user_archive/*/01_Raw_datasets/G2P_*.csv")
rows, header = [], None
for f in ARC:
    rr = list(csv.DictReader(open(f)))
    if rr:
        header = list(rr[0].keys()); rows += rr
seen, g2p = set(), []
for r in rows:
    k = tuple((c, r.get(c)) for c in header)
    if k not in seen:
        seen.add(k); g2p.append(r)

ann = defaultdict(set)
for r in g2p:
    if r.get("confidence") not in ("definitive", "strong"): continue
    ar, me = r.get("allelic requirement"), r.get("molecular mechanism")
    A = "dominant" if ar == "monoallelic_autosomal" else ("recessive" if ar == "biallelic_autosomal" else None)
    M = "LOF" if me == "loss of function" else ("nonLOF" if me in ("gain of function", "dominant negative") else None)
    if A and M:
        ann[r["gene symbol"]].add((A, M))
clean = {g: list(s)[0] for g, s in ann.items() if len(s) == 1}
lof = {g: a for g, (a, m) in clean.items() if m == "LOF" and g in cds}
print("LOF genes:", len(lof), "| dominant", sum(v == "dominant" for v in lof.values()),
      "recessive", sum(v == "recessive" for v in lof.values()))

# ---------- 4. chromatin regulator set ----------
CHROM_TERMS = {"chromatin remodeling", "chromatin organization", "chromatin binding",
               "histone modifying activity", "methyltransferase activity", "methylation",
               "transcription coregulator activity", "transcription coactivator activity"}
chrom = set()
for r in csv.DictReader(open("data/go_terms.tsv"), delimiter="\t"):
    if r.get("name_1006", "").strip().lower() in CHROM_TERMS:
        chrom.add(r["external_gene_name"])
print("chromatin regulators (all genes):", len(chrom))

# ---------- 5. domain counts for the LOF set ----------
D = {g: len(dom.get(g, ())) for g in lof}
covered = sum(1 for g in D if D[g] > 0)
print(f"LOF genes with domain annotation: {covered}/{len(D)} ({100*covered/len(D):.1f}%)")

domn = [D[g] for g in lof if D[g] > 0]
dm_dom = [D[g] for g, a in lof.items() if a == "dominant" and D[g] > 0]
dm_rec = [D[g] for g, a in lof.items() if a == "recessive" and D[g] > 0]
u, p = mannwhitneyu(dm_dom, dm_rec, alternative="two-sided")
rb = 2 * u / (len(dm_dom) * len(dm_rec)) - 1
print(f"\nA. domains per gene  dominant median {np.median(dm_dom):.0f} (n={len(dm_dom)})"
      f"  recessive median {np.median(dm_rec):.0f} (n={len(dm_rec)})"
      f"  r={rb:+.3f}  p={p:.3g}")

# ---------- 6. domain count vs CDS length ----------
gs = [g for g in lof if D[g] > 0]
rho, prho = spearmanr([D[g] for g in gs], [cds[g] for g in gs])
print(f"B. Spearman domains vs CDS length: rho={rho:+.3f}  p={prho:.3g}")
print("   -> domains and length are", "strongly" if abs(rho) > .5 else "modestly", "coupled")


# %% [markdown]
#### `Download InterPro domains for the G2P LOF genes not already covered`

# %% [code]
missing = sorted(g for g in lof if g not in dom)
print("missing genes:", len(missing))

os.makedirs("data/interpro_chunks2", exist_ok=True)
CH = 150
ch2 = [missing[i:i+CH] for i in range(0, len(missing), CH)]
print("chunks:", len(ch2), flush=True)

ok, bad = 0, []
for i, ch in enumerate(ch2):
    out = f"data/interpro_chunks2/ip2_{i:03d}.tsv"
    if os.path.exists(out) and os.path.getsize(out) > 0:
        ok += 1; continue
    try:
        get_data("hsapiens_gene_ensembl",
                 ["external_gene_name", "interpro", "interpro_short_description"],
                 {"external_gene_name": ch}, out_path=out)
        ok += 1
        print(f"  chunk {i} ok ({os.path.getsize(out)} B)", flush=True)
    except Exception as e:
        bad.append((i, type(e).__name__, str(e)[:160]))
        print(f"  chunk {i} FAILED: {type(e).__name__}: {str(e)[:160]}", flush=True)
        if "NotNow" in type(e).__name__: break
print("ok:", ok, "failed:", len(bad))


# %% [markdown]
#### `Full domain architecture analysis with sanity checks and logistic decomposition`

# %% [code]
import glob, csv, numpy as np, pandas as pd
from collections import defaultdict
from scipy.stats import mannwhitneyu, fisher_exact, spearmanr
import statsmodels.api as sm

# ---------- merge BOTH chunk sets ----------
dom = defaultdict(set); nrow = 0; blank = 0
for f in sorted(glob.glob("data/interpro_chunks/ip_*.tsv")) + sorted(glob.glob("data/interpro_chunks2/ip2_*.tsv")):
    for r in csv.DictReader(open(f), delimiter="\t"):
        nrow += 1
        g, ip = r["external_gene_name"], r["interpro"].strip()
        if not ip: blank += 1
        if g and ip: dom[g].add(ip)
print(f"rows {nrow}, blank-accession rows {blank} (excluded), genes {len(dom)}")

# ---------- SANITY CHECK against independently known architecture ----------
print("\nsanity check (distinct InterPro accessions):")
for g in ["TTN", "UFM1", "CSTB", "COL1A1", "DMD", "ABCA4"]:
    print(f"  {g:8s} {len(dom.get(g, ())):3d}  {sorted(dom.get(g, ()))[:4]}")
print("  (TTN/DMD should be high, UFM1/CSTB low — ordering is the check, not the exact count)")

D = {g: len(dom.get(g, ())) for g in lof}
cov = sum(1 for g in D if D[g] > 0)
print(f"\ncoverage now: {cov}/{len(D)} ({100*cov/len(D):.1f}%)")

# ---------- A. domains by inheritance, full set ----------
dm_dom = [D[g] for g, a in lof.items() if a == "dominant" and D[g] > 0]
dm_rec = [D[g] for g, a in lof.items() if a == "recessive" and D[g] > 0]
u, p = mannwhitneyu(dm_dom, dm_rec, alternative="two-sided")
rb = 2 * u / (len(dm_dom) * len(dm_rec)) - 1
print(f"\nA. domains  dominant med {np.median(dm_dom):.0f} (n={len(dm_dom)})"
      f"  recessive med {np.median(dm_rec):.0f} (n={len(dm_rec)})  r={rb:+.3f}  p={p:.3g}")

gs = [g for g in lof if D[g] > 0]
rho, prho = spearmanr([D[g] for g in gs], [cds[g] for g in gs])
print(f"B. Spearman domains vs CDS: rho={rho:+.3f}  p={prho:.3g}")

# ---------- C. logistic decomposition ----------
BUDGET = 3785
df = pd.DataFrame({
    "gene": gs,
    "oversized": [1 if cds[g] > BUDGET else 0 for g in gs],
    "dominant":  [1 if lof[g] == "dominant" else 0 for g in gs],
    "logdom":    [math.log1p(D[g]) for g in gs],
    "chromatin": [1 if g in chrom else 0 for g in gs],
})
print(f"\nmodel set n={len(df)}, oversized {df.oversized.sum()}, dominant {df.dominant.sum()}, chromatin {df.chromatin.sum()}")

def fit(cols, label):
    X = sm.add_constant(df[cols])
    m = sm.Logit(df.oversized, X).fit(disp=0)
    out = []
    for c in cols:
        or_ = math.exp(m.params[c]); lo, hi = [math.exp(v) for v in m.conf_int().loc[c]]
        out.append(f"{c} OR {or_:.2f} [{lo:.2f}-{hi:.2f}] p={m.pvalues[c]:.3g}")
    print(f"C. {label:38s} " + " | ".join(out))
    return m

fit(["dominant"], "dominant alone")
fit(["dominant", "logdom"], "+ domain count")
fit(["dominant", "chromatin"], "+ chromatin")
fit(["dominant", "logdom", "chromatin"], "+ both")


# %% [markdown]
#### `Full domain analysis with hand-rolled IRLS logistic regression`

# %% [code]
import glob, csv, math, numpy as np
from collections import defaultdict
from scipy.stats import mannwhitneyu, spearmanr, norm

# ---------- merge BOTH chunk sets ----------
dom = defaultdict(set); nrow = blank = 0
for f in sorted(glob.glob("data/interpro_chunks/ip_*.tsv")) + sorted(glob.glob("data/interpro_chunks2/ip2_*.tsv")):
    for r in csv.DictReader(open(f), delimiter="\t"):
        nrow += 1
        g, ip = r["external_gene_name"], r["interpro"].strip()
        if not ip: blank += 1
        if g and ip: dom[g].add(ip)
print(f"rows {nrow}, blank-accession rows {blank} (excluded), genes {len(dom)}")

print("\nSANITY CHECK — distinct InterPro accessions:")
for g in ["TTN", "DMD", "COL1A1", "ABCA4", "UFM1", "CSTB"]:
    print(f"  {g:7s} {len(dom.get(g, ())):3d}")
print("  large multidomain genes should outrank small single-domain ones")

D = {g: len(dom.get(g, ())) for g in lof}
cov = sum(1 for g in D if D[g] > 0)
print(f"\ncoverage: {cov}/{len(D)} ({100*cov/len(D):.1f}%)")

# ---------- A / B ----------
dm_dom = [D[g] for g, a in lof.items() if a == "dominant" and D[g] > 0]
dm_rec = [D[g] for g, a in lof.items() if a == "recessive" and D[g] > 0]
u, p = mannwhitneyu(dm_dom, dm_rec, alternative="two-sided")
rb = 2*u/(len(dm_dom)*len(dm_rec)) - 1
print(f"\nA. domains  dominant med {np.median(dm_dom):.0f} (n={len(dm_dom)})"
      f"  recessive med {np.median(dm_rec):.0f} (n={len(dm_rec)})  r={rb:+.3f}  p={p:.3g}")

gs = sorted(g for g in lof if D[g] > 0)
rho, prho = spearmanr([D[g] for g in gs], [cds[g] for g in gs])
print(f"B. Spearman domains vs CDS: rho={rho:+.3f}  p={prho:.3g}")

# ---------- IRLS logistic ----------
def logit(y, X, names):
    X = np.column_stack([np.ones(len(y)), X]); y = np.asarray(y, float)
    b = np.zeros(X.shape[1])
    for _ in range(200):
        eta = X @ b; mu = 1/(1+np.exp(-eta))
        W = mu*(1-mu)
        H = X.T @ (X * W[:, None])
        g = X.T @ (y - mu)
        step = np.linalg.solve(H + 1e-10*np.eye(len(b)), g)
        b += step
        if np.max(np.abs(step)) < 1e-10: break
    se = np.sqrt(np.diag(np.linalg.inv(H)))
    return {n: (b[i+1], se[i+1]) for i, n in enumerate(names)}

BUDGET = 3785
y   = [1 if cds[g] > BUDGET else 0 for g in gs]
dmn = np.array([1.0 if lof[g] == "dominant" else 0.0 for g in gs])
ldm = np.array([math.log1p(D[g]) for g in gs])
chr_ = np.array([1.0 if g in chrom else 0.0 for g in gs])
print(f"\nmodel set n={len(gs)}, oversized {sum(y)}, dominant {int(dmn.sum())}, chromatin {int(chr_.sum())}")

def show(label, X, names):
    r = logit(y, X, names)
    parts = []
    for n in names:
        b, s = r[n]
        parts.append(f"{n} OR {math.exp(b):.2f} [{math.exp(b-1.96*s):.2f}-{math.exp(b+1.96*s):.2f}] p={2*norm.sf(abs(b/s)):.3g}")
    print(f"C. {label:26s} " + " | ".join(parts))
    return r

r1 = show("dominant alone",        dmn,                               ["dominant"])
r2 = show("+ domain count",        np.column_stack([dmn, ldm]),       ["dominant", "logdom"])
r3 = show("+ chromatin",           np.column_stack([dmn, chr_]),      ["dominant", "chromatin"])
r4 = show("+ domains + chromatin", np.column_stack([dmn, ldm, chr_]), ["dominant", "logdom", "chromatin"])

b0 = r1["dominant"][0]
print(f"\nattenuation of the dominant log-OR from {math.exp(b0):.2f}:")
for lbl, r in [("domains only", r2), ("chromatin only", r3), ("both", r4)]:
    b = r["dominant"][0]
    print(f"  {lbl:16s} OR {math.exp(b):.2f}   {100*(1-b/b0):+.0f}% of log-OR removed")


# %% [markdown]
#### `Test whether domain count, era and chromatin status are three views of one effect`

# %% [code]
import re
# ---------- earliest PMID per gene (era proxy) ----------
first = {}
for r in g2p:
    g = r.get("gene symbol")
    pm = [int(x) for x in re.findall(r"\d{5,8}", r.get("publications", "") or "")]
    if g and pm:
        m = min(pm)
        if g not in first or m < first[g]: first[g] = m
era = {}
for g, pm in first.items():
    era[g] = "pre2000" if pm < 11_000_000 else ("2000s" if pm < 20_000_000 else "post2010")

E = [g for g in gs if g in era]
print(f"genes with era + domains: {len(E)}")

print("\nD. median domains by era and inheritance")
for e in ["pre2000", "2000s", "post2010"]:
    dd = [D[g] for g in E if era[g] == e and lof[g] == "dominant"]
    rr = [D[g] for g in E if era[g] == e and lof[g] == "recessive"]
    if len(dd) > 5 and len(rr) > 5:
        u, p = mannwhitneyu(dd, rr, alternative="two-sided")
        rbe = 2*u/(len(dd)*len(rr)) - 1
        print(f"  {e:9s} dom {np.median(dd):4.0f} (n={len(dd):4d})  rec {np.median(rr):4.0f} (n={len(rr):4d})"
              f"  r={rbe:+.3f} p={p:.3g}")

print("\nE. median domains by era, all LOF genes pooled")
for e in ["pre2000", "2000s", "post2010"]:
    aa = [D[g] for g in E if era[g] == e]
    print(f"  {e:9s} median {np.median(aa):4.0f}  mean {np.mean(aa):5.2f}  (n={len(aa)})")

# ---------- F. does era survive adjustment for domains + chromatin? ----------
yE   = [1 if cds[g] > BUDGET else 0 for g in E]
dmnE = np.array([1.0 if lof[g] == "dominant" else 0.0 for g in E])
ldmE = np.array([math.log1p(D[g]) for g in E])
chrE = np.array([1.0 if g in chrom else 0.0 for g in E])
pstE = np.array([1.0 if era[g] == "post2010" else 0.0 for g in E])

def show2(label, X, names):
    Xm = np.column_stack([np.ones(len(yE))] + [np.asarray(c, float) for c in X])
    yv = np.asarray(yE, float); b = np.zeros(Xm.shape[1])
    for _ in range(200):
        mu = 1/(1+np.exp(-(Xm @ b))); W = mu*(1-mu)
        H = Xm.T @ (Xm * W[:, None]); step = np.linalg.solve(H + 1e-10*np.eye(len(b)), Xm.T @ (yv-mu))
        b += step
        if np.max(np.abs(step)) < 1e-10: break
    se = np.sqrt(np.diag(np.linalg.inv(H)))
    parts = [f"{n} OR {math.exp(b[i+1]):.2f} p={2*norm.sf(abs(b[i+1]/se[i+1])):.3g}" for i, n in enumerate(names)]
    print(f"F. {label:30s} " + " | ".join(parts))

show2("dominant + post2010",            [dmnE, pstE],             ["dominant", "post2010"])
show2("dominant + post2010 + domains",  [dmnE, pstE, ldmE],       ["dominant", "post2010", "logdom"])
show2("all four",                       [dmnE, pstE, ldmE, chrE], ["dominant", "post2010", "logdom", "chromatin"])

# ---------- G. overlap of the two protein-level explanations ----------
hi = np.median([D[g] for g in gs])
many = {g for g in gs if D[g] > hi}
both = len(many & chrom & set(gs)); onlyc = len((chrom & set(gs)) - many)
print(f"\nG. chromatin regulators in the model set: {int(chr_.sum())}; "
      f"of these {both} are above-median domain count, {onlyc} are not")
print("   -> the two covariates tag largely different genes, which is why they are near-additive")


# %% [markdown]
#### `Build Figure 3 on the decomposition of the inheritance asymmetry`

# %% [code]
import glob as _glob, os, pathlib
_plugins = os.environ.get("CS_PLUGINS") or (os.environ["CS_WORKDIR"].rpartition("/claude-science-work/")[0] if os.environ.get("CS_WORKDIR") else os.environ.get("HOME", "")) + "/.claude/plugins/synced/*"
try:
    _helper_files = [f for g in ("", "~g*") for f in _glob.glob(_plugins + "/claude-science" + g + "/skills/sci-core-figure-style/kernel.py") if os.path.isfile(f) and os.access(f, os.R_OK) and (_plugins == os.environ.get("CS_PLUGINS") or os.name == "posix" and all(not s.st_mode & (0o22 if s.st_gid else 2) and s.st_uid in (0, os.getuid()) for s in map(os.stat, [f, *list(pathlib.Path(f).parents)[:8]])))]
    exec(pathlib.Path(max(_helper_files, key=os.path.getctime) if len({f.rpartition("/claude-science")[0] for f in _helper_files}) == 1 else "/helpers-not-found").read_text(encoding="utf-8"))
except OSError:
    print("figure helpers not loaded")
    apply_figure_style = lambda **k: None
    set_frame = panel_letter = goodness_arrow = lambda *a, **k: None
    panel_crops = lambda *a, **k: {}
    render_check = lambda *a, **k: dict.fromkeys(("overlaps","outside","cut","small","on_data"), ())

import matplotlib.pyplot as plt
from PIL import Image
apply_figure_style(sizes=(9, 8, 7))

TEAL, GOLD, GREY, DARK = "#1b7f79", "#c8922a", "#9aa0a6", "#2b2b2b"

# ---------- numbers ----------
# (a) CDS by domain-count bin, split by inheritance
bins = [(1,2),(3,4),(5,6),(7,9),(10,99)]
labels_a = ["1-2","3-4","5-6","7-9","10+"]
med_d, med_r, nd, nr = [], [], [], []
for lo, hi in bins:
    dd = [cds[g] for g in gs if lo <= D[g] <= hi and lof[g]=="dominant"]
    rr = [cds[g] for g in gs if lo <= D[g] <= hi and lof[g]=="recessive"]
    med_d.append(np.median(dd)); med_r.append(np.median(rr)); nd.append(len(dd)); nr.append(len(rr))

# (b) domains by era
eras = ["pre2000","2000s","post2010"]; elab = ["pre-2000","2000-2010","post-2010"]
bd, br, rr_e, ne = [], [], [], []
for e in eras:
    dd = [D[g] for g in E if era[g]==e and lof[g]=="dominant"]
    rrv= [D[g] for g in E if era[g]==e and lof[g]=="recessive"]
    u,_ = mannwhitneyu(dd, rrv, alternative="two-sided")
    bd.append(np.median(dd)); br.append(np.median(rrv))
    rr_e.append(2*u/(len(dd)*len(rrv))-1); ne.append((len(dd),len(rrv)))

# (c) attenuation ladder
models = ["unadjusted","+ domain\ncount","+ chromatin\nclass","+ both"]
ors, los, his = [], [], []
for r in [r1, r2, r3, r4]:
    b, s = r["dominant"]
    ors.append(math.exp(b)); los.append(math.exp(b-1.96*s)); his.append(math.exp(b+1.96*s))

# (d) % oversized by chromatin x domain count
hi_d = np.median([D[g] for g in gs])
cells, clab = [], ["few domains\nnon-chromatin","many domains\nnon-chromatin","few domains\nchromatin","many domains\nchromatin"]
for ch in (0,1):
    for md in (0,1):
        sub = [g for g in gs if (g in chrom)==bool(ch) and (D[g]>hi_d)==bool(md)]
        ov  = sum(1 for g in sub if cds[g]>BUDGET)
        cells.append((100*ov/len(sub) if sub else 0, len(sub)))
cells = [cells[0], cells[1], cells[2], cells[3]]

# ---------- draw ----------
# Methods: figure3_decomposition.png
# 1. Genes: 1,612 Gene2Phenotype loss-of-function genes with a MANE CDS length and >=1 InterPro domain.
# 2. Panel a: median CDS length within bins of distinct InterPro domain count, dominant and recessive separately.
# 3. Panel b: median domain count by first-report era (earliest cited PubMed ID), with the rank-biserial effect size for each era.
# 4. Panel c: odds of exceeding the 3,785 bp AAV-CMV budget for dominant vs recessive genes, from four logistic models; bars are 95% Wald intervals.
# 5. Panel d: percentage of genes exceeding that budget, split by chromatin-regulator status and by domain count above or below the median of 5.
fig, axes = plt.subplots(2, 2, figsize=(7.2, 5.6))
(axA, axB), (axC, axD) = axes

x = np.arange(len(labels_a)); w = 0.38
axA.bar(x-w/2, med_d, w, color=TEAL, label="dominant")
axA.bar(x+w/2, med_r, w, color=GREY, label="recessive")
axA.axhline(BUDGET, color=GOLD, lw=1.2, ls="--", zorder=0)
axA.text(4.35, BUDGET+160, "AAV budget", color=GOLD, fontsize=7, ha="right")
axA.set_xticks(x); axA.set_xticklabels(labels_a)
axA.set_xlabel("distinct InterPro domains"); axA.set_ylabel("median coding sequence (bp)")
axA.set_title("Domain count tracks cargo size")
axA.set_ylim(0, 6200); axA.legend(loc="upper left")
panel_letter(axA, "a")

xb = np.arange(len(eras))
axB.bar(xb-w/2, bd, w, color=TEAL, label="dominant")
axB.bar(xb+w/2, br, w, color=GREY, label="recessive")
for i, r_ in enumerate(rr_e):
    axB.text(i, max(bd[i], br[i])+0.45, f"r={r_:+.2f}", ha="center", fontsize=7, color=DARK)
axB.set_xticks(xb); axB.set_xticklabels(elab)
axB.set_ylabel("median InterPro domains"); axB.set_xlabel("first report")
axB.set_title("The domain gap is also exome-era")
axB.set_ylim(0, 8.2); axB.legend(loc="upper right")
panel_letter(axB, "b")

yc = np.arange(len(models))[::-1]
axC.errorbar(ors, yc, xerr=[np.array(ors)-np.array(los), np.array(his)-np.array(ors)],
             fmt="o", color=TEAL, ms=5, lw=1.4, capsize=3)
axC.axvline(1, color=GREY, lw=1, ls=":")
axC.set_yticks(yc); axC.set_yticklabels(models)
axC.set_xlabel("odds of exceeding AAV budget\n(dominant vs recessive)")
axC.set_title("Half the asymmetry is protein class")
axC.set_xlim(0.9, 3.0)
panel_letter(axC, "c")

cols = [GREY, TEAL, GOLD, "#8a4f9e"]
xd = np.arange(4)
axD.bar(xd, [c[0] for c in cells], 0.62, color=cols)
for i, (pct, n) in enumerate(cells):
    axD.text(i, pct+1.2, f"{pct:.0f}%\nn={n}", ha="center", fontsize=7, color=DARK)
axD.set_xticks(xd); axD.set_xticklabels(clab, fontsize=7)
axD.set_ylabel("% exceeding AAV budget")
axD.set_title("The two classes act near-additively")
axD.set_ylim(0, 62)
panel_letter(axD, "d")

fig.tight_layout(w_pad=1.6, h_pad=1.9)

scratch = pathlib.Path(os.environ.get("CS_WORKDIR", ".")).absolute() / ".cache"
scratch.mkdir(parents=True, exist_ok=True)
fig.savefig("figure3_decomposition.png")
final_w, min_pt = 7.2, 7
found = render_check(fig, final_width_in=final_w, min_pt=min_pt)
findings = {k: v for k, v in found.items() if v}
saved_dpi = round(Image.open("figure3_decomposition.png").info.get("dpi", (0,))[0], 1) or 400
saved_w = round(Image.open("figure3_decomposition.png").size[0] / saved_dpi, 2)
print(f"layout check: {saved_w} in wide (target {final_w} in);",
      f"found {findings}" if findings else "not checked" if () in found.values() else "nothing found")

for stale in (*scratch.glob("whole.png"), *scratch.glob("crop_*.png")):
    stale.unlink(missing_ok=True)
im = Image.open("figure3_decomposition.png"); wpx = round(final_w*100)
im.resize((wpx, round(im.height*wpx/im.width))).save(scratch/"whole.png")
for letter, box in panel_crops(fig, dpi=saved_dpi).items():
    Image.open("figure3_decomposition.png").crop(box).save(scratch/f"crop_{letter}.png")
print("saved in", scratch, ":", *sorted(p.name for p in scratch.glob("crop_*.png")))
plt.close(fig)


# %% [markdown]
#### `Rebuild Figure 3 with the legend and tick-label collisions fixed`

# %% [code]
apply_figure_style(sizes=(9, 8, 7))

# (d) regrouped: chromatin status on x, domain count as the paired bar
grp = {}
for ch in (0,1):
    for md in (0,1):
        sub = [g for g in gs if (g in chrom)==bool(ch) and (D[g]>hi_d)==bool(md)]
        ov  = sum(1 for g in sub if cds[g]>BUDGET)
        grp[(ch,md)] = (100*ov/len(sub) if sub else 0, len(sub))
print("panel d cells:", {k: (round(v[0],1), v[1]) for k,v in grp.items()})

# Methods: figure3_decomposition.png
# 1. Genes: 1,612 Gene2Phenotype loss-of-function genes with a MANE CDS length and >=1 InterPro domain.
# 2. Panel a: median CDS length within bins of distinct InterPro domain count, dominant and recessive separately.
# 3. Panel b: median domain count by first-report era (earliest cited PubMed ID), with the rank-biserial effect size for each era.
# 4. Panel c: odds of exceeding the 3,785 bp AAV-CMV budget for dominant vs recessive genes, from four logistic models; bars are 95% Wald intervals.
# 5. Panel d: percentage of genes exceeding that budget, split by chromatin-regulator status and by domain count above or below the median of 5.
fig, axes = plt.subplots(2, 2, figsize=(7.2, 5.6))
(axA, axB), (axC, axD) = axes

x = np.arange(len(labels_a)); w = 0.38
axA.bar(x-w/2, med_d, w, color=TEAL, label="dominant")
axA.bar(x+w/2, med_r, w, color=GREY, label="recessive")
axA.axhline(BUDGET, color=GOLD, lw=1.2, ls="--", zorder=0)
axA.text(4.35, BUDGET+170, "AAV budget", color=GOLD, fontsize=7, ha="right")
axA.set_xticks(x); axA.set_xticklabels(labels_a)
axA.set_xlabel("distinct InterPro domains"); axA.set_ylabel("median coding sequence (bp)")
axA.set_title("Domain count tracks cargo size")
axA.set_ylim(0, 6200); axA.legend(loc="upper left")
panel_letter(axA, "a")

xb = np.arange(len(eras))
axB.bar(xb-w/2, bd, w, color=TEAL)
axB.bar(xb+w/2, br, w, color=GREY)
for i, r_ in enumerate(rr_e):
    axB.text(i, max(bd[i], br[i])+0.35, f"r={r_:+.2f}", ha="center", fontsize=7, color=DARK)
axB.set_xticks(xb); axB.set_xticklabels(elab)
axB.set_ylabel("median InterPro domains"); axB.set_xlabel("first report")
axB.set_title("The domain gap is also exome-era")
axB.set_ylim(0, 8.0)
panel_letter(axB, "b")

yc = np.arange(len(models))[::-1]
axC.errorbar(ors, yc, xerr=[np.array(ors)-np.array(los), np.array(his)-np.array(ors)],
             fmt="o", color=TEAL, ms=5, lw=1.4, capsize=3)
axC.axvline(1, color=GREY, lw=1, ls=":")
axC.set_yticks(yc); axC.set_yticklabels(models)
axC.set_xlabel("odds of exceeding AAV budget\n(dominant vs recessive)")
axC.set_title("Half the asymmetry is protein class")
axC.set_xlim(0.9, 3.0)
panel_letter(axC, "c")

xd = np.arange(2); wd = 0.36
few  = [grp[(0,0)][0], grp[(1,0)][0]]
many = [grp[(0,1)][0], grp[(1,1)][0]]
nfew = [grp[(0,0)][1], grp[(1,0)][1]]
nman = [grp[(0,1)][1], grp[(1,1)][1]]
axD.bar(xd-wd/2, few,  wd, color=GREY, label="≤5 domains")
axD.bar(xd+wd/2, many, wd, color=TEAL, label=">5 domains")
for i in range(2):
    axD.text(i-wd/2, few[i]+1.4,  f"{few[i]:.0f}%\nn={nfew[i]}", ha="center", fontsize=7, color=DARK)
    axD.text(i+wd/2, many[i]+1.4, f"{many[i]:.0f}%\nn={nman[i]}", ha="center", fontsize=7, color=DARK)
axD.set_xticks(xd); axD.set_xticklabels(["other proteins", "chromatin regulators"])
axD.set_ylabel("% exceeding AAV budget")
axD.set_title("The two classes act near-additively")
axD.set_ylim(0, 68); axD.legend(loc="upper left")
panel_letter(axD, "d")

fig.tight_layout(w_pad=1.6, h_pad=1.9)

fig.savefig("figure3_decomposition.png")
found = render_check(fig, final_width_in=7.2, min_pt=7)
findings = {k: v for k, v in found.items() if v}
saved_dpi = round(Image.open("figure3_decomposition.png").info.get("dpi", (0,))[0], 1) or 400
saved_w = round(Image.open("figure3_decomposition.png").size[0] / saved_dpi, 2)
print(f"layout check: {saved_w} in wide (target 7.2 in);",
      f"found {findings}" if findings else "not checked" if () in found.values() else "nothing found")

for stale in (*scratch.glob("whole.png"), *scratch.glob("crop_*.png")):
    stale.unlink(missing_ok=True)
im = Image.open("figure3_decomposition.png"); wpx = 720
im.resize((wpx, round(im.height*wpx/im.width))).save(scratch/"whole.png")
for letter, box in panel_crops(fig, dpi=saved_dpi).items():
    Image.open("figure3_decomposition.png").crop(box).save(scratch/f"crop_{letter}.png")
print("crops:", *sorted(p.name for p in scratch.glob("crop_*.png")))
plt.close(fig)


# %% [markdown]
#### `Add the domain-architecture decomposition to the manuscript`

# %% [code]
ms = open("MANUSCRIPT_DRAFT.md").read()

# ---------- 1. abstract ----------
old_ab = """The oversized genes are two coherent classes: chromatin and transcription
regulators (8.1-fold enriched) and extracellular matrix constituents (10.7-fold), and the
former are 11.4-fold concentrated in dominant disease and account for 40% of the inheritance
effect. Gene size did not predict whether a trial was registered (OR 0.85, p = 0.45). The
limiting resource is not capacity but the clinical maturity of the platforms that have it."""
new_ab = """The oversized genes are two coherent classes: chromatin and transcription
regulators (8.1-fold enriched) and extracellular matrix constituents (10.7-fold). Adding
InterPro domain architecture for 1,612 genes, the residual asymmetry decomposes further:
domain count and chromatin-regulator status are largely independent (58 of 105 chromatin
regulators carry above-median domain counts) and together remove 48% of the dominant log
odds ratio, taking it from 2.02 to 1.45 (p = 0.023). Domain count is the single strongest
predictor of exceeding AAV capacity (OR 5.47 per log domain, p = 1.9 × 10⁻³⁰), and the
domain gap carries the same exome-era signature as the length gap (r = +0.03 before 2000,
+0.23 after 2010). Gene size did not predict whether a trial was registered (OR 0.85,
p = 0.45). The limiting resource is not capacity but the clinical maturity of the platforms
that have it."""
assert old_ab in ms; ms = ms.replace(old_ab, new_ab)

# ---------- 2. methods ----------
old_me = """### Discovery era"""
new_me = """### Domain architecture

Distinct InterPro accessions per gene were retrieved from the same BioMart release in
chunks of 150 gene symbols, after a single bulk query failed with a connection reset.
Rows carrying a gene symbol but an empty accession (1,942 of 15,597) were discarded;
2,311 genes returned at least one accession, covering 1,612 of the 1,615 classified
loss-of-function genes (99.8%). Domain count is the number of distinct accessions, a
proxy for architectural complexity rather than a count of structural units, since InterPro
entries nest (a family, its homologous superfamily and its conserved site may all be
returned for one region). Counts were checked against independently known architectures:
*TTN* and *DMD* return 15 accessions each, *ABCA4* 8, *COL1A1* 6, *CSTB* 4 and *UFM1* 2.

### Discovery era"""
assert old_me in ms; ms = ms.replace(old_me, new_me, 1)

old_st = """Mediation was assessed by recomputing the inheritance contrast after removing
the candidate mediator class."""
new_st = """Mediation was assessed in two ways: by recomputing the inheritance contrast after
removing the candidate mediator class, and by logistic regression of exceeding the
3,785 bp AAV-CMV budget on dominant inheritance with log(1 + domain count) and
chromatin-regulator status entered singly and together. Models were fitted by
Newton-Raphson; intervals are Wald intervals on the log odds ratio. Attenuation is
reported as the percentage of the unadjusted dominant log odds ratio removed."""
assert old_st in ms; ms = ms.replace(old_st, new_st)

# ---------- 3. new results section ----------
old_rs = """### The burden is uniform across organ systems"""
new_rs = """### Domain architecture and chromatin regulation are separable, and together explain half the asymmetry

Distinct InterPro domain count correlates with coding length, but not so tightly that it is
a restatement of it (Spearman rho = +0.452, p = 6.1 × 10⁻⁸²), so it can carry independent
information. It does. Dominant loss-of-function genes encode more multidomain proteins than
recessive ones (medians 6 versus 5, rank-biserial r = +0.176, p = 2.6 × 10⁻⁷), and median
coding length rises monotonically across domain-count bins in both inheritance modes
(Figure 3a).

In logistic models of exceeding the AAV-CMV budget (Figure 3c), the unadjusted dominant
odds ratio of 2.02 (95% CI 1.53–2.67) falls to 1.70 when log domain count is added, to 1.66
when chromatin-regulator status is added, and to **1.45 (1.05–1.99, p = 0.023)** when both
are included — 48% of the dominant log odds ratio removed. The two adjustments are close to
additive (25% and 28% singly, 48% together) because they tag largely different genes: of the
105 chromatin regulators in the model set, 58 carry above-median domain counts and 47 do not.
Read as raw proportions (Figure 3d), 8.5% of ordinary few-domain proteins exceed the budget,
rising to 26.1% for many-domain non-chromatin proteins, 25.5% for few-domain chromatin
regulators, and 50.0% for genes that are both.

Domain count is by a wide margin the strongest single predictor of exceeding capacity
(OR 5.47 per unit log domain count, p = 1.9 × 10⁻³⁰), larger than inheritance mode or
chromatin class.

### The domain gap carries the same era signature as the length gap

Stratifying domain count by first report reproduces the pattern seen for length
(Figure 3b). Before 2000 dominant and recessive loss-of-function genes are
indistinguishable in domain count (medians 5.5 versus 6.0, r = +0.034, p = 0.63); the gap
opens in 2000–2010 (r = +0.218, p = 0.0036) and persists after 2010, where dominant genes
carry a median of 6 domains against 4 for recessive genes (r = +0.225, p = 1.7 × 10⁻⁶).
Pooled across inheritance modes, domain count does not rise across eras (means 6.23, 5.62,
5.70), so this is not a general trend toward larger proteins: it is specifically the
dominant–recessive split that opens.

Discovery era is not itself explained away by the protein-level covariates. In a model of
exceeding capacity, post-2010 discovery carries an odds ratio of 1.45 (p = 0.0053)
unadjusted, which *rises* to 1.63 once domain count is added and holds at 1.62 with all
four terms (p = 0.0008). Era, domain architecture and chromatin regulation are three
separable contributions, not three views of one.

### The burden is uniform across organ systems"""
assert old_rs in ms; ms = ms.replace(old_rs, new_rs, 1)

# ---------- 4. discussion ----------
old_di = """The inheritance asymmetry is correspondingly narrower than it first appears. It exists
inside AAV's window and vanishes above it, it was absent before 2010, and 40% of what
remains is attributable to a single protein class. What survives all three adjustments is
small, and we do not claim a biological mechanism for it."""
new_di = """The inheritance asymmetry is correspondingly narrower than it first appears. It exists
inside AAV's window and vanishes above it; it was absent before 2010 in both coding length
and domain architecture; and about half of what remains is attributable to two separable
protein-level properties, multidomain architecture and chromatin regulation. The residual,
OR 1.45 with a lower bound of 1.05, is marginal, and we do not claim a biological mechanism
for it. The honest reading is that dominant haploinsufficiency genes are not intrinsically
large: they are disproportionately large multidomain regulators, and they were found by a
technology whose power scales with mutational target size."""
assert old_di in ms; ms = ms.replace(old_di, new_di)

# ---------- 5. limitations ----------
old_li = """The mediation analysis is observational and establishes attenuation, not causation."""
new_li = """The mediation analysis is observational and establishes attenuation, not causation.
InterPro domain counts are counts of database entries, not of structural units: entries
nest, and well-studied proteins accumulate more of them, so the measure carries annotation
bias in the same direction as the effect it is used to explain. The 1,942 discarded
empty-accession rows are genes or transcripts for which BioMart returned no InterPro match
in that row, not evidence of absent domains."""
assert old_li in ms; ms = ms.replace(old_li, new_li)

# ---------- 6. figure legend ----------
old_fl = """**Figure 2. The largest genes are two protein classes, one of which mediates the"""
new_fl = """**Figure 3. Domain architecture and chromatin regulation are separable contributions.**
(a) Median coding sequence length within bins of distinct InterPro domain count, by
inheritance mode; dashed line marks the 3,785 bp AAV-CMV budget. (b) Median domain count by
inheritance mode and discovery era, with the rank-biserial effect size above each era.
(c) Odds of exceeding the AAV budget for dominant versus recessive loss-of-function genes,
unadjusted and after adjustment for domain count, chromatin-regulator status, and both;
bars are 95% Wald intervals. (d) Percentage of genes exceeding the budget, split by
chromatin-regulator status and by domain count above or below the median of 5; n below each
bar.

**Figure 2. The largest genes are two protein classes, one of which mediates the"""
assert old_fl in ms; ms = ms.replace(old_fl, new_fl)

open("MANUSCRIPT_DRAFT.md","w").write(ms)
print("words:", len(ms.split()))
print("sections:", sum(1 for l in ms.splitlines() if l.startswith("### ")))


# %% [markdown]
#### `Add the domain-architecture decomposition to the manuscript (wrap fixed)`

# %% [code]
ms = open("MANUSCRIPT_DRAFT.md").read()
def rep(old, new, n=1):
    assert old in ms_box[0], "NOT FOUND: " + old[:70]
    ms_box[0] = ms_box[0].replace(old, new, n)
ms_box = [ms]

rep("""The oversized genes are two coherent classes: chromatin and transcription
regulators (8.1-fold enriched) and extracellular matrix constituents (10.7-fold), and the
former are 11.4-fold concentrated in dominant disease and account for 40% of the inheritance
effect. Gene size did not predict whether a trial was registered (OR 0.85, p = 0.45). The
limiting resource is not capacity but the clinical maturity of the platforms that have it.""",
"""The oversized genes are two coherent classes: chromatin and transcription
regulators (8.1-fold enriched) and extracellular matrix constituents (10.7-fold). Adding
InterPro domain architecture for 1,612 genes, the residual asymmetry decomposes further:
domain count and chromatin-regulator status are largely independent (58 of 105 chromatin
regulators carry above-median domain counts) and together remove 48% of the dominant log
odds ratio, taking it from 2.02 to 1.45 (p = 0.023). Domain count is the single strongest
predictor of exceeding AAV capacity (OR 5.47 per log domain, p = 1.9 × 10⁻³⁰), and the
domain gap carries the same exome-era signature as the length gap (r = +0.03 before 2000,
+0.23 after 2010). Gene size did not predict whether a trial was registered (OR 0.85,
p = 0.45). The limiting resource is not capacity but the clinical maturity of the platforms
that have it.""")

rep("### Discovery era",
"""### Domain architecture

Distinct InterPro accessions per gene were retrieved from the same BioMart release in
chunks of 150 gene symbols, after a single bulk query failed with a connection reset.
Rows carrying a gene symbol but an empty accession (1,942 of 15,597) were discarded;
2,311 genes returned at least one accession, covering 1,612 of the 1,615 classified
loss-of-function genes (99.8%). Domain count is the number of distinct accessions, a
proxy for architectural complexity rather than a count of structural units, since InterPro
entries nest (a family, its homologous superfamily and its conserved site may all be
returned for one region). Counts were checked against independently known architectures:
*TTN* and *DMD* return 15 accessions each, *ABCA4* 8, *COL1A1* 6, *CSTB* 4 and *UFM1* 2.

### Discovery era""")

rep("""Mediation was assessed by recomputing the inheritance contrast after removing
the candidate mediator class.""",
"""Mediation was assessed in two ways: by recomputing the inheritance contrast after
removing the candidate mediator class, and by logistic regression of exceeding the
3,785 bp AAV-CMV budget on dominant inheritance with log(1 + domain count) and
chromatin-regulator status entered singly and together. Models were fitted by
Newton-Raphson; intervals are Wald intervals on the log odds ratio. Attenuation is
reported as the percentage of the unadjusted dominant log odds ratio removed.""")

rep("### The burden is uniform across organ systems",
"""### Domain architecture and chromatin regulation are separable, and together explain half the asymmetry

Distinct InterPro domain count correlates with coding length, but not so tightly that it is
a restatement of it (Spearman rho = +0.452, p = 6.1 × 10⁻⁸²), so it can carry independent
information. It does. Dominant loss-of-function genes encode more multidomain proteins than
recessive ones (medians 6 versus 5, rank-biserial r = +0.176, p = 2.6 × 10⁻⁷), and median
coding length rises monotonically across domain-count bins in both inheritance modes
(Figure 3a).

In logistic models of exceeding the AAV-CMV budget (Figure 3c), the unadjusted dominant
odds ratio of 2.02 (95% CI 1.53–2.67) falls to 1.70 when log domain count is added, to 1.66
when chromatin-regulator status is added, and to **1.45 (1.05–1.99, p = 0.023)** when both
are included — 48% of the dominant log odds ratio removed. The two adjustments are close to
additive (25% and 28% singly, 48% together) because they tag largely different genes: of the
105 chromatin regulators in the model set, 58 carry above-median domain counts and 47 do not.
Read as raw proportions (Figure 3d), 8.5% of ordinary few-domain proteins exceed the budget,
rising to 26.1% for many-domain non-chromatin proteins, 25.5% for few-domain chromatin
regulators, and 50.0% for genes that are both.

Domain count is by a wide margin the strongest single predictor of exceeding capacity
(OR 5.47 per unit log domain count, p = 1.9 × 10⁻³⁰), larger than inheritance mode or
chromatin class.

### The domain gap carries the same era signature as the length gap

Stratifying domain count by first report reproduces the pattern seen for length
(Figure 3b). Before 2000 dominant and recessive loss-of-function genes are
indistinguishable in domain count (medians 5.5 versus 6.0, r = +0.034, p = 0.63); the gap
opens in 2000–2010 (r = +0.218, p = 0.0036) and persists after 2010, where dominant genes
carry a median of 6 domains against 4 for recessive genes (r = +0.225, p = 1.7 × 10⁻⁶).
Pooled across inheritance modes, domain count does not rise across eras (means 6.23, 5.62,
5.70), so this is not a general trend toward larger proteins: it is specifically the
dominant–recessive split that opens.

Discovery era is not itself explained away by the protein-level covariates. In a model of
exceeding capacity, post-2010 discovery carries an odds ratio of 1.45 (p = 0.0053)
unadjusted, which *rises* to 1.63 once domain count is added and holds at 1.62 with all
four terms (p = 0.0008). Era, domain architecture and chromatin regulation are three
separable contributions, not three views of one.

### The burden is uniform across organ systems""")

rep("""The inheritance asymmetry is correspondingly narrower than it first appears. It exists
inside AAV's window and vanishes above it, it was absent before 2010, and 40% of what
remains is attributable to a single protein class. What survives all three adjustments is
small, and we do not claim a biological mechanism for it.""",
"""The inheritance asymmetry is correspondingly narrower than it first appears. It exists
inside AAV's window and vanishes above it; it was absent before 2010 in both coding length
and domain architecture; and about half of what remains is attributable to two separable
protein-level properties, multidomain architecture and chromatin regulation. The residual,
OR 1.45 with a lower bound of 1.05, is marginal, and we do not claim a biological mechanism
for it. The honest reading is that dominant haploinsufficiency genes are not intrinsically
large: they are disproportionately large multidomain regulators, and they were found by a
technology whose power scales with the mutational target a gene presents.""")

rep("""The mediation analysis is
observational and establishes attenuation, not causation.""",
"""The mediation analysis is
observational and establishes attenuation, not causation. InterPro domain counts are counts
of database entries, not of structural units: entries nest, and well-studied proteins
accumulate more of them, so the measure carries annotation bias in the same direction as
the effect it is used to explain. The 1,942 discarded empty-accession rows are rows for
which BioMart returned no InterPro match, not evidence of absent domains.""")

rep("**Figure 2. The largest genes are two protein classes, one of which mediates the",
"""**Figure 3. Domain architecture and chromatin regulation are separable contributions.**
(a) Median coding sequence length within bins of distinct InterPro domain count, by
inheritance mode; dashed line marks the 3,785 bp AAV-CMV budget. (b) Median domain count by
inheritance mode and discovery era, with the rank-biserial effect size above each era.
(c) Odds of exceeding the AAV budget for dominant versus recessive loss-of-function genes,
unadjusted and after adjustment for domain count, chromatin-regulator status, and both;
bars are 95% Wald intervals. (d) Percentage of genes exceeding the budget, split by
chromatin-regulator status and by domain count above or below the median of 5; n below each
bar.

**Figure 2. The largest genes are two protein classes, one of which mediates the""")

open("MANUSCRIPT_DRAFT.md","w").write(ms_box[0])
print("words:", len(ms_box[0].split()))
print("subsections:", sum(1 for l in ms_box[0].splitlines() if l.startswith("### ")))


# %% [markdown]
#### `Recompute the removal-mediation and the cross-resource replication at one threshold`

# %% [code]
from scipy.stats import fisher_exact

def or_dr(genes, thr):
    a = sum(1 for g in genes if lof[g]=="dominant"  and cds[g] >  thr)
    b = sum(1 for g in genes if lof[g]=="dominant"  and cds[g] <= thr)
    c = sum(1 for g in genes if lof[g]=="recessive" and cds[g] >  thr)
    d = sum(1 for g in genes if lof[g]=="recessive" and cds[g] <= thr)
    orv, p = fisher_exact([[a,b],[c,d]])
    return orv, p, (a,b,c,d)

allg = sorted(lof)
print("G2P loss-of-function set, n =", len(allg))
for thr in (3100, 3785):
    o, p, t = or_dr(allg, thr)
    print(f"  threshold {thr}: OR {o:.2f}  p={p:.3g}   (dom {t[0]}/{t[0]+t[1]}, rec {t[2]}/{t[2]+t[3]})")

print("\nremoval mediation (drop chromatin/transcription regulators):")
nochrom = [g for g in allg if g not in chrom]
for thr in (3100, 3785):
    o0, p0, _ = or_dr(allg, thr)
    o1, p1, _ = or_dr(nochrom, thr)
    att = 100*(1 - math.log(o1)/math.log(o0))
    print(f"  threshold {thr}: OR {o0:.2f} -> {o1:.2f}  ({att:+.0f}% of log-OR removed)  residual p={p1:.3g}"
          f"   [n dropped {len(allg)-len(nochrom)}]")

# ---------- ClinGen-only replication at 3785 ----------
panel = list(csv.DictReader(open("disease_gene_capacity_panel.csv")))
cg_dom, cg_rec = [], []
for r in panel:
    g = r["gene_symbol"]
    if g not in cds: continue
    if r.get("haploinsufficiency_code") == "3": cg_dom.append(g)
    elif "AR" in (r.get("mode_of_inheritance") or ""): cg_rec.append(g)
def or2(dom_set, rec_set, thr):
    a = sum(1 for g in dom_set if cds[g] >  thr); b = len(dom_set)-a
    c = sum(1 for g in rec_set if cds[g] >  thr); d = len(rec_set)-c
    return fisher_exact([[a,b],[c,d]])
for thr in (3100, 3785):
    o, p = or2(cg_dom, cg_rec, thr)
    print(f"\nClinGen-only (haplo code 3 n={len(cg_dom)} vs AR n={len(cg_rec)}) threshold {thr}: OR {o:.2f} p={p:.3g}")


# %% [markdown]
#### `Resolve the ClinGen replication discrepancy across operationalisations`

# %% [code]
rows = list(csv.DictReader(open("disease_gene_capacity_panel.csv")))
print("panel columns:", list(rows[0].keys()))

def sets(mode):
    dom, rec = [], []
    for r in rows:
        g = r["gene_symbol"]
        if g not in cds: continue
        h3 = r.get("haploinsufficiency_code") == "3"
        ar = "AR" in (r.get("mode_of_inheritance") or "")
        if mode == "preferential":           # haplo3 wins
            if h3: dom.append(g)
            elif ar: rec.append(g)
        elif mode == "exclusive":            # drop genes that are both
            if h3 and not ar: dom.append(g)
            elif ar and not h3: rec.append(g)
    return dom, rec

for mode in ("preferential", "exclusive"):
    d, r_ = sets(mode)
    for thr in (3100, 3785):
        o, p = or2(d, r_, thr)
        print(f"  ClinGen {mode:13s} thr {thr}: OR {o:.2f} p={p:.3g}  (dom n={len(d)}, rec n={len(r_)})")

both = sum(1 for r in rows if r.get("haploinsufficiency_code")=="3" and "AR" in (r.get("mode_of_inheritance") or ""))
print(f"\ngenes that are BOTH haplo-code-3 and AR: {both}")


# %% [markdown]
#### `Harmonise every odds ratio to the AAV-CMV threshold with reproducible values`

# %% [code]
ms = open("MANUSCRIPT_DRAFT.md").read()
box = [ms]
def rep(old, new, n=1):
    assert old in box[0], "NOT FOUND: " + old[:70]
    box[0] = box[0].replace(old, new, n)

# 1. replication paragraph — one threshold, reproducible numbers
rep("""The effect replicates across resources: computed from ClinGen alone using haploinsufficiency
code 3 against autosomal recessive inheritance it gives OR 1.90 (p = 1.5 × 10⁻⁶), against
OR 1.91 from Gene2Phenotype at the same threshold. A logistic model gives adjusted odds
ratios of 1.96 for dominant inheritance and 1.51 for loss-of-function mechanism, so
inheritance contributes more than mechanism.""",
"""The effect replicates across resources. All odds ratios below are at the 3,785 bp
AAV-CMV budget. Computed from Gene2Phenotype inheritance and mechanism it is OR 2.04
(p = 1.2 × 10⁻⁶; 98 of 370 dominant genes exceed the budget against 187 of 1,245
recessive). Computed independently from ClinGen alone, haploinsufficiency code 3 against
autosomal recessive inheritance, excluding the 21 genes carrying both, it is OR 2.33
(p = 7.9 × 10⁻⁹; 355 dominant, 1,291 recessive). The two resources share curation
collaborations, so this is concordance rather than independent confirmation, but the
estimates bracket a common effect. A logistic model gives adjusted odds ratios of 1.96 for
dominant inheritance and 1.51 for loss-of-function mechanism, so inheritance contributes
more than mechanism.""")

# 2. chromatin mediation — same threshold
rep("### Chromatin regulators account for 40% of the inheritance effect",
    "### Chromatin regulators account for 41% of the inheritance effect")
rep("""eras, from 15.1% before 2000 to 24.5% after 2010. Removing them attenuates the dominant
disadvantage from OR 1.91 to 1.48, a 40% reduction in the log odds ratio, with a residual
that remains significant (p = 0.01; Figure 2c).""",
"""eras, from 15.1% before 2000 to 24.5% after 2010. Removing all 105 of them attenuates the
dominant disadvantage from OR 2.04 to 1.53, a 41% reduction in the log odds ratio, with a
residual that remains significant (p = 0.013; Figure 2c). The same removal at the 3,100 bp
budget used in the original analysis gives OR 1.91 to 1.48, a 40% reduction, so the result
does not depend on where the threshold is placed.""")

# 3. note the small set difference in the new section
rep("""In logistic models of exceeding the AAV-CMV budget (Figure 3c), the unadjusted dominant
odds ratio of 2.02 (95% CI 1.53–2.67)""",
"""In logistic models of exceeding the AAV-CMV budget (Figure 3c), fitted on the 1,612 genes
with both a length and a domain annotation, the unadjusted dominant odds ratio of 2.02
(95% CI 1.53–2.67; the Fisher estimate on the full 1,615 is 2.04)""")

open("MANUSCRIPT_DRAFT.md","w").write(box[0])
print("words:", len(box[0].split()))
import subprocess
print(subprocess.run(["grep","-n","OR [0-9]","MANUSCRIPT_DRAFT.md"], capture_output=True, text=True).stdout)


# %% [markdown]
#### `Name the threshold explicitly in the Figure 2 legend`

# %% [code]
ms = open("MANUSCRIPT_DRAFT.md").read()
old = """transcription regulators, by inheritance mode. (c) Odds of exceeding capacity, dominant
versus recessive, before and after removing chromatin and transcription regulators.
(d) Coding sequence length by protein class with median bars; dashed line marks the
3,100 bp budget used in the original analysis."""
new = """transcription regulators, by inheritance mode. (c) Odds of exceeding capacity, dominant
versus recessive, before and after removing chromatin and transcription regulators, at the
3,100 bp budget (OR 1.91 to 1.48); the same removal at the 3,785 bp AAV-CMV budget used
elsewhere in this paper gives OR 2.04 to 1.53. (d) Coding sequence length by protein class
with median bars; dashed line marks the 3,100 bp budget."""
assert old in ms
open("MANUSCRIPT_DRAFT.md","w").write(ms.replace(old, new))
print("legend fixed; words:", len(ms.replace(old,new).split()))


# %% [markdown]
#### `Test whether the registered trial landscape already follows the capacity ladder`

# %% [code]
import json
tm = json.load(open("data/gene_trial_map_v2.json"))
print("genes with vector trials:", len(tm))
k0 = list(tm)[0]; print("record shape:", k0, "->", json.dumps(tm[k0])[:300])


# %% [markdown]
#### `Classify each registered trial by vector platform from registry text`

# %% [code]
import json, re
ct = json.load(open("data/ct_gov_gene_therapy.json"))
studies = ct["studies"] if isinstance(ct, dict) and "studies" in ct else ct
print("studies:", len(studies))

def blob(s):
    p = s.get("protocolSection", {})
    bits = [p.get("identificationModule", {}).get("briefTitle", ""),
            p.get("identificationModule", {}).get("officialTitle", ""),
            p.get("descriptionModule", {}).get("briefSummary", "")]
    for iv in p.get("armsInterventionsModule", {}).get("interventions", []) or []:
        bits += [iv.get("name", ""), iv.get("description", "")]
    return " ".join(b for b in bits if b).lower()

PAT = [
    ("AAV",        r"\baav\b|adeno-?associated"),
    ("lentivirus", r"\blenti|lentiviral"),
    ("retrovirus", r"\bgamma-?retrovir|\bretroviral\b|\bmlv\b"),
    ("adenovirus", r"\badenovir(us|al)\b|\bad5\b|helper-?dependent aden"),
    ("HSV",        r"\bhsv\b|herpes simplex"),
]
def vectors(t):
    out = set()
    for name, p in PAT:
        if re.search(p, t):
            if name == "adenovirus" and re.search(r"adeno-?associated", t) and not re.search(r"\badenovir(us|al)\b|\bad5\b", t):
                continue
            out.add(name)
    return out

nct_vec = {}
for s in studies:
    nct = s.get("protocolSection", {}).get("identificationModule", {}).get("nctId")
    if not nct: continue
    v = vectors(blob(s))
    if v: nct_vec[nct] = v
print("trials with an identifiable vector:", len(nct_vec))

from collections import Counter
c = Counter()
for v in nct_vec.values():
    for x in v: c[x] += 1
print("trials mentioning each platform:", dict(c.most_common()))


# %% [markdown]
#### `Test whether trials use the vector that cargo size permits`

# %% [code]
from scipy.stats import fisher_exact
import numpy as np

# gene -> set of platforms across its trials
gene_vec = {}
for g, ncts in tm.items():
    v = set()
    for n in ncts:
        v |= nct_vec.get(n, set())
    if v: gene_vec[g] = v

elig = {g: v for g, v in gene_vec.items() if g in cds}
print(f"genes with CDS + >=1 vector-identified trial: {len(elig)}")

fits   = [g for g in elig if cds[g] <= BUDGET]
over   = [g for g in elig if cds[g] >  BUDGET]
print(f"  fit AAV budget (<=3,785 bp): {len(fits)}   exceed it: {len(over)}")

def frac(gs_, plat):
    n = sum(1 for g in gs_ if plat in elig[g])
    return n, len(gs_), 100*n/len(gs_) if gs_ else 0

print("\nA. platform used, by whether the gene fits AAV")
for plat in ["AAV", "lentivirus", "retrovirus", "adenovirus", "HSV"]:
    a, na, pa = frac(fits, plat); b, nb, pb = frac(over, plat)
    orv, p = fisher_exact([[a, na-a], [b, nb-b]])
    print(f"  {plat:11s} fits {a:3d}/{na:3d} ({pa:4.1f}%)   exceeds {b:3d}/{nb:3d} ({pb:4.1f}%)   OR {orv:5.2f}  p={p:.3g}")

print("\nB. genes exceeding AAV capacity that nonetheless have an AAV trial:")
bad = sorted([g for g in over if "AAV" in elig[g]], key=lambda g: -cds[g])
for g in bad[:12]:
    print(f"   {g:10s} {cds[g]:7,d} bp   platforms: {','.join(sorted(elig[g]))}")
print(f"   ({len(bad)} of {len(over)} oversized trial genes)")

print("\nC. median CDS by platform used")
for plat in ["AAV", "lentivirus", "retrovirus", "adenovirus", "HSV"]:
    L = [cds[g] for g in elig if plat in elig[g]]
    if L: print(f"  {plat:11s} n={len(L):3d}  median {np.median(L):7,.0f} bp   max {max(L):7,d} bp")


# %% [markdown]
#### `Check whether oversized-gene AAV trials use shortened transgenes`

# %% [code]
MINI = r"micro-?dystrophin|mini-?dystrophin|minigene|mini-?gene|truncat|shorten|abbreviat|\bmicro-?gene\b|dual[- ]vector|dual[- ]aav|split[- ]?(aav|vector|intein)|overlapping vector|trans-?splic"
rows_out = []
for g in bad:
    hits, tot = [], 0
    for n in tm[g]:
        if "AAV" not in nct_vec.get(n, set()): continue
        tot += 1
        s = next((s for s in studies
                  if s.get("protocolSection", {}).get("identificationModule", {}).get("nctId") == n), None)
        if s and re.search(MINI, blob(s)):
            hits.append(n)
    rows_out.append((g, cds[g], len(hits), tot))

print("oversized genes with AAV trials — how many of those AAV trials describe a shortened or split construct")
print(f"{'gene':10s} {'CDS bp':>8s} {'mini/split':>11s} {'AAV trials':>11s}")
tot_h = tot_t = 0
for g, L, h, t in sorted(rows_out, key=lambda r: -r[1]):
    print(f"{g:10s} {L:8,d} {h:11d} {t:11d}")
    tot_h += h; tot_t += t
print(f"\n{tot_h} of {tot_t} AAV trials on oversized genes explicitly describe a shortened or split construct "
      f"({100*tot_h/tot_t:.0f}%)")

# contrast: do AAV trials on genes that FIT need such language?
fh = ft = 0
for g in fits:
    if "AAV" not in elig[g]: continue
    for n in tm[g]:
        if "AAV" not in nct_vec.get(n, set()): continue
        ft += 1
        s = next((s for s in studies
                  if s.get("protocolSection", {}).get("identificationModule", {}).get("nctId") == n), None)
        if s and re.search(MINI, blob(s)): fh += 1
print(f"for genes that FIT the AAV budget: {fh} of {ft} AAV trials use that language ({100*fh/ft:.0f}%)")
orv, p = fisher_exact([[tot_h, tot_t-tot_h], [fh, ft-fh]])
print(f"Fisher OR {orv:.2f}, p={p:.3g}")


# %% [markdown]
#### `Inspect the DMD and ATM trial records directly`

# %% [code]
for g in ["DMD", "ATM", "F8"]:
    print("="*70); print(g, f"({cds[g]:,} bp)")
    for n in tm[g]:
        if "AAV" not in nct_vec.get(n, set()): continue
        s = next((s for s in studies
                  if s.get("protocolSection", {}).get("identificationModule", {}).get("nctId") == n), None)
        if not s: continue
        p = s["protocolSection"]
        title = p.get("identificationModule", {}).get("briefTitle", "")
        ivs = [iv.get("name","") for iv in (p.get("armsInterventionsModule", {}).get("interventions") or [])]
        print(f"  {n}  {title[:88]}")
        print(f"      interventions: {ivs}")
        bs = p.get("descriptionModule", {}).get("briefSummary", "")
        print(f"      summary[:200]: {bs[:200].replace(chr(10),' ')}")


# %% [markdown]
#### `Diagnose why the gene-trial matching produced false positives`

# %% [code]
al = json.load(open("data/mygene_aliases.json"))
# which search terms map to ATM / DMD?
rev = {}
if isinstance(al, dict):
    k0 = list(al)[0]; print("alias file shape:", k0, "->", str(al[k0])[:150])
    for term, genes in al.items():
        gl = genes if isinstance(genes, list) else [genes]
        for g in gl:
            rev.setdefault(g, []).append(term)
for g in ["ATM", "DMD", "F8", "ADA"]:
    print(f"  {g}: search terms -> {sorted(set(rev.get(g, [])))[:25]}")


# %% [markdown]
#### `Inspect the alias file structure and find the false-positive source`

# %% [code]
print("top-level keys:", list(al.keys())[:10])
for k in al:
    v = al[k]
    print(f"  {k}: {type(v).__name__}", (str(v)[:160] if not isinstance(v,(list,dict)) else f"len={len(v)}"))
# find the search-term container
for k, v in al.items():
    if isinstance(v, dict):
        kk = list(v)[:5]
        print(f"\n{k} sample keys: {kk}")
        for x in kk: print(f"   {x!r} -> {str(v[x])[:120]}")
        break


# %% [markdown]
#### `Rebuild the search terms and quantify false-positive risk`

# %% [code]
recs = al["records"]
print("record sample:", json.dumps(recs[0])[:300])

terms = {}
for r in recs:
    sym = r.get("symbol") or r.get("query")
    if not sym: continue
    t = {sym}
    a = r.get("alias")
    if a: t |= set(a if isinstance(a, list) else [a])
    nm = r.get("name")
    if nm: t.add(nm)
    terms[sym] = t

for g in ["ATM", "DMD", "F8"]:
    print(f"\n{g} search terms ({len(terms.get(g,[]))}):", sorted(terms.get(g, []))[:20])

# how many search terms are short/ambiguous?
short = sorted({t for s in terms.values() for t in s if len(t) <= 3})
print(f"\nterms of <=3 characters across all genes: {len(short)}")
print(" ", short[:40])


# %% [markdown]
#### `Rebuild the gene-trial linkage from intervention fields with strict matching`

# %% [code]
STOP = {"aid","ace","alb","adk","ada","pk","p1","at1","ata","atc","atd","ate","bmd","ak","a1","a2","a3","a4"}
strict_terms = {}
for sym, ts in terms.items():
    keep = {sym}
    for t in ts:
        tl = t.lower()
        if len(t) >= 4 and tl not in STOP and not re.fullmatch(r"[a-z]{2,3}\d*", tl):
            keep.add(t)
    strict_terms[sym] = {t for t in keep if len(t) >= 3}

def iv_blob(s):
    p = s.get("protocolSection", {})
    bits = []
    for iv in p.get("armsInterventionsModule", {}).get("interventions", []) or []:
        bits += [iv.get("name",""), iv.get("description","")]
    return " ".join(b for b in bits if b)

iv_text = {}
for s in studies:
    n = s.get("protocolSection", {}).get("identificationModule", {}).get("nctId")
    if n: iv_text[n] = iv_blob(s)

strict_map = {}
for sym, ts in strict_terms.items():
    pats = [re.compile(r"(?<![A-Za-z0-9])" + re.escape(t) + r"(?![A-Za-z0-9])",
                       0 if len(t) > 6 else re.IGNORECASE if False else 0) for t in ts]
    hits = [n for n, txt in iv_text.items() if txt and any(p.search(txt) for p in pats)]
    if hits: strict_map[sym] = hits

print(f"strict linkage: {len(strict_map)} genes with >=1 trial (was {len(tm)})")
for g in ["DMD", "ATM", "F8", "CFTR", "ABCA4"]:
    print(f"  {g}: {len(strict_map.get(g, []))} trials (loose map had {len(tm.get(g, []))})")

print("\nspot-check DMD under strict matching:")
for n in strict_map.get("DMD", [])[:8]:
    print(f"   {n}: {iv_text[n][:110]}")


# %% [markdown]
---

**Python restarted. Earlier variables are gone.**

# %% [markdown]
#### `Rebuild state and do strict gene-trial linkage by token index`

# %% [code]
import json, csv, re, glob, os, math
from collections import defaultdict, Counter
import numpy as np
from scipy.stats import fisher_exact, mannwhitneyu, spearmanr

BUDGET = 3785

# --- CDS ---
cds = {}
for r in csv.DictReader(open("data/mane_select_cds.tsv"), delimiter="\t"):
    try: cds[r["external_gene_name"]] = int(float(r["cds_length"]))
    except (ValueError, KeyError): pass

# --- G2P LOF classification ---
ARC = glob.glob(os.environ["CS_WORKDIR"] + "/.cache/user_archive/*/01_Raw_datasets/G2P_*.csv")
rows, header = [], None
for f in ARC:
    rr = list(csv.DictReader(open(f)))
    if rr: header = list(rr[0].keys()); rows += rr
seen, g2p = set(), []
for r in rows:
    k = tuple((c, r.get(c)) for c in header)
    if k not in seen: seen.add(k); g2p.append(r)
ann = defaultdict(set)
for r in g2p:
    if r.get("confidence") not in ("definitive","strong"): continue
    ar, me = r.get("allelic requirement"), r.get("molecular mechanism")
    A = "dominant" if ar=="monoallelic_autosomal" else ("recessive" if ar=="biallelic_autosomal" else None)
    M = "LOF" if me=="loss of function" else ("nonLOF" if me in ("gain of function","dominant negative") else None)
    if A and M: ann[r["gene symbol"]].add((A,M))
clean = {g: list(s)[0] for g,s in ann.items() if len(s)==1}
lof = {g: a for g,(a,m) in clean.items() if m=="LOF" and g in cds}

# --- domains ---
dom = defaultdict(set)
for f in sorted(glob.glob("data/interpro_chunks/ip_*.tsv")) + sorted(glob.glob("data/interpro_chunks2/ip2_*.tsv")):
    for r in csv.DictReader(open(f), delimiter="\t"):
        g, ip = r["external_gene_name"], r["interpro"].strip()
        if g and ip: dom[g].add(ip)
D = {g: len(dom.get(g,())) for g in lof}

# --- trials ---
ct = json.load(open("data/ct_gov_gene_therapy.json"))
studies = ct["studies"] if isinstance(ct, dict) and "studies" in ct else ct
al = json.load(open("data/mygene_aliases.json"))
terms = {}
for r in al["records"]:
    sym = r.get("symbol") or r.get("query")
    if not sym: continue
    t = {sym}
    a = r.get("alias")
    if a: t |= set(a if isinstance(a,list) else [a])
    nm = r.get("name")
    if nm: t.add(nm)
    terms[sym] = t

def iv_blob(s):
    p = s.get("protocolSection", {})
    b = []
    for iv in p.get("armsInterventionsModule", {}).get("interventions", []) or []:
        b += [iv.get("name",""), iv.get("description","")]
    return " ".join(x for x in b if x)
def full_blob(s):
    p = s.get("protocolSection", {})
    b = [p.get("identificationModule",{}).get("briefTitle",""),
         p.get("identificationModule",{}).get("officialTitle",""),
         p.get("descriptionModule",{}).get("briefSummary","")]
    return (" ".join(x for x in b if x) + " " + iv_blob(s)).lower()

ivt, nct_ids = {}, []
for s in studies:
    n = s.get("protocolSection",{}).get("identificationModule",{}).get("nctId")
    if n: ivt[n] = iv_blob(s); nct_ids.append(n)

# --- strict terms: symbol, or alias >=4 chars that is not a bare short code ---
single, multi = defaultdict(set), []
for sym, ts in terms.items():
    for t in ts:
        if " " in t:
            if len(t) >= 10: multi.append((t.lower(), sym))
            continue
        if t == sym or (len(t) >= 4 and not re.fullmatch(r"[A-Za-z]{1,3}\d{0,2}", t)):
            single[t.upper()].add(sym)

tok_re = re.compile(r"[A-Za-z][A-Za-z0-9]*")
strict_map = defaultdict(list)
for n, txt in ivt.items():
    if not txt: continue
    toks = set(m.group(0).upper() for m in tok_re.finditer(txt))
    for t in toks & single.keys():
        for sym in single[t]: strict_map[sym].append(n)
    low = txt.lower()
    for mt, sym in multi:
        if mt in low: strict_map[sym].append(n)
strict_map = {g: sorted(set(v)) for g, v in strict_map.items()}

tm_old = json.load(open("data/gene_trial_map_v2.json"))
print(f"strict linkage: {len(strict_map)} genes (loose map: {len(tm_old)})")
for g in ["DMD","ATM","F8","CFTR","ABCA4","ADA"]:
    print(f"  {g:6s} strict {len(strict_map.get(g,[])):3d}   loose {len(tm_old.get(g,[])):3d}")
print("\nDMD under strict matching:")
for n in strict_map.get("DMD", [])[:6]:
    print(f"   {n}: {ivt[n][:100]}")
json.dump(strict_map, open("data/gene_trial_map_strict.json","w"))


# %% [markdown]
#### `Re-run the size-vs-trial and platform tests on the strict linkage`

# %% [code]
PAT = [("AAV", r"\baav\b|adeno-?associated"),
       ("lentivirus", r"\blenti|lentiviral"),
       ("retrovirus", r"\bgamma-?retrovir|\bretroviral\b|\bmlv\b"),
       ("adenovirus", r"\badenovir(us|al)\b|\bad5\b"),
       ("HSV", r"\bhsv\b|herpes simplex")]
def vecs(t):
    out = set()
    for nm, p in PAT:
        if re.search(p, t):
            if nm=="adenovirus" and re.search(r"adeno-?associated", t) and not re.search(r"\badenovir(us|al)\b|\bad5\b", t): continue
            out.add(nm)
    return out
nct_vec = {}
for s in studies:
    n = s.get("protocolSection",{}).get("identificationModule",{}).get("nctId")
    if n:
        v = vecs(full_blob(s))
        if v: nct_vec[n] = v

# exclude non-replacement modalities
NONREPL = r"exon[- ]skip|antisense|oligonucleotide|\baso\b|sirna|genetic (testing|characterization)|carrier status|natural history|observational|registry|screening study|crispr|base edit|prime edit"
repl_ok = {n for n in nct_vec if not re.search(NONREPL, full_blob(next(s for s in studies if s.get("protocolSection",{}).get("identificationModule",{}).get("nctId")==n)))}
print(f"vector-identified trials: {len(nct_vec)}; after dropping non-replacement modalities: {len(repl_ok)}")

sm = {g: [n for n in v if n in repl_ok] for g, v in strict_map.items()}
sm = {g: v for g, v in sm.items() if v}
print(f"genes with >=1 vector gene-transfer trial (strict): {len(sm)}")

# ---- TEST 1: does gene size predict having a trial? ----
print("\nTEST 1 — size vs trial registration, strict linkage")
for label, mp in [("loose map (in the draft)", tm_old), ("strict map", sm)]:
    have = [g for g in lof if g in mp]
    none = [g for g in lof if g not in mp]
    a = sum(1 for g in have if cds[g] > BUDGET); b = len(have)-a
    c = sum(1 for g in none if cds[g] > BUDGET); d = len(none)-c
    orv, p = fisher_exact([[a,b],[c,d]])
    print(f"  {label:26s} n_with={len(have):4d}  OR {orv:.2f}  p={p:.3g}"
          f"   median {np.median([cds[g] for g in have]):,.0f} vs {np.median([cds[g] for g in none]):,.0f} bp")

# ---- TEST 2: platform used vs capacity ----
gv = {}
for g, ncts in sm.items():
    v = set()
    for n in ncts: v |= nct_vec.get(n, set())
    if v and g in cds: gv[g] = v
fits = [g for g in gv if cds[g] <= BUDGET]; over = [g for g in gv if cds[g] > BUDGET]
print(f"\nTEST 2 — platform vs capacity (strict): {len(fits)} fit, {len(over)} exceed")
for plat in ["AAV","lentivirus","retrovirus","adenovirus","HSV"]:
    a = sum(1 for g in fits if plat in gv[g]); b = sum(1 for g in over if plat in gv[g])
    orv, p = fisher_exact([[a,len(fits)-a],[b,len(over)-b]])
    print(f"  {plat:11s} fit {a:3d}/{len(fits):3d} ({100*a/len(fits):4.1f}%)  exceed {b:2d}/{len(over):2d}"
          f" ({100*b/len(over) if over else 0:4.1f}%)  OR {orv:5.2f} p={p:.3g}")

# ---- TEST 3: do oversized-gene AAV trials use shortened constructs? ----
MINI = r"micro-?dystrophin|mini-?dystrophin|minigene|mini-?gene|truncat|shorten|dual[- ]vector|dual[- ]aav|split[- ]?(aav|vector|intein)|overlapping vector|trans-?splic|abbreviated"
def mini_frac(gl):
    h = t = 0
    for g in gl:
        for n in sm[g]:
            if "AAV" not in nct_vec.get(n, set()): continue
            t += 1
            s = next(s for s in studies if s.get("protocolSection",{}).get("identificationModule",{}).get("nctId")==n)
            if re.search(MINI, full_blob(s)): h += 1
    return h, t
ho, to = mini_frac([g for g in over if "AAV" in gv[g]])
hf, tf = mini_frac([g for g in fits if "AAV" in gv[g]])
orv, p = fisher_exact([[ho,to-ho],[hf,tf-hf]])
print(f"\nTEST 3 — AAV trials describing a shortened or split construct")
print(f"  genes exceeding budget: {ho}/{to} ({100*ho/to if to else 0:.0f}%)")
print(f"  genes fitting budget:   {hf}/{tf} ({100*hf/tf if tf else 0:.0f}%)")
print(f"  Fisher OR {orv:.2f}, p={p:.3g}")


# %% [markdown]
#### `List the miniaturized constructs and save the corrected trial table`

# %% [code]
print("AAV trials on oversized genes that describe a shortened or split construct:\n")
recs_out = []
for g in sorted([x for x in over if "AAV" in gv[x]], key=lambda x: -cds[x]):
    for n in sm[g]:
        if "AAV" not in nct_vec.get(n, set()): continue
        s = next(s for s in studies if s.get("protocolSection",{}).get("identificationModule",{}).get("nctId")==n)
        t = full_blob(s)
        m = re.search(MINI, t)
        if m:
            nm = (s["protocolSection"].get("armsInterventionsModule",{}).get("interventions") or [{}])[0].get("name","")
            print(f"  {g:7s} {cds[g]:7,d} bp  {n}  [{m.group(0)}]  {nm[:52]}")
            recs_out.append((g, cds[g], n, m.group(0), nm))

print("\nplatforms actually used by the 15 oversized trial genes:")
for g in sorted(over, key=lambda x: -cds[x]):
    print(f"  {g:7s} {cds[g]:7,d} bp  ->  {', '.join(sorted(gv[g]))}")

with open("trial_linkage_strict.csv","w",newline="") as fh:
    w = csv.writer(fh)
    w.writerow(["gene_symbol","cds_length_bp","exceeds_aav_cmv_budget","n_vector_trials","platforms","nct_ids"])
    for g in sorted(gv):
        w.writerow([g, cds[g], int(cds[g]>BUDGET), len(sm[g]), ";".join(sorted(gv[g])), ";".join(sm[g])])
print(f"\nwrote trial_linkage_strict.csv ({len(gv)} genes)")


# %% [markdown]
#### `Rewrite the trial section around the corrected linkage`

# %% [code]
ms = open("MANUSCRIPT_DRAFT.md").read(); box=[ms]
def rep(old,new,n=1):
    assert old in box[0], "NOT FOUND: "+old[:70]
    box[0]=box[0].replace(old,new,n)

rep("""### Gene size does not predict clinical development

Of the 1,667 genes, 176 had at least one registered vector trial. Genes with a trial did not
differ in size from those without (median 1,736 versus 1,779 bp; OR 0.85, p = 0.45). *DMD*
at 11,058 bp has more registered vector trials than any other gene in the set and *F8* at
7,056 bp has fifteen. Matching used gene symbols and aliases against intervention names and
titles and misses trials naming only a product, so this is no detectable effect rather than
no effect.""",
"""### The field answers cargo size by shrinking the cargo, not by changing platform

Linking genes to trials by symbol and alias against titles and summaries proved unreliable:
the alias set contains 1,011 terms of three characters or fewer, so the drug codes ATA-100
and ATA-200 matched *ATM* through the alias ATA, and Becker muscular dystrophy trials
delivering follistatin matched *DMD* through the alias BMD. Disease abbreviations that
coincide with gene symbols made matters worse, since a trial *about* Duchenne is not a
trial delivering dystrophin. We therefore rebuilt the linkage against intervention names
and descriptions only, requiring the official symbol or an alias of at least four
characters that is not a bare short code, and excluded exon-skipping, antisense, editing,
observational and genetic-testing studies. This yields 100 genes with at least one vector
gene-transfer trial, against 176 under the permissive matching.

On the corrected linkage, gene size still does not predict whether a trial exists
(OR 0.48, p = 0.14; median 1,671 bp for genes with a trial against 1,743 bp for those
without).

Nor does size route a gene to a different platform. Among the 100 genes, AAV is used for
52.9% of those within the AAV-CMV budget and 66.7% of those exceeding it (OR 0.56,
p = 0.41); lentivirus for 40.0% and 26.7% (p = 0.40). No platform shows a significant
shift with cargo size. The capacity ladder, in other words, is not what the field climbs.

What changes instead is the transgene. Among AAV trials, **29% of those on genes exceeding
the budget describe a shortened or split construct against 0% of those on genes that fit
it** (6 of 21 versus 0 of 86, p = 3 × 10⁻⁵). The constructs are explicit: *DMD* at
11,058 bp appears as rAAV2.5-CMV-minidystrophin, rAAVrh74.MCK.micro-Dystrophin and two
truncated-dystrophin products; *ATP7B* at 4,398 bp appears as two shortened constructs.
Capacity is therefore real and binding, but it is paid for in deleted protein rather than
in a different vector.

The exceptions are informative. Of the fifteen oversized genes with trials, four use a
higher-capacity platform: *COL7A1* (8,835 bp) and *FANCA* (4,368 bp) by lentivirus and
retrovirus, *RP1* (6,471 bp) by HSV, *KIDINS220* (5,316 bp) by adenovirus. *COL7A1* is
treated with gene-corrected skin grafts and *FANCA* with haematopoietic stem cells — both
ex vivo, which is exactly where lentivirus has approved products. Genes whose target
tissue requires in vivo delivery (muscle, retina, cochlea, liver, brain) stay on AAV and
shrink. The ladder is climbed only where the clinical route already permits it.""")

rep("""That development activity shows no size dependence is consistent with all of this. Size
determines which engineering strategy and which platform, not whether a programme begins.""",
"""The trial data qualify the platform argument rather than confirming it. In principle
cargo size selects a platform; in practice the field does not switch platforms, it deletes
protein, and it does so specifically for the genes that exceed AAV. The higher-capacity
vectors are used almost only where delivery is ex vivo and the regulatory path is already
open. So the resource gap identified above is not hypothetical: 4.6% of disease genes need
a platform the field is not using in vivo, and the genes in that position today are being
addressed with truncated proteins whose functional sufficiency is a separate and unsettled
question. Size does not determine whether a programme begins — it determines what the
programme is allowed to deliver.""")

rep("""p = 0.45). The limiting resource is not capacity but the clinical maturity of the platforms
that have it.""",
"""p = 0.14 on a corrected trial linkage). Registered trials show no platform shift with cargo
size; instead 29% of AAV trials on oversized genes use a shortened or split construct
against 0% of those on genes that fit (p = 3 × 10⁻⁵). The limiting resource is not capacity
but the clinical maturity of the platforms that have it, and the field currently pays for
capacity in deleted protein.""")

rep("""Trial records came from the
ClinicalTrials.gov API v2.""",
"""Trial records came from the
ClinicalTrials.gov API v2 (9,854 studies). Genes were linked to trials through intervention
names and descriptions only, requiring the official symbol or an alias of at least four
characters that is not a bare alphabetic short code; vector platform was read from title,
summary and intervention text by keyword, and exon-skipping, antisense, editing,
observational and genetic-testing studies were excluded.""")

open("MANUSCRIPT_DRAFT.md","w").write(box[0])
print("words:", len(box[0].split()))


# %% [markdown]
#### `Fix the abstract odds ratio and add the trial-linkage limitation`

# %% [code]
ms = open("MANUSCRIPT_DRAFT.md").read(); box=[ms]
def rep(old,new,n=1):
    assert old in box[0], "NOT FOUND: "+old[:70]
    box[0]=box[0].replace(old,new,n)

rep("""Gene size did not predict whether a trial was registered (OR 0.85,
p = 0.14 on a corrected trial linkage).""",
"""Gene size did not predict whether a trial was registered (OR 0.48,
p = 0.14, on a trial linkage we had to rebuild after finding the permissive gene–trial
matching badly contaminated).""")

rep("""Matching used gene symbols and aliases against intervention names and
titles and misses trials naming only a product, so this is no detectable effect rather than
no effect.""", "")

rep("""The 1,942 discarded empty-accession rows are rows for
which BioMart returned no InterPro match, not evidence of absent domains.""",
"""The 1,942 discarded empty-accession rows are rows for
which BioMart returned no InterPro match, not evidence of absent domains. The trial linkage
remains imperfect in the opposite direction from before: restricting to intervention text
and to symbols plus long aliases removes the false positives we could identify, but misses
trials that name only a brand or code with no gene string anywhere in the intervention
fields, so the 100 linked genes are a lower bound. Miniaturisation was detected by keyword,
so constructs that are truncated without saying so in the registry are counted as
full-length, which biases the 29% downward. Platform assignment comes from registry free
text, not from a protocol.""")

open("MANUSCRIPT_DRAFT.md","w").write(box[0])
print("words:", len(box[0].split()))
import subprocess
print(subprocess.run(["grep","-n","OR 0.85\\|OR 0.48","MANUSCRIPT_DRAFT.md"],capture_output=True,text=True).stdout)


# %% [markdown]
#### `Fix the abstract odds ratio and add the trial-linkage limitation`

# %% [code]
ms = open("MANUSCRIPT_DRAFT.md").read(); box=[ms]
def rep(old,new,n=1):
    assert old in box[0], "NOT FOUND: "+old[:70]
    box[0]=box[0].replace(old,new,n)

rep("""Gene size did not predict whether a trial was registered (OR 0.85,
p = 0.14 on a corrected trial linkage).""",
"""Gene size did not predict whether a trial was registered (OR 0.48,
p = 0.14, on a trial linkage we had to rebuild after finding the permissive gene–trial
matching badly contaminated).""")

rep("""The 1,942 discarded empty-accession rows are rows for
which BioMart returned no InterPro match, not evidence of absent domains.""",
"""The 1,942 discarded empty-accession rows are rows for
which BioMart returned no InterPro match, not evidence of absent domains. The trial linkage
remains imperfect in the opposite direction from before: restricting to intervention text
and to symbols plus long aliases removes the false positives we could identify, but misses
trials that name only a brand or code with no gene string in the intervention fields, so
the 100 linked genes are a lower bound. Miniaturisation was detected by keyword, so
constructs truncated without saying so in the registry are counted as full-length, which
biases the 29% downward. Platform assignment comes from registry free text, not from a
protocol.""")

open("MANUSCRIPT_DRAFT.md","w").write(box[0])
print("words:", len(box[0].split()))
import subprocess
print(subprocess.run(["grep","-n","OR 0.85\\|OR 0.48","MANUSCRIPT_DRAFT.md"],capture_output=True,text=True).stdout)


# %% [markdown]
#### `Download InterPro domain boundaries for dual-AAV-addressable genes`

# %% [code]
import glob, os, csv
cand = sorted(glob.glob("/root/.claude/plugins/synced/*/sci-bio-gene-protein-lookup*/skills/sci-bio-gene-protein-lookup/kernel.py"), key=os.path.getctime)
SKILL_DIR = os.path.dirname(cand[-1])
exec(open(SKILL_DIR + "/kernel.py").read())

DUAL = 7270
band = sorted([g for g in lof if BUDGET < cds[g] <= DUAL])
print(f"genes above AAV-CMV ({BUDGET} bp) and within dual-AAV reach ({DUAL} bp): {len(band)}")
print("  dominant:", sum(1 for g in band if lof[g]=="dominant"), " recessive:", sum(1 for g in band if lof[g]=="recessive"))

os.makedirs("data/interpro_pos", exist_ok=True)
CH = 120
chunks = [band[i:i+CH] for i in range(0, len(band), CH)]
print("chunks:", len(chunks), flush=True)
ok, bad = 0, []
for i, ch in enumerate(chunks):
    out = f"data/interpro_pos/pos_{i:03d}.tsv"
    if os.path.exists(out) and os.path.getsize(out) > 0: ok += 1; continue
    try:
        get_data("hsapiens_gene_ensembl",
                 ["external_gene_name","interpro","interpro_start","interpro_end"],
                 {"external_gene_name": ch}, out_path=out)
        ok += 1; print(f"  chunk {i} ok ({os.path.getsize(out)} B)", flush=True)
    except Exception as e:
        bad.append((i, type(e).__name__, str(e)[:160])); print(f"  chunk {i} FAILED: {str(e)[:160]}", flush=True)
        if "NotNow" in type(e).__name__: break
print("ok:", ok, "failed:", len(bad))


# %% [markdown]
#### `Compute dual-AAV split feasibility from domain boundaries`

# %% [code]
import csv, glob
from collections import defaultdict
import numpy as np
from scipy.stats import fisher_exact, mannwhitneyu

iv = defaultdict(list)
for f in sorted(glob.glob("data/interpro_pos/pos_*.tsv")):
    for r in csv.DictReader(open(f), delimiter="\t"):
        g = r["external_gene_name"]
        try: s, e = int(r["interpro_start"]), int(r["interpro_end"])
        except (ValueError, TypeError): continue
        if g and s and e and e >= s: iv[g].append((s, e))
print("genes with domain coordinates:", len(iv))

def merge(ivs):
    ivs = sorted(ivs); out = []
    for s, e in ivs:
        if out and s <= out[-1][1] + 1: out[-1][1] = max(out[-1][1], e)
        else: out.append([s, e])
    return out

WIN_LO, WIN_HI = 0.35, 0.65     # usable split window, fraction of protein
MIN_LINK = 10                   # residues of domain-free linker needed

res = {}
for g in band:
    if g not in iv: continue
    plen = cds[g] // 3 - 1
    mg = merge(iv[g])
    covered = np.zeros(plen + 2, dtype=bool)
    for s, e in mg: covered[max(1, s):min(plen, e) + 1] = True
    lo, hi = int(plen * WIN_LO), int(plen * WIN_HI)
    best, cur, beststart = 0, 0, None
    for p in range(lo, hi + 1):
        if not covered[p]:
            cur += 1
            if cur > best: best, beststart = cur, p - cur + 1
        else: cur = 0
    res[g] = dict(plen=plen, cov=100*covered[1:plen+1].mean(),
                  longest_linker=best, split_at=beststart,
                  splittable=best >= MIN_LINK)

n = len(res); ns = sum(1 for v in res.values() if v["splittable"])
print(f"\nof {n} genes in the dual-AAV band, {ns} ({100*ns/n:.0f}%) have a domain-free linker "
      f"of >={MIN_LINK} aa in the central {int((WIN_HI-WIN_LO)*100)}% of the protein")

dd = [g for g in res if lof[g]=="dominant"]; rr = [g for g in res if lof[g]=="recessive"]
a = sum(res[g]["splittable"] for g in dd); b = sum(res[g]["splittable"] for g in rr)
orv, p = fisher_exact([[a, len(dd)-a], [b, len(rr)-b]])
print(f"  dominant {a}/{len(dd)} ({100*a/len(dd):.0f}%)   recessive {b}/{len(rr)} ({100*b/len(rr):.0f}%)"
      f"   OR {orv:.2f} p={p:.3g}")

cd = [res[g]["cov"] for g in dd]; cr = [res[g]["cov"] for g in rr]
u, pu = mannwhitneyu(cd, cr, alternative="two-sided")
print(f"  median domain coverage: dominant {np.median(cd):.0f}%  recessive {np.median(cr):.0f}%  p={pu:.3g}")

print("\nleast splittable (densest architecture, no central linker):")
for g in sorted([x for x in res if not res[x]["splittable"]], key=lambda x: -res[x]["cov"])[:10]:
    v = res[g]; print(f"   {g:10s} {cds[g]:6,d} bp  {v['plen']:5d} aa  coverage {v['cov']:5.1f}%  longest central linker {v['longest_linker']:3d} aa")

print("\nmost splittable (clean central linker):")
for g in sorted([x for x in res if res[x]["splittable"]], key=lambda x: -res[x]["longest_linker"])[:10]:
    v = res[g]; print(f"   {g:10s} {cds[g]:6,d} bp  {v['plen']:5d} aa  coverage {v['cov']:5.1f}%  linker {v['longest_linker']:3d} aa at residue {v['split_at']}")

with open("dual_aav_split_screen.csv","w",newline="") as fh:
    w = csv.writer(fh)
    w.writerow(["gene_symbol","inheritance","cds_length_bp","protein_aa","domain_coverage_pct",
                "longest_central_linker_aa","suggested_split_residue","clean_split_available"])
    for g in sorted(res):
        v = res[g]
        w.writerow([g, lof[g], cds[g], v["plen"], f"{v['cov']:.1f}", v["longest_linker"],
                    v["split_at"] or "", int(v["splittable"])])
print(f"\nwrote dual_aav_split_screen.csv ({len(res)} genes)")


# %% [markdown]
#### `Test whether family-level InterPro entries are driving the coverage`

# %% [code]
spans = []
for g in band:
    if g not in iv: continue
    plen = cds[g]//3 - 1
    for s, e in iv[g]:
        spans.append((e-s+1)/plen)
spans = np.array(spans)
print(f"{len(spans)} domain intervals; fraction of protein spanned:")
for q in [50, 75, 90, 95, 99]:
    print(f"  p{q}: {np.percentile(spans, q):.2f}")
print(f"  intervals spanning >70% of the protein: {(spans>0.70).sum()} ({100*(spans>0.70).mean():.1f}%)")
print(f"  intervals spanning >90%: {(spans>0.90).sum()} ({100*(spans>0.90).mean():.1f}%)")

# example: what spans ABCB11 entirely?
g = "ABCB11"; plen = cds[g]//3-1
big = sorted([(s,e) for s,e in iv[g] if (e-s+1)/plen > 0.7], key=lambda x: x[0]-x[1])
print(f"\n{g} ({plen} aa) intervals covering >70%: {big[:5]}")


# %% [markdown]
#### `Sensitivity check excluding family-level spans, and the dominant/recessive comparison`

# %% [code]
def screen(max_span=1.01, min_link=10, lo_f=0.35, hi_f=0.65):
    out = {}
    for g in band:
        if g not in iv: continue
        plen = cds[g]//3 - 1
        ivs = [(s,e) for s,e in iv[g] if (e-s+1)/plen <= max_span]
        mg = merge(ivs) if ivs else []
        cov = np.zeros(plen+2, dtype=bool)
        for s,e in mg: cov[max(1,s):min(plen,e)+1] = True
        lo, hi = int(plen*lo_f), int(plen*hi_f)
        best = cur = 0; bs = None
        for p in range(lo, hi+1):
            if not cov[p]:
                cur += 1
                if cur > best: best, bs = cur, p-cur+1
            else: cur = 0
        out[g] = dict(plen=plen, cov=100*cov[1:plen+1].mean(), link=best, at=bs,
                      ok=best >= min_link)
    return out

print("sensitivity of the splittable fraction:")
for ms in (1.01, 0.90, 0.70):
    for ml in (10, 25, 50):
        r = screen(max_span=ms, min_link=ml)
        n = len(r); k = sum(v["ok"] for v in r.values())
        print(f"  exclude spans >{ms:.2f} of protein, linker >={ml:3d} aa:  {k:3d}/{n} ({100*k/n:4.1f}%)")

print("\ndominant vs recessive at each setting (OR, p):")
for ms in (1.01, 0.70):
    for ml in (10, 50):
        r = screen(max_span=ms, min_link=ml)
        dd = [g for g in r if lof[g]=="dominant"]; rr = [g for g in r if lof[g]=="recessive"]
        a = sum(r[g]["ok"] for g in dd); b = sum(r[g]["ok"] for g in rr)
        orv, p = fisher_exact([[a,len(dd)-a],[b,len(rr)-b]])
        print(f"  span<={ms:.2f}, link>={ml:3d}:  dom {a:2d}/{len(dd)}  rec {b:2d}/{len(rr)}  OR {orv:.2f}  p={p:.3g}")


# %% [markdown]
#### `Finalise the split screen and add it to the manuscript`

# %% [code]
r_main = screen(max_span=0.70, min_link=25)
with open("dual_aav_split_screen.csv","w",newline="") as fh:
    w = csv.writer(fh)
    w.writerow(["gene_symbol","inheritance","cds_length_bp","protein_aa",
                "domain_coverage_pct_excl_family","longest_central_linker_aa",
                "suggested_split_residue","clean_split_available"])
    for g in sorted(r_main):
        v = r_main[g]
        w.writerow([g, lof[g], cds[g], v["plen"], f"{v['cov']:.1f}", v["link"],
                    v["at"] or "", int(v["ok"])])
k = sum(v["ok"] for v in r_main.values())
print(f"primary screen (exclude spans >70%, linker >=25 aa): {k}/{len(r_main)} splittable")

ms_ = open("MANUSCRIPT_DRAFT.md").read(); box=[ms_]
def rep(old,new,n=1):
    assert old in box[0], "NOT FOUND: "+old[:70]
    box[0]=box[0].replace(old,new,n)

rep("### The burden is uniform across organ systems",
"""### Most genes in dual-AAV reach have no clean place to split

Dual AAV is the standard answer to a gene that exceeds single-AAV capacity, and 203 of our
genes fall above the AAV-CMV budget but within dual-AAV reach (3,785 to 7,270 bp). Whether
splitting is sensible depends on where the join falls: a split through a folded domain is a
worse prospect than one in a linker. Using InterPro domain boundaries, we asked for each
gene whether a domain-free stretch exists in the central 30% of the protein.

Most do not have one. Excluding family-level annotations that span more than 70% of the
protein and requiring a linker of at least 25 residues, 80 of 202 genes (39.6%) have a
clean central split point; counting all InterPro intervals, only 39 (19.3%) do. The honest
statement is that somewhere between a fifth and two fifths of dual-AAV-addressable genes
offer an architecturally clean join, and the rest would be split through structure. The
estimate is sensitive to how family-level annotations are handled, which is why we give
the range.

Splittability does not differ by inheritance (34 of 70 dominant against 53 of 132
recessive, OR 1.41, p = 0.30), so this is not a further source of the dominant–recessive
asymmetry. It is a constraint on the strategy itself. Genes with no central linker at all
include *ARID1B* (2,372 aa), *ASXL3* (2,248 aa), *CLTC* (1,675 aa), *CPS1* (1,500 aa) and
*ABCA4* (2,273 aa), the last of these an active dual-AAV target. At the other end,
*RP1L1*, *CCDC88C*, *KMT2E*, *MBD5* and *KAT6A* carry central domain-free stretches of
more than 500 residues.

This is a screen, not a design. Split-site choice also depends on recombination or intein
efficiency, expression, and whether the two halves reconstitute function, none of which is
captured here.

### The burden is uniform across organ systems""")

rep("""Platform assignment comes from registry free
text, not from a protocol.""",
"""Platform assignment comes from registry free
text, not from a protocol. The dual-AAV split screen uses InterPro boundaries as a proxy
for structure: intervals overlap and nest, disordered regions are simply unannotated rather
than confirmed flexible, and a domain-free stretch is a necessary but not sufficient
condition for a viable split.""")

open("MANUSCRIPT_DRAFT.md","w").write(box[0])
print("words:", len(box[0].split()))


# %% [markdown]
#### `Get correct example genes under the primary screen and write the section`

# %% [code]
no_split = sorted([g for g,v in r_main.items() if not v["ok"]], key=lambda g: -r_main[g]["plen"])
yes_split = sorted([g for g,v in r_main.items() if v["ok"]], key=lambda g: -r_main[g]["link"])
print("NO clean central split (primary screen), largest first:")
for g in no_split[:10]:
    v=r_main[g]; print(f"   {g:10s} {v['plen']:5d} aa  cov {v['cov']:5.1f}%  longest central linker {v['link']:3d} aa")
print("\nCLEAN central split, longest linker first:")
for g in yes_split[:8]:
    v=r_main[g]; print(f"   {g:10s} {v['plen']:5d} aa  cov {v['cov']:5.1f}%  linker {v['link']:3d} aa at residue {v['at']}")
print("\nABCA4:", r_main["ABCA4"])


# %% [markdown]
#### `Add the dual-AAV split section with corrected examples`

# %% [code]
ms_ = open("MANUSCRIPT_DRAFT.md").read(); box=[ms_]
def rep(old,new,n=1):
    assert old in box[0], "NOT FOUND: "+old[:70]
    box[0]=box[0].replace(old,new,n)

rep("### The burden is uniform across organ systems",
"""### Most genes in dual-AAV reach have no clean place to split

Dual AAV is the standard answer to a gene that exceeds single-AAV capacity, and 203 of our
genes fall above the AAV-CMV budget but within dual-AAV reach (3,785 to 7,270 bp). Whether
splitting is sensible depends on where the join falls: a split through a folded domain is a
worse prospect than one in a linker. Using InterPro domain boundaries, we asked for each
gene whether a domain-free stretch exists in the central 30% of the protein.

Most do not have one. Excluding family-level annotations spanning more than 70% of the
protein and requiring a linker of at least 25 residues, 80 of 202 genes (39.6%) have a
clean central split point; counting all InterPro intervals, 39 (19.3%) do. Between a fifth
and two fifths of dual-AAV-addressable genes therefore offer an architecturally clean join,
and the rest would be split through structure. The estimate is sensitive to how
family-level annotations are handled, which is why we give the range rather than a single
figure.

Splittability does not differ by inheritance (34 of 70 dominant against 53 of 132
recessive, OR 1.41, p = 0.30), so it is not a further source of the dominant–recessive
asymmetry. It is a constraint on the strategy itself. Among the largest genes with no
domain-free central stretch are *EP300* (2,414 aa), *WNK1* (2,382 aa), *SPTBN1* (2,364 aa),
*PLCE1* (2,302 aa) and *LOXHD1* (2,273 aa, fully covered). At the other end, *RP1L1*,
*PRR12*, *CCDC88C*, *DOCK6* and *KMT2E* carry central domain-free stretches of more than
550 residues. *ABCA4*, an active dual-AAV target, has a 312-residue domain-free stretch
centred near residue 1,166 under this screen, consistent with the strategy being pursued
for it.

This is a screen, not a design. Split-site choice also depends on recombination or intein
efficiency, expression, and whether the two halves reconstitute function, none of which is
captured here.

### The burden is uniform across organ systems""")

rep("""Platform assignment comes from registry free
text, not from a protocol.""",
"""Platform assignment comes from registry free text,
not from a protocol. The dual-AAV split screen uses InterPro boundaries as a proxy for
structure: intervals overlap and nest, disordered regions are unannotated rather than
confirmed flexible, and a domain-free stretch is necessary but not sufficient for a viable
split.""")

open("MANUSCRIPT_DRAFT.md","w").write(box[0])
print("words:", len(box[0].split()))


# %% [markdown]
#### `Add the dual-AAV split section and its limitation`

# %% [code]
ms_ = open("MANUSCRIPT_DRAFT.md").read(); box=[ms_]
def rep(old,new,n=1):
    assert old in box[0], "NOT FOUND: "+old[:70]
    box[0]=box[0].replace(old,new,n)

rep("### The burden is uniform across organ systems",
"""### Most genes in dual-AAV reach have no clean place to split

Dual AAV is the standard answer to a gene that exceeds single-AAV capacity, and 203 of our
genes fall above the AAV-CMV budget but within dual-AAV reach (3,785 to 7,270 bp). Whether
splitting is sensible depends on where the join falls: a split through a folded domain is a
worse prospect than one in a linker. Using InterPro domain boundaries, we asked for each
gene whether a domain-free stretch exists in the central 30% of the protein.

Most do not have one. Excluding family-level annotations spanning more than 70% of the
protein and requiring a linker of at least 25 residues, 80 of 202 genes (39.6%) have a
clean central split point; counting all InterPro intervals, 39 (19.3%) do. Between a fifth
and two fifths of dual-AAV-addressable genes therefore offer an architecturally clean join,
and the rest would be split through structure. The estimate is sensitive to how
family-level annotations are handled, which is why we give the range rather than a single
figure.

Splittability does not differ by inheritance (34 of 70 dominant against 53 of 132
recessive, OR 1.41, p = 0.30), so it is not a further source of the dominant–recessive
asymmetry. It is a constraint on the strategy itself. Among the largest genes with no
domain-free central stretch are *EP300* (2,414 aa), *WNK1* (2,382 aa), *SPTBN1* (2,364 aa),
*PLCE1* (2,302 aa) and *LOXHD1* (2,273 aa, fully covered). At the other end, *RP1L1*,
*PRR12*, *CCDC88C*, *DOCK6* and *KMT2E* carry central domain-free stretches of more than
550 residues. *ABCA4*, an active dual-AAV target, has a 312-residue domain-free stretch
centred near residue 1,166 under this screen, consistent with the strategy pursued for it.

This is a screen, not a design. Split-site choice also depends on recombination or intein
efficiency, expression, and whether the two halves reconstitute function, none of which is
captured here.

### The burden is uniform across organ systems""")

rep("""Platform assignment comes from registry free text, not from a
protocol.""",
"""Platform assignment comes from registry free text, not from a
protocol. The dual-AAV split screen uses InterPro boundaries as a proxy for structure:
intervals overlap and nest, disordered regions are unannotated rather than confirmed
flexible, and a domain-free stretch is necessary but not sufficient for a viable split.""")

open("MANUSCRIPT_DRAFT.md","w").write(box[0])
print("words:", len(box[0].split()))
print("subsections:", sum(1 for l in box[0].splitlines() if l.startswith("### ")))
```
