## Supplementary material for "Beyond gene identity: annotation granularity, coding-length constraints and vector capacity in the assessment of gene therapy requirements": AUDIT.md

# Audit of supplied preliminary manuscript and figures

The preliminary manuscript offers a compelling testable narrative. Preserve its original files separately; do not present them as independently validated figures. This revision reproduces all five size-threshold counts, audits the stated panel inclusion rule and independently recalculates mechanism pooling. The source-level data behind the full MANE, GO and trial analyses are absent from the supplied files and prior archive.

| Claim | Audit outcome / required action |
|---|---|
| 394/1,667 above 3.1 kb; 477, 320, 106, 89 at other thresholds | Reproduced. Describe as arithmetic coding-length exceedance only. |
| All 1,667 are LOF by AR or HI3 rule | 1,643 satisfy stated high-evidence AR or HI3 proxy in current files; 24 do not. Obtain exact inclusion script. |
| 370 dominant and 1,245 recessive G2P LOF genes | Strict uniqueness yields 331 and 1,174; removing undetermined records first yields 373 and 1,248 before length matching. Original group sizes could reflect a different rule plus missing genome-wide lengths. Require exact script and full length export. |
| OR 1.91; independently replicated OR 1.80/1.90 | Abstract and results differ; full genome-wide length input required. Resources share literature and curation. |
| Exome era explains asymmetry | Require earliest disease-specific publication dates with provenance, formal inheritance × era interaction, effect sizes and uncertainty; assess curation lag and ascertainment. Do not infer causality from significance differences. |
| GO enrichments OR 8.1 and 10.7; two classes explain gap | Require raw gene–GO associations, stable GO IDs, background, tested term universe, FDR table, overlapping membership, and annotation density sensitivity. Class removal is descriptive attenuation, not mediation; ORs are non-collapsible. |
| Uniform across organs | Report heterogeneity and uncertainty, account for overlapping panels; absence of significance not equivalence. |
| 21 wrongly disqualified LOF pairs | 16 LOF + 5 undetermined pairs acquire first non-LOF label. Do not assert biological error. Four of the 16 have observed size above 3.1 kb in supplied subset. |
| All 89 exceed all clinically used platforms | Only exceed largest modeled threshold; not clinical feasibility. |
| Trial registration unrelated to size | Require registry snapshot, matching algorithm and manually validated precision/recall; avoid interpreting a null as no effect. |
| Novelty | Prior gene-therapy target prioritization and coding-length distributions exist (GENE TARGET, CNS AAV review). Distinguish the present quantitative annotation-granularity and missingness analyses; systematic novelty review still required. |

## Inputs needed to reproduce and potentially reinstate the original figures

- Full versioned Ensembl/MANE transcript and coding-length table, plus exact transcript-selection and gene-identifier mapping rules.
- Full gene–GO annotation table with term identifiers and ontology version, complete enrichment output including tested universe and adjusted p values, and the class membership table.
- Discovery-era input (gene–disease publication identifiers, actual publication dates and provenance), exact inclusion rules and model outputs.
- ClinicalTrials.gov snapshot, search/matching script and manually checked match sample.
- Original analysis scripts, environment versions and derived tables for the figures.

Do not silently substitute the supplied 1,667-gene panel for the full genome-wide dataset. The revised paper reports only the independently reproducible subset of the preliminary analysis and clearly separates the new hypotheses.
