## Supplementary material for "Beyond gene identity: annotation granularity, coding-length constraints and vector capacity in the assessment of gene therapy requirements": reanalyze.py

```
from pathlib import Path
import pandas as pd, numpy as np, matplotlib.pyplot as plt
from scipy.stats import fisher_exact
import hashlib, sys
root=Path(sys.argv[1]) if len(sys.argv)>1 else Path('/mnt/data/Gene_Therapy_Master_Research_Through_Stage_37/01_Raw_datasets')
out=Path(__file__).resolve().parent
p=pd.read_csv(root/'disease_gene_capacity_panel.csv'); v=pd.read_csv(root/'clingen_gene_validity.csv'); g=pd.concat([pd.read_csv(f) for f in sorted(root.glob('G2P_*.csv'))],ignore_index=True); assert len(g)==5022 and len(g.drop_duplicates())==3861; g=g.drop_duplicates('g2p id'); h=g[g.confidence.isin(['definitive','strong'])].copy(); h['id']='HGNC:'+h['hgnc id'].astype(int).astype(str); v=v[v.classification.isin(['Definitive','Strong'])]; key=v[['gene_symbol','hgnc_id']].drop_duplicates(); assert not key.gene_symbol.duplicated().any(); p=p.merge(key,on='gene_symbol',validate='one_to_one'); assert p.hgnc_id.is_unique
moi=v.groupby('hgnc_id').moi.agg(set); p['AR_high']=p.hgnc_id.map(moi).apply(lambda s:'AR' in s);p['HI3']=p.haploinsufficiency_code.eq(3);p['strict_proxy']=p.AR_high|p.HI3
thresholds=[2700,3100,3600,7000,7500]
size=pd.DataFrame([{'threshold_bp':t,'panel_n':len(p),'exceed_n':int((p.cds_length_bp>t).sum()),'exceed_pct':100*(p.cds_length_bp>t).mean(),'strict_proxy_n':int(p.strict_proxy.sum()),'strict_proxy_exceed':int((p.strict_proxy&(p.cds_length_bp>t)).sum())} for t in thresholds]);size.to_csv(out/'threshold_audit.csv',index=False)
rows=[]; merged={}
for label,z in [('strict',h),('exclude_undetermined',h[h['molecular mechanism']!='undetermined'])]:
 z=z.copy(); z['state']=list(zip(z['allelic requirement'],z['molecular mechanism'])); ct=z.groupby('id').state.nunique(); z=z[z.id.isin(ct[ct==1].index)].drop_duplicates('id'); z=z[(z['molecular mechanism']=='loss of function')&z['allelic requirement'].isin(['monoallelic_autosomal','biallelic_autosomal'])]; z=z.merge(p[['hgnc_id','cds_length_bp']],left_on='id',right_on='hgnc_id',how='left',validate='one_to_one');merged[label]=z
 for a,zz in z.groupby('allelic requirement'):
  N=len(zz); n=zz.cds_length_bp.notna().sum();
  for t in thresholds:
   x=int((zz.cds_length_bp>t).sum()); rows.append(dict(rule=label,allelic_requirement=a,threshold_bp=t,total=N,observed=n,missing=N-n,exceed=x,observed_pct=100*x/n,lower_pct=100*x/N,upper_pct=100*(x+N-n)/N,median_bp=zz.cds_length_bp.median()))
s=pd.DataFrame(rows);s.to_csv(out/'inheritance_missingness.csv',index=False)
contrasts=[]
for (rule,t),z in s.groupby(['rule','threshold_bp']):
 a=z[z.allelic_requirement=='monoallelic_autosomal'].iloc[0];b=z[z.allelic_requirement=='biallelic_autosomal'].iloc[0];OR,pval=fisher_exact([[a.exceed,a.observed-a.exceed],[b.exceed,b.observed-b.exceed]]);contrasts.append(dict(rule=rule,threshold_bp=t,complete_case_OR=OR,fisher_two_sided_p=pval,observed_difference_pp=a.observed_pct-b.observed_pct,lower_difference_pp=a.lower_pct-b.upper_pct,upper_difference_pp=a.upper_pct-b.lower_pct))
c=pd.DataFrame(contrasts);c.to_csv(out/'inheritance_contrasts.csv',index=False)
# disease-specific pooling independent recalculation
high=v[['hgnc_id','mondo_id']].drop_duplicates(); hh=h.rename(columns={'id':'hgnc_id','disease MONDO':'mondo_id'}); hh=hh[hh.mondo_id.notna()]; pairs=high.merge(hh[['hgnc_id','mondo_id']].drop_duplicates()); non={'gain of function','dominant negative','undetermined non-loss-of-function'}; known=non|{'loss of function'}; gm=h.groupby('id')['molecular mechanism'].agg(lambda x:set(x)&known).to_dict(); dm=hh.groupby(['hgnc_id','mondo_id'])['molecular mechanism'].agg(lambda x:set(x)&known).to_dict(); records=[]
for k in pairs.itertuples(index=False,name=None):
 d=dm[k]; gp=gm[k[0]]; t=hh[(hh.hgnc_id==k[0])&(hh.mondo_id==k[1])]; al=set(t['allelic requirement']); ap=set(h.loc[(h.id==k[0])&h['allelic requirement'].isin(al),'molecular mechanism'])&known;records.append(dict(hgnc_id=k[0],mondo_id=k[1],disease_labels='; '.join(sorted(d)),pooled_labels='; '.join(sorted(gp)),allele_labels='; '.join(sorted(ap)),added=len(gp-d),allele_added=len(ap-d),lof='loss of function' in d,nonlof=bool(d&non),pooled_nonlof=bool(gp&non),allele_nonlof=bool(ap&non),new_nonlof=bool(gp&non) and not bool(d&non)))
a=pd.DataFrame(records);a.to_csv(out/'mechanism_audit.csv',index=False); assert len(a)==713 and a.added.gt(0).sum()==46; assert a.new_nonlof.sum()==21
j=a.merge(p[['hgnc_id','cds_length_bp']],on='hgnc_id',how='left',validate='many_to_one'); j.to_csv(out/'joint_annotation_size.csv',index=False);print('panel',len(p),'strict',p.strict_proxy.sum(),'pairs',len(a),'new nonlof lof',sum(a.new_nonlof&a.lof),'new nonlof unknown',sum(a.new_nonlof&~a.lof),'LOF known length',sum(j.lof&j.cds_length_bp.notna()),'above',sum(j.lof&(j.cds_length_bp>3100)));print(s[s.threshold_bp==3100].to_string(index=False)); print(c[c.threshold_bp==3100].to_string(index=False));print(size.to_string(index=False)); print('allele',a.allele_added.gt(0).sum(),a.allele_added.sum(),a.allele_nonlof.sum());print('both',sum(j.lof&j.new_nonlof&(j.cds_length_bp>3100)))
pd.DataFrame([{'file':f.name,'sha256':hashlib.sha256(f.read_bytes()).hexdigest()} for f in sorted(root.glob('*.csv'))]).to_csv(out/'input_manifest.csv',index=False)
# figure 1: panel distribution and missingness. Use consistent palettes and explanatory labels.
plt.rcParams.update({'font.size':10,'font.family':'DejaVu Sans','axes.spines.top':False,'axes.spines.right':False,'axes.titleweight':'bold','savefig.dpi':300});teal='#087C88';grey='#8495A3';gold='#C38836'
fig,axs=plt.subplots(2,2,figsize=(11,7.7),layout='constrained');ax=axs[0,0];x=np.sort(p.cds_length_bp/1000); ax.step(x,np.arange(1,len(x)+1)/len(x),where='post',color=teal,lw=2);ax.set_xscale('log');ax.set(xlabel='Reported CDS length (kb)',ylabel='Cumulative fraction',title='a  Coding length in supplied panel (n=1,667)');ax.grid(alpha=.15)
ax=axs[0,1]; b=ax.bar([str(t/1000) for t in thresholds],size.exceed_pct,color=teal);ax.bar_label(b,labels=[f'{n}\n({pct:.1f}%)' for n,pct in zip(size.exceed_n,size.exceed_pct)],fontsize=9,padding=3);ax.set(ylim=(0,37),xlabel='Modeled CDS threshold (kb)',ylabel='Above threshold (%)',title='b  Size-only exclusion across scenarios')
ax=axs[1,0];z=s[(s.rule=='strict')&(s.threshold_bp==3100)].set_index('allelic_requirement');order=['monoallelic_autosomal','biallelic_autosomal'];zz=z.loc[order];ax.bar(['Monoallelic LOF','Biallelic LOF'],100*zz.observed/zz.total,color=[teal,grey]);ax.set(ylim=(0,100),ylabel='Length observed (%)',title='c  Unequal length availability');
for i,r in enumerate(zz.itertuples()):ax.text(i,100*r.observed/r.total+3,f'{r.observed}/{r.total}',ha='center')
ax=axs[1,1];
for i,r in enumerate(zz.itertuples()):ax.hlines(i,r.lower_pct,r.upper_pct,color=[teal,grey][i],lw=4);ax.plot(r.observed_pct,i,'o',color=[teal,grey][i],ms=8);ax.text(r.upper_pct+2,i,f'{r.lower_pct:.1f}–{r.upper_pct:.1f}%',va='center',fontsize=9)
ax.set(yticks=[0,1],yticklabels=['Monoallelic LOF','Biallelic LOF'],xlim=(0,92),xlabel='Above 3.1 kb (%)',title='d  Missing-length sensitivity bounds');ax.invert_yaxis();ax.grid(axis='x',alpha=.2);ax.text(.02,-.23,'Dots: complete-case proportions; lines: extreme missing-data bounds.',transform=ax.transAxes,fontsize=8)
fig.savefig(out/'figure1_verified_size.png',bbox_inches='tight');fig.savefig(out/'figure1_verified_size.svg',bbox_inches='tight');plt.close(fig)
fig,axs=plt.subplots(1,3,figsize=(11,3.7),layout='constrained');ax=axs[0];vals=[int(a.nonlof.sum()),int(a.allele_nonlof.sum()),int(a.pooled_nonlof.sum())];b=ax.bar(['Disease','Allelic\nmatched','Gene\npooled'],vals,color=[grey,teal,gold]);ax.bar_label(b,padding=3);ax.set(ylim=(0,92),ylabel='Pairs with non-LOF label',title='a  Mechanism pooling');ax=axs[1];b=ax.bar(['Allelic\nmatched','Gene\npooled'],[a.allele_added.gt(0).sum(),a.added.gt(0).sum()],color=[teal,gold]);ax.bar_label(b,padding=3);ax.set(ylim=(0,58),ylabel='Pairs acquiring labels',title='b  Additional labels');ax=axs[2];b=ax.bar(['LOF','Undetermined'],[sum(a.new_nonlof&a.lof),sum(a.new_nonlof&~a.lof)],color=[teal,grey]);ax.bar_label(b,padding=3);ax.set(ylim=(0,21),ylabel='New non-LOF pairs',title='c  Prior disease annotation');fig.savefig(out/'figure2_verified_mechanisms.png',bbox_inches='tight');fig.savefig(out/'figure2_verified_mechanisms.svg',bbox_inches='tight');plt.close(fig)
```
