## Supplementary material for "Beyond gene identity: annotation granularity, coding-length constraints and vector capacity in the assessment of gene therapy requirements": audit.py

```
from pathlib import Path
from collections import defaultdict,Counter
from itertools import combinations
import csv, hashlib, math
import pandas as pd
import numpy as np
P=Path(__file__).resolve().parent; I=P/'inputs'
results=[]
def check(name,actual,expected,scope='Independent arithmetic on archived inputs'):
    passed=bool(actual==expected);results.append((name,str(actual),str(expected),'PASS' if passed else 'FAIL',scope));return passed
def rows(name):
    with (I/name).open(newline='',encoding='utf-8-sig') as f:return list(csv.DictReader(f))
C=rows('clingen_gene_validity.csv');G=[r for p in sorted(I.glob('G2P_*.csv')) for r in rows(p.name)];uniq={r['g2p id']:r for r in G};h=[r for r in uniq.values() if r['confidence'] in ('definitive','strong')];c=[r for r in C if r['classification'] in ('Definitive','Strong')];k={(r['hgnc_id'],r['mondo_id']) for r in c};d=defaultdict(set);a=defaultdict(set);g=defaultdict(set);al=defaultdict(set);known={'loss of function','gain of function','dominant negative','undetermined non-loss-of-function'};non=known-{'loss of function'}
for r in h:
    gene='HGNC:'+r['hgnc id']; pair=(gene,r['disease MONDO']);m=r['molecular mechanism']; req=r['allelic requirement'];al[pair].add(req);d[pair];g[gene];
    if m in known:d[pair].add(m);g[gene].add(m);a[(gene,req)].add(m)
matched=k&set(d);check('Raw G2P rows',len(G),5022);check('Unique G2P IDs',len(uniq),3861);check('High-confidence G2P records',len(h),2929);check('ClinGen high-confidence pairs',len(k),2404);check('ClinGen high-confidence genes',len({x[0] for x in k}),2197);check('Gene-only matched ClinGen pairs',sum(x[0] in g for x in k),1714);check('Exact pairs',len(matched),713)
counts=Counter(); detail=[]
for gene,mondo in sorted(matched):
    pair=(gene,mondo);actual=d[pair];pooled=g[gene];restricted=set().union(*(a[(gene,req)] for req in al[pair]));added=pooled-actual;ra=restricted-actual
    for key,val in [('nonlof_actual',bool(actual&non)),('nonlof_pooled',bool(pooled&non)),('nonlof_restricted',bool(restricted&non)),('affected',bool(added)),('restricted_affected',bool(ra)),('labels',len(added)),('restricted_labels',len(ra)),('new_nonlof_lof',bool(pooled&non) and not bool(actual&non) and 'loss of function' in actual),('new_nonlof_unspecified',bool(pooled&non) and not bool(actual&non) and not actual)]:counts[key]+=int(val)
    detail.append(dict(hgnc_id=gene,mondo_id=mondo,actual='; '.join(sorted(actual)),pooled='; '.join(sorted(pooled)),restricted='; '.join(sorted(restricted)),added=len(added),restricted_added=len(ra)))
for key,exp in dict(nonlof_actual=56,nonlof_pooled=77,nonlof_restricted=71,affected=46,restricted_affected=33,labels=49,restricted_labels=35,new_nonlof_lof=16,new_nonlof_unspecified=5).items():check(key,counts[key],exp)
pd.DataFrame(detail).to_csv(P/'recomputed_mechanisms.csv',index=False)
lengths=[int(r['cds_length_bp']) for r in rows('disease_gene_capacity_panel.csv')];check('Panel size',len(lengths),1667)
for t,n in zip([2700,3100,3600,7000,7500],[477,394,320,106,89]):check('CDS above '+str(t),sum(x>t for x in lengths),n)
R=rows('combined_review.csv');check('Preliminary review classification',dict(Counter(r['status'] for r in R)),{'disease contrast supported':24,'added label supported in target':7,'unresolved or nuanced':15},'Recount of archived reviewer judgments, not independent adjudication')
D=rows('clinical_input.csv');H=rows('historical_input.csv');family={r['product']:r['platform'] for r in H};check('Historical product count',len(H),21);check('Inherited product count',len(D),12);cross=[(a,b) for a,b in combinations(D,2) if family[a['product']]!=family[b['product']]];check('Cross-family pairs',len(cross),39);check('Cross-family pairs sharing group',sum(a['group']==b['group'] for a,b in cross),0);check('Cross-family pairs sharing gene',sum(a['gene']==b['gene'] for a,b in cross),0)
# Family is a function of disease/gene iff every group maps to just one family; equivalently no rank increment for categorical indicators.
for col in ('gene','group'):
    groups=defaultdict(set)
    for r in D:groups[r[col]].add(family[r['product']])
    check('Family determined by '+col,all(len(v)==1 for v in groups.values()),True)
# Explicit comparator sets rather than complement rule.
comp=[{'Randomized parallel','Randomized within-patient'}, {'Randomized parallel','Randomized within-patient','External natural history'}, {'Randomized parallel','Randomized within-patient','External natural history','Within-patient lead-in'}];base={r['product'] for r in D if r['exclude_narrow_subgroup_ge5']=='True'}
for s,extra in enumerate([set(),{'Luxturna'},{'Luxturna','Lyfgenia'}]):
    for j,designs in enumerate(comp):
        eligible=[r['product'] for r in D if r['finite_course']=='True' and r['age_scope_match']=='True' and r['design'] in designs and r['product'] in base|extra];check(f'Joint documentation scenario {s+1}/{j+1}',len(eligible),[[0,3,6],[1,4,7],[1,4,7]][s][j])
for r in rows('hemophilia_input.csv'):
    n,b,s=map(int,[r['treated'],r['bleed_free'],r['reactive_steroid']]);vals=[]
    for x in range(n+1):
        if all(v>=0 for v in [x,b-x,s-x,n-b-s+x]):vals.append(b-x)
    check(r['study']+' intersection bounds',(min(vals),max(vals)),(25,34) if r['study']=='HOPE-B' else (1,17))
check('EMA positive classification range',(7,7+19),(7,26),'Aggregate source counts; classification not incidence')
check('Vyjuvek possible overall ADA count',(13,13+31-18),(13,26),'Aggregate source counts; classification not incidence')
for r in rows('surveillance_input.csv'):
    n=int(r['n']);check(r['report']+' illustrative upper percent',round(100*(1-math.exp(math.log(.05)/n)),3),{296:1.007,241:1.235,1595:.188}[n],'Conditional independent-binomial calculation; sample result not patient risk')
with (P/'audit_results.csv').open('w',newline='') as f:w=csv.writer(f);w.writerow(['check','observed','expected','status','scope']);w.writerows(results)
with (P/'input_hashes.sha256').open('w') as f:
    for file in sorted(I.iterdir()):f.write(f'{hashlib.sha256(file.read_bytes()).hexdigest()}  inputs/{file.name}\n')
print(Counter(x[3] for x in results));print([r for r in results if r[3]=='FAIL'])
assert all(r[3]=='PASS' for r in results)
```
