## Supplementary material for "Beyond gene identity: annotation granularity, coding-length constraints and vector capacity in the assessment of gene therapy requirements": README.md

# Complete validation and manuscript package

Start with the validated manuscript at the root, then read `Final_Validation/VALIDATION_REPORT.md`. The nine objectives remain fixed. The original master archive through Stage 37 and subsequent supporting packages are included under `Earlier_research/`. All numerical results remain conditional on archived data and definitions.

To reproduce the new checks, extract the archive, install pandas and numpy in a Python 3 environment, and run `python Final_Validation/audit.py`. Expected: 46 PASS. `build_revision.py` reconstructs the revised Word file from the previous integrated working manuscript at the archive root and the figure files. It requires python-docx and pandas. Full earlier analysis scripts are preserved in their original packages; they may require path adjustments after extraction.

The original Claude markdown and supplied figures are preserved separately as provisional supporting material, not verified findings. The package is a scientific review draft, not a submission-ready manuscript or a demonstration of a universal vector.
