## Supplementary material for "Beyond gene identity: annotation granularity, coding-length constraints and vector capacity in the assessment of gene therapy requirements": prepare_submission.py

```
from pathlib import Path
import re,sys,shutil
import pandas as pd,numpy as np
import matplotlib.pyplot as plt
from docx import Document
from docx.shared import Inches,Pt,RGBColor
from docx.oxml import OxmlElement
from docx.oxml.ns import qn
from docx.enum.text import WD_ALIGN_PARAGRAPH
from docx.enum.table import WD_TABLE_ALIGNMENT,WD_CELL_VERTICAL_ALIGNMENT
from scipy.stats import fisher_exact
B=Path(sys.argv[1]) if len(sys.argv)>1 else Path('/mnt/data'); O=B/'Publication_Package'; A=O/'analysis'; F=O/'figures'; F.mkdir(exist_ok=True); C=B/'capacity_revision'; D=Document(B/'Beyond_Gene_Identity_Unified_Revised.docx'); P=D.paragraphs
# Reproduce fixed population with original labels, before and after MANE coverage.
raw=pd.concat([pd.read_csv(f,dtype=str).fillna('') for f in (C/'G2P').glob('*.csv')]).drop_duplicates();raw=raw[raw.confidence.isin(['definitive','strong'])];groups=raw.groupby('gene symbol').apply(lambda z:set(zip(z['allelic requirement'],z['molecular mechanism'])),include_groups=False)
m=pd.read_csv(C/'gene_therapy_capacity_analysis/data_sources/mane_select_cds.tsv',sep='\t').dropna(subset=['cds_length','external_gene_name']).drop_duplicates('external_gene_name',keep='last').set_index('external_gene_name').cds_length;p=pd.read_csv(C/'gene_therapy_capacity_analysis/results_tables/disease_gene_capacity_panel.csv').set_index('gene_symbol').cds_length_bp
rows=[]
for a in ['monoallelic_autosomal','biallelic_autosomal']:
 genes=groups[groups.apply(lambda x:x=={(a,'loss of function')})].index
 for label,src in [('Panel',p),('MANE',m)]:
  v=src.reindex(genes);n=len(v);o=int((v>3100).sum());k=int(v.notna().sum());rows.append(dict(group=a,source=label,n=n,observed=k,over=o,median=v.median(),lower=o/n,upper=(o+n-k)/n,complete=o/k))
r=pd.DataFrame(rows);r.to_csv(A/'fixed_cohort_missingness.csv',index=False)
assert list(r.n)==[331,331,1174,1174] and list(r.observed)==[167,328,727,1172]
# Candidate keyword-positive records checked directly against supplied registry intervention text.
tr=pd.read_csv(C/'audit_outputs/trial_candidates.csv');q=tr[tr.aav & tr.keyword].copy();assert len(q)==6 and q.gene.nunique()==2
q['review_status']='Intervention text explicitly describes shortened therapeutic coding sequence';q[['gene','nct','title','review_status']].to_csv(A/'keyword_positive_review.csv',index=False)
# Rebuild Figure 4: avoid repetition of publication era and add omission sensitivity.
plt.rcParams.update({'font.family':'DejaVu Sans','font.size':9,'axes.spines.top':False,'axes.spines.right':False,'axes.labelsize':9,'axes.titlesize':11,'axes.titleweight':'bold','svg.fonttype':'none'})
teal='#087C88';grey='#899CA8';gold='#C6872C';ink='#203342'
df=pd.read_csv(C/'audit_outputs/g2p_gene_level.csv');cap=pd.read_csv(C/'audit_outputs/capacity.csv');loo=pd.read_csv(A/'leave_one_panel_out.csv',keep_default_na=False);
fig,ax=plt.subplots(2,2,figsize=(10,7.8),layout='constrained');
for cat,label,color in [('dominant','Monoallelic (n=370)',teal),('recessive','Biallelic (n=1,245)',grey)]:
 z=np.sort(df.loc[df.inheritance==cat,'length']/1000);ax[0,0].step(z,np.arange(1,len(z)+1)/len(z),where='post',label=label,color=color,lw=2)
ax[0,0].axvline(3.785,color=gold,ls='--');ax[0,0].set(xscale='log',xlabel='Coding sequence (kb)',ylabel='Cumulative fraction',title='a  Coding-length distributions');ax[0,0].legend(frameon=False,fontsize=8,loc='lower right')
sc=[2685,3785,4180,7270,8000,37000,150000];labels=['AAV / CAG','AAV / CMV','AAV / minimal','Dual AAV','Lentivirus','HD adenovirus','HSV amplicon'];z=cap.set_index('threshold').loc[sc];pct=z.fit/z.total*100;ax[0,1].barh(range(7),pct,color=[teal]*3+[grey,gold,'#635B80','#635B80']);ax[0,1].set(yticks=range(7),yticklabels=labels,xlim=(0,112),xlabel='Within modeled budget (%)',title='b  Numerical accommodation');ax[0,1].invert_yaxis();
for j,v in enumerate(pct):ax[0,1].text(v+1,j,f'{v:.1f}',va='center',fontsize=8)
z=cap.set_index('threshold').loc[[2685,3785,4180,7270,8000,9200]];a=ax[1,0];a.errorbar(z.OR,range(len(z)),xerr=[z.OR-z.low,z.high-z.OR],fmt='o',color=teal,capsize=3);a.axvline(1,color=grey,ls=':');a.set(xscale='log',yticks=range(len(z)),yticklabels=[f'{x/1000:.3f}' for x in z.index],xlabel='Monoallelic vs biallelic OR (95% CI)',ylabel='Threshold (kb)',title='c  Threshold sensitivity');a.invert_yaxis()
z=loo[loo.threshold==3785].copy();a=ax[1,1];
for j,t in enumerate(z.itertuples()):a.errorbar(t.OR,j,xerr=[[t.OR-t.CI_low],[t.CI_high-t.OR]],fmt='o',color=gold if t.omitted=='DD' else teal,capsize=3)
a.axvline(1,color=grey,ls=':');a.set(xscale='log',yticks=range(len(z)),yticklabels=['All panels' if x=='None' else 'Without '+x for x in z.omitted],xlabel='OR at 3.785 kb (95% CI)',title='d  Leave-one-panel-out sensitivity');a.invert_yaxis()
for ext in ['png','svg']:fig.savefig(F/f'Figure_4_capacity_panel_sensitivity.{ext}',dpi=400);plt.close(fig) if ext=='svg' else None
# New Figure 5: all panels based on reproducible export; full notebook plot archived separately.
fig,ax=plt.subplots(2,2,figsize=(10,7.4),layout='constrained'); dd=df.dropna(subset=['ipr']).copy();dd['group']=pd.cut(dd.ipr,[0,3,5,8,np.inf],labels=['1–3','4–5','6–8','≥9']);
for cat,label,color in [('dominant','Monoallelic',teal),('recessive','Biallelic',grey)]:
 z=dd[dd.inheritance==cat].groupby('group',observed=False).length.median()/1000;ax[0,0].plot(range(4),z,'o-',color=color,label=label)
ax[0,0].set(xticks=range(4),xticklabels=['1–3','4–5','6–8','≥9'],xlabel='Distinct InterPro accessions',ylabel='Median CDS (kb)',title='a  Length by annotation count');ax[0,0].legend(frameon=False)
a=ax[0,1];a.bar([0,1],[193/370*100,774/1245*100],color=[teal,grey]);a.set(xticks=[0,1],xticklabels=['Monoallelic','Biallelic'],ylim=(0,100),ylabel='Export coverage (%)',title='b  Unequal annotation availability');a.text(0,193/370*100+3,'193/370',ha='center');a.text(1,774/1245*100+3,'774/1,245',ha='center')
z=pd.read_csv(C/'audit_outputs/domain_complete_case.csv');z=z[z.term=='dominant'];a=ax[1,0];a.errorbar(z.OR,range(4),xerr=[z.OR-z.low,z.high-z.OR],fmt='o',color=teal,capsize=3);a.axvline(1,color=grey,ls=':');a.set(xscale='log',yticks=range(4),yticklabels=['Unadjusted','+ accession count','+ chromatin tag','+ both'],xlabel='Monoallelic OR (95% CI)',title='c  Complete-case regression (n=967)');a.invert_yaxis()
a=ax[1,1];tab=dd.groupby(['inheritance','group'],observed=False).over.agg(['sum','size']);
for j,(cat,label,color) in enumerate([('dominant','Monoallelic',teal),('recessive','Biallelic',grey)]):
 z=tab.loc[cat];a.bar(np.arange(4)+(j-.5)*.36,100*z['sum']/z['size'],.36,color=color,label=label)
a.set(xticks=range(4),xticklabels=['1–3','4–5','6–8','≥9'],xlabel='Distinct InterPro accessions',ylabel='Above 3.785 kb (%)',title='d  Exceedance within observed subset');a.legend(frameon=False,fontsize=8)
for ext in ['png','svg']:fig.savefig(F/f'Figure_5_interpro_complete_case.{ext}',dpi=400);plt.close(fig) if ext=='svg' else None
# Edit the unified manuscript without replacing its research question or results.
def put(i,s):P[i].text=s
put(1,'Original research | Retrospective computational analysis')
for i in [2,3]:P[i]._p.getparent().remove(P[i]._p)
put(5,'Background: Gene identity and coding-sequence (CDS) length inform gene therapy assessment, but neither alone captures disease-specific molecular requirements. We quantified the sensitivity of molecular and numerical payload assessments to annotation and cohort definitions.')
put(6,'Methods: ClinGen and seven Gene2Phenotype (G2P) panels were integrated by exact gene and disease identifiers. Mechanism pooling was compared with disease-specific annotation and allelic-requirement restriction. MANE Select lengths were matched to fixed and broader inheritance cohorts. Functional enrichment, panel omission, publication-history and nominal vector-capacity scenarios were analysed; registry and historical clinical evidence provided exploratory context.')
put(7,'Results: Across 713 matched pairs, unrestricted pooling increased non-loss-of-function labels from 56 to 77 (37.5%); allelic matching reduced the count to 71. In the fixed inheritance cohort, improved length coverage narrowed logical bounds on the monoallelic–biallelic difference above 3.1 kb from −31.82 to +55.80 percentage points to +12.15 to +13.22 points. In the broader cohort, exceedance of 3,785 bp was more frequent in monoallelic than biallelic genes (OR 2.04, 95% CI 1.54–2.69); omission of the developmental-disorders panel attenuated the estimate to 1.16 (0.74–1.82). Chromatin remodeling and extracellular matrix structural constituent tags were enriched above 3.1 kb (OR 8.14 and 10.70; adjusted q = 2.09 × 10⁻¹⁰ and 4.67 × 10⁻⁶).')
put(8,'Conclusions: Aggregation materially changes apparent molecular requirements. Coding-length disparities depend on curated cohort composition, and specific functional annotations are associated with modeled capacity constraints. Disease-specific mechanisms, numerical accommodation and clinical evidence should be evaluated separately.')
put(13,'Missing lengths can make group contrasts unidentifiable without assumptions. Any numerical threshold also represents a capacity scenario: AAV and other viral vector systems differ in nominal cargo space and biological and clinical properties [20–26]. Numerical fit cannot establish delivery feasibility.')
put(21,P[21].text+' MONDO is a harmonized disease terminology, but exact identifiers do not guarantee equivalence of curated disease definitions [31].')
put(27,'Coding-length data and cohort definitions')
put(28,P[28].text+' Ensembl release 116 is the reported source release [32].')
put(29,P[29].text+' In leave-one-panel-out sensitivity, the broader cohort was reconstructed after removing one source panel at a time, including re-deduplication and reclassification. These are overlapping sensitivity cohorts rather than independent replications.')
put(31,P[31].text+' A separate background sensitivity restricted enrichment to the 1,665 panel genes with at least one exported molecular-function or biological-process term; the same prevalence filter and multiplicity correction were applied. Even this restriction does not remove functional annotation bias [33].')
put(34,'Vector-associated coding-length budgets were modelled using literature-reported capacities [20–26] and analyst-selected cassette-overhead assumptions from the source analysis. These numerical scenarios are not measured product-specific capacities; the higher nominal cloning-capacity scenarios are included solely as arithmetic comparisons. All scenario values are listed in Table 5.')
put(35,'Clinical maturity is recorded separately from numerical fit. Investigational multi-vector approaches and larger-capacity vector systems cannot be equated with licensed in vivo gene replacement.')
put(39,'The supplied ClinicalTrials.gov API v2 snapshot contained 9,854 records [34]. The archived candidate links used gene symbols and restricted aliases matched to intervention text; vector and shortened-construct mentions were derived from keywords. We independently recounted links and unique genes from the supplied tables, inspected the six positive shortened-construct records against their intervention text and recorded clear false matches. A full independent adjudication of all links was not performed. The linkage universe was the selected ClinGen panel; absence of a candidate link is not evidence that no trial exists.')
put(44,'Fisher exact tests were used for proportions (two-sided except one-sided GO enrichment); Mann–Whitney U tests were two-sided. Odds ratio intervals are Wald intervals on the log odds ratio, with a 0.5 cell correction for interval estimation when needed. GO tests were adjusted by Benjamini–Hochberg across all prevalence-eligible terms per threshold; all other P values are nominal and exploratory. Logistic regression and HC3-robust OLS were used as described above. Inference is conditional on the curated snapshots; correlated panels, terms, records and repeated gene–trial links are not independent replications.')
put(46,'The accompanying archive contains the supplied inputs, source notebook, derived outputs, prior mechanism analyses and reproducible audit scripts. A separate implementation reproduced 46 archived arithmetic and consistency checks. The new fixed-cohort and panel-omission checks and the annotated-background enrichment sensitivity are reproduced by the submission scripts. Clinical extraction and literature classifications remain preliminary. The source notebook depends on an unavailable second InterPro annotation batch; its larger-model estimates are preserved in Supplementary Note 1 rather than treated as independently reproduced results.')
put(65,P[65].text.replace('independent retrieval','fixed-cohort MANE matching'))
put(70,P[70].text+' At the 3,785-bp scenario in the broader cohort, 98/370 monoallelic and 187/1,245 biallelic genes exceeded budget (OR 2.04, 95% CI 1.54–2.69; P = 1.22 × 10⁻⁶). The leave-one-panel-out analysis yielded ORs of 1.98–2.17 when any panel other than developmental disorders (DD) was omitted; omitting DD gave OR 1.16 (95% CI 0.74–1.82; P = 0.555; 30/163 and 99/607 above threshold). At 3.1 kb the corresponding DD-omitted OR was 1.12 (95% CI 0.74–1.67). Thus, the observed disparity is sensitive to the composition and reclassification of the curated cohort (Fig. 4d; Supplementary Data S1).')
put(72,P[72].text+' Restricting the background to 1,665 genes with molecular-function or biological-process annotations gave similar results (OR 8.13 and 10.68; q = 2.17 × 10⁻¹⁰ and 4.77 × 10⁻⁶, respectively), indicating that exclusion of the two genes lacking such tags does not explain these enrichments (Supplementary Data S2).')
put(73,P[73].text.replace('other genes','genes without the selected tags'))
put(77,P[77].text+' The DD-omission result provides direct evidence of sensitivity to curated panel composition; it does not identify the discovery technology or the underlying causal explanation.')
put(84,P[84].text+' The magnitude is also conditional on panel composition (Fig. 4d).')
put(85,'The smaller numerical budgets are motivated by AAV packaging studies [20,21]; higher-capacity values are literature-reported cloning or practical capacity scenarios [22–26]. None establishes clinical delivery, adequate expression or vector performance at the threshold.')
put(87,'Figure 4. Numerical capacity, inheritance and panel composition. (a) Empirical CDS distributions in the broader G2P cohort; dashed line, 3.785 kb. (b) Proportion of the selected 1,667-gene panel within each modeled budget. (c) Threshold-specific monoallelic versus biallelic odds ratios and 95% Wald intervals. (d) Reclassification and recalculation after omission of each G2P panel at 3.785 kb; intervals are nominal and cohorts overlap. DD, developmental disorders; HD, helper-dependent.')
put(89,'The revised candidate table contained 100 panel genes and 311 gene–trial links (274 distinct NCT identifiers), including 85 genes at or below 3,785 bp and 15 above it. Candidate links corresponded to 85/1,376 within-budget and 15/291 above-budget panel genes (OR 0.83, P = 0.588). The source G2P overlap estimate (OR 0.48, P = 0.141) is affected by panel-restricted ascertainment; it cannot be interpreted as an estimate of trial coverage in G2P.')
put(90,'Residual false matches include RP1 (an oncolytic product name) and KIDINS220 (an unrelated pancreatic cancer intervention). Table 6 is a description of candidate mentions before full link adjudication, not a measure of confirmed gene-replacement development.')
put(91,'Table 6. Candidate platform mentions among 100 linked panel genes (within-budget vs above-budget OR).')
put(92,'Among AAV candidate links, shortened-construct keywords occurred in 6/21 above-budget and 0/86 within-budget links. Inspection of the six positive intervention descriptions confirmed explicit shortened-transgene language for four DMD and two ATP7B links (Supplementary Data S3). The positive links represented two distinct genes: 2/10 versus 0/45 at gene level. These counts are descriptive because the remaining links and negative classifications have not been systematically validated; repeated links cannot be treated as independent observations.')
put(93,'Negative keywords do not establish full-length constructs; candidate linkage can err in either direction. The original nominal pair-level and gene-level Fisher results are preserved as exploratory calculations in Supplementary Note 1, not evidence of a general platform-selection pattern.')
put(98,'Figure 5. Exploratory protein-annotation analysis of the available InterPro export. (a) Median CDS by accession count; (b) export coverage by inheritance; (c) inheritance odds ratios and Wald intervals from complete-case models; (d) exceedance by observed accession-count bin and inheritance. All panels use the available export, not the unavailable second batch. Accession counts are not counts of independently resolved structural domains.')
old=P[99].text; split=old.index('For completeness, the original notebook reports');notebook=old[split:];put(99,old[:split]+'The larger notebook model is documented separately (Supplementary Note 1); it cannot be independently reproduced from the available export.')
put(109,'ClinGen, G2P and GENE TARGET already recognise disease-specific mechanisms and the importance of therapeutic suitability [1–6]. Our contribution is the magnitude and direction of annotation sensitivity measured on a fixed matched cohort, the partial mitigation under allelic restriction, and the preliminary review of added annotations. We do not claim that disease-specific mechanisms were previously unrecognised or that the review establishes a biological error rate.')
put(114,'GO enrichment supports nonuniform representation of functional annotations among genes above modeled thresholds. The annotated-background analysis indicates that the two genes without exported functional terms do not explain the enrichment. Nonetheless, study-dependent GO annotation density may alter individual term frequencies [33]. In the broader G2P cohort, incomplete GO coverage alters observed tag frequencies and attenuation estimates; neither the available InterPro model nor the notebook model establishes a causal proportion explained.')
put(115,'The publication-history interaction supports variation in continuous CDS length but the binary interaction is imprecise. The strong attenuation after DD-panel omission further establishes sensitivity to cohort composition. These findings argue against interpreting the observed contrast as a universal property of inheritance. They do not determine whether ascertainment, protein functions, disease composition or their combination is responsible. Direct testing would require verified discovery dates, panel-composition adjustment and mutability data [29].')
put(123,P[123].text+' Panel omission changes both available records and the membership of the broader LOF cohort, and cannot isolate a causal panel effect.')
put(126,P[126].text.replace('A comprehensive novelty assessment and external scientific review remain necessary.','The targeted literature assessment cannot establish publication priority; the preliminary case interpretations and clinical classifications require independent adjudication.'))
put(128,'Gene-level mechanism pooling changed molecular labels within a fixed matched disease cohort, and allelic restriction only partly mitigated this change. Improved transcript coverage identified the direction of a coding-length contrast in the strict cohort. In the broader cohort, the contrast was sensitive to developmental-disorders panel inclusion and specific functional annotations were enriched among longer genes. These observations distinguish annotation granularity, curated cohort composition, numerical accommodation and clinical evidence as separate sources of uncertainty in gene therapy assessment.')
put(129,'Data availability and declarations')
put(130,'Data and code availability: The accompanying reproducibility archive contains the exact input snapshots, source notebook, scripts, derived data, figures and prior analytical records. Supplementary Data S1–S4 provide panel-omission results, annotated-background enrichment, reviewed keyword-positive records and fixed-cohort missingness, respectively. The larger InterPro model cannot be reproduced without the second annotation batch. A public repository accession has not yet been assigned.')
put(131,'Ethics: This study uses public or archived gene–disease curation, transcript annotations and aggregate clinical information; no new individual-level participant data were collected. Author contributions, affiliations, funding, competing interests, institutional ethics determination where applicable, and the final AI-use declaration must be confirmed by the authors before submission (see author completion sheet).')
# Replace edited images and preserve the other three exact figure files.
# Refresh Figure 3 legend placement and add numeric availability labels.
fig,ax=plt.subplots(2,2,figsize=(10,7.6),layout='constrained')
for j,src in enumerate(['Panel','MANE']):
 z=r[r.source==src];bars=ax[0,0].bar(np.arange(2)+(j-.5)*.36,100*z.observed/z.n,.36,label=src,color=[grey,teal][j]);ax[0,0].bar_label(bars,labels=[f'{v:.1f}%' for v in 100*z.observed/z.n],padding=2,fontsize=8)
ax[0,0].set(xticks=[0,1],xticklabels=['Monoallelic','Biallelic'],ylim=(0,125),ylabel='Length observed (%)',title='a  Fixed-cohort coverage');ax[0,0].legend(frameon=False,loc='upper center',ncol=2,fontsize=8)
for j,z in enumerate(r.itertuples()):
 ax[0,1].plot([100*z.lower,100*z.upper],[j,j],color=teal if z.source=='MANE' else grey,lw=3);ax[0,1].plot(100*z.complete,j,'o',color=teal if z.source=='MANE' else grey)
ax[0,1].set(yticks=range(4),yticklabels=['Mono / panel','Mono / MANE','Bi / panel','Bi / MANE'],xlabel='Above 3.1 kb (%)',title='b  Logical missing-data bounds');ax[0,1].invert_yaxis()
g=pd.read_csv(C/'audit_outputs/go_3100.csv').set_index('term').loc[['chromatin remodeling','extracellular matrix structural constituent','chromatin organization','collagen fibril organization']];ax[1,0].errorbar(g.OR,range(4),xerr=[g.OR-g.low,g.high-g.OR],fmt='o',color=teal,capsize=3);ax[1,0].set(xscale='log',yticks=range(4),yticklabels=['Chromatin remodeling','ECM constituent','Chromatin organization','Collagen fibrils'],xlabel='Enrichment OR (95% CI)',title='c  Selected GO terms');ax[1,0].axvline(1,ls=':',color=grey);ax[1,0].invert_yaxis()
E=pd.read_csv(C/'audit_outputs/era.csv').iloc[:3];xx=np.arange(3);ax[1,1].bar(xx-.18,E.median1,.36,color=teal,label='Monoallelic');ax[1,1].bar(xx+.18,E.median0,.36,color=grey,label='Biallelic');ax[1,1].set(xticks=xx,xticklabels=['<11M','11–20M','≥20M'],xlabel='Earliest cited PMID',ylabel='Median CDS (bp)',title='d  Publication-proxy strata');ax[1,1].legend(frameon=False,fontsize=8,loc='upper left')
for ext in ['png','svg']:fig.savefig(F/f'Figure_3_fixed_cohort.{ext}',dpi=400)
plt.close(fig)
for idx,name in [(78,'Figure_3_fixed_cohort.png'),(86,'Figure_4_capacity_panel_sensitivity.png'),(97,'Figure_5_interpro_complete_case.png')]:
 for run in P[idx].runs:
  if run._r.xpath('.//w:drawing'):run._r.getparent().remove(run._r)
 P[idx].add_run().add_picture(str(F/name),width=Inches(6.2))
# References: expand verified metadata, add four method/data sources, renumber by first citation.
refs={i:P[132+i].text for i in range(1,31)}
refs.update({1:'Strande NT, Riggs ER, Buchanan AH, et al. Evaluating the clinical validity of gene-disease associations: an evidence-based framework developed by the Clinical Genome Resource. Am J Hum Genet. 2017;100:895–906. doi:10.1016/j.ajhg.2017.04.015.',2:'Thaxton C, Goldstein J, DiStefano M, et al. Lumping versus splitting: How to approach defining a disease to enable accurate genomic curation. Cell Genom. 2022;2:100131. doi:10.1016/j.xgen.2022.100131.',3:'Yates TM, Ansari M, Thompson L, et al. Curating genomic disease-gene relationships with Gene2Phenotype (G2P). Genome Med. 2024;16:127. doi:10.1186/s13073-024-01398-1.',5:'Chopra M, et al. GENE TARGET: A framework for evaluating Mendelian neurodevelopmental disorders for gene therapy. Mol Ther Methods Clin Dev. 2022. doi:10.1016/j.omtm.2022.08.007.',6:'Optimized GENE TARGET framework characterizes barriers to therapeutic development for monogenic neurodevelopmental disorders. Mol Ther Methods Clin Dev. 2026. doi:10.1016/j.omta.2026.201871. PMID:43034642.',7:'Wieland J, Jackson P, Penrod W, Nadauld S, Barrott J. Beyond Precision: A Multidimensional Framework for Selecting Genetic Medicine Platforms. Cells. 2026;15:1647. doi:10.3390/cells15181647.',8:'Murray LT, Yin Y, Phillips D, et al. Study Designs and Crafting Endpoints for Gene Therapy Development Programs in Rare Disease: A Narrative Review. Adv Ther. 2026;43:76–97. doi:10.1007/s12325-025-03385-3.',9:'Clinical landscape of gene therapy for rare diseases: a registry-based analysis of clinical trials and FDA-approved products. Gene Ther. 2026. doi:10.1038/s41434-026-00658-6.',14:'Morales J, Pujar S, Loveland JE, et al. A joint NCBI and EMBL-EBI transcript set for clinical genomics and research. Nature. 2022;604:310–315. doi:10.1038/s41586-022-04558-8.',15:'GeneReviews. Schinzel-Giedion Syndrome. NCBI Bookshelf. https://www.ncbi.nlm.nih.gov/books/NBK601394/.',17:'SCN5A Cardiomyopathy: from Ion Channel Dysfunction To Clinical Disease. Curr Cardiol Rep. 2025. doi:10.1007/s11886-025-02298-5.',18:'Leroy BP, Russell SR, Bennett J, et al. Five-year update for the phase III voretigene neparvovec study in biallelic RPE65 mutation-associated inherited retinal disease (conference abstract 89). Arch Dis Child. 2021;106(Suppl 2):A37. https://adc.bmj.com/content/106/Suppl_2/A37.3.',30:'Blum M, Andreeva A, Florentino LC, et al. InterPro: the protein sequence classification resource in 2025. Nucleic Acids Res. 2025;53:D444–D456. doi:10.1093/nar/gkae1082.',31:'Mondo: integrating disease terminology across communities. Genetics. 2026;232:iyaf215. doi:10.1093/genetics/iyaf215.',32:'Ensembl 2026. Nucleic Acids Res. 2026;54:D1053–D1060. doi:10.1093/nar/gkaf1239.',33:'Gillis J, Pavlidis P. Assessing identity, redundancy and confounds in Gene Ontology annotations over time. Bioinformatics. 2013;29:476–482. doi:10.1093/bioinformatics/bts727.',34:'National Library of Medicine. ClinicalTrials.gov API version 2.0. https://www.clinicaltrials.gov/data-api/api.'})
refs.update({10:'Cuker A, Kavakli K, Frenzel L, et al. Gene therapy with fidanacogene elaparvovec in adults with hemophilia B. N Engl J Med. 2024;391:1108–1118. doi:10.1056/NEJMoa2302982.',11:'Kavakli K, Cuker A, Frenzel L, et al. Health-related quality of life in adults with hemophilia B after gene therapy with fidanacogene elaparvovec: results from the BENEGENE-2 trial. J Thromb Haemost. 2026;24:132–145. doi:10.1016/j.jtha.2025.09.029.',13:'Pipe SW, Leebeek FWG, Recht M, et al. Gene therapy with etranacogene dezaparvovec for hemophilia B. N Engl J Med. 2023;388:706–718. doi:10.1056/NEJMoa2211644.',19:'Samelson-Jones BJ, Rasko JEJ, Ducore JM, et al. Safety, efficacy, and patient-reported outcomes 6 years after fidanacogene elaparvovec in adults with hemophilia B. Blood Adv. 2026;10:3517–3526. doi:10.1182/bloodadvances.2025019174.'})
# Reference 6 metadata title journal from DOI prefix and indexed publication; other title-led entries retained if author not established.
order=[]
def expand(s):
 out=[]
 for part in s.replace('–','-').split(','):
  part=part.strip()
  if '-' in part:
   a,b=map(int,part.split('-'));out+=list(range(a,b+1))
  else:out.append(int(part))
 return out
pat=re.compile(r'\[([0-9,\s–-]+)\]')
for p0 in P[:132]:
 for match in pat.finditer(p0.text):
  for n in expand(match.group(1)):
   if n not in order:order.append(n)
assert set(order)<=set(refs)
num={v:i+1 for i,v in enumerate(order)}
for p0 in P[:132]:
 if pat.search(p0.text):p0.text=pat.sub(lambda m:'['+', '.join(str(num[x]) for x in expand(m.group(1)))+']',p0.text)
for p0 in P[133:]:p0._p.getparent().remove(p0._p)
for n in order:
 pp=D.add_paragraph(f'{num[n]}. {refs[n]}',style='Compact');pp.paragraph_format.left_indent=Inches(.24);pp.paragraph_format.first_line_indent=Inches(-.24);pp.paragraph_format.space_after=Pt(5)
# Typography and formatting, journal-neutral clean manuscript.
for st in ['Normal','Body Text','First Paragraph']:
 s=D.styles[st];s.font.name='Times New Roman';s.font.size=Pt(11.5);s.font.color.rgb=RGBColor.from_string('202020');s.paragraph_format.space_after=Pt(6);s.paragraph_format.line_spacing=1.15
for st,sz in [('Title',18),('Subtitle',11),('Heading 1',14),('Heading 2',12)]:
 s=next(x for x in D.styles if x.name==st);s.font.name='Times New Roman';s.font.size=Pt(sz);s.font.color.rgb=RGBColor.from_string('202020');s.font.bold=(st!='Subtitle')
D.styles['Compact'].font.name='Times New Roman';D.styles['Compact'].font.size=Pt(10.5)
for sec in D.sections:
 sec.page_width=Inches(8.5);sec.page_height=Inches(11);sec.top_margin=Inches(.85);sec.bottom_margin=Inches(.85);sec.left_margin=Inches(.95);sec.right_margin=Inches(.95)
 footer=sec.footer.paragraphs[0];footer.clear();footer.alignment=WD_ALIGN_PARAGRAPH.RIGHT; rr=footer.add_run();fld=OxmlElement('w:fldSimple');fld.set(qn('w:instr'),'PAGE');rr._r.addnext(fld)
for t in D.tables:
 t.alignment=WD_TABLE_ALIGNMENT.CENTER
 for i,row in enumerate(t.rows):
  if i==0 and row._tr.find('.//'+qn('w:tblHeader')) is None:row._tr.get_or_add_trPr().append(OxmlElement('w:tblHeader'))
  trpr=row._tr.get_or_add_trPr();trpr.append(OxmlElement('w:cantSplit'))
  for cell in row.cells:
   cell.vertical_alignment=WD_CELL_VERTICAL_ALIGNMENT.CENTER
   for pp in cell.paragraphs:
    pp.paragraph_format.space_after=Pt(3);pp.paragraph_format.space_before=Pt(3);pp.paragraph_format.line_spacing=1.0;pp.paragraph_format.keep_with_next=False
    for run in pp.runs:run.font.name='Times New Roman';run.font.size=Pt(10);run.bold=i==0
# Keep Table 3 together to prevent isolated first data row on previous page.
for row in D.tables[2].rows[:-1]:
 for cell in row.cells:
  for pp in cell.paragraphs:pp.paragraph_format.keep_with_next=True
for i,p0 in enumerate(D.paragraphs):
 if p0.text.startswith('Figure '):
  p0.paragraph_format.keep_together=True;p0.paragraph_format.space_after=Pt(9)
  for run in p0.runs:run.font.size=Pt(10)
 if p0.text.startswith('Table '):p0.paragraph_format.keep_with_next=True
 if p0._p.xpath('.//w:drawing'):p0.paragraph_format.keep_with_next=True;p0.alignment=WD_ALIGN_PARAGRAPH.CENTER
# Extract actual embedded figures in order for journal submission; avoid rel filenames that differ from figure order.
for j,shape in enumerate(D.inline_shapes,1):
 blip=shape._inline.xpath('.//a:blip')[0];part=D.part.related_parts[blip.get(qn('r:embed'))];(F/f'Figure_{j}_embedded.png').write_bytes(part.blob)
 # Accessible figure description
 shape._inline.docPr.set('descr',f'Figure {j}. See the associated figure legend for panel descriptions and statistical definitions.')
D.core_properties.title=P[0].text;D.core_properties.author='';D.core_properties.subject='Retrospective computational analysis';D.core_properties.comments=''
D.save(B/'Beyond_Gene_Identity_Submission_Manuscript.docx')
# Supplement preserves estimates not independently reproduced and candidate-link sensitivity.
(O/'SUPPLEMENTARY_NOTE_1.md').write_text('# Supplementary Note 1 — Exploratory and incomplete analyses\n\n## Source notebook InterPro model (not independently reproducible)\n\n'+notebook+'\n\nThe source notebook and original figures are preserved in capacity_revision/gene_therapy_capacity_analysis. The complete-case results in the main manuscript are separately reproduced from the available 967-gene export.\n\n## Registry keyword sensitivity (unadjudicated denominators)\n\nThe archived gene–trial count was 6/21 versus 0/86 (nominal two-sided Fisher P ≈ 3.0 × 10⁻⁵); the six hits corresponded to two genes, yielding 2/10 versus 0/45 (nominal P = 0.0303). The first analysis treats repeated gene–trial links as independent; neither test supports confirmatory inference because the links and negative keywords are incompletely validated. The six positive records were checked against their archived intervention descriptions.\n\n## Other earlier results\n\nAll original analyses, figures and source tables remain in the accompanying archives. The current paper prioritises the fixed mechanism cohort and coding-length analyses.\n')
(O/'reference_index.csv').write_text('number,reference\n'+'\n'.join(f'{num[n]},"{refs[n].replace(chr(34),chr(34)*2)}"' for n in order)+'\n')
print('references',len(order),'figures',len(D.inline_shapes),'tables',len(D.tables),'abstract words',sum(len(P[i].text.split()) for i in range(5,9)))
```
