## Supplementary material for "Beyond gene identity: annotation granularity, coding-length constraints and vector capacity in the assessment of gene therapy requirements": robustness.py

```
"""Recompute targeted cohort and annotation sensitivity from archived snapshots."""
from pathlib import Path
import pandas as pd, numpy as np
from scipy.stats import fisher_exact
from statsmodels.stats.multitest import multipletests
import sys
C=Path(sys.argv[1]) if len(sys.argv)>1 else Path(__file__).resolve().parents[1]/'capacity_revision'
O=Path(__file__).resolve().parent
S=C/'gene_therapy_capacity_analysis'; p=pd.read_csv(S/'results_tables/disease_gene_capacity_panel.csv')
m=pd.read_csv(S/'data_sources/mane_select_cds.tsv',sep='\t').dropna(subset=['external_gene_name','cds_length']); cds=m.drop_duplicates('external_gene_name',keep='last').set_index('external_gene_name').cds_length
files=sorted((C/'G2P').glob('*.csv'))
def contrast(z,t):
 a=z.loc[z.a=='monoallelic_autosomal','cds'];b=z.loc[z.a=='biallelic_autosomal','cds']; x=int((a>t).sum());y=int((b>t).sum());tab=np.array([[x,len(a)-x],[y,len(b)-y]],float);or_,pv=fisher_exact(tab); zt=tab+.5 if (tab==0).any() else tab; l=np.log(zt[0,0]*zt[1,1]/zt[0,1]/zt[1,0]);s=np.sqrt((1/zt).sum());return dict(n_mono=len(a),n_bi=len(b),above_mono=x,above_bi=y,OR=or_,CI_low=np.exp(l-1.96*s),CI_high=np.exp(l+1.96*s),p=pv)
rows=[]
for omit in [None]+files:
 g=pd.concat([pd.read_csv(f,dtype=str).fillna('') for f in files if f!=omit],ignore_index=True).drop_duplicates();g=g[g.confidence.isin(['definitive','strong'])];g['a']=g['allelic requirement'];g['m']=g['molecular mechanism'];g=g[g.a.isin(['monoallelic_autosomal','biallelic_autosomal']) & g.m.isin(['loss of function','gain of function','dominant negative'])].copy();g['m']=g.m.replace({'gain of function':'nonLOF','dominant negative':'nonLOF'}); g=g[['gene symbol','a','m']].drop_duplicates();g=g[~g['gene symbol'].duplicated(keep=False)&g.m.eq('loss of function')].copy();g['cds']=g['gene symbol'].map(cds);g=g.dropna(subset=['cds']);
 for t in [3100,3785]:rows.append(dict(omitted='None' if omit is None else omit.name.split('_')[1],threshold=t,**contrast(g,t)))
r=pd.DataFrame(rows);r.to_csv(O/'leave_one_panel_out.csv',index=False);print(r.to_string(index=False))
go=pd.read_csv(S/'data_sources/go_terms.tsv',sep='\t').dropna(subset=['name_1006']);go=go[go.namespace_1003.isin(['molecular_function','biological_process'])];cov=set(go.external_gene_name); pp=p[p.gene_symbol.isin(cov)];print('MF/BP covered',len(pp),'of',len(p))
rows=[]
for t in [3100,3785]:
 fg=set(pp.loc[pp.cds_length_bp>t,'gene_symbol']);bg=set(pp.loc[pp.cds_length_bp<=t,'gene_symbol']);rr=[]
 for term,z in go.groupby('name_1006'):
  a=len(set(z.external_gene_name)&fg); b=len(set(z.external_gene_name)&bg)
  if a+b<12:continue
  o,pv=fisher_exact([[a,len(fg)-a],[b,len(bg)-b]],alternative='greater');rr.append(dict(threshold=t,term=term,above_tagged=a,within_tagged=b,above_total=len(fg),within_total=len(bg),OR=o,p=pv))
 df=pd.DataFrame(rr);df['q']=multipletests(df.p,method='fdr_bh')[1];rows.append(df);print(df.sort_values('q').head(5).to_string(index=False))
pd.concat(rows).to_csv(O/'go_annotated_background.csv',index=False)
```
