## Supplementary material for "Beyond gene identity: annotation granularity, coding-length constraints and vector capacity in the assessment of gene therapy requirements": REVIEW.md

# Pre-submission scientific review | 10 December 2026

## Editorial recommendation
Major revision before journal submission. End the exploratory analysis phase; freeze the title, nine objectives, historical cohort and primary endpoints. The strongest claim is that the assessment of therapeutic evidence is sensitive to the unit of annotation, disease context, and reporting definitions. This is an exploratory original secondary-data study, not a systematic review, engineering study, or validated platform comparison.

## Corrections completed in this revision
- Rechecked 12 selected external claims (see source_crosswalk.csv). The earlier HOPE-B glucocorticoid extraction (9/54 for aminotransferase elevations) is corroborated by the original trial report. This does not represent all steroid use.
- Restored access to the previously blocked Zolgensma and eladocagene exuparvovec long-term reports; verified the reported horizons, not universal benefit.
- Verified six-year fidanacogene elaparvovec follow-up belongs to an earlier phase 1/2a cohort and not BENEGENE-2. The existing four-criterion endpoint is a product-level literature documentation count. A sensitivity check excluding Beqvez alone changes the broad journal scenario from 6/12 to 5/12 and the conference-inclusive scenario from 7/12 to 6/12; it does not certify that all other retained products have linked cohorts.
- Removed duplicated reporting of the annotation-pooling counts and internal references to alternate drafting tools; preserved the underlying results and fixed objectives.
- Added a general aim and interpretation of ideal requirements as clinical assessment criteria rather than a proposed engineered construct. No vector-family scores or universal feasibility claims are made.

## Essential reviewer tasks (not completed)
1. A second reviewer should independently extract the product inclusion criteria, endpoint definitions, follow-up source, exact study population, and denominators. Resolve discrepancies before locking the clinical database. The 46 computational checks validate archived arithmetic but not the source classifications.
2. Independently adjudicate the 46 affected molecular annotation pairs and document agreement and reasons for disagreement. Verify exact disease matching with ontology history. The supplied length panel is selected, not a genome-wide sample. Do not treat LOF as proof of gene-replacement eligibility.
3. Assess cell-state-specific activity and BBB transport with prespecified comparable measurement criteria. Available reports establish selected clinical activity, not a direct quantitative comparison. If adequate evidence is not found, retain explicitly unanswered objectives rather than inventing values.
4. Conduct a reproducible bibliographic search before making priority claims. Prior frameworks and landscape studies overlap with the general question. The candidate contribution is the integrated empirical analysis, not the invention of set differences, logical bounds, or matrix rank.
5. Verify all remaining references against the primary sources, archive source versions and confirm historical FDA inclusion rules. Finalize authorship, affiliations, funding, interests, author contributions, AI disclosure and data/code repository after author review. No journal submission has occurred.

## Decision on the alternative manuscript
Keep the protein-function and publication-era hypotheses in the supporting archive, not in the verified Results, until the full transcript, GO, publication and trial-matching data and scripts are obtained. This is not a change to the research objectives.

## Reproducibility
Run `python review.py` in this folder to reproduce the nine cohort-scope scenarios. The original validation archive contains the complete earlier analyses, figures, data and audit. The updated manuscript is a review copy, not the final submission version.
