## Supplementary material for "Beyond gene identity: annotation granularity, coding-length constraints and vector capacity in the assessment of gene therapy requirements": VALIDATION_REPORT.md

# Final validation report | 10 December 2026

## Scope and decisions
Original title and nine objectives remain fixed (OBJECTIVES.md). This is an exploratory retrospective analysis, not a systematic review, engineering design, platform ranking or clinical validation. The historical product cohort is 2017–2024; later publications provide selected follow-up, not a new approval inventory. Claude's separate protein-class and publication-era analysis is retained in the earlier archive as provisional because its complete MANE, GO, publication and trial-matching inputs were not supplied. No claim of a first-ever study is made.

## Reproducibility
Run `python audit.py` from this directory (Python 3, pandas, numpy). The audit uses a separate standard-library set-based implementation for the genomic analyses, explicit comparison categories and exact enumeration of feasible 2x2 tables. 46 arithmetic and consistency checks passed. These include some recounted or formula-derived quantities, not 46 independent scientific validations. `audit_results.csv` records each expected and observed result; `recomputed_mechanisms.csv` records pair-level results. `input_hashes.sha256` fixes the input snapshots. The original analysis scripts and derived outputs are preserved in the archived packages included in the master ZIP.

## Source validation and corrections
`source_audit.csv` records which selected external sources were checked and the level of verification. BENEGENE-2 bleed-free observation is week 12 to month 15; glucocorticoid use is an indication-specific marginal, not a temporally matched joint endpoint. For EMA, seven cases were classified CAR-positive tumor cells; other tested classifications may include low-copy detection not attributed to the tumor. Missingness bounds are for that classification, not any transgene detection, cancer incidence or causal attribution. Clinical documentation scenarios are based on archived classifications, not a new systematic extraction. Zolgensma and Kebilidi follow-up pages were inaccessible at recheck. No inference of equivalent study quality is intended.

## Novelty search
Targeted web searches on 10 December 2026 used terms covering ideal viral vector characteristics; multidimensional gene therapy platform frameworks; GENE TARGET; gene-disease-specific mechanism and ClinGen/G2P pooling; clinical vector landscape and determinants of translation; partial identification of joint clinical outcomes; disease confounding in platform comparisons; clinical cell-state and BBB evidence. The relevant prior work identified is indexed in source_audit.csv. This is a targeted overlap assessment, not a reproducible systematic bibliographic search with exhaustive screening. GENE TARGET and its revised version, Beyond Precision, and prior landscape studies overlap substantially with the general topic. The candidate original contribution is the linked empirical application of disease-specific annotation sensitivity, clinical comparability diagnostics, outcome bounds and evidence-definition sensitivity, not the invention of these mathematical methods or the conceptual importance of disease context. Priority cannot be established from the searches.

## Closure criteria
Computational consistency: passed for the 46 tested claims. Core external source checking: partial, as detailed in source_audit.csv. Direct matched initial cell-state-specific transduction and quantitative human BBB transport: not established by the extracted clinical evidence. Comparative cytotoxicity, systemic repeat administration and integration incidence: not established. Independent second-reviewer extraction and biological adjudication: not performed. Complete transcript/GO dataset and discovery-era scripts: unavailable. Author list, affiliation, funding, declarations, target journal and journal-specific formatting: require author confirmation. A manuscript is supplied for scientific review, not represented as submission-ready.
