## Supplementary figures and images for "Beyond gene identity: annotation granularity, coding-length constraints and vector capacity in the assessment of gene therapy requirements"

### Figure_S1.png

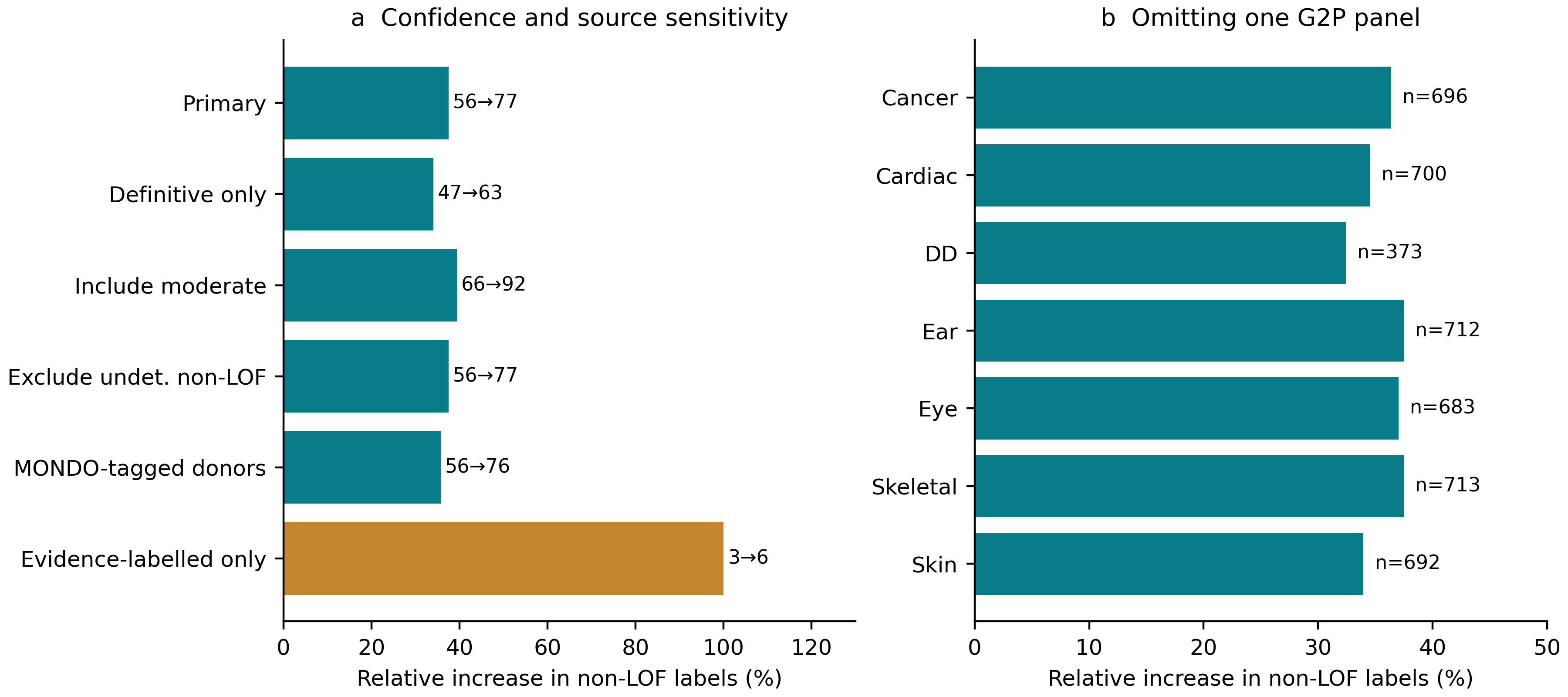

### Figure_S2.png

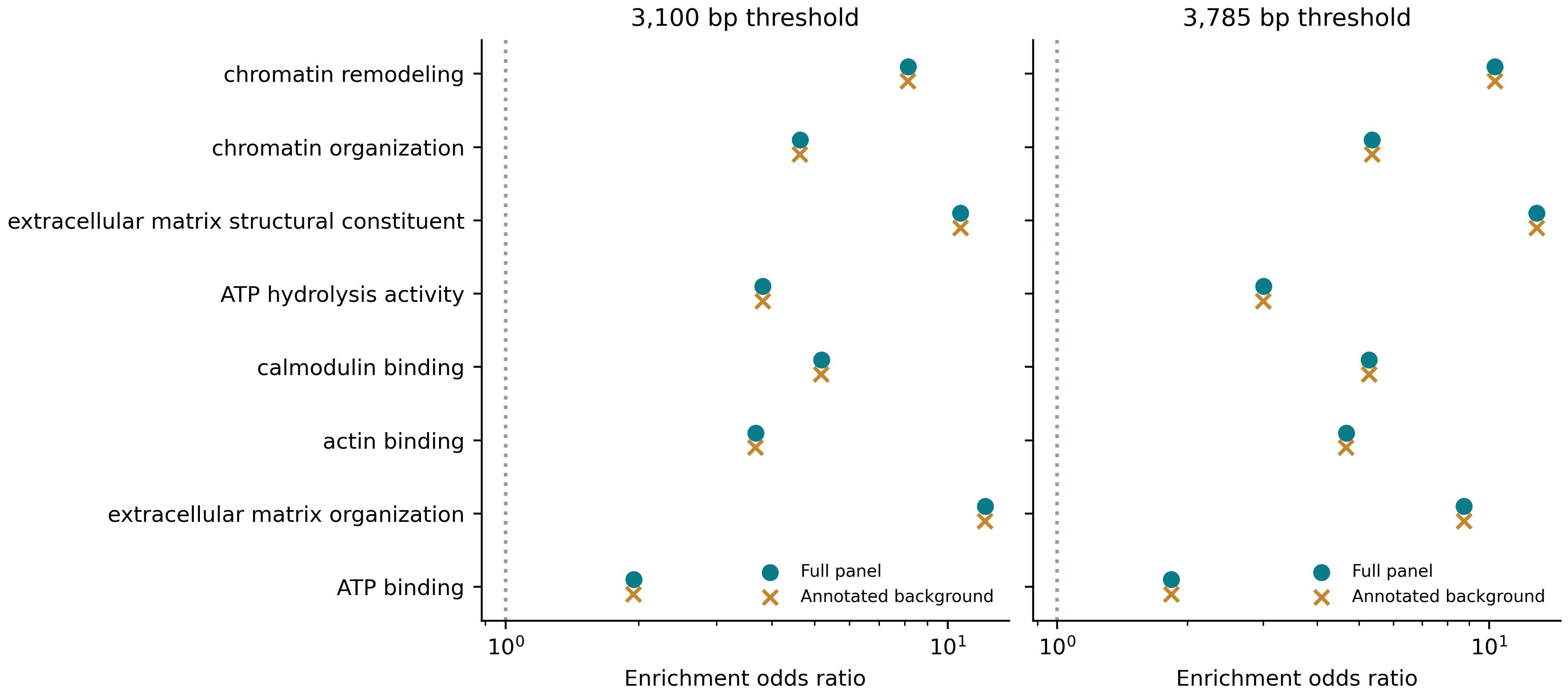

### Figure_S3.png

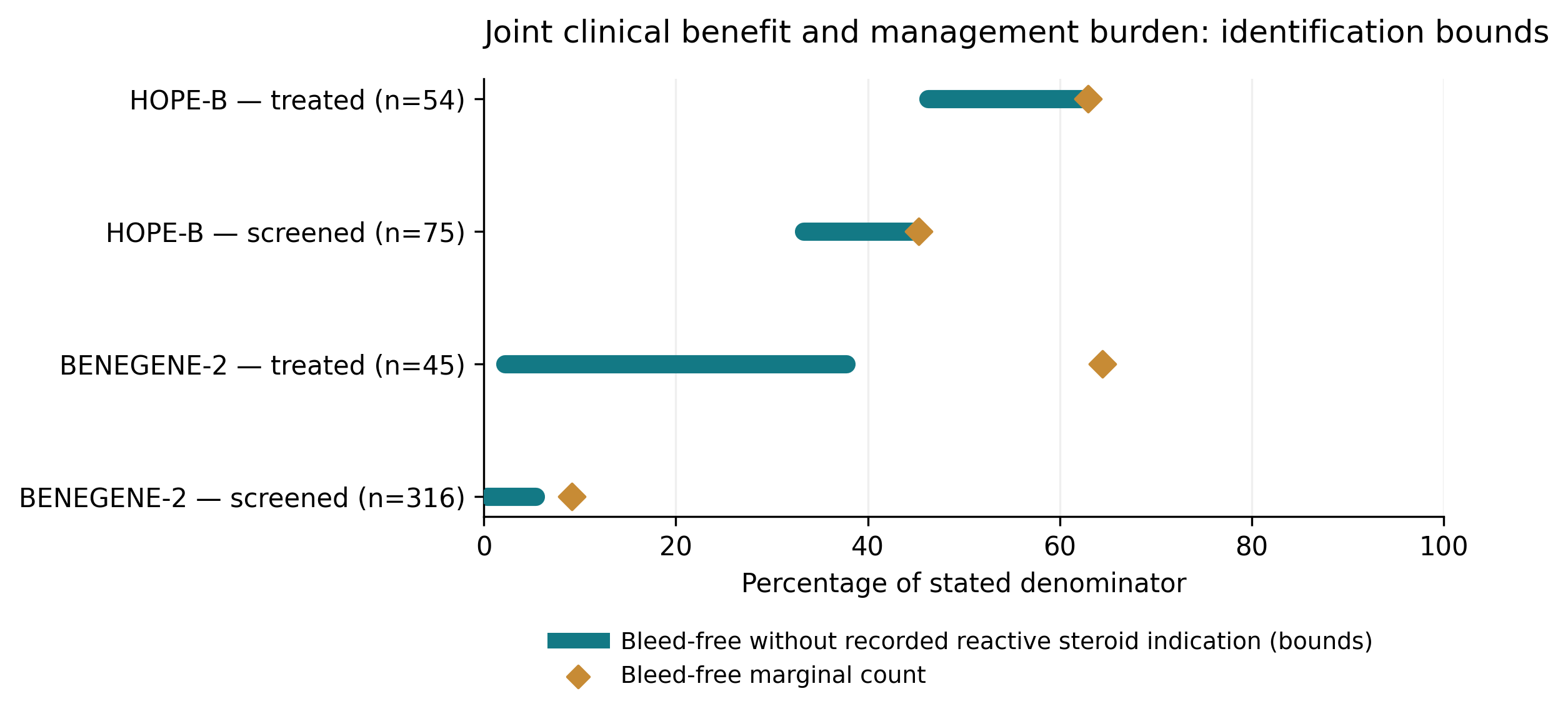
