## Supplementary Document for "Beyond gene identity: annotation granularity, coding-length constraints and vector capacity in the assessment of gene therapy requirements"

All 46 affected pairs were reviewed by one reviewer in two rounds. These categories are pair-level interpretations, not adjudicated error rates. Data S6–S7.

### Supplementary Figure S1. Robustness of mechanism pooling

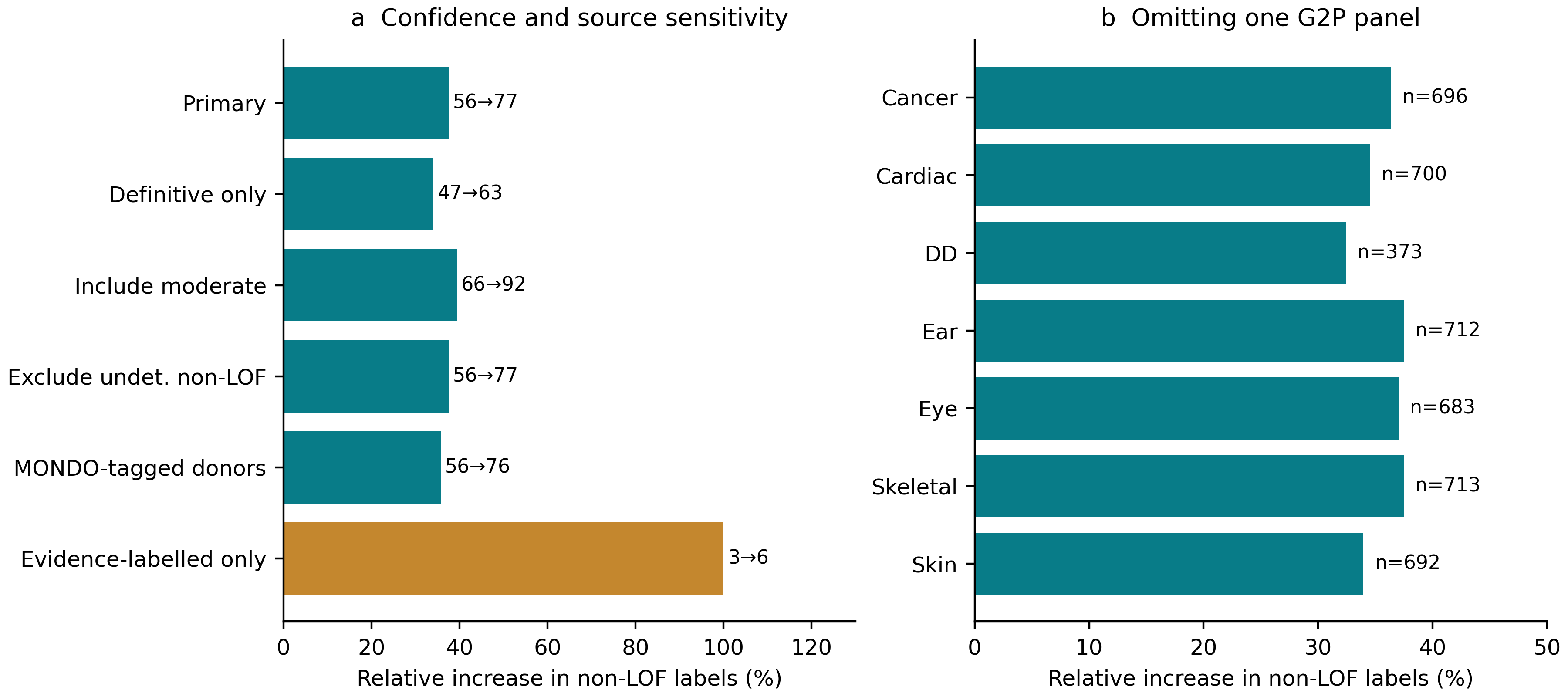

Figure S1. (a) Relative change in non-LOF annotations under confidence/source variants. Text gives baseline and pooled counts. The gold bar identifies the sparse evidence-labelled subset. (b) Panel-omission sensitivity; n is the number of exact matched pairs. Relative changes are calculated from the disease-specific non-LOF denominator. Data S8–S9.

### Supplementary Figure S2. Functional-background sensitivity

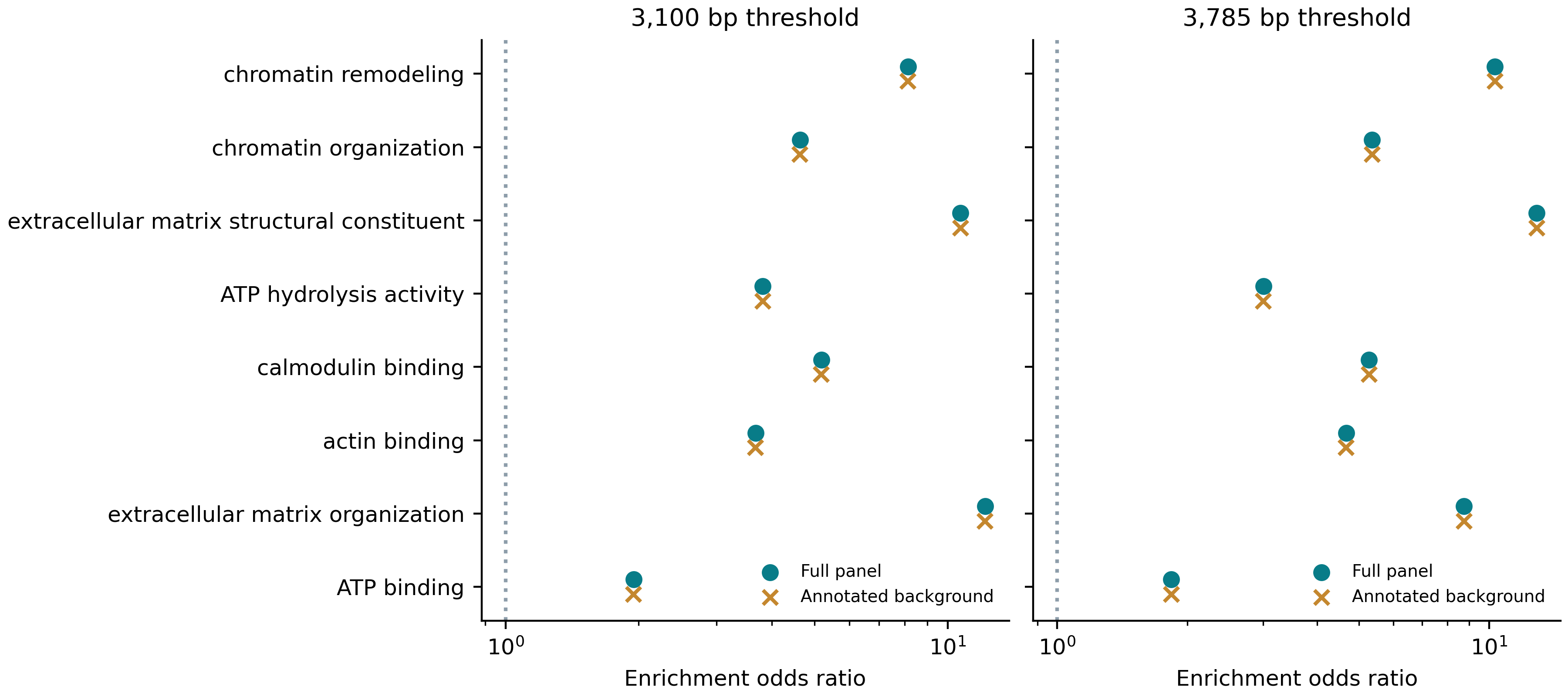

Figure S2. Enrichment odds ratios for the eight terms with the smallest q at 3,100 bp in the full panel. The same terms are shown at 3,100 and 3,785 bp, comparing full-panel and annotation-positive backgrounds. Point estimates nearly overlap. The complete multiplicity-adjusted results are provided in Data S2 and S12a–b; the figure is a display subset, not a new hypothesis test.

### Supplementary Figure S3. Clinical identification bounds

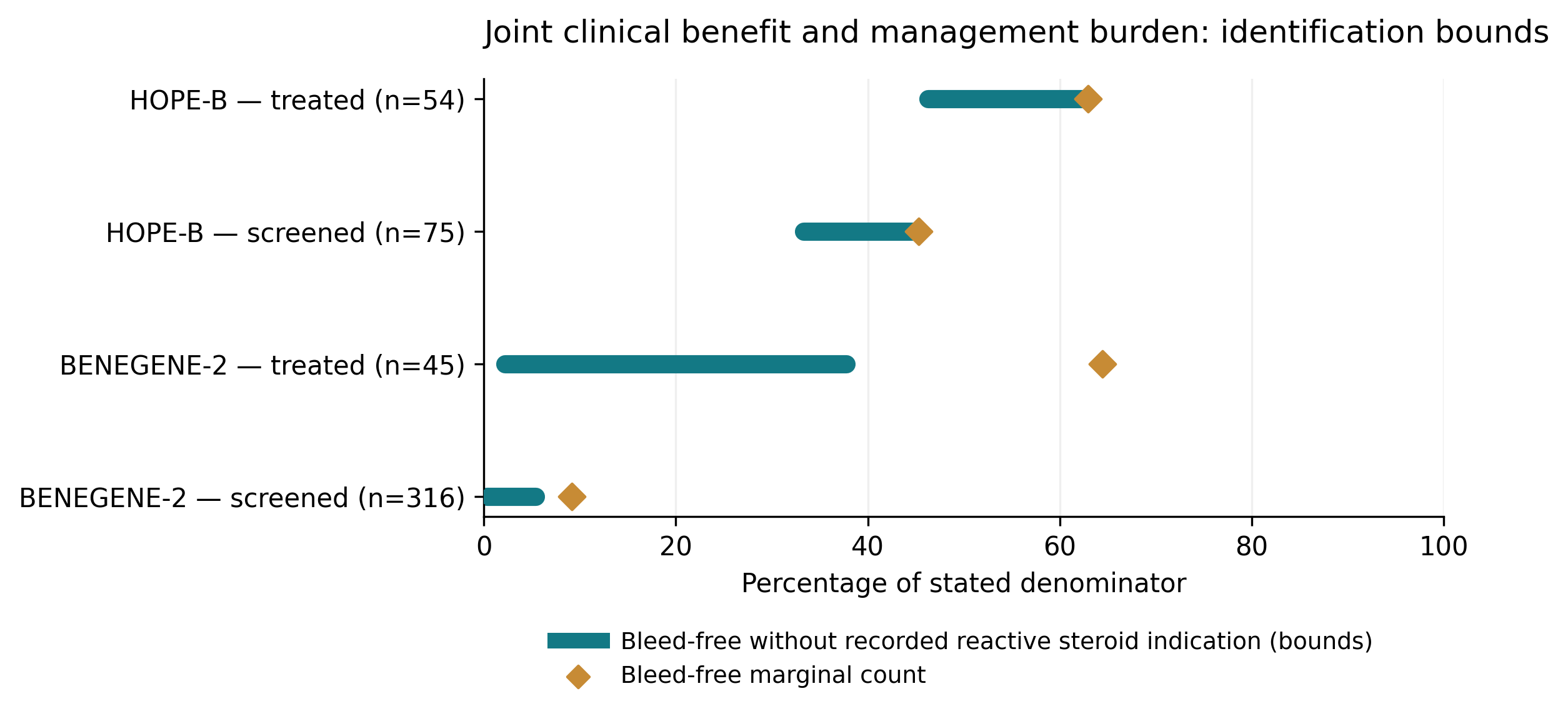

Figure S3. Archived logical bounds for the joint bleeding-free outcome without recorded indication-specific reactive steroid use under treated and screened denominators. The clinical study windows and definitions differ. Bounds are computed from reported marginal counts and do not describe comparative efficacy. Data S21. See main manuscript references 31–34 for clinical source context.
